# FISHi-C: A Unified Foundation model for Cross-Modal Imputation and Enhancement through Integrated 3D Genomic Data

**DOI:** 10.64898/2026.12.17.774990

**Authors:** Kang Xu, Longfei Ma, Tangcheng Huang, Zongyuan Yu, Conglin Gou, Yusen Ye, Canzhuang Sun, Bin Hu, Junfan Chen, Shifei Zhang, Yuyang Wang, Lincheng Li, Zeyu Liu, Yu Sun, Zhenlin Wu, Jun Wang, Xiaochen Bo, Hao Li, Guoxian Yu, Hebing Chen

## Abstract

Integrating 3D genomic data across sequencing and imaging platforms remains challenging. Hi-C provides genome-wide contact maps without direct spatial coordinates, whereas multiplexed DNA FISH measures single-cell coordinates but suffers from probe dropout. Despite this complementarity, no unified framework currently supports cross-modal imputation and enhancement. Here, we introduce FISHi-C, a multimodal foundation model pretrained on 3.6 million sequencing- and imaging-derived genomic fragments from over 90 cell lines. FISHi-C combines a multi-type masked diffusion model with a mixture-of-experts architecture to impute missing FISH observations and enhance single-cell and bulk Hi-C datasets. In low-depth, clinical-derived colorectal cancer Hi-C data, it facilitated analysis of chromatin reorganization across the *CCAT1–MYC* domain. In mouse cortical FISH data with over 62% probe dropout, FISHi-C recovered cell-type-associated relationships between chromatin topology and transcription that were undetectable in raw data. Together, FISHi-C provides a unified framework for integrating and reconstructing 3D genome measurements across imaging and sequencing modalities.

## Introduction

Three-dimensional (3D) genome organization contributes to the regulation of genomic function^1,2^. Current technologies provide two complementary yet incomplete views of genome architecture: sequencing-based contact mapping and imaging-based spatial tracing. Sequencing-based methods, such as bulk Hi-C^3–6^, provide genome-wide contact maps but average conformations across cells. While single-cell Hi-C (scHi-C) captures cell-to-cell structural variation^7–11^, the resulting contact maps are sparse. In addition, 3D reconstruction from contact maps infers spatial organization indirectly from pairwise contacts^12,13^. By contrast, imaging-based multiplexed DNA FISH provides a complementary, direct-imaging alternative^14–17^. Chromatin-tracing platforms, including ORCA^18^, DNA-MERFISH^19^, and DNA-seqFISH+^20,21^, enable high-resolution visualization of single-cell 3D genome organization but remain limited by probe dropout and restricted genomic coverage^17,22^.

Despite their complementarity, Hi-C and multiplexed DNA FISH are generally analyzed independently, lacking a unified computational framework for cross-modal integration. Imaging-derived spatial information offers opportunities to improve Hi-C reconstruction^23–25^, while structural patterns captured by Hi-C could inform the recovery of missing FISH measurements^22,26^. However, learning shared structural representations from these heterogeneous measurements to support both FISH imputation and Hi-C enhancement remains challenging. Addressing this challenge could enable more effective use of complementary imaging and sequencing data for reconstructing 3D genome organization.

To address this challenge, we developed FISHi-C, a multimodal foundation model that learns transferable representations of 3D genome organization from imaging- and sequencing-derived data. FISHi-C was pretrained on approximately 3.6 million genomic fragments from Hi-C, multiplexed DNA FISH and 3DG datasets spanning multiple species and more than 90 cell lines. The model supports imputation of missing FISH measurements and enhancement of single-cell and bulk Hi-C maps, enabling analyses of chromatin organization across genomic scales and cell types.

Benchmarking across genomic scales showed that FISHi-C improved reconstruction accuracy and recovery of chromatin features across imaging- and sequencing-derived datasets. At the imaging level (FISH), the framework improved reconstruction from incomplete observations and supported joint analyses of chromatin organization and transcriptional state. For sequencing-based Hi-C, task-specific fine-tuning improved both single-cell and bulk contact maps across the evaluated structural metrics and facilitated the detection of disease-associated chromatin alterations in colorectal cancer data. Together, these results highlight the potential of multimodal pretraining to improve the reconstruction of incomplete 3D genome measurements and support downstream analyses of chromatin organization.

## Results

### Overview of FISHi-C

Integrating multimodal 3D genome data across sequencing and imaging platforms remains a persistent computational challenge^12,27^. To address this challenge, we developed FISHi-C. FISHi-C learns transferable structural representations from imaging- and sequencing-derived measurements and uses these representations to reconstruct incomplete 3D genome data. FISH imputation and Hi-C enhancement were used as complementary test cases to evaluate this reconstruction capability across modalities. The framework comprises data curation, multimodal pretraining, task-specific fine-tuning, cross-modal benchmarking, and downstream biological analyses (Fig. 1).

**Figure 1.**
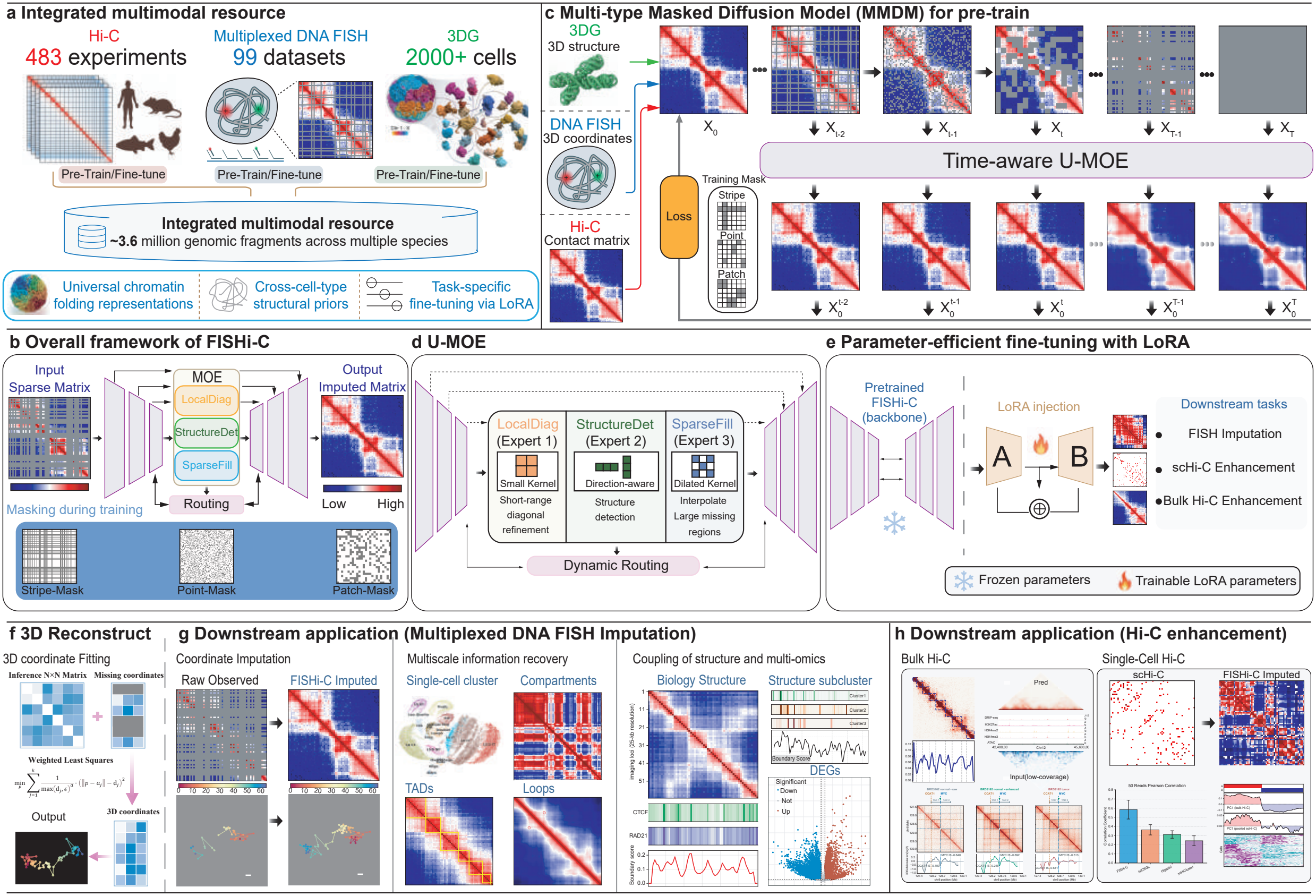
Overview of the FISHi-C framework for multimodal chromatin structure modeling and downstream applications. **a**, Integrated multimodal resource: Curation of 483 Hi-C experiments, 99 multiplexed DNA FISH datasets, and 3DG models from 2000+ cells (~3.6M genomic fragments) to provide universal folding representations and cross-cell-type structural priors. **b**, Overall framework of FISHi-C: Pipeline showing an input sparse matrix undergoing training masks (stripe, point, patch) and passing through an encoder-decoder with a Mixture of Experts (MOE) module to output a high-resolution imputed matrix. **c**, Multi-type Masked Diffusion Model (MMDM): The masked self-reconstruction process across multiple steps. The model employs a Time-aware U-MOE architecture to progressively reconstruct complete chromatin contact patterns from different masking inputs (Stripe, Point, Patch). **d**, U-MOE (U-Net augmented with Mixture of Experts): Dynamic routing mechanism featuring three specialized experts: LocalDiag for short-range diagonal refinement, StructureDet for direction-aware structure detection, and SparseFill for interpolating large missing regions. **e**, Parameter-efficient fine-tuning with LoRA: Downstream adaptation strategy where pretrained backbone parameters are frozen and low-rank matrices are injected and trained for specific enhancement tasks. **f**, 3D Reconstruction: Optimization pipeline using a weighted least squares formulation to fit inferred completed distance matrices into final 3D chromatin coordinates. **g, h** Downstream application (FISH Imputation and Hi-C enhancement): FISHi-C overcomes the challenge of missing spatial coordinates caused by probe dropout in imaging modalities, accurately reconstructing multi-scale 3D chromatin structures. Beyond imaging, it leverages cross-modal knowledge transfer to significantly enhance Hi-C (bulk/single-cell) data, consistently surpassing competing methods to produce multi-omics-validated 3D structures.

We curated a multimodal resource comprising 483 Hi-C assays spanning multiple species and cell lines, 99 multiplexed DNA FISH datasets, and 3DG structures from more than 2,000 single cells (Fig. 1a and Supplementary Table1). FISH and 3DG coordinates were converted into pairwise Euclidean distance matrices, while Hi-C data were represented as contact matrices. Data-type-specific preprocessing and fragmentation of the pretraining datasets yielded approximately 3.6 million 64 × 64 matrix fragments (See Methods). This common matrix format enabled the same backbone to be pretrained on both spatial-distance and contact measurements.

To learn structural patterns from incomplete observations, we developed the Multi-type Masked Diffusion Model (MMDM), a self-supervised pretraining framework that uses structured masking to generate corrupted inputs for reconstruction (Fig. 1c). Rather than adding Gaussian noise, MMDM uses structured masking to reflect characteristic patterns of missing observations across modalities. Stripe masking mimics the loss of pairwise measurements involving missing FISH loci^22^, whereas point and patch masking reproduce sparse and regional missing patterns in Hi-C contact maps^27^. A time-conditioned U-Net augmented with a Mixture of Experts (MoE) module reconstructs reference matrices from inputs masked at different levels (Fig. 1b, d). Finally, Low-Rank Adaptation (LoRA)^28^ supports task-specific fine-tuning (Fig. 1e; See Methods).

Benchmarking across imaging and sequencing datasets demonstrated that FISHi-C recovered multiscale chromatin organization from incomplete observations while preserving biologically meaningful associations supported by independent genomic measurements (Fig. 1g,h). The following sections describe these benchmarks and examine applications to chromatin conformational heterogeneity, low-depth colorectal cancer Hi-C data and structure–transcription associations in mouse brain FISH data with a mean probe-dropout rate exceeding 60%.

### FISHi-C accurately imputes FISH data across cell types and dropout regimes

Multiplexed DNA FISH imaging technologies enable kilobase-resolution 3D chromatin visualization but suffer from inherent probe dropout^29,30^. Existing imputation approaches generally infer missing observations from local spatial continuity or neighboring loci, which can introduce over-smoothing, neighbor-dependent biases and distortions of higher-order chromatin structures^22,26^.

FISHi-C is primarily designed to impute probe dropout events in multiplexed DNA FISH data through a two-stage pipeline. The model first completes sparse pairwise distance matrices using structural priors learned during multimodal pretraining and then reconstructs 3D coordinates from the completed matrices using weighted least-squares (WLS) embedding algorithm (Fig. 1f; See Methods). We compared FISHi-C with six approaches: linear, nearest-neighbor and cubic spline interpolation^22^, SnapFISH-IMPUTE^22^, ImputeHiFI^26^, and an in-house diffusion model included as an additional deep-learning baseline (Supplementary Table 2). Performance was evaluated across cell lines, probe-dropout rates and spatial patterns of missing observations.

#### Imputation across cell lines

To evaluate cross–cell line generalizability, we benchmarked imputation methods in four cell lines^31^: A549, K562, IMR90, and HCT116. Reference conformations were generated from cells with less than 10% native probe dropout, with residual missing loci filled by linear interpolation (A549, n = 1,561 cells; K562, n = 1,146; IMR90, n = 2,021; HCT116, n = 1,117). Within each dataset, cells were divided into training, validation and test sets, and 50% of loci were randomly masked for fine-tuning and evaluation (See Methods). After imputation, FISHi-C recovered ensemble distance patterns and achieved the highest Pearson correlations between reconstructed and reference ensemble insulation profiles across the four cell lines (Fig. 2a,b and Supplementary Figs. S1-S4). To assess reconstruction fidelity beyond population-level averages, we quantified single-cell fidelity using a multidimensional metric panel spanning statistical, topological, feature-level, and geometric accuracy (See Methods). FISHi-C consistently outperformed all baselines across these evaluation metrics. (Fig. 2c and Supplementary Fig. S5). At the individual-cell level, it also recovered reference distance patterns and achieved the lowest root-mean-square deviation (RMSD) among the evaluated methods (Fig. 2d, Supplementary Fig. S6a-c).

**Figure 2.**
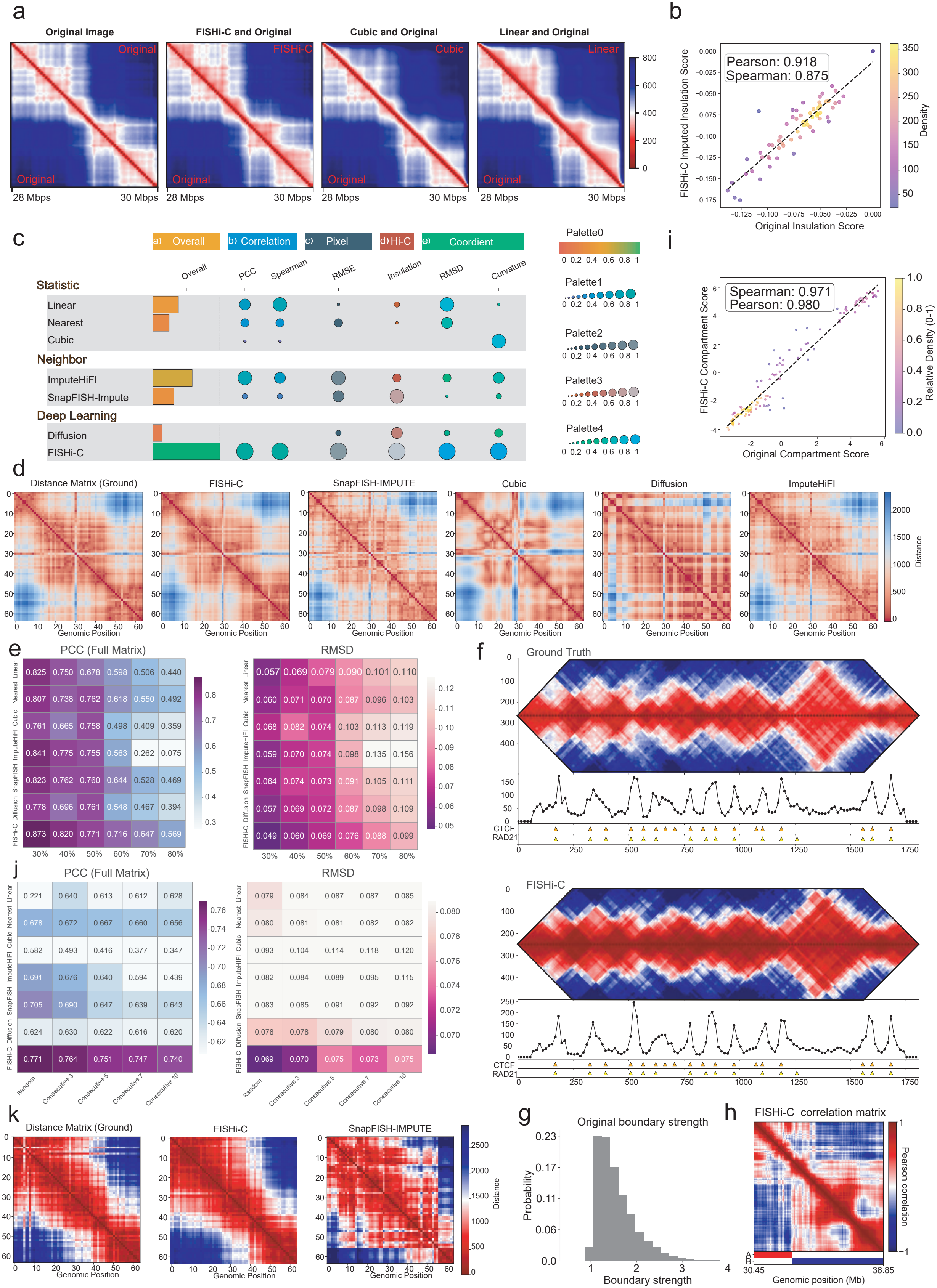
Performance benchmarking and structural feature recovery of FISHi-C against baseline methods. **a**, Comparison of ensemble reconstructed distance matrix: Visualization of original, FISHi-C imputed, cubic-interpolated, and linear-interpolated distance matrix within a specific genomic region (IMR90, chr21:28–30 Mb). **b**, Insulation score correlation: Scatter plot showing high consistency (Pearson: 0.918, Spearman: 0.875) between insulation scores calculated from original and FISHi-C imputed matrices. **c**, Comprehensive benchmarking metric dot plot: Evaluation of different methods across categories (Statistic, Neighbor, and Deep Learning) based on overall performance, correlation, pixel-level accuracy, Hi-C compatibility, and gradient retention. **d**, Distance matrix reconstruction comparison: Heatmaps of genomic distance matrices showing the ground truth versus imputations by FISHi-C, SnapFISH, Cubic interpolation, Diffusion, and ImputeHIFI. **e**, Robustness under varying dropout rates: Heatmaps evaluating Pearson Correlation Coefficients (PCC) and Root Mean Square Deviation (RMSD) for the full matrix across different missing ratios (30% to 80%). **f**, Comparison of FISHi-C imputation performance at 80% missingness against ground truth. Features an integrated view of the insulation profile derived from the distance matrix of a specific chromosomal region (chr21:30,45–36,85Mb) alongside CTCF/RAD21 binding signal. **g**, Distribution of boundary strength: Probability density histogram of the identified chromatin boundary strengths. **h**, Pearson correlation matrix (chr21:30.45–36.85 Mb) derived from imaging data (imputed by FISHi-C), based on proximity frequencies normalized by genomic distance. **i**, Compartment score correlation: Scatter plot illustrating the correlation of genomic compartment scores (A/B compartments) between the original and FISHi-C imputed data (Pearson: 0.928, Spearman: 0.908). **j**, Evaluation of full-matrix PCC and RMSD metrics under different dropout patterns. **k**, Visualization of single cell #640: Comparing the recovery of distance matrices by different methods under the condition of 10 consecutive missing bins.

#### Robustness across probe-dropout rates

Because probe detection efficiency varies substantially across multiplexed DNA FISH experiments (Supplementary Table1), we evaluated dropout rates from 30% to 80%. Reconstruction accuracy generally declined as missingness increased, but FISHi-C maintained the highest full-matrix PCC and lowest coordinate RMSD throughout this range (Fig. 2e). Its advantage also extended to correlations and errors evaluated specifically at missing matrix entries (Supplementary Fig. S7). At 80% dropout, full-matrix PCC was 0.569, compared with 0.075–0.492 for the comparison methods (Fig. 2e). Visual comparisons and aggregate metric rankings supported this performance across dropout rates (Supplementary Figs. S8–S11).

At 80% dropout, ensemble reconstructions retained domain patterns and insulation features evident in the reference, including boundaries associated with CTCF and RAD21 binding in the illustrated region (Fig. 2f and Supplementary Figs. S12–S13a). The reference boundaries spanned a range of strengths (Fig. 2g), and FISHi-C estimates showed the highest correlation with their reference values (Supplementary Fig. S13b). FISHi-C also preserved compartment-scale correlation patterns and showed the strongest agreement with reference compartment profiles (Fig. 2h,i and Supplementary Figs. S14–S15). These results show that its reconstruction advantage extended from individual-cell measurements to ensemble chromatin features under severe probe dropout.

#### Robustness to different dropout patterns

Because the arrangement of missing loci can alter intercellular distance-matrix similarity (Supplementary Fig. S16a), which may in turn affect imputation fidelity. We compared random masking with contiguous masking of 3, 5, 7 or 10 adjacent loci at 50% total missingness. FISHi-C retained the highest full-matrix PCC and lowest coordinate RMSD across the tested patterns (Fig. 2j), with consistent advantages in missing-entry accuracy and insulation-profile agreement (Supplementary Fig. S16b). Under 10-locus contiguous masking, its full-matrix PCC remained 0.740, compared with 0.347–0.656 for the comparison methods, and decreased only modestly from 0.771 under random masking (Fig. 2j). FISHi-C also ranked highest in the aggregate comparison (Supplementary Fig. S17). Single-cell reconstructions showed recovery of distance patterns and low coordinate errors under contiguous dropout (Fig. 2k and Supplementary Figs. S18–S19).

Together, these benchmarks demonstrate that FISHi-C accurately reconstructs missing FISH measurements across the evaluated cell lines and dropout regimes while retaining chromatin features at both single-cell and ensemble levels.

### Model components contribute to FISHi-C reconstruction fidelity

We next examined the contributions of model architecture, pretraining strategy and coordinate embedding to reconstruction fidelity, and evaluated transfer across cell lines.

#### Contributions of model architecture and pretraining strategy

We ablated task-specific fine-tuning, the mixture-of-experts (MoE) architecture and the multi-type masking strategy (See ‘Ablation analysis of FISHi-C components’ in Methods). Removing task-specific fine-tuning or the MoE module reduced FISH imputation accuracy (Supplementary Fig. S20a,b). The full MoE model generally outperformed single-expert and shared-only configurations across the tested dropout rates, and random expert assignment reduced both distance-matrix and insulation-profile agreement (Supplementary Fig. S20c,e). Expert usage also varied with probe dropout (Supplementary Fig. S20d).

Pretraining with stripe, patch and point masks together generally improved missing-entry reconstruction and insulation-profile agreement relative to single- or dual-mask variants in FISH (Supplementary Figs. S21–S22). The three-mask configuration also achieved the highest contact-matrix PCC among the tested masking strategies in both bulk and single-cell Hi-C (Supplementary Fig. S23). These results support the use of complementary masks to accommodate different patterns of missing observations.

We also compared joint pretraining on FISH, Hi-C and 3DG with pretraining on each data type alone. Joint pretraining yielded more favorable results for FISH imputation and several bulk Hi-C metrics, while performance on scHi-C was broadly comparable across training modalities (Supplementary Figs. S24 and S26). Local-profile and distance-detrended analyses further suggested that the gains in FISH and bulk Hi-C extended beyond the overall genomic-distance trend (Supplementary Fig. S25). These results support the benefits of joint pretraining, with improvements in both overall reconstruction accuracy and local structural agreement.

#### Coordinate reconstruction

Because FISHi-C converts completed distance matrices into spatial coordinates, we evaluated the WLS embedding step separately by comparing it with five 3D reconstruction algorithms^13,32-35^ in both 3DG and multiplexed DNA FISH datasets (See ‘Benchmarking coordinate reconstruction algorithms’ in Methods). In 3DG data, WLS achieved the lowest coordinate RMSD and highest TM-score and local-curvature agreement, while closely preserving reference TAD-boundary profiles and loop-associated distance patterns (Supplementary Fig. S27). In FISH data, WLS preserved single-cell geometry and chromatin-volume estimates across four cell lines (Supplementary Fig. S28), as well as compartment patterns and TAD-boundary profiles in the corresponding ensemble analyses (Supplementary Figs. S29–S34a). Replacing WLS with alternative reconstruction methods within the full FISHi-C pipeline reduced geometric fidelity at 50% probe dropout (Supplementary Fig. S34b), supporting its use for coordinate reconstruction from completed distance matrices.

#### Transfer across cell lines

To evaluate transferability, we fine-tuned FISHi-C on one source cell line and applied the resulting model to other target cell lines without target-cell-line fine-tuning. We evaluated all source–target combinations among A549, HCT116, IMR90 and K562. Distance-matrix PCC ranged from 0.818 to 0.879 under transfer, compared with 0.825 to 0.886 for models fine-tuned on the corresponding target cell line. Insulation-profile agreement and geometric fidelity also remained broadly comparable (Supplementary Fig. S35). These results support the transferability of the learned structural representations across the evaluated cell lines.

Together, these analyses support the chosen FISHi-C configuration and its transferability across the evaluated cell lines.

### FISHi-C recovers multiscale features of 3D chromatin organization

We next evaluated whether FISHi-C preserved chromatin features beyond overall reconstruction accuracy, focusing on the recovery of chromatin loops and TADs from incomplete spatial measurements.

#### Loop reconstruction

Using scMicro-C-derived 3DG data from GM12878 cells^36^ (n = 96; 20-kb resolution), we simulated selective loss of loop anchors or complete loss of loop (See Methods). FISHi-C recovered loop-associated distance patterns under both conditions (Fig. 3a,b), with closer agreement to the reference structures than the comparison methods in the illustrated examples (Supplementary Figs. S36–S37). CTCF occupancy and active histone marks (H3K27ac and H3K4me3) near reconstructed loop anchors provided complementary epigenomic support for these examples (Fig. 3c and Supplementary Fig. S38). Feature-attribution analyses suggested that surrounding observed regions contributed to loop reconstruction, with their relative contributions varying across missingness patterns (Supplementary Figs. S39–S40; See ‘Interpretability of loop reconstruction’ in Methods).

**Figure 3.**
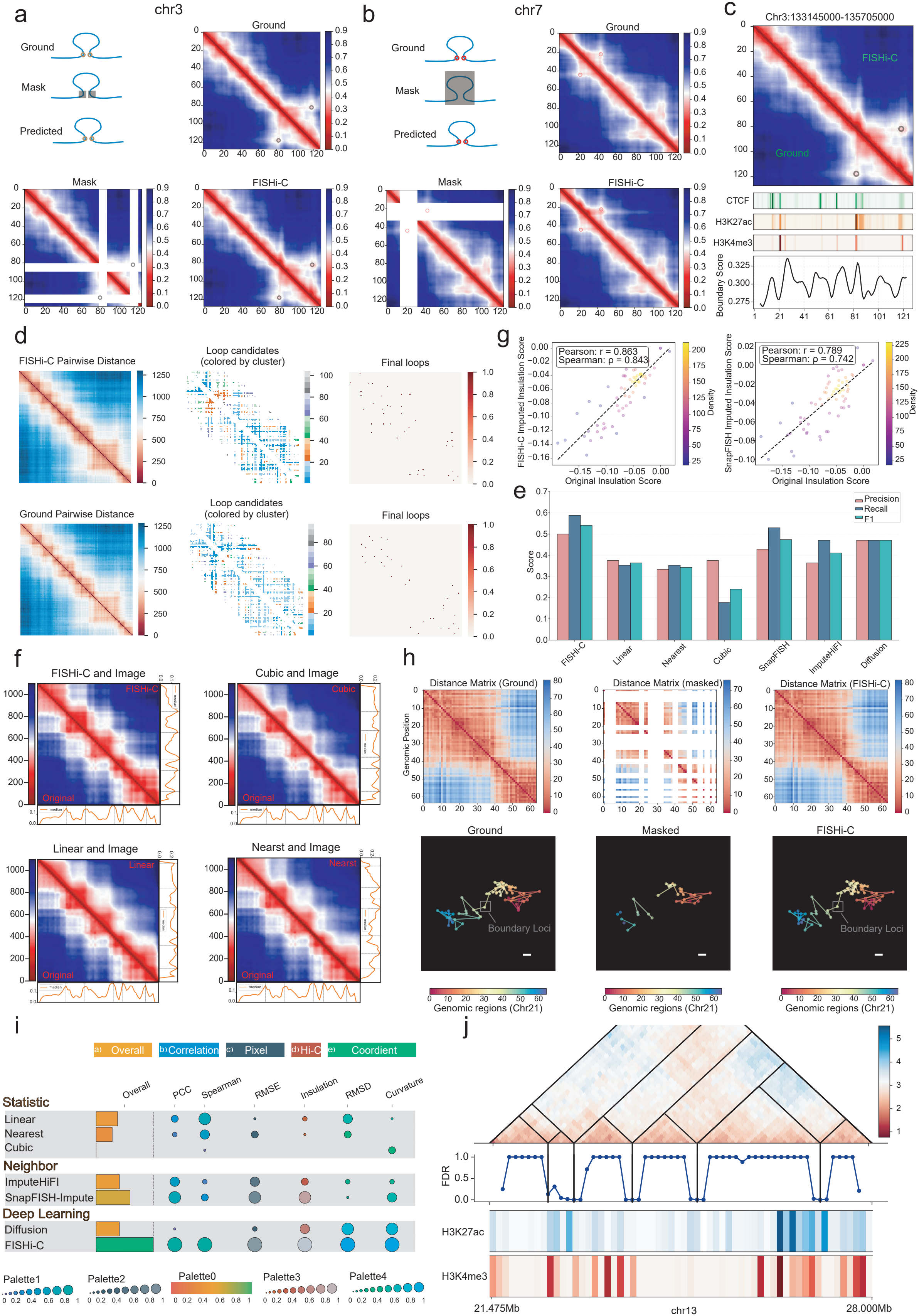
Robust recovery of multi-scale chromatin structural features: loops, TADs, and single-cell trajectories. **a**, Schematic of loop anchor masking (left) and comparison of contact maps (right) across Ground Truth, Masked, and FISHi-C predicted states (Chr3:13,314,500,0-13,570,500,0), demonstrating precise restoration of loop-level geometries. **b**, Schematic of loop interior masking (left) and corresponding contact map imputation (right) showing accurate focal contact recovery at the loop domain (Chr7:92,380,000-94,940,000). **c**, Epigenetic validation of imputed loops: Alignment of a representative FISHi-C recovered locus with CTCF, H3K27ac, and H3K4me3 ChIP-seq tracks, coupled with the corresponding boundary insulation score profile. **d**, Cross-platform loop detection pipeline (ArcFISH): Comparative visualization of pairwise distance matrices, loop candidates (colored by cluster), and finalized loop calling results between FISHi-C and Ground Truth on IMR90 cells. **e**, Benchmarking of loop-calling performance: Quantitative comparison of Precision, Recall, and F1 scores across different methods. **f**, Local contact map and insulation boundary alignment: Comparison of FISHi-C, Cubic, Linear, and Nearest interpolation results overlaid with their respective insulation profile tracks (bottom curves) highlighting domain boundaries. **g**, Insulation score correlation comparison: Scatter plots illustrating the correlation of insulation scores against the original reference for FISHi-C and SnapFISH. **h**, Single-cell distance matrix and 3D trajectory reconstruction #1266: High-resolution distance matrices (top) and corresponding 3D spatial folding paths (bottom; Chr21) comparing the Ground Truth, Masked state, and FISHi-C prediction. Scale bars are shown in white. **i**, Multi-metric comprehensive ranking heatmap: Integrated performance evaluation ranking statistical, neighbor-based, and deep learning methods across overall, correlation, pixel-level, Hi-C compatibility, and gradient retention dimensions. **j**, TAD boundary detection and multi-omics integration. The top panels show the chromatin domains and corresponding FDR scores for boundary detection in the FISHi-C Imputed Data. The bottom panel aligns these regions with active histone modification tracks (H3K27ac and H3K4me3).

Beyond structural imputation, we sought to determine whether these high-fidelity reconstructions translate to improved downstream analyses. We therefore benchmarked cross-platform loop detection by applying ArcFISH^37^, a variance-based method developed for imaging data, to an independent IMR90 dataset (Fig. 3d; See Methods). FISHi-C achieved the highest precision, recall and F1 score among the evaluated imputation methods (Fig. 3e), supporting its utility for loop detection from incomplete FISH observations.

#### TAD reconstruction

At the TAD level, we analyzed a multiplexed DNA FISH dataset^19^ using an insulation-based TAD caller for chromatin-tracing data^19^ (See Methods). FISHi-C-derived insulation profiles had the highest correlations with the reference estimates among the evaluated methods (Pearson r = 0.863; Spearman ρ = 0.843; Fig. 3f,g and Supplementary Figs. S41–S42), and inferred boundaries closely aligned with reference positions (Supplementary Fig. S43). At the single-cell level, reconstructed distance matrices and 3D trajectories recovered local folding patterns, including at masked boundary loci (Fig. 3h and Supplementary Figs. S44-S45). FISHi-C also ranked highest in a combined evaluation of geometric, topological, and feature-level measures (Fig. 3i). To assess robustness across independent TAD analysis frameworks, we employed FISHnet^38^ to evaluate boundary stability. FISHi-C yielded higher Jaccard similarity and matched-boundary ratios under 50% random masking (n = 1,432 test cells; Supplementary Fig. S46), supporting the preservation of domain organization after imputation.

To demonstrate the cross-dataset generalizability of FISHi-C in TAD level structural preservation, we further evaluated a Pvalb population from a mouse brain FISH dataset^21^. The chromosome 13 data had a mean probe-dropout rate of 44.57% (Supplementary Fig. S47b). FISHi-C-imputed distance maps showed domain patterns consistent with orthogonal scHi-C profiles (Supplementary Fig. S47a), and the inverse association between log-transformed spatial distances and contact counts strengthened from r = −0.71 in raw data to r = −0.77 after imputation (Supplementary Fig. S48a). Imputation also enabled the detection of additional TAD boundaries (Supplementary Fig. S47c). Genes at boundaries called from imputed data showed higher expression than those at boundaries called from raw data (P < 0.0001; Supplementary Fig. S47d), while active histone modifications^39^ occurred near inferred boundary positions (Fig. 3j). Confirming their functional epigenetic identity and underscoring the broad applicability of FISHi-C to diverse spatial genomics datasets.

Together, these results indicate that FISHi-C can preserve chromatin loops and domains during imputation and improve their detection from incomplete spatial measurements, with complementary support from independent genomic data.

### FISHi-C facilitates analysis of single-cell chromatin conformational heterogeneity

High-fidelity imputation of probe dropout is essential for resolving single-cell chromatin heterogeneity. We next examined whether FISHi-C preserved cell-to-cell conformational variation using scMicro-C-derived 3DG structures from 96 GM12878 cells^36^ (chr5:15.86–18.42 Mb; 20-kb resolution). Distance matrices resolved three groups with broadly distributed (cluster 0), downstream-biased (cluster 1) or upstream-biased (cluster 2) spatial proximity (Fig. 4a,b), showing greater separation and stability than a shuffled-feature control (Supplementary Fig. S49; See Methods). After masking 50% of loci, FISHi-C showed the closest agreement with reference group matrices when reconstructions were aggregated using the original group assignments (Fig. 4c).

**Figure 4.**
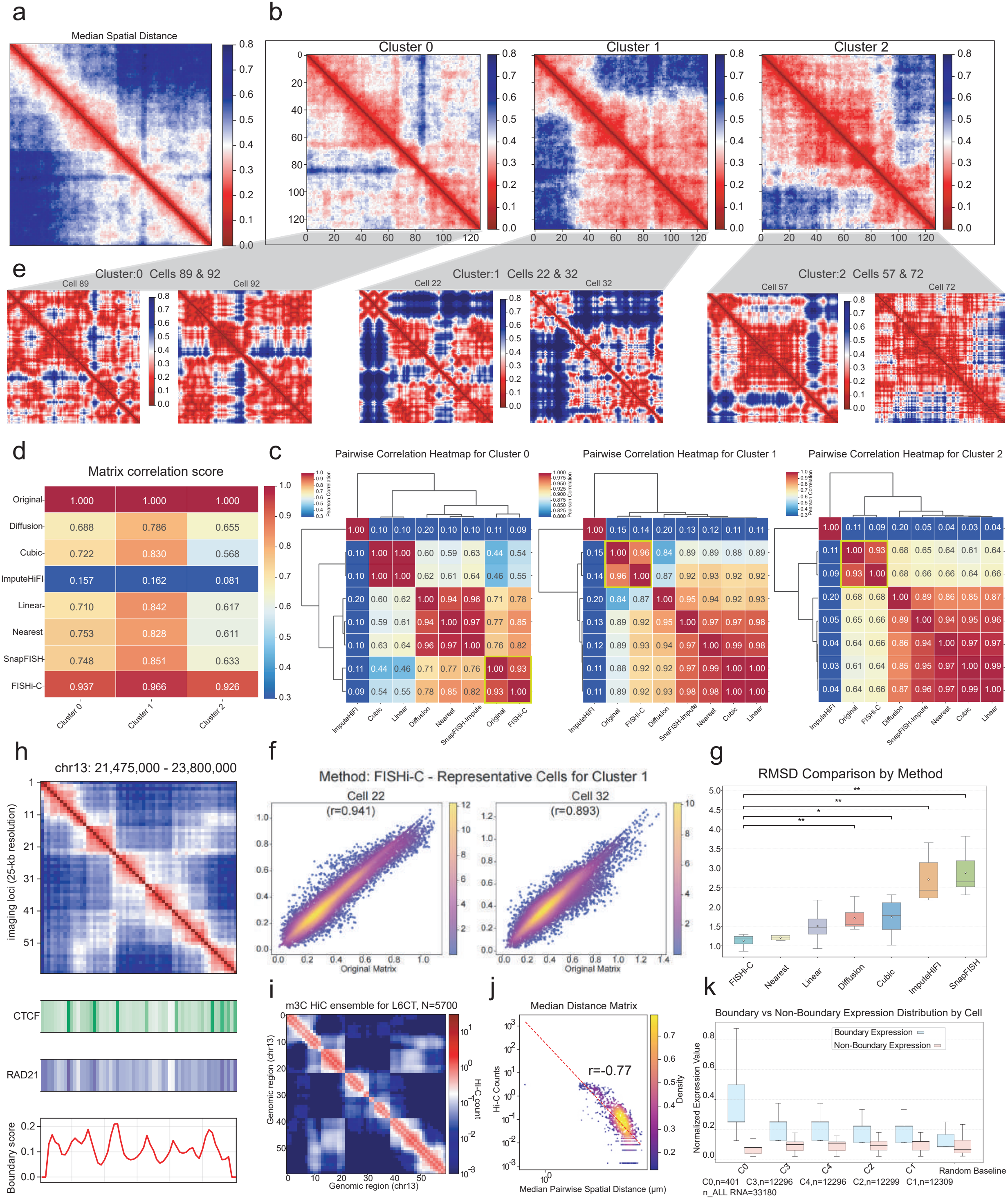
High-fidelity recovery of single-cell chromatin heterogeneity and structure-transcription coupling. **a**, Median pairwise spatial distance matrix for chr5:15.86–18.42 Mb across 96 GM12878 cells. **b**, Median pairwise spatial distance matrices for three structural clusters (clusters 0–2) within the same genomic region. **c**, Cross-method cluster-specific correlation hierarchies: Pairwise correlation heatmaps with hierarchical clustering for each subpopulation, showing that FISHi-C clusters most tightly with the original ground truth (indicated by yellow boxes). **d**, Unsupervised heterogeneity recovery performance: Heatmap comparing full-matrix correlation scores across alternative methods against the original subgroup architectures for the three clusters. **e**, Single-cell resolution contact map imputation: Representative distance matrices of prototypical single cells from each cluster FISHi-C imputation under 50% simulated dropout. **f**, Scatter density plots showing high correlation (r=0.941 and 0.893) between FISHi-C imputed and original distance matrices for representative cells in Cluster 1. **g**, Box plot of RMSD distributions across all 96 cells, demonstrating that FISHi-C minimizes structural deviation compared to competing baselines (* p<0.05,p<0.01). **h**, FISHi-C imputed matrix for a mouse cerebral cortex (Exc) locus (Chr13: 21,475,000–23,800,000), aligned with orthogonal CTCF, RAD21 ChIP-seq tracks and the corresponding boundary insulation score profile. **i**, Orthogonal single-cell Hi-C validation: Ensemble contact matrix from matched m3C-seq data (N=5700 cells for L6CT) serving as an independent structural reference. **j**, Scatter plot showing a strong negative correlation (r=−0.77) between median pairwise spatial distance (μm) and Hi-C contact counts to validate structural consistency. **k**, Structure-transcription coupling analysis: Box plots illustrating significantly elevated normalized gene expression levels at FISHi-C reconstructed TAD boundaries compared to non-boundary regions across five distinct structural clusters and a random baseline.

When groups were inferred *de novo* without reference labels, FISHi-C achieved the highest correlations with the three reference group matrices (r = 0.926–0.966; Fig. 4d; See Methods). To dissect the performance at the single-cell level, we evaluated reconstruction fidelity using representative cells identified by intra-cluster similarity (See ‘Selection of representative cells’ in Methods) (Fig. 4e). Under 50% probe dropout, FISHi-C maintained the highest pairwise matrix correlations (Fig. 4f, Supplementary Figs. S50–S52) and the lowest coordinate-level reconstruction errors (Supplementary Figs. S53a,b). This precision extended across the entire 96-cell cohort, where FISHi-C consistently minimized structural deviation relative to competing approaches (Fig. 4g). Collectively, these results establish that FISHi-C delivers high-fidelity 3D reconstruction at both population and single-cell resolution, enabling robust inference of conformational heterogeneity even under sparse observation regimes.

In an independent mouse cerebral cortex FISH dataset^21^ with naturally incomplete observations (n = 2,762 cells; approximately 30% mean locus dropout; Supplementary Fig. S53c), FISHi-C achieved the lowest RMSE relative to reference ensemble distance matrices (Supplementary Fig. S53d). The inverse distance–contact association with orthogonal scHi-C data^40^ strengthened from r = −0.51 in raw data to r = −0.77 after imputation (Fig. 4h–j and Supplementary Fig. S53e). CTCF and RAD21 binding signals^41^ near inferred boundaries provided complementary epigenomic support (Fig. 4h).

Leveraging this high-fidelity reconstruction, we investigated intra-chromosomal heterogeneity within excitatory-neuron subpopulations in this mouse cerebral cortex dataset. Clustering of imputed distance matrices identified five structural groups (Supplementary Fig. S54a). Imputation increased the silhouette score from 0.24 to 0.71 and the mean adjusted Rand index across repeated clustering runs from 0.31 to 0.74 (Supplementary Fig. S54b,c; See Methods), indicating greater separation and stability than raw data. Representative imputed cells retained group-associated conformations (Supplementary Fig. S55).

Integration with scRNA-seq data revealed the functional relevance of these structural states. At least half of the inferred TAD boundaries in each imputed group met the transcriptional-support criterion^40,42,43^ (Supplementary Fig. S56a; See Methods), whereas three of six raw-data groups fell below this level (Supplementary Fig. S56b). Boundary-associated genes showed higher expression than genes in non-boundary regions across all five imputed groups (Fig. 4k). Raw data showed a similar trend, with few boundary-associated observations in some groups (Supplementary Fig. S56c). Highlighting the necessity of high-fidelity imputation for reliably capturing these biologically meaningful patterns.

Collectively, these results support the use of FISHi-C to recover conformational variation from incomplete spatial measurements and to examine associations between chromatin domain organization and transcription.

### FISHi-C enhances sparse single-cell and low-depth bulk Hi-C contact maps

We next evaluated whether the jointly pretrained model could enhance sparse single-cell and low-depth bulk Hi-C data.

Following the simulation protocol from Higashi^44^ we generated synthetic single-cell Hi-C contact maps from multiplexed DNA FISH data at 50, 100 and 300 reads. FISHi-C achieved the highest mean Pearson and Spearman correlations with reference maps among HiCFoundation^27^, scHiCluster^45^, Higashi^44^, and HiC-SGL^46^ at all three depths (Fig. 5a,b and Supplementary Fig. S57a,b).

**Figure 5.**
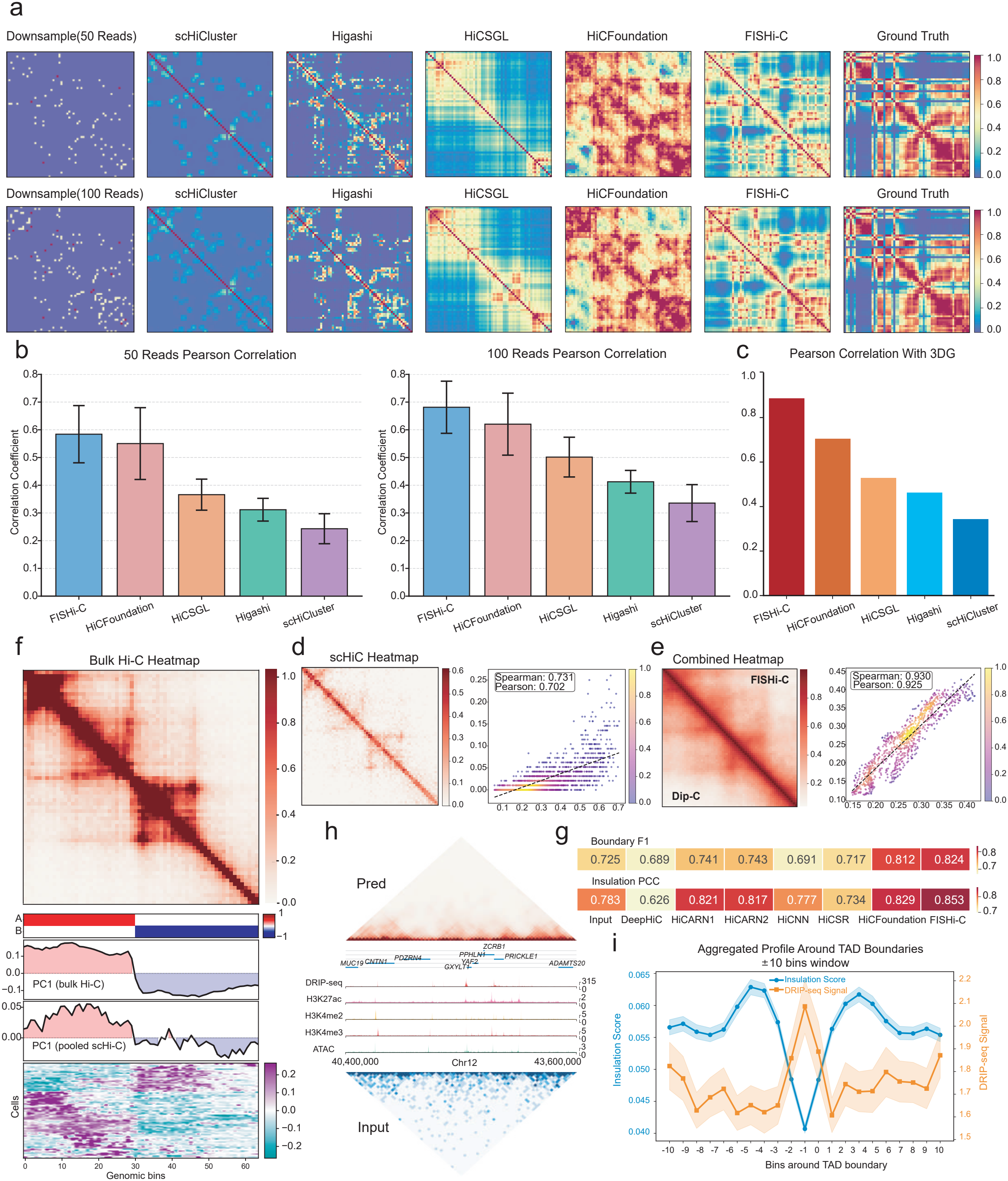
Performance of FISHi-C on Hi-C enhancement. **a**, Visual comparison of imputed single-cell contact maps generated from extreme downsampling regimes (50 reads and 100 reads, top and bottom rows) by scHiCluster, Higashi, HiCSGL, HiCFoundation and FISHi-C against the Ground Truth reference. **b**, Reconstruction fidelity benchmarking: Bar plots showing the Pearson Correlation Coefficient distributions of enhanced contact maps against reference profiles under 50-read (left) and 100-read (middle) sequencing depth constraints. **c**, Empirical validation with independent 3DG structures: Bar plot showing the Pearson correlation coefficient between enhanced scMicro-C contact maps and orthogonal 3DG data, highlighting FISHi-C’s performance over baselines. **d**, Imputed scHi-C heatmap (left) alongside a scatter density plot (right) showing strong concordance (Pearson: 0.702, Spearman: 0.731) with original profiles. **e**, Combined heatmap of FISHi-C enhanced data versus Dip-C structures (left), paired with a scatter density plot (right) demonstrating exceptional geometric agreement (Pearson: 0.925, Spearman: 0.930). **f**, Multi-scale A/B compartment preservation: Bulk Hi-C reference heatmap (top) aligned with A/B compartment tracks, population-level first principal component signals (PC1 for bulk Hi-C and pooled scHi-C), and a single-cell compartment assignment heatmap across the cell cohort (bottom panel). **g**, Quantitative evaluation of boundary and insulation fidelity: Heatmap benchmarking Boundary F1 scores (top row) and Insulation PCC (bottom row) across the raw Input, DeepHiC, HiCARN1, HiCARN2, HiCNN, HiCSR, HiCFoundation and FISHi-C. **h**, Epigenetic profile alignment at a representative locus: Detailed genomic view (Chr12: 40,400,000–43,600,000) displaying the predicted high-resolution contact map (top triangle) against the sparse input (bottom triangle), aligned with reference gene annotations, DRIP-seq, H3K27ac, H3K4me2, H3K4me3, and ATAC-seq tracks. **i**, Aggregated multi-omic enrichment around TAD boundaries: Metagene plot showing insulation score (blue, left axis) and DRIP-seq signal (orange, right axis) within ±10 bins of FISHi-C TAD boundaries. Shading indicates confidence intervals.

To validate these findings empirically, we applied FISHi-C to scMicro-C data^36^. FISHi-C-enhanced maps showed the highest concordance with 3DG-derived reference profiles among the evaluated methods (Pearson’s r > 0.88; Fig. 5c). Enhanced single-cell maps also agreed with original scHi-C profiles (Pearson’s r = 0.702; Fig. 5d), Dip-C^47^ profiles (r = 0.925; Fig. 5e) and matched bulk Hi-C ensembles (r = 0.896; Supplementary Fig. S57c). Compartment profiles from pooled enhanced single-cell maps broadly followed bulk Hi-C PC1 patterns (Fig. 5f), supporting that the model preserves higher-order architectural features while operating at single-cell resolution.

For bulk Hi-C, we evaluated MOLM13, a cell line excluded from pretraining, using read-level downsampling of high-coverage maps (See Methods). FISHi-C achieved the highest PCC, PSNR, SSIM and insulation-score similarity among HiCFoundation^27^, HiCSR^48^, DeepHiC^49^, HiCARN-1/2^50^, and HiCNN^51^ (Supplementary Fig. S58). Boundary analysis also yielded the highest F1 score (0.824) and insulation-profile PCC (0.853; Fig. 5g), with representative maps illustrating recovery of domain organization and boundary positions (Supplementary Fig. S59a). Epigenomic comparisons provided complementary support for the reconstructed domain organization: representative loci showed alignment with histone-modification and chromatin-accessibility signals (Fig. 5h and Supplementary Fig. S59b), and aggregate profiles showed elevated DRIP-seq signal near inferred TAD boundaries (Fig. 5i).

Together, these results support the use of the multimodally pretrained FISHi-C framework for enhancing sparse single-cell and low-depth bulk Hi-C maps while retaining local domain structure and broader compartment patterns.

### FISHi-C facilitates the detection of cancer-associated chromatin alterations from low-depth Hi-C data

We next examined whether FISHi-C could support analysis of cancer-associated chromatin alterations in low-depth tissue Hi-C data. We analyzed paired normal and tumor Hi-C data from colorectal cancer tissues^52^, in which sequencing depth varied substantially across samples. BRD3162 showed an approximately 8.2-fold difference in sequencing depth between the paired tissues, whereas BRD3179 and BRD3187 were more evenly sequenced (Fig. 6a). This depth imbalance confounded structural comparisons in BRD3162 (Supplementary Fig. S60a), including compartment-scale analyses (Supplementary Fig. S60b), and obscured the tumor-associated changes reported in the original study (Supplementary Fig. S60c). BRD3162N therefore represented a stringent test of the ability of FISHi-C to recover disease-relevant chromatin features from low-depth data.

**Figure 6.**
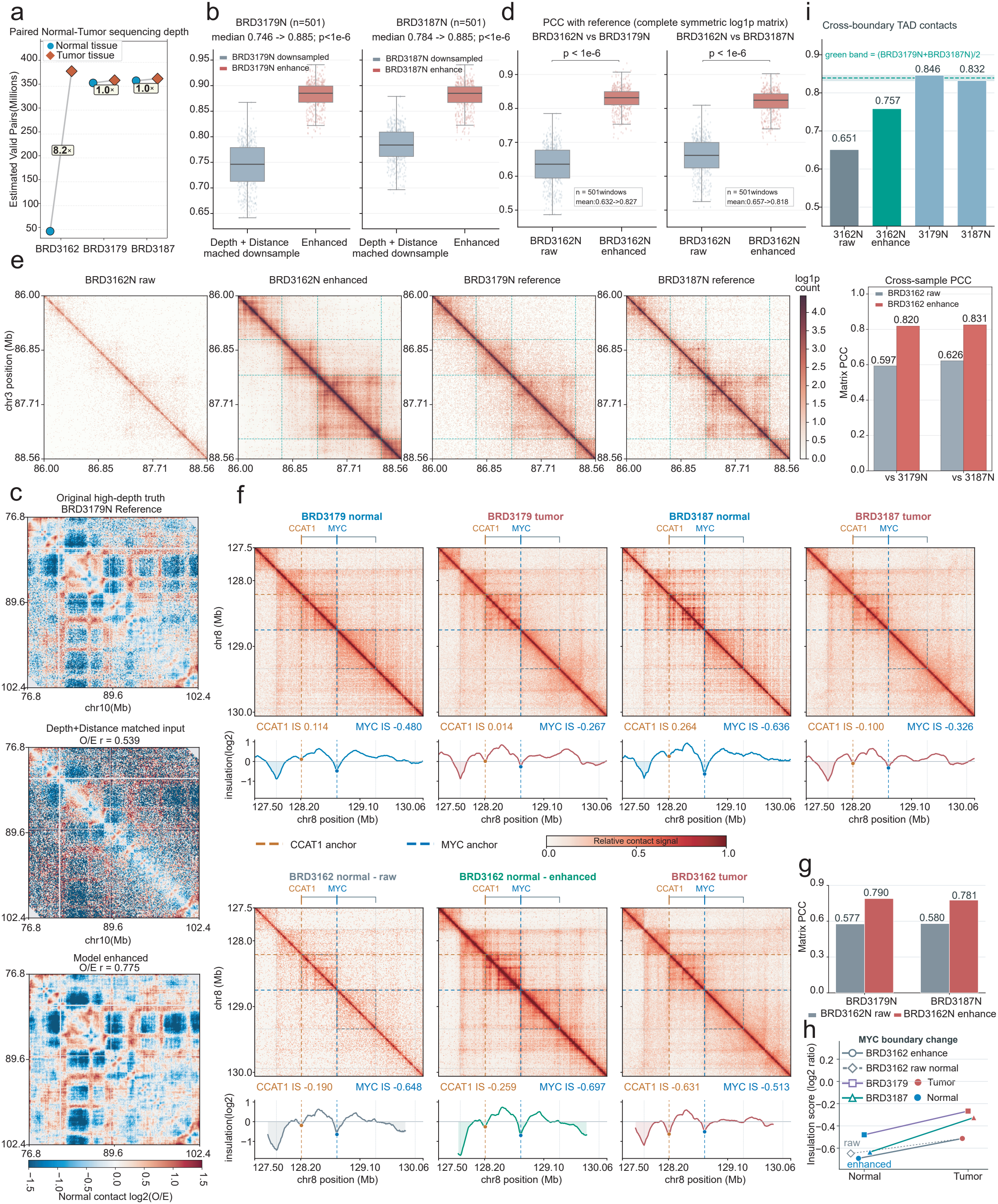
Enhancement of low-depth colorectal Hi-C maps and characterization of CCAT1–MYC chromatin architecture. **a**, Numbers of valid Hi-C read pairs in paired normal and tumour tissues. **b**, Pearson correlations with the original high-depth maps before and after enhancement of BRD3179N and BRD3187N downsampled to match BRD3162N sequencing depth and contact-distance distributions. Evaluation used 501 non-chr12, 2.56-Mb windows per sample. **c**, Representative compartment maps at 100-kb resolution, showing original, depth-matched and enhanced contacts. Heatmaps display log_2_ observed/expected (O/E) contacts; correlations were calculated using untransformed O/E values. **d**, Agreement of raw and enhanced BRD3162N maps with BRD3179N and BRD3187N across the same evaluation windows. In **b**,**d**, correlations were calculated from log_1+_ contacts; boxes show medians and interquartile ranges, and whiskers extend to 1.5 times the interquartile range. Significance was assessed using one-sided paired Wilcoxon tests on chromosome-level mean correlations. **e**, Representative local Hi-C maps, boundaries identified using insulation scores, and correlations with the two normal references. **f**, Hi-C maps and corresponding insulation profiles across the CCAT1–MYC locus in normal and tumour samples, including BRD3162N before and after enhancement. **g**, Pearson correlations of raw and enhanced BRD3162N with the normal references. **h**, Normal-to-tumour changes in insulation scores at the MYC boundary. **i**, Median O/E contacts crossing the CCAT1 boundary. Shading spans the two normal-reference values; the dashed line indicates their mean.

We fine-tuned FISHi-C on colorectal Hi-C data for low-depth contact-map enhancement (See Methods). Because a high-depth map of BRD3162N was unavailable, we first downsampled BRD3179N and BRD3187N to match its contact depth and genomic-distance distribution. Enhancement improved agreement with the corresponding original high-depth maps at both local-contact and compartment scales (Fig. 6b,c and Supplementary Figs. S61–S62), supporting recovery of multiscale contact patterns from low-depth inputs.

Applied to BRD3162N (See Methods), FISHi-C increased concordance with the two other normal samples (Fig. 6d) and produced more clearly defined local domain patterns (Fig. 6e and Supplementary Fig. S63). The number of detected TAD boundaries increased from 934 to 1,115 (Supplementary Fig. S64a). Recovery of the 675 consensus boundaries defined from BRD3179N and BRD3187N increased from 77.63% (524/675) in raw BRD3162N to 88.15% (595/675) after enhancement. When both boundary sets were matched to 934 calls, recovery remained higher after enhancement (83.26% versus 77.63%; Supplementary Fig. S64b). The 308 boundaries detected only after enhancement also showed elevated CTCF signal near their centers in data from the paired tumor tissue, providing complementary support for these boundaries (Supplementary Fig. S64c–e).

We then focused on the *CCAT1–MYC* region, where *MYC* lies near a boundary implicated in colorectal cancer-associated chromatin reorganization^53^. MYC expression was also elevated in tumors in the TCGA colorectal cancer cohort (Supplementary Fig. S66e). In BRD3179 and BRD3187, the *MYC* boundary was weaker in tumors than in matched normal tissues, as indicated by higher insulation scores and reduced boundary prominence (Fig. 6f and Supplementary Fig. S65a,b,d). Enhancement of BRD3162N increased local contact-map concordance with the normal references (Fig. 6g) and accentuated the normal-to-tumor boundary contrast (Fig. 6h and Supplementary Fig. S65c). Differential interaction maps around MYC also showed higher correlations and lower errors relative to the two reference pairs (Supplementary Fig. S65e,f).

A second boundary, approximately 0.5 Mb upstream of *MYC* and colocalized with the long noncoding RNA *CCAT1*, a reported regulator of *MYC*^*54*^, showed stronger insulation in tumors (Fig. 6f and Supplementary Fig. S66a,d). At this boundary, enhancement increased median cross-boundary contacts in BRD3162N from 0.651 to 0.757, closer to the values in BRD3179N and BRD3187N (0.846 and 0.832; Fig. 6i). Local normal contact maps also showed higher correlations with these references and lower errors relative to their mean (Supplementary Fig. S66b,f,g). The resulting tumor-minus-normal patterns agreed more closely with those of both reference pairs, with higher Spearman correlations and lower MAE (Supplementary Fig. S66c).

Together, these analyses support the use of FISHi-C to improve contact-map concordance and the visibility of candidate tumor-associated chromatin changes under unequal sequencing depths, providing a potential computational approach for enhancing Hi-C maps to study tumor-associated three-dimensional chromatin organization.

### FISHi-C recovers cell-type-specific chromatin architecture and structure–transcription associations from sparse mouse brain FISH data

We applied FISHi-C to a mouse brain multiplexed DNA FISH dataset^55^ comprising 62,757 cells with a mean probe-dropout rate of approximately 62% (Supplementary Fig. S67a). Despite this high level of missingness, FISHi-C-imputed profiles more clearly separated neuronal and non-neuronal populations than raw observations (Fig. 7a and Supplementary Fig. S67b). Joint analyses of chromatin and transcriptional profiles also showed improved agreement with annotated cell types, including in an independent FISH dataset^21^ (Supplementary Figs. S68; See ‘Joint analysis of chromatin structure and RNA expression’ in Methods).

**Figure 7.**
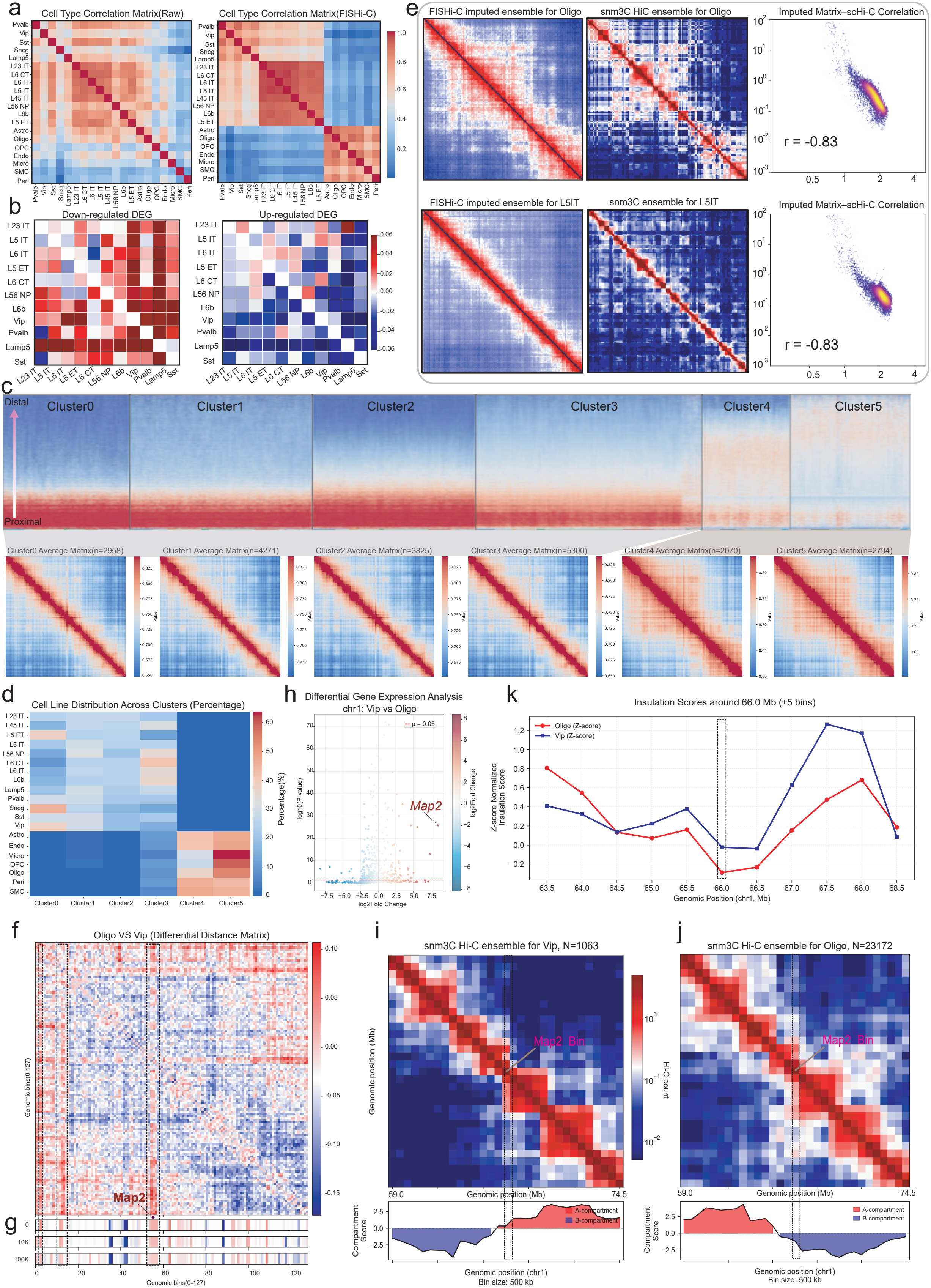
Resolution of cell-type-specific chromatin architectures and structure-regulation coupling at the Map2 locus. **a**, Pairwise correlation matrices from raw (left) versus FISHi-C imputed data (right), showing sharper segregation between neuronal and non-neuronal populations. **b**, Correlation between differential gene expression (down- or up-regulated) and corresponding shifts in A/B compartment scores across brain cell types. **c**, Scale-dependent chromatin contact stratification: Hierarchical clustering of distance-dependent chromatin interaction distributions across six distinct structural clusters post-imputation. **d**, Cell-type distribution across clusters: Percentage distribution of fine-grained brain cell types across the six distance-stratified clusters. **e**, Independent single-cell Hi-C validation: Comparison of FISHi-C imputed ensembles against orthogonal snm3C-seq Hi-C references for Oligo (top) and L5 IT neurons (bottom), paired with scatter calibration plots. **f**, Differential contact matrix: Differential distance matrix (Oligo vs. Vip neurons) highlighting cell-type-specific interaction loci (CTS loci) along with the Map2 locus. **g**, Multi-scale genomic window validation: Genomic alignment tracks across different flanking scales (0, 10, and 100 kb). **h**, Differential expression analysis: Volcano plot of differential gene expression between Oligo and Vip neurons on chromosome 1, identifying Map2 as a top differentially expressed gene. **i**, Epigenetic environment of Map2 in Vip neurons: Ensemble snm3C-seq matrix for Vip neurons at the Map2 locus, aligned with the active A-compartment score track. **j**, Epigenetic silencing of Map2 in Oligo: Ensemble snm3C-seq matrix for Oligo showing a compartment switch of the Map2 locus to the repressive B-compartment. **k**, Cell-type-specific boundary insulation: Line plot comparing the insulation scores around the Map2 window between Oligo and Vip neurons.

Imputed profiles showed cell-type-associated differences in insulation^55^, compartmentalization^55^, and genomic-distance-dependent contacts patterns^56^ (Fig. 7b-d and Supplementary Fig. S69; See ‘FISHi-C recapitulates established principles of neuronal chromatin organization’ in Methods). Cell-type-matched scHi-C ensembles^40^ showed stronger inverse correlations with imputed FISH distances than with raw observations (Fig. 7e and Supplementary Figs. S70-S71). Imputation also made boundary-associated transcriptional enrichment more apparent across the examined cell types^40,55,57^, which was not observed in the raw data (Supplementary Fig. S72a).

To examine the recovered differences at individual loci, we compared Vip+ inhibitory neurons and oligodendrocytes (Oligo) in the assayed chromosome 1 region. FISHi-C revealed clearer differential interaction patterns than raw observations, including loci with stronger inferred interactions in Vip+ neurons than in Oligo, designated cell-type-specific interaction loci (CTS loci; Fig. 7f and Supplementary Fig. S72b). These loci also showed higher contacts in Vip+ neurons in orthogonal scHi-C data (Supplementary Fig. S72d). The inferred interaction differences aligned more clearly with differential gene expression from paired scRNA-seq than did the raw profiles, across the evaluated gene-assignment windows (0, 10 or 100 kb) (Fig. 7f,g), whereas this association was not detected in the raw FISH data (Supplementary Fig. S72b,c).

We next examined individual differentially expressed genes to determine whether the recovered interaction differences were accompanied by local and higher-order changes in chromatin organization. *Map2*, one of the most strongly differentially expressed genes in this region, overlapped a CTS locus (Fig. 7f,h). Orthogonal snm3C-seq Hi-C maps^40^ placed Map2 into a TAD boundary (Fig. 7i, j; Supplementary Fig. S73a). In Vip+ neurons, the *Map2* locus displayed increased local contact density and was located in the transcriptionally active A compartment, consistent with its higher expression. In contrast, Oligo exhibited stronger boundary insulation, reduced local contacts, and a shift of the locus to the B compartment, accompanied by lower *Map2* expression (Fig. 7i-k; Supplementary Fig. S73b). Statistical analyses further identified significant compartment switching and insulation remodeling at this locus (Supplementary Fig. S74), suggesting that differential *Map2* expression may be associated with coordinated changes in local and higher-order chromatin organization.

To assess whether these structure–transcription associations extended genome-wide, we compared the directional concordance between cell-type-specific chromatin and transcriptional differences. FISHi-C-imputed data generally showed greater concordance than raw observations or shuffled controls (Supplementary Fig. S75a; See Methods). Loci identified separately in FISHi-C and orthogonal scHi-C data using the same RNA–chromatin matching criterion showed a mean chromosome-specific positional overlap rate of 89% (Supplementary Fig. S75b). These results suggest that FISHi-C helps reveal cell-type-associated structure–transcription relationships across the genome.

Thus, FISHi-C increases the completeness of highly sparse chromatin-tracing data, enabling analyses of structure–transcription associations undetectable in raw observations. This demonstrates that structural imputation under extreme missingness is not merely a technical refinement but a prerequisite for mapping 3D genome organization to gene regulation at single-cell resolution.

## Discussion

Multiplexed DNA FISH and Hi-C provide complementary views of 3D genome architecture. Hi-C measures genome-wide contact frequencies but infers spatial topology indirectly, whereas multiplexed DNA FISH provides direct single-cell coordinates but remains constrained by limited genomic coverage and stochastic probe dropout. Despite this complementarity, these modalities are generally analyzed separately, and a unified framework for learning transferable representations across imaging- and sequencing-based measurements has been lacking.

Here we present FISHi-C, a cross-modal foundation model for reconstructing biologically relevant 3D genome organization from sparse FISH and Hi-C measurements. By learning shared representations from imaging- and sequencing-derived data, FISHi-C addresses the distinct forms of missingness and sparsity that limit each modality. Across the datasets examined, the model imputed missing FISH observations and transferred to the enhancement of independent single-cell and bulk Hi-C data. The reconstructed profiles preserved chromatin features at multiple scales, including compartments, TAD boundaries, loops, and cell-to-cell conformational variation, while supporting downstream analyses of the relationship between chromatin organization and transcription. These results suggest that structural information learned across modalities can compensate, at least in part, for the distinct forms of sparsity encountered in imaging and sequencing assays.

Several design choices contributed to model performance. Multi-type masking with a context-aware mixture-of-experts architecture to capture diverse missingness and structural patterns. Pretraining on approximately 3.6 million chromatin fragments derived from imaging and sequencing data across more than 90 cell lines and multiple species enables FISHi-C to learn broadly transferable cross-modal representations. LoRA-based adaptation, and weighted least-squares embedding further support task-specific enhancement and 3D coordinate reconstruction, as confirmed by ablation analyses.

Beyond its technical advantages, FISHi-C demonstrated broader biological utility at both the imaging and sequencing levels, enabling the recovery of incomplete FISH measurements and facilitating the analysis of disease-associated chromatin alterations in low-coverage patient-derived Hi-C data.

At the sequencing level, FISHi-C generalized to both single-cell Hi-C/Micro-C and low-depth bulk Hi-C data. In single-cell datasets, enhancement improved concordance with orthogonal 3D genome measurements and population-level chromatin features while preserving higher-order organization, including A/B compartments. FISHi-C also addressed the technical variability of clinically derived Hi-C data, for which the performance of existing enhancement methods on naturally low-coverage patient samples remains insufficiently established. In a colorectal cancer dataset with an 8.2-fold sequencing-depth imbalance, FISHi-C mitigated depth-associated biases, improved TAD boundary recovery, and made the inferred alterations at the MYC and CCAT1 loci more consistent with those observed in two independent patient pairs. These findings demonstrate the applicability of FISHi-C across sequencing-based assays and support its potential utility for investigating disease-associated chromatin alterations in heterogeneous patient-derived Hi-C data.

At the imaging level, FISHi-C recovered cell-type-associated chromatin scaling, boundary insulation, and structure-transcription associations from mouse cortical FISH data with an average probe-dropout rate exceeding 62%. At the Map2 locus, the reconstructed profiles linked cell-type-specific transcription to coordinated differences in local contacts, boundary insulation, and compartment state. Concordance with orthogonal scHi-C and transcriptomic data further supported the biological relevance of these recovered patterns.

Several limitations should be considered. First, the absolute spatial accuracy of reconstructed coordinates remains bounded by the physical resolution of input FISH probes (~20 kb); thus, fine-scale nucleosomal positioning cannot be resolved. Second, the foundation model paradigm relies heavily on large-scale reference datasets, and performance may require targeted domain adaptation for underrepresented biological contexts, such as early embryogenesis or densely compacted heterochromatin. Third, while pretraining is computationally intensive, we anticipate that future sparse-activation architectures and knowledge-distillation pipelines will substantially reduce deployment barriers. Looking forward, integrating multiplexed FISH with orthogonal perturbation modalities (e.g., live-cell imaging, CRISPR-based architectural editing, or spatial transcriptomics) will provide rigorous benchmarks for causal structure–function modeling.

Overall, FISHi-C establishes a framework for learning transferable structural representations from complementary imaging- and sequencing-based measurements of the 3D genome. By transforming sparse and incomplete observations into more complete, quantitatively analyzable representations, FISHi-C enables the recovery of multiscale chromatin architecture and its relationships with cellular transcriptional states. More broadly, this work suggests that multimodal foundation models can provide a general computational strategy for integrating heterogeneous observations of genome organization and may facilitate systematic investigation of structure-function relationships across cell states, development, disease, and evolution.

## Methods

### Construction and standardization of the FISHi-C training corpus

We integrated three types of 3D genomic data: Hi-C contact maps, DNA FISH coordinates, and 3DG coordinates.

- **Hi-C**. We curated 483 Hi-C experiments from the 4D Nucleome (4DN) Data Portal, spanning human, mouse, zebrafish, and chicken and totaling 1.466 TB. The human data comprised 61 cell lines from 26 tissue types, and the mouse data comprised 28 cell lines from 18 tissues; accession identifiers are listed in Supplementary Table1. Each experiment was separated by chromosome, and 64 × 64 genomic fragments were extracted along the diagonal at 50-kb resolution. At chromosome ends containing fewer than 64 bins, overlapping windows were used to obtain fragments of uniform length.
- **DNA FISH**. We collected 99 FISH datasets from 4DN, allocating 83 to model pretraining and 16 to downstream fine-tuning (Supplementary Table1). We retained cells with less than 10% missing coordinates and filled the remaining missing XYZ coordinates by linear interpolation. The coordinate data were divided into 64 × 3 fragments with a sliding window and converted to 64 × 64 pairwise Euclidean distance matrices; overlapping windows were used at chromosome ends containing fewer than 64 loci.
- **3DG**. We integrated published 3DG datasets from four studies comprising more than 2,000 human and mouse cells (GEO: GSE240128, GSE117876, GSE162511, and GSE278191; Supplementary Table1), all processed at 20-kb resolution. The 96 cells from GSE278191 were used for model fine-tuning and evaluation. Because 3DG data use the same XYZ coordinate representation as FISH and do not contain FISH probe-dropout patterns, we extracted 64 × 3 coordinate fragments from each chromosome and converted them to 64 × 64 distance matrices, using overlapping windows at chromosome ends.

Together, the processed Hi-C, FISH, and 3DG datasets yielded approximately 3.6 million fragments for FISHi-C pretraining.

### Normalization of multimodal 3D genomic data

We used data-type-specific normalization to place sequencing- and imaging-based measurements on comparable numerical scales. Hi-C contact maps were min-max normalized, whereas DNA FISH and 3DG distance matrices were transformed with a Gaussian kernel.

For each Hi-C contact matrix, min-max normalization mapped raw contact counts to the interval [0,1]:

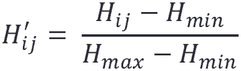

- *H*_*ij*_ represents the raw contact count between loci *i* and *j*.
- *H*_*min*_ and *H*_*max*_ denote the global minimum and maximum values within the matrix, respectively.
- 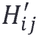denotes the normalized contact intensity and ranges from 0 to 1.

For physical distance matrices derived from single-cell FISH or 3DG coordinates, overall spatial scales differed among cells. We therefore applied the following

Gaussian-kernel transformation:

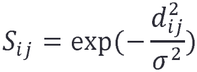

- *d*_*ij*_ denotes the Euclidean distance between loci i and j.
- *σ* is an adaptive scale factor defined as the median of the nonzero upper-triangular elements of the distance matrix for each cell, thereby accounting for differences in overall volume or extension.
- *S*_*ij*_ is the transformed spatial similarity in the interval (0,1], with larger values indicating closer spatial proximity.

These transformations placed the three data types on a common numerical scale for model input.

### FISHi-C architecture

FISHi-C training comprised pretraining and fine-tuning. During pretraining, the model learned representations from multimodal 3D genomic data through a multi-type masked reconstruction objective. During fine-tuning, these representations were adapted to individual downstream tasks.

### 1. Multi-type Masked Diffusion Model

#### 1.1 Forward Process

The model adopts a Multi-type Masked Diffusion Model (MMDM) framework. Unlike conventional diffusion models that add Gaussian noise, MMDM applies synthetic masks to progressively hide portions of the input data. At timestep t ∈{0, 1,…, T}, where T = 1000, the mask ratio is:

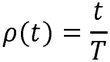

Given mask ratio *ρ*(t), a binary mask m is sampled from a strategy-dependent distribution:

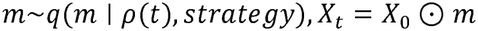

Unlike cumulative diffusion (e.g., DDPM), each timestep independently generates a new mask. The observed data at time *t* is *X*_*t*_ = *X*_0_ ⊙ *m*, where elements are Unlike cumulative diffusion (e.g., DDPM), each timestep independently generates a masked (set to zero) according to the sampled mask *m*.

### 1.2 Masking Strategies

#### 1.2.1 Stripe mask for FISH probe dropout

Number of masked bins:

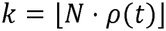

The mask is defined as:

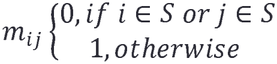

where *S* ⊂ {0, 1, …, *N* − 1} with |*S*| = *k* is the set of randomly selected masked bin indices. When bin *i* is masked, all distances involving bin *i* are lost, creating a cross-shaped pattern in the distance matrix.

#### 1.2.2 Patch mask for bulk Hi-C missingness^27^

The patch mask divides the *N × N* matrix into *P × P* non-overlapping blocks of size *p × p*, where p is the patch size (default p = 8):

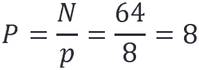

The number of patches to retain is:

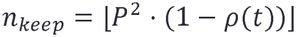

A total of *n*_*keep*_ patches are retained, and the remaining *P*^*2*^ *− n*_*keep*_ patches are fully masked. Each retained patch (*a, b*) covers rows [*a* ·*p*: (*a* + 1) · *p*], and columns [*b* · *p*: (*b* + 1) · *p*].

#### 1.2.3 Point mask for stochastic scHi-C sparsity

The point mask independently masks each matrix element with probability rho(t). To preserve symmetry (required for distance matrices), a symmetric noise matrix is generated:

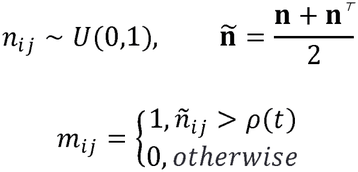

The diagonal is always preserved (*m*_*ii*_ = *1* for all *i*), since self-distances are always zero and carry no information.

## 2. U-Net Backbone Architecture

### 2.1 Sinusoidal Time Step Embedding

The diffusion timestep t is encoded using a sinusoidal embedding similar to the positional encoding in Transformers:

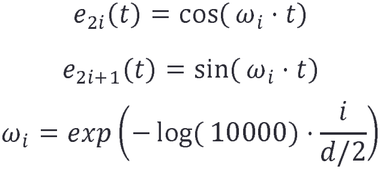

where *d* = *256* is the embedding dimension and *i* ∈ {0,1, …, *d*/2 − 1}. The embedding is then projected through a two-layer MLP with SiLU activation:

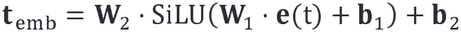

where **W**_1_ ∈ ℝ^*d*×*d*^, **W**_2_ ∈ ℝ^*d*×*d*^. The time embedding *t* _*emb*_ is added to the feature maps of every residual block via adaptive group normalization.

### 2.2 Residual Block

Each residual block consists of two 3 × 3 convolution layers with group normalization (GN) and SiLU activation:

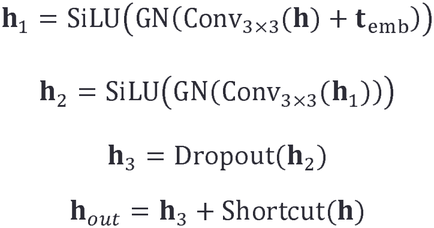

Group normalization divides channels into groups of 32 and normalizes within each group. The time embedding is added after the first convolution via a linear projection.

### 2.3 Self-Attention Block

Attention blocks are inserted after the residual blocks at levels 3 and middle. Multi-head self-attention is computed as:

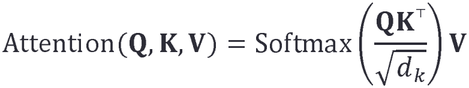

where *d*_*k*_ = *C/n*_*heads*_ and *n*_*heads*_ *=*4. The query, key, and value matrices are obtained by linear projections of the input features.

### 2.4 Encoder-Decoder Structure

Level 0: 64 channels, 64 × 64 spatial, 2 residual blocks

Level 1: 128 channels, 32 × 32 spatial, 2 residual blocks

Level 2: 256 channels, 16 × 16 spatial, 2 residual blocks + BioPriorMoE

Level 3: 512 channels, 8 × 8 spatial, 2 residual blocks + Attention + BioPriorMoE

Middle: 512 channels, 8 × 8 spatial, 2 residual blocks + Attention + BioPriorMoE

Decoder: Mirrors encoder with skip connections. Levels 0-1 include BioPriorMoE blocks.

Downsampling is performed via 2 × 2 strided convolution (stride = 2), and upsampling via nearest-neighbor interpolation followed by 3 × 3 convolution. Skip connections concatenate encoder features with decoder features at corresponding resolutions.

## 3. Biological Prior Computation

Three structure-informed priors are computed from the observed regions of the distance matrix to guide mixture-of-experts routing. These priors summarize short-range organization, signal discontinuities, and observation density.

### 3.1 Short-Range Prior (LocalDiag)

The short-range prior encodes the expectation that spatial proximity decays exponentially with genomic distance (reflecting polymer physics of chromatin):

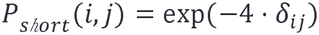

where *δ*_*ij*_ = |*i*−*j*|*/*(*N*−*1*) is the normalized genomic distance between bins *i* and *j*. This prior is highest along the diagonal and decays rapidly off-diagonal, reflecting the contact probability decay observed in Hi-C and FISH experiments.

### 3.2 Boundary Prior (StructureDet)

The boundary prior detects signal discontinuities that may correspond to TAD boundaries or compartment transitions:

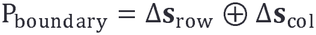

Where 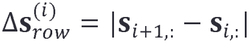 and Δ**s**_*col*_^(*j*)^ = |**s**_:,*j*+1_ − **s**_:,*j*_|are the row-wise and column-wise absolute differences of the observed signal, and ⊕ denotes broadcasting addition. High values indicate sharp transitions in the distance pattern.

### 3.3 Sparsity Prior (SparseFill)

The sparsity prior encodes the pattern of missing data itself, providing information about which regions are well-observed versus poorly observed:

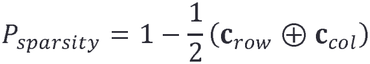

where 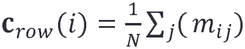 and 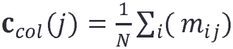 are the row-wise and column-wise observed coverage vectors. This prior is highest in regions where both the row and column have high observed coverage.

The three prior maps [*P*_*short*_, *P*_*long*_, *P*_*boundary*_, *P*_*sparsity*_] are concatenated into a 3-channel tensor *P*∈ ℝ^4×*N*×*N*^ and used to condition the MoE router and experts.

## 4. Mixture of Experts (MoE)

### 4.1 Overview

MoE blocks are inserted at strategic locations in the U-Net (encoder levels 2-3, middle, and decoder levels 0-1). Each block contains 3 specialized experts guided by biological priors:

- LocalDiag Expert: Captures local spatial patterns along the diagonal (near-neighbor interactions)
- Structure Expert: Detects and propagates signals across structural transitions (TAD boundaries)
- SparseFill Expert: Handles large masked regions by propagating information from observed areas

### 4.2 Task Condition Encoder

A task token is computed from the time embedding, mask ratio, mask pattern statistics, and biological prior summaries:

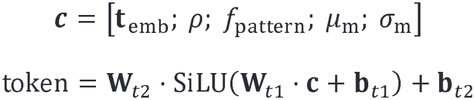

where **W**_*t*1_ ∈ ℝ ^128×*D*^, **W**_*t*2_ ∈ ℝ ^*D*×128^, *D* = *d*_channel_ + 4 + 1, and f_pattern is the mask pattern feature extracted via average and max pooling of the mask.

### 4.3 Shared Trunk

All experts share a common trunk computation that processes the input features with a 3×3 convolution, group normalization, and SiLU activation:

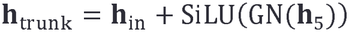

Where **h**_5_ is the input after a 1×1 convolution for channel alignment. The shared trunk provides a common feature representation that all experts refine.

### 4.4 Router Mechanism

The router computes a logit for each expert from the pooled feature representation and task token:

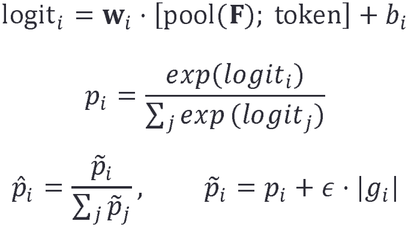

where *g*_*i*_ is the gradient of the top−*k* selection function (encouraging exploration). Each sample is processed by only *k=*2 out of 3 experts via top-k routing.

### 4.5 Expert Architectures

#### 4.5.1 Short-Range Expert (LocalDiag Expert)

This expert combines depthwise convolution: convolution (capturing channel-wise local patterns) with a banded 5×5 convolution:

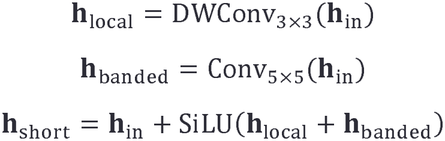

The depthwise convolution processes each channel independently, while the 5×5 convolution captures cross-channel local patterns within a 5-bin window along the diagonal.

#### 4.5.2 Boundary Expert (StructureDet Expert)

This expert uses asymmetric convolutions to detect horizontal and vertical signal transitions:

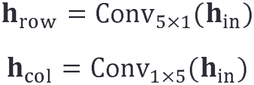

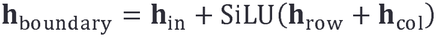

The 5 × 1 kernel detects row-wise transitions (horizontal boundaries), while the 1×5 kernel detects column-wise transitions (vertical boundaries). Together they capture TAD boundary signals in both orientations.

#### 4.5.3. Sparsity Expert (SparseFill Expert)

This expert propagates information from observed regions into masked holes using observed weighted average pooling and dilated convolutions:

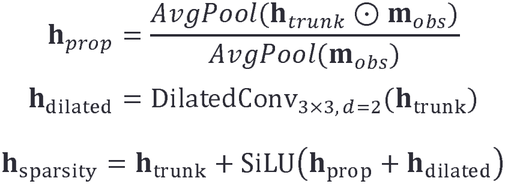

The observed-weighted average pooling **h**_prop_ computes the mean of observed features weighted by the observed mask *m*_*Obs*_, effectively spreading observed information into masked regions. The dilated convolution (dilation = 2) captures a wider context for long-range propagation.

### 4.6 Expert Combination

The outputs of the selected experts are combined using the normalized routing weights:

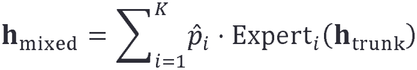

where *K =*2 is the number of selected experts. The mixed output is then processed through group normalization and added as a residual connection:

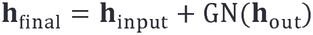

### 4.7 Load Balancing Auxiliary Loss

To prevent expert collapse (where one expert dominates), an auxiliary loss encourages balanced expert utilization:

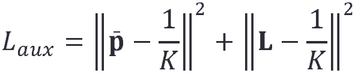

where 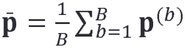 is the average routing probability across the batch, and 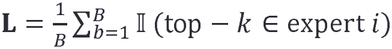 is the fraction of samples assigned to each expert.

## 5. Loss Functions

The total training loss is a weighted combination of four terms:

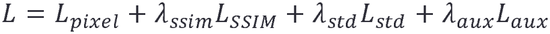

### 5.1 Pixel-wise Loss on Masked Regions

The primary loss computes the L1 error only on the masked (unobserved) positions:

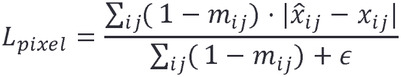

The loss is evaluated at masked positions, focusing optimization on reconstruction of unobserved values rather than reproduction of observed entries.

### 5.2 Structural Similarity (SSIM) Loss

The SSIM loss encourages structural consistency between the predicted and ground truth distance matrices. It is computed using a sliding window (default 11 × 11) as:

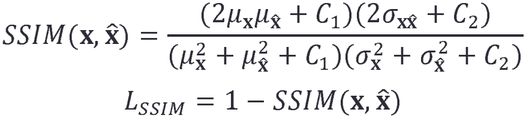

Where *μ*_*x*_ and 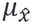 are local means, *σ*_*x*_ and 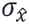 are local standard deviations,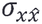 is the local cross-covariance, and *C*_1_ *=*0.01^2^,*C*_2_ =0.03^2^ are stability constants.

### 5.3 Standard Deviation Loss

The std loss prevents the model from collapsing to a constant prediction by penalizing predictions with lower variance than the ground truth:

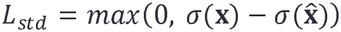

### 5.4 Loss Weights

Default weights: *λ*_*ssim*_ *=*1.0, *λ*_*std*_ *=*0.1, *λ*_*aux*_ *=*0.01.

## 6. Inference

### 6.1 Direct Imputation

During inference, the mask ratio rho determines the diffusion timestep *t = ρ * T*.

The model performs a single forward pass:

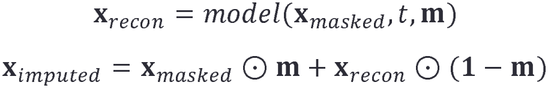

Observed values are preserved from the input, and masked regions are filled with the model reconstruction.

### 6.2 Iterative Refinement

Optionally, the model can iteratively refine predictions by re-masking and re-predicting:

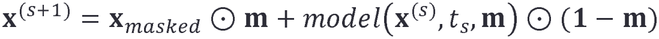

where s indexes the refinement iteration. In practice, a small number of iterations (s = 1-3) provides diminishing returns.

## 7. Low-Rank Adaptation (LoRA)

For parameter-efficient fine-tuning, LoRA is applied to linear and convolutional layers. The weight update is decomposed into low-rank matrices:

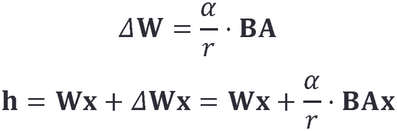

where *r* is the rank, *α* is the scaling factor, **A** ~ *Kaiming*_*uniform*_, and **B** = **0**(*zero* − *initialized*). The base weights W are frozen during fine-tuning. For convolutional layers, A and B are applied as 1 × 1 convolutions before and after the original convolution kernel. The number of trainable parameters is reduced from *O*(*d*_*in*_ × *d*_*out*_) to *O*(*r* · (*d*_*in*_ + *d*_*out*_)).

## 8. Evaluation Metrics

### 8.1 Pearson Correlation Coefficient (PCC)

PCC is computed at the imputed (previously masked) positions to measure linear correlation between predicted and ground truth distances:

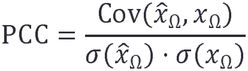

where *Ω* = (*i, j*): *m*_*ij*_ = 0 is the set of masked positions, Cov(·) denotes covariance, and *σ* denotes standard deviation. PCC ∈ [−1, 1], with 1 indicating perfect correlation.

### 8.3 Mean Squared Error (MSE)

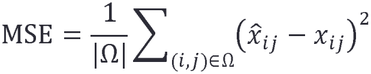

### 8.3 Mean Absolute Error (MAE)

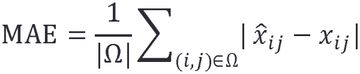

### 8.4 Insulation Score Correlation

The insulation score measures the boundary strength at each genomic position by computing the mean interaction across a sliding window:

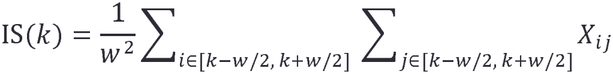

where w is the window size (default w = 10). The Pearson correlation between the insulation scores of the predicted and ground truth matrices measures how well the model preserves TAD boundary structure.

## 9. Training Configuration

| **Parameter** | **Value** |
|---|---|
| Input size | 64 x 64 |
| Input channels | 1 (normalized distance matrix) |
| Base channels | 64 |
| Channel multipliers | (1, 2, 4, 8) |
| Residual blocks per level | 2 |
| Time embedding dimension | 256 |
| Total timesteps (T) | 1000 |
| Number of experts | 3 (LocalDiag, StructureDet, SparseFill) |
| Top-k experts | 2 |
| Expert dropout | 0.0 |
| Batch size | 32 |
| Learning rate | 1 x e-4 |
| Optimizer | AdamW |
| Gradient clipping | 1.0 |
| LoRA rank | 8, *α*= 16 |

### Weighted Least Squares (WLS)

The ultimate goal of FISH data imputation is to reconstruct the 3D spatial coordinates of loci with missing probes. To achieve this, FISHi-C incorporates a coordinate imputation module based on Weighted non-linear Least Squares (WLS). This module infers the coordinates of missing loci by leveraging both the completed distance matrix from FISHi-C and the available coordinate information. Specifically, the coordinate prediction for an unknown point ***p*** ∈ *R*^3^ is formulated as a weighted nonlinear least squares optimization problem. Given anchor points *A* = {***a***_1_, …, ***a***_*m*_} and distances ***d*** = {*d*_1_, …, *d*_*m*_} (from *I*_*refine*_), the objective is to minimize the residual error:

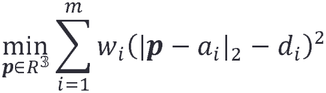

Distance-dependent weighting was used to improve numerical stability. A safety threshold *ϵ* = 10^−6^ defines 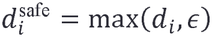, and weights are computed as 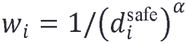 with *α* = 0.3. Normalized weights *ŵ*_*i*_ = *w*_*i*_ / (∑_*j*_ *w*_*j*_ + *δ*) (where *δ* = 10^−10^) define the residual vector ***r***(***p***):

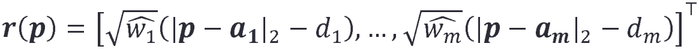

The problem 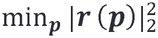 is solved with the Levenberg-Marquardt algorithm and initialized at the weighted centroid ***p***^(0)^ = ∑ ***a***_*i*_ *ŵ*_*i*_ / ∑ *ŵ*_*i*_. Iterative updates solve

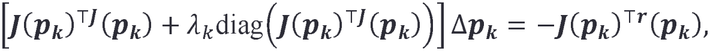

until the convergence criterion |*Δ****p***_*k*_|_2_ *<* 10^−8^ is met or the residual improvement falls below the specified threshold.

The two-stage procedure first predicts coordinates from observed anchors and then jointly refines them with predicted points weighted by 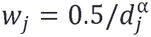. Gradient The two-stage procedure first predicts coordinates from observed anchors and then clipping, distance protection |***p*** *−* ***a***_*i*_|_2_ ≥ 10^−8^, and handling of undefined values were applied during optimization.

We then used generalized Procrustes analysis (GPA) to remove rotational and translational differences between the predicted coordinates and observed reference points. By minimizing the squared distances between reference points *P*_*known*_ and predicted points *P*_*pred*_, we estimated the rotation matrix *R* and translation vector *T*:

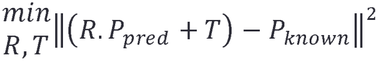

To compute *R*, we constructed the covariance matrix 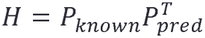 and performed singular value decomposition (SVD):

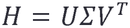

The unconstrained rotation matrix was first obtained as *R = VU* ^*T*^. To exclude mirror reflections, we imposed det(R) = 1 and retained rotations that preserve chirality.

### Construction of FISH benchmarks and masking schemes

For benchmarking, we retained FISH cells with less than 10% locus dropout and filled residual missing XYZ coordinates by linear interpolation. These interpolated conformations were used as reference estimates for model fine-tuning and evaluation. Within each dataset, cells were divided into training (70%), validation (10%), and test (20%) sets.

We evaluated three masking settings: (i) across cell lines, 50% of loci were randomly masked in each cell line; (ii) across dropout rates, 30%-80% of loci were randomly masked; and (iii) across dropout patterns, random masking was compared with contiguous masking of 3, 5, 7, or 10 adjacent loci at 50% total missingness.

At inference, FISHi-C first completed the masked distance matrix, after which WLS was used to infer the missing coordinates.

Evaluation using matrix similarity, reconstruction error, insulation scores, and 3D coordinates

We assessed single-cell imputation using four groups of metrics:

1. Global statistical consistency (Pearson and Spearman correlation coefficients), to quantify the overall concordance between spatial proximity matrices at the whole-matrix level;
2. Matrix-level reconstruction error (root mean squared error, RMSE), to measure reconstruction accuracy at the pixel (locus-pair) level;
3. Hi-C feature fidelity (insulation scores), to evaluate the recovery of higher-order chromatin architecture, such as TAD boundaries, in single cells;
4. 3D geometric fidelity (curvature-based Spearman correlation and root mean square deviation, RMSD), to assess the geometric accuracy of reconstructed single-cell 3D coordinates.

For each cell in the test set, we computed all four metrics and then averaged each metric across cells. The resulting summary statistics were used to generate ranking plots for integrated comparison and analysis.

### Assessing reconstruction accuracy using RMSD and RMSE

RMSD and RMSE are equivalent when applied to the same set of Euclidean coordinate errors; we therefore report RMSD for 3D coordinate reconstruction. For each cell, RMSD is defined as:

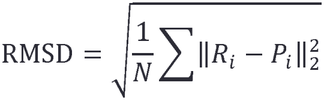

where *R*_*i*_ denotes the reference coordinate of locus i in R = {R1, R2, R3, …, Ri}, *P*_*i*_ denotes the corresponding predicted coordinate in P = {P1, P2, P3, …, Pi}, ||·|| denotes Euclidean distance, and N is the number of loci. Smaller RMSD values indicate closer agreement between predicted and reference coordinates.

### Computation of insulation score

We adopted the TAD-calling strategy developed by Su et al. for multiplexed DNA FISH data^19^, which computes a normalized insulation score from spatial Euclidean distance matrices using a sliding-window approach. Briefly, for each genomic locus *i*, a window is placed around *i* to define left and right neighboring regions. Within this framework, we compute effective distances for intra-domain (within-window) and inter-domain (across-window) interactions, and then derive a normalized insulation score. Lower insulation scores indicate stronger insulation at locus *i*.

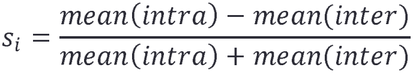

### Computation of local curvature

We quantified local curvature to compare the bending geometry of predicted and reference chromatin trajectories. For each internal locus *i*, we calculated curvature from the angle between the two segments connecting it to its adjacent loci and their local arc lengths. Specifically, *θ*_*i*_ denotes the angle between adjacent segments, and *l*_*i*−1_ and *l*_*i*_ denote the segment lengths on either side of locus *i*; local curvature is defined as:

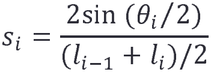

For terminal loci lacking complete neighborhood information, curvature was not defined and was set to NaN.

### Inference of chromatin compartments from multiplexed DNA FISH

We inferred chromatin compartments from single-cell chromatin imaging data. For each cell, XYZ coordinates were first converted into pairwise spatial distance matrices, which were then aggregated across cells to construct a population-level proximity frequency map. To remove genomic distance–dependent effects, we applied distance-dependent normalization, followed by Gaussian smoothing, and subsequently computed a Pearson correlation matrix.

Principal component analysis (PCA) was then performed on this correlation matrix, and the first principal component (PC1) was taken as the initial compartment signal, with positive and negative PC1 values corresponding to A and B compartments, respectively. Finally, small isolated segments were merged and reassigned to the neighboring dominant compartment to obtain a smoothed A/B compartment annotation.

### Ablation analysis of FISHi-C components

1. Architecture and training: The ablation of FISHi-C variants revealed the contributions of each design components. Removing task-specific fine-tuning or the mixture-of-experts module reduced FISH imputation accuracy. Restricting the model to a single expert or replacing context-dependent routing with random expert assignment also reduced performance (Supplementary Fig. S20a–e). In both bulk and simulated single-cell Hi-C enhancement, the full MoE configuration achieved the highest contact and insulation-profile correlations and the lowest MAE and MSE among the tested configurations (Supplementary Fig. S20f,g), supporting the contribution of specialized experts and context-dependent routing across reconstruction tasks..
2. Masking strategy: Evaluation of the three masking regimes (stripe, patch, point) revealed a performance gradient: single-mask pretraining led to marked degradation on downstream multi-type tasks (Supplementary Fig. S21-S23), while pairwise combinations partially recovered performance but remained inferior to the full three-mask configuration (Supplementary Fig. S22-S23). These results demonstrate that the three masking strategies capture complementary structural characteristics of missing observations, and that their joint integration provides richer structural priors for reconstructing complex multimodal missingness and improving cross-modal generalization.
3. Training data modalities: We compared pretraining on FISH, Hi-C or 3DG alone with joint pretraining on all three modalities (All). Performance was evaluated using PCC, Spearman correlation and RMSE (Supplementary Fig. S24). Joint pretraining tended to yield more favorable results for FISH imputation and several bulk Hi-C metrics, while simulated scHi-C performance was broadly comparable across training modalities.
4. We assessed local structural agreement using diamond-window profiles at multiple scales, together with distance-detrended PCC and local profile RMSE (Supplementary Fig. S25). These analyses suggested that the benefits observed for FISH and bulk Hi-C also extended to local structure beyond the overall genomic-distance trend.
5. Additional reconstruction metrics and configuration selection: We further evaluated MSE, MAE, SSIM and PSNR and examined selected matrix examples (Supplementary Fig. S26). These assessments generally supported the trends above, with more favorable FISH and bulk Hi-C results and broadly similar simulated scHi-C performance. Considering the overall results, we selected joint pretraining as the default FISHi-C configuration.

### Evaluation of 3D reconstruction methods

We converted the reference 3D coordinates (x, y, z) to Euclidean distance matrices and supplied these matrices to reconstruction methods including WLS and FLAMINGO. Reconstructed coordinates were compared with the reference coordinates using RMSD, TM-score, and curvature-based similarity.

We benchmarked the FISHi-C coordinate-reconstruction module against five 3D genome reconstruction methods using 3DG and multiplexed DNA FISH datasets: (i) FLAMINGO (https://github.com/wangjr03/FLAMINGO); (ii) EVRC (https://github.com/mbglab/EVRC); (iii) miniMDS (https://github.com/seqcode/miniMDS); (iv) PASTIS-NB (https://github.com/hiclib/pastis); and (v) LorDG (https://github.com/BDM-Lab/LorDG).

These methods use low-rank matrix completion, error-vector resultant computation, multiscale multidimensional scaling, Poisson-negative binomial modeling, or a Lorentzian objective, providing benchmarks based on distinct reconstruction assumptions.

### Benchmarking coordinate reconstruction algorithms

To decouple spatial reconstruction from matrix completion and rigorously evaluate the coordinate inference module, we isolated the coordinate embedding step using high-fidelity distance matrices generated by the fine-tuned model. We systematically compared the integrated Weighted Least Squares (WLS) (Supplementary Figs. S27a) solver against five representative 3D reconstruction algorithms: FLAMINGO^13^, miniMDS^33^, LorDG^34^, EVR^32^, and PASTIS-NB^35^ (See Methods). In GM12878 3DG data^36^ (n = 96 cells; 20-kb resolution), WLS consistently achieved superior geometric fidelity across root-mean-square deviation (RMSD), TM-score, and local curvature consistency metrics (Supplementary Figs. S27b-e), with LorDG emerging as the closest competitor. Single-cell visualizations further confirmed that WLS faithfully recapitulates native chromatin folding trajectories, whereas alternative approaches frequently introduced topological distortions or artifactual spatial flattening (Supplementary Fig. S27f). At the ensemble level, WLS-reconstructed coordinates yielded TAD boundary profiles with the highest concordance to reference annotations (Supplementary Figs. S27g,h) and preserved Aggregate Peak Analysis^58^ (APA) signatures with minimal deviation from ground-truth chromatin loop strengths (Supplementary Fig. S27i).

On multiplexed DNA FISH datasets, WLS maintained competitive geometric accuracy across diverse cell types, while other algorithm rankings shifted between 3DG and FISH modalities, revealing modality-specific sensitivities in existing algorithms (Supplementary Fig. S28a-d VS Supplementary Fig. S27b-d). In contrast, WLS demonstrated consistent robustness across both data types (Supplementary Fig. S28a-d and Supplementary Fig. S27b-d). Multi-scale validation further confirmed its structural fidelity: WLS-derived chromatin volumes correlated most strongly with original estimates (Supplementary Fig. S28e); compartment profiles exhibited the highest similarity to reference annotations in first principal component (PC1) signals (Supplementary Fig. S29a); the profiles of TAD boundary positions exhibit high concordance with orthogonal Hi-C data (Supplementary Fig. S29b) and insulation-derived boundary strength distributions closely matched reference profiles (Supplementary Fig. S30-S33 and Supplementary Fig. S34a), preserving both boundary localization and functional intensity. Critically, substituting WLS with any external reconstruction algorithm within the full FISHi-C pipeline resulted in consistently lower final coordinate fidelity under 50% missingness (Supplementary Fig. S34b), highlighting the necessity of synergistic optimization between matrix completion and coordinate embedding. These results demonstrate that the WLS embedding step is optimally matched to the structural priors encoded in the completed distance matrices, enabling accurate, multi-scale 3D reconstruction.

### Context-aware routing

We evaluated the context-aware dynamic routing mechanism. Under varying missingness regimes (30%, 60%, and 90%), the router adaptively modulated expert contributions: it prioritized LocalDiag and StructureDet at lower dropout rates to preserve fine-scale topology, while progressively shifting weight toward SparseFill under severe sparsity to interpolate macro-scale structural gaps (Supplementary Fig. S20c), demonstrating that the framework autonomously learns a hierarchical recovery policy that dynamically balances local topological fidelity with global spatial continuity in response to data degradation. Replacing this adaptive gating with random expert assignment substantially impaired imputation fidelity (Supplementary Fig. S20d), demonstrating that dynamic, context-dependent routing is critical for handling heterogeneous dropout patterns.

### Computation of boundary strength

To identify topological boundaries and quantify their strength from 3D genomic coordinates, we implemented a custom algorithm based on spatial distance matrices. The computational pipeline is summarized as follows:

#### 1. Distance Matrix Construction

For each chromosome, pairwise Euclidean distance matrices (*D*) were computed from the 3D coordinates (*X,Y,Z*) of genomic loci using the scipy.spatial.distance.pdist and squareform functions.

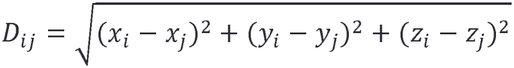

The diagonal elements (self-interactions) were masked as NaN (Not a Number) to exclude them from subsequent analysis.

#### 2. Local Density Comparison (Sliding Window)

Boundary strength was defined by comparing the local density of interactions across putative boundaries. We utilized a sliding window approach to calculate the ratio of interaction frequencies (or inverse distances) on the *trans* (across the boundary) versus *cis* (within the same domain) sides.

Window Parameters: The algorithm employed two window sets: a “short” window (parameters su, sl) immediately surrounding the locus and a “long” window positioned distally.

Ratio Calculation: For each genomic bin *i*, the algorithm calculated the ratio (*R*) of the mean interaction strength in the distal region *V*_*distal*_ to the proximal region *V*_*proximal*_:

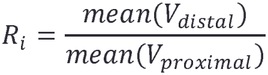

#### 3. Gaussian Smoothing and Noise Reduction

To reduce the effects of sparsity and coordinate noise, the raw distance matrix was smoothed with a Gaussian filter (gb = 0.75 by default) using scipy.ndimage.gaussian_filter.

#### 4. Boundary Strength Definition

The Boundary Strength (*S*) for a specific locus is directly derived from the maximum interaction ratio (*R*) observed at that position. In the implementation, this is represented by the value max(*R*) where a local maximum in the ratio profile is detected (indicating a peak in insulation strength). The algorithm scans for local maxima in the ratio profile where the ratio exceeds a threshold (default cutoff_max = 1.2) and is higher than its neighbors within a specified valley range (default valley = 3 bins).

#### 5. Aggregation and Probability

Across single cells, the final reported Boundary Strength at a specific genomic coordinate is the aggregated score. The code outputs both single-cell scores and a consensus probability, which is the frequency of observing a boundary at that locus across the cell population, weighted by the individual strength scores.

### Computation of TM-score

TM-score is a metric for quantifying the similarity between two 3D structures, originally developed for evaluating protein folds. In contrast to RMSD, TM-score is less sensitive to local deviations and instead emphasizes global folding consistency. In our setting, the imputed and ground-truth 3D coordinates are first subjected to optimal rigid-body alignment using the Kabsch algorithm, which estimates the rotation matrix and translation vector that minimize the RMSD between the two structures. TM-score is then computed from the aligned coordinates as:

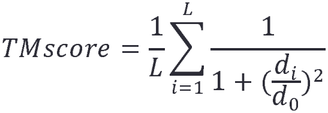

where (L) is the number of genomic loci, (*d*_*i*_) is the Euclidean distance between the (*i*)-th pair of aligned loci, and (*d*_0_) is a length-dependent normalization factor. TM-score ranges from 0 to 1, with values closer to 1 indicating higher structural similarity.

### Estimation of chromatin volume from coordinate data

We estimated single-cell chromatin volume following the strategy implemented in ChromInsight^59^. For each cell, a convex hull was constructed from the set of 3D coordinate points, and the volume of this convex hull was taken as the chromatin volume of that cell.

For each reconstruction method, we calculated the convex-hull volume of the reconstructed structure and compared it with that of the corresponding reference structure using Pearson correlation. The resulting coefficient was used as a volume-concordance metric.

### Aggregate peak analysis of loop strength

We used aggregate peak analysis (APA^58^; average peak anchored) to evaluate the enrichment of spatial proximity at chromatin loop anchors in the reconstructed 3D structures. Briefly, for each target locus pair, we extracted a fixed-size local submatrix (11 × 11 bins) centered on the pair from the single-cell distance matrices. After normalization and outlier removal, all valid submatrices were averaged to generate an aggregate proximity map.

The APA score was defined as the ratio of the central pixel to the mean background signal in the lower-left and upper-right corners of the window. We also calculated the corresponding z-score and P value. These metrics summarize focal proximity enrichment in the reconstructed structures.

### Identification of chromatin loops

We identified chromatin loops using two complementary strategies.

1. HiCCUPS-based loop calling We applied the HiCCUPS^2,60^algorithm with default parameters at 20-kb resolution to call loops from the contact maps.
2. ArcFISH-based loop detection from imaging data

ArcFISH^37^ is designed for multiplexed DNA FISH data and extracts chromatin features, including loops, from imaging coordinates. Its loop-calling module combines a local background model with axis-specific weighting. Under a low-rank assumption for chromatin trajectories, ArcFISH estimates weights for the X, Y, and Z axes and uses them to filter and normalize axis-specific difference matrices. Locus pairs separated by 25-50 kb are used as background, an F-test is performed for each axis, and P values are combined with an aggregated Cauchy test. Candidate loops are filtered at FDR < 0.1 and deduplicated using (p < 1×10LL). ArcFISH is available at https://github.com/hyuyu104/ArcFISH.

### Loop imputation by FISHi-C from 3DG data under two missingness scenarios

The GM12878 3DG dataset contains 96 single cells with complete chromosome-scale 3D coordinates. To increase the number of training examples, we used a fragment-based strategy. For all chromosomes except the target chromosome used for loop imputation (for example, chr3), the 3DG data were divided into non-overlapping 128-bin fragments, yielding approximately 8,000 fragments.

The resulting fragments were randomly assigned to training, validation, and test sets in a 7:1:2 ratio. The target chromosome (for example, chr3) was excluded from this fragment pool, preventing exposure to chr3-derived fragments during training. This chromosome-level separation was used to assess transfer to an unseen genomic region under different loop-masking scenarios.

### Interpretability of loop reconstruction

To interpret the performance of FISHi-C in loop-level reconstruction, we performed attribution analysis across two dimensions: reliance on external context and the recognition of internal features within masked regions. First, importance scoring across non-missing regions revealed adaptive context utilization: when loop anchor information is lost, the model preferentially leverages genomic bins adjacent to masked boundaries (Supplementary Fig. S39b, c), whereas under complete loss of loop interiors, it dynamically expands its receptive field by upweighting distal regions while maintaining proximal reliance (Supplementary Figs. S40b, c). This demonstrates that FISHi-C performs context-aware structural inference rather than mechanical interpolation. Second, single-cell Grad-CAM^61^ analysis (Supplementary Figs. S39a; S40a) showed that the model actively identifies salient interaction signals within masked regions, extending beyond diagonal patterns in the original heatmaps. Together, these findings indicate that FISHi-C integrates external contextual support with internal feature extraction, forming the foundation for effective loop reconstruction.

### Interpretability and feature-attribution analysis

1. Contextual importance scoring by perturbation analysis To quantify dependence on observed context, we perturbed individual non-missing genomic bins under loss of loop anchors or loop interiors and measured the resulting changes in reconstruction. Scores were summarized as two-dimensional heatmaps and one-dimensional profiles at the matrix, coordinate, and fused stages.
2. Single-cell feature attribution using Grad-CAM

We applied Grad-CAM to single-cell reconstructions to identify regions of the output associated with the model prediction. Attribution maps were compared with the reference and masked inputs to determine whether the model attended to off-diagonal interaction signals as well as diagonal structure. Grad-CAM scores describe model sensitivity and should not be interpreted as molecular causality.

### TAD identification from multiplexed DNA FISH data

We applied two complementary methods to identify TADs from multiplexed DNA FISH data.

First, we used FISHnet^38^, which operates on pairwise distance matrices. Distance matrices were binarized across multiple thresholds, and each binary contact map was smoothed with a 2 × 2 window. Network communities were detected by maximizing modularity with a Louvain-like algorithm. Consensus partitions were obtained by optimizing the Rand index across thresholds, and plateau partitions retained across at least four consecutive thresholds were selected and merged, including nested domains.

Second, we used the normalized insulation-score approach described by Su et al.^19^, in which sliding-window insulation profiles are calculated from spatial distance matrices and TAD boundaries are called at local minima.

### Jaccard-based evaluation of TAD boundary recovery

To quantify the ability of different imputation methods to recover TAD boundaries, we randomly masked 50% of loci in the original multiplexed DNA FISH data for cells in the test set (n = 1,432) and reconstructed the missing coordinates using each method. TAD boundaries were then inferred separately from the original complete coordinates and from the imputed coordinates (for example, by identifying local minima in the insulation score profile).

For each cell, the original and imputed TAD boundaries were treated as two binary sets, and their agreement was measured using the Jaccard similarity coefficient, defined as the size of the intersection divided by the size of the union:

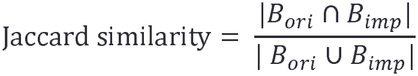

where *B*_*ori*_ and *B*_*imp*_ denote the sets of TAD boundary positions detected from the reference and imputed structures, respectively. Higher Jaccard values indicate greater agreement between the two boundary sets.

### Single-cell–level identification of chromatin conformation subpopulations

We leveraged the imputed single-cell distance matrices to identify subpopulations of chromatin conformations. For each cell, the upper triangle (excluding the diagonal) of its distance matrix was vectorized to obtain a feature vector. Low-variance features were removed, and only highly variable features were retained. We then regressed out technical covariates, including the mean pairwise distance and the number of detected loci per cell, followed by Z-score normalization of the residual features.

We performed principal component analysis (PCA) and used the first 20 principal components to construct a shared nearest-neighbor graph (k = 15; Jaccard similarity as edge weights). Cells were clustered with the Leiden algorithm and visualized with UMAP. For each cluster, the element-wise median distance matrix represented the cluster-level conformation. Analyses were implemented in Python using scikit-learn, umap-learn, and leidenalg.

### Selection of representative cells

To visualize each inferred chromatin-conformation subpopulation, we selected representative cells using a prototype-based procedure. Let 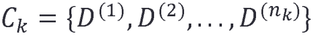 denote the set of pairwise Euclidean distance matrices for all *n*_*k*_ cells assigned to cluster *k*.

1. Structural prototype construction For each cluster *D*_*k*_, we constructed a structural prototype 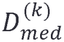 by computing the element-wise median across all member matrices:

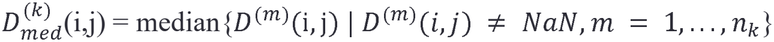

where (i,j) indexes a pair of genomic loci. Element-wise median aggregation reduces sensitivity to outlier conformations and provides a cluster-level consensus matrix.
2. Missingness-aware structural distance To quantify the structural similarity between an individual cell and its cluster prototype while explicitly accounting for locus dropout, we defined a missingness-aware Frobenius distance. For a cell distance matrix *D*_*c*_ and prototype 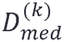, let Ω denote the set of mutually observed locus pairs:

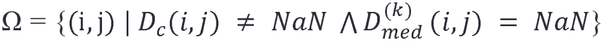

The distance is then computed as the root mean square deviation over Ω:

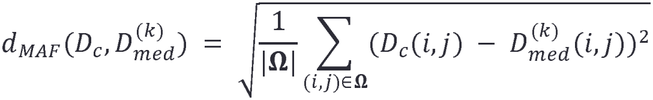

Comparison was restricted to jointly observed entries. Cells were excluded from candidate selection when |Ω| was below 70% of all possible locus pairs.
3. Representative-cell identification For each cluster *D*_*k*_, cells were ranked by increasing distance *d*_*MAF*_ to their prototype 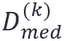. The three cells with the smallest distances were selected for visualization; ties were resolved in favor of cells with higher locus coverage. This procedure selects cells that are close to the cluster-level median while retaining relatively complete measurements.

### Consensus clustering and stability assessment

To minimize biases introduced by any single clustering run and to assess the stability and reliability of the inferred subpopulations, we implemented a benchmarking framework based on consensus clustering and comparison to randomized backgrounds. Clustering quality was quantified using the silhouette score, while stability was evaluated by repeatedly running the clustering procedure 20 times and computing the mean adjusted Rand index (mean ARI) across runs.

### Construction of a shuffled-feature null model

To generate an appropriate randomized control (null model) while preserving the overall distributional properties of the data, we independently shuffled each feature dimension (i.e., each pairwise distance or derived feature) across cells. Specifically, given a covariate-corrected and standardized feature matrix *X* ∈ *R*^*n*×*p*^ (where (n) is the number of cells and (p) is the number of features), we applied the following procedure to each column (j = 1, …, p):

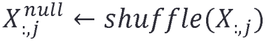

This permutation preserves the marginal distribution of each feature while disrupting its association with cell identity and other features. The shuffled matrix *X*^*null*^ was analyzed with the same consensus-clustering workflow as the observed data, and silhouette scores and mean ARI values were compared between observed and null inputs.

### Benchmark using predefined cluster assignments

We constructed pairwise distance matrices for 96 single cells across chr5:15.86-18.42 Mb and used hierarchical clustering to define three structural groups. Subsequently, for each cell within every cluster, 50% of the XYZ coordinates corresponding to loci in the target interval were randomly masked. Multiple imputation algorithms were then applied to recover the masked loci. For each cluster and each method, imputed cells belonging to the same original cluster were aggregated to construct an ensemble distance matrix. Finally, pairwise Pearson correlation coefficients were computed between the imputed ensemble matrices and the reference distance matrices derived from the original clustering to quantify the structural concordance of each imputation method with the ground-truth cluster architecture.

### Benchmark using unsupervised cluster assignments

Reliance on predefined cluster assignments does not recapitulate realistic sparse-observation conditions, under which chromatin subpopulations must be inferred de novo from unsupervised signals. To address this limitation, we next evaluated each method’s capacity to recover conformational heterogeneity during imputation without access to cluster labels. Specifically, we randomly masked 50% of the spatial coordinates for the same 96 cells, reconstructed the masked coordinates using FISHi-C, and subsequently applied a consensus clustering framework coupled with a randomized background model to rigorously control for algorithmic stochasticity. All analytical parameters were strictly aligned with those used in the preset classification benchmark to ensure methodological consistency. Crucially, predefined cluster labels were completely withheld during all training and inference steps and were retained solely as a held-out gold standard for post-hoc performance quantification, thereby guaranteeing zero information leakage.

### Bulk Hi-C matrix down-sampling (MOLM13)

To simulate lower-depth Hi-C contact maps from high-coverage datasets, a read-level stochastic downsampling strategy was implemented^48,49^. Given an original symmetric N * N dense Hi-C contact matrix M, where each entry *M*_*i,j*_ represents the contact frequency between genomic bin i and bin j:

1. Conversion to Tag-Pair Representation: The upper triangular portion of M (including the diagonal) was flattened into a sequence of genomic locus pairs, generating a total of *T* = *∑*_*i≤j*_ *M*_*i,j*_ contact tags. Each k ∈{1,…,*T*}
2. consists of a coordinate pair (*i*_*k*_,*j*_*k*_).
3. Subsampling: To achieve a target downsampling ratio r (e.g., r = 16), *T/r* tags were uniformly sampled with replacement from the total tag pool.
4. Reconstruction of Downsampled Matrix: The sampled tag pairs were aggregated by coordinate counts to form a downsampled sparse contact matrix 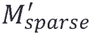 The final downsampled dense matrix M′ was reconstructed by symmetrizing the upper triangular data:

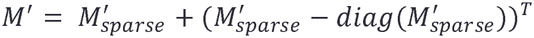

This procedure generated paired lower-depth and high-depth contact maps while preserving the genomic distribution of contacts and introducing sampling noise.

BRD3162N Hi-C Matrix Enhancement Strategy

#### Fine-tuning and data separation

The pretrained FISHi-C model was fine-tuned on colorectal tissue Hi-C data using paired downsampled inputs and their corresponding high-depth contact maps as targets. Intrachromosomal count matrices were binned at 10 kb. BRD3179N chromosome 12 supplied the supervised targets; chr12:70–85 Mb and chr12:105–120 Mb were reserved for validation, and training windows crossing these validation intervals were excluded. BRD3162N chromosome 12 supplied only the contact-depth and distance-distribution statistics used to generate matched low-depth inputs, not a high-depth reconstruction target. BRD3187N was excluded from adaptation and checkpoint selection. Input–target pairs included fixed 8.2-fold thinning and depth/distance-matched thinning. Training used diagonal and off-diagonal 256 × 256 tiles from 512-bin parent matrices, retaining the genomic offset between the two axes. Chromosome 12 was excluded from all downstream performance evaluations.

#### Model adaptation and optimization

The original checkpoint was loaded strictly, and its encoder and middle blocks were retained. The original backbone parameters were frozen; low-rank adaptation (LoRA) modules (rank 8, scaling parameter 16, dropout 0) and a newly initialized task-specific enhancement decoder were optimized. Thus, adaptation transferred pretrained features without updating every original parameter. Optimization used AdamW (learning rate, 10□□; weight decay, 10□□; batch size, 8) with a combined reconstruction, structural-similarity and correlation objective. Training was allowed for up to 30 epochs, with early stopping after at least 12 epochs and six consecutive epochs without validation improvement. The selected checkpoint maximized the equally weighted mean of diagonal and off-diagonal validation distance-stratified Pearson correlations on chromosome 12.

#### Downsampling controls

For depth/distance matching, the BRD3162N count matrix at the same genomic coordinates defined the required number of unique contacts in each distance stratum. Contacts were sampled without replacement from the corresponding BRD3179N or BRD3187N high-depth matrix using multivariate hypergeometric sampling. At 10-kb resolution, stratum edges were 0, 10 kb, 20 kb, 100 kb, 500 kb, 1 Mb, 2 Mb and 5.12 Mb; for a 2.56-Mb window the last stratum contains only available distances. Thus, the sampled upper-triangle contact total and each distance-stratum total exactly matched BRD3162N. Windows with insufficient source contacts in any stratum were excluded using the same coordinates for both samples and both downsampling controls. Matching did not enforce per-bin marginal coverage, individual-pixel counts or exact contact counts at every genomic separation.

#### Window selection and normalization

Local benchmarks used the central 256 bins of each eligible 5-Mb parent interval, corresponding to a 2.56-Mb window. Parent intervals were spaced 5 Mb apart, so evaluated windows did not overlap. The same coordinates were used for the two reference samples and both downsampling controls, and eligibility was determined from observed inputs and sampling capacity before enhancement. Counts were transformed as x = clip[log(1 + count)/s, 0, 1], where s was the 99.9th percentile of log-transformed high-depth training counts. The training-derived scale was held fixed for validation and inference.

#### Inference

After adaptation, model parameters remained fixed. Each BRD3162N diagonal window was normalized using the training-derived scale and processed independently as a complete 256 × 256 input at 10-kb resolution. The predicted normalized matrix was constrained to [0, 1], averaged with its transpose, and converted back using exp(x) − 1 to obtain a nonnegative enhanced contact map. The same enhanced BRD3162N matrix was used for comparisons with both reference individuals. BRD3179N and BRD3187N matrices were used only in subsequent comparisons, not as inputs, templates or matrices blended into the BRD3162N prediction. Local evaluations used the directly predicted windows; they did not require chromosome-wide stitching or infer unobserved interactions between separate windows.

#### Evaluation

Simulated low-depth recovery was evaluated against the corresponding undownsampled map from the same source individual, separately for BRD3179N and BRD3187N. For local contact maps, Pearson correlation was computed on log(1 + count) values, retaining zeros. For BRD3162N, correlations with BRD3179N and BRD3187N at matching coordinates quantified cross-patient concordance. These references were not matched high-depth ground truth for BRD3162N. BRD3179N comparisons used chromosomes held out from dataset-specific adaptation, whereas BRD3187N was excluded from that adaptation and checkpoint selection. Where repeated downsampling was used, seeds were analyzed separately as technical replicates. Windows and contact pixels were not treated as independent patients; chromosome-level aggregation was used for genome-wide statistical comparisons.

#### Compartment-scale analysis

Contacts were aggregated to 100-kb bins and analyzed using a separate resolution-specific checkpoint with 256 × 256 inputs (25.6 Mb per axis). Depth-matched controls used the same without-replacement procedure with distance-stratum edges of 0, 100 kb, 200 kb, 500 kb, 1 Mb, 2 Mb, 5 Mb, 10 Mb and 25.6 Mb. Evaluation used nonoverlapping complete windows outside chromosome 12. Each map was balanced independently by iterative correction using a common input-defined bin mask. For each genomic separation, O/E values were obtained by dividing balanced contacts by their mean at that separation; distances with fewer than 20 valid bin pairs were excluded. Pearson correlation was computed directly on untransformed O/E values using a shared finite upper-triangle mask, excluding the main and first off-diagonals and retaining zeros. The log2(O/E) transform was used only for heatmap display. A Gaussian-only control applied smoothing with σ = 0.6 bin to the matched low-depth input. O/E matrix concordance measures regional compartment-scale structure and does not by itself establish improved biological A/B assignment.

#### TAD boundary calling and concordance

Boundaries were identified from insulation profiles using identical parameters for raw BRD3162N, enhanced BRD3162N, BRD3179N and BRD3187N. For the normalized-insulation caller, let A be the mean of positive upper-triangle contacts within the two flanking regions and B the mean of all contacts across those regions, including zeros. The score was (A − B)/(A + B), and boundaries were local maxima. Each flank contained 20 bins (200 kb); peak prominence, minimum peak separation and minimum width were 0.20, 3 bins and 1 bin, respectively. Scores were computed from count matrices without O/E normalization or smoothing. Calls required complete flanks and a common callable-position mask. Reference consensus boundaries were defined by the midpoints of one-to-one BRD3179N–BRD3187N pairs matched within 20 kb. Recovery was the fraction of consensus sites matched to a query boundary using the same one-to-one tolerance. Raw–enhanced overlap used the same rule. To control for boundary number, enhanced calls were ranked by prominence and restricted to the number of raw calls before recalculating recovery.

### Boundary prominence

Boundary prominence measures how clearly a boundary appears as a local valley in the insulation profile. It is calculated as follows:

1. The total interaction signal within the diamond-shaped region spanning each candidate boundary is calculated.
2. The signal is normalized to the chromosome-wide median:

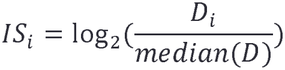
3. The insulation profile is smoothed using a Gaussian filter (*σ* = 1.2 *bins*)
4. Local minima are identified as candidate boundaries, and boundary prominence is calculated as:

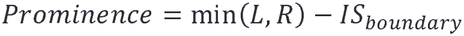

where (L) and (R) represent the local maxima on the two sides of the boundary.

A higher prominence indicates a deeper insulation minimum and therefore a stronger TAD boundary. In this analysis, candidate boundaries were required to have a prominence of at least 0.06. For the MYC boundary, the candidate with the highest prominence within ±20 kb of the expected boundary position was selected.

### Construction of population-level contact maps from single-cell Hi-C data

To construct population-level contact maps for comparison with reconstructed single-cell distance matrices, we aggregated scHi-C matrices across cells of each target cell type and chromosome. Individual-cell matrices were averaged or combined by the median across cells, with the median used to reduce sensitivity to outliers. The aggregate matrix was symmetrized by averaging it with its transpose, followed by diagonal correction and log1p normalization. These maps were used for qualitative and quantitative comparison with FISHi-C-reconstructed distance matrices.

### Integration of compartment scores with differential gene expression

To investigate the relationship between cell type-specific chromatin compartment states and transcriptional regulation, we integrated single-cell compartment scoring with differential expression analysis. Based on pre-annotated chromosome region–gene associations defined by a 100-kb window centered on transcription start sites (TSS), differentially expressed genes (up- or down-regulated) between each pair of cell types were mapped to their corresponding genomic intervals. For these intervals, we extracted compartment scores from both cell types and computed their difference as the score in the reference cell type minus that in the comparator cell type. After filtering extreme outliers, the mean difference across all mapped intervals was calculated as the representative compartment shift score for that cell type pair. Finally, average shift scores across all pairwise cell type comparisons were visualized as a heatmap, revealing the direction and magnitude of compartment state shifts at genomic regions harboring differentially expressed genes. Positive values indicate a relative shift toward compartment A (or away from B) in the reference condition.

### Construction of RNA + structure joint features for cell clustering

For each test cell, we converted FISH coordinates to a pairwise spatial distance matrix and calculated an insulation profile at the specified genomic resolution. For coordinates with missing values, distances and insulation scores were calculated from the observed loci without additional imputation. The insulation vector was concatenated with the RNA-expression vector from the same cell to generate a joint RNA-structure representation for clustering. The same procedure was applied to imputed distance matrices.

### Processing of multi-scale genomic distances

To capture genome–distance relationships across multiple scales—providing higher resolution at short range while still covering long-range contacts—we discretized genomic distances into predefined bins and analyzed their frequency patterns. First, for each spatial interaction, we computed the corresponding genomic distance and assigned it to one of the predefined genomic distance intervals. Second, because the number of effective pairs varies substantially across intervals, raw spatial distances were converted into contact frequencies and then normalized by multiplying the mean frequency in each interval by a weight proportional to that interval’s genomic width, yielding a scale-adjusted summary value.

We then constructed a cell-by-distance-bin matrix describing contact frequency as a function of genomic separation. Cells were grouped by k-means clustering, and the resulting clusters were compared with cell-type annotations.

### Processing of single-cell RNA-seq data

We processed single-cell RNA-seq data following the strategy described by Liu et al^55^. Briefly, raw gene expression counts were first normalized on a per-cell basis so that the total count per cell was equalized across the dataset. The normalized counts were then log-transformed to reduce skewness and stabilize variance. Finally, we applied gene-wise z-score scaling to transform each gene’s expression values to have zero mean and unit variance, thereby removing scale differences across genes and facilitating integrative downstream analyses.

### Joint analysis of chromatin structure and RNA expression

For joint analysis of chromatin structure and transcription, we partitioned chromosomes into genomic intervals and summed the expression of genes assigned to each interval. This interval-level representation provided a common coordinate system for comparisons among cell types.

We calculated mean distance matrices for each cell type and compared structural patterns among cell types. In parallel, interval-level mean expression was compared to examine transcriptional differences in relation to 3D genome organization.

### Identification of differentially expressed genes associated with specific chromosomal regions

To identify differentially expressed genes (DEGs) linked to predefined chromosomal intervals, we implemented a targeted differential expression workflow. Expression matrices for the target and reference cell type groups were first extracted from single-cell RNA-seq data in AnnData (h5ad) format, and mean expression levels along with log_2_ fold changes (log□FC) were computed for each gene across the two groups. Statistical significance of expression differences was assessed for each pairwise comparison using Welch’s t-test, with corresponding −log□ □-transformed p-values calculated to facilitate visualization. To focus on genes functionally associated with a specific chromosome (e.g., chr1), we retained only annotated genes whose transcription start sites (TSS) fell within a 2-Mb window of the target region. Finally, volcano plots were generated using log□FC and −log□ □ (p-value) to visually summarize differential expression patterns, and lists of significantly differentially expressed genes were exported for downstream integrative analyses with chromatin conformation data.

### FISHi-C recapitulates established principles of neuronal chromatin organization

Beyond cell classification, we assessed whether FISHi-C recovers established principles of neuronal chromatin organization. Insulation profile analysis revealed that neuronal subpopulations maintain systematically higher baseline insulation values relative to non-neuronal cells (Supplementary Fig. S69a), consistent with the established paradigm that neurons favoring larger topological domains while non-neuronal cells display more fragmented architectures^55^. Furthermore, FISHi-C restores biologically coherent structure–expression coupling^55^: genomic loci harboring cell-type-specific differentially expressed genes (DEGs) show concordant shifts in compartmentalization strength. Regions containing upregulated genes exhibit higher A/B compartment ratio^55^, whereas downregulated genes associate with lower ratios^55^ (Fig. 7b).

Stratifying chromatin contacts by genomic distance further revealed a systematic restoration of scale-dependent interaction distributions in FISHi-C-imputed data (Fig. 7c). This distance-dependent signature was undetectable in raw data, underscoring that accurate imputation is prerequisite for recovering scale-specific architectural signals (Supplementary Fig. S69b). Moreover, the proportion of neuronal cells declined with increasing genomic separation, whereas non-neuronal cells enriched in long-range-dominant clusters, recapitulating established cell-type-specific scaling principles^56^ (Fig. 7d).

### RNA-chromatin directional concordance

To assess transcription–structure concordance, we defined an “RNA-chromatin match rate” as the proportion of genomic bins where changes in normalized RNA expression ( Δ RNA) and chromatin structure ( Δ Chromatin) between two cell subtypes share the same directional trend. We compared this match rate across three datasets: (1) original FISH data, (2) imputed data, and (3) a spatially shuffled control preserving intensity distributions. The control dataset serves as a baseline that retains the exact intensity distribution of the imputed values but randomly shuffles their genomic locations, thereby destroying the spatial structure. A significantly higher match rate in the imputed group versus both the original and control groups confirms that our method recovers biologically meaningful chromatin contacts rather than numerical noise.

### Calculation of the positional overlap ratio

Using the RNA–chromatin matching criterion described above, we identified loci separately from FISHi-C-imputed distance matrices and scHi-C contact matrices. For each chromosome, a selected FISHi-C locus was considered overlapping if at least one selected scHi-C locus occurred within ±2 bins. The positional overlap rate was calculated as the number of overlapping FISHi-C loci divided by the total number of selected FISHi-C loci on that chromosome. The reported summary was the mean of the chromosome-specific overlap rates.

## Acknowledgements

K.X., L.M. and T.H. contributed equally to this work. This work was supported by the National Natural Science Foundation of China (http://www.nsfc.gov.cn; no. 62173338 to H.C.).

## Data and code availability

### Data availability

The training data and fine-tuning datasets used in this study are detailed in Supplementary Table1 (https://github.com/xukangBio/FISHiC/tree/main/Supply). The other data sources are as follows:

GM12878 cell line:

- ChIP-seq: CTCF (4DN accession: 4DNES7IB5LY9), H3K27ac (GEO: GSM733771), and H3K4me3 (GEO: GSE95899).
- 3D conformation: bulk Hi-C (GEO: GSE63525) and Dip-C (GEO: GSE117876).

MOLM13 cell line:

- Epigenomic and 3D genome data: DRIP-seq (GEO: GSE165049), ATAC-seq (GEO: GSE287825), Hi-C (SRA: SRR8952862), H3K27ac (GEO: GSE261265), H3K4me2 (GEO: GSE300989), and H3K4me3 (GEO: GSE113191).

Mouse cortex:

- Single-nucleus multi-omics: snm3C-seq data are available from the NeMO Archive (https://assets.nemoarchive.org/dat-sig83t9; GEO: GSE213262), and snRNA-seq data are available from the NeMO Archive (https://assets.nemoarchive.org/dat-ch1nqb7). CTCF and RAD21 data are available under GEO accession GSE35140; H3K27ac and H3K4me3 data are available under GEO accession GSE152020.

### Code availability

FISHi-C source code is available at https://github.com/xukangBio/FISHiC.

