## Supplementary Figures for "FISHi-C: A Unified Foundation model for Cross-Modal Imputation and Enhancement through Integrated 3D Genomic Data"

a

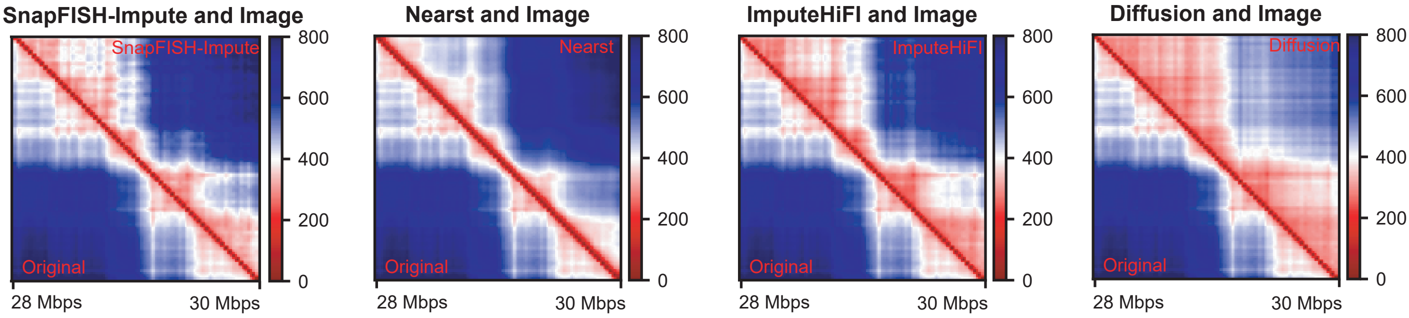

SnapFISH-Impute and Image
SnapFISH-Impute
Original
28 Mbps
30 Mbps
800
600
400
200
0
Nearst and Image
Nearst
Original
28 Mbps
30 Mbps
800
600
400
200
0
ImputeHiFI and Image
ImputeHiFI
Original
28 Mbps
30 Mbps
800
600
400
200
0
Diffusion and Image
Diffusion
Original
28 Mbps
30 Mbps
800
600
400
200
0


b

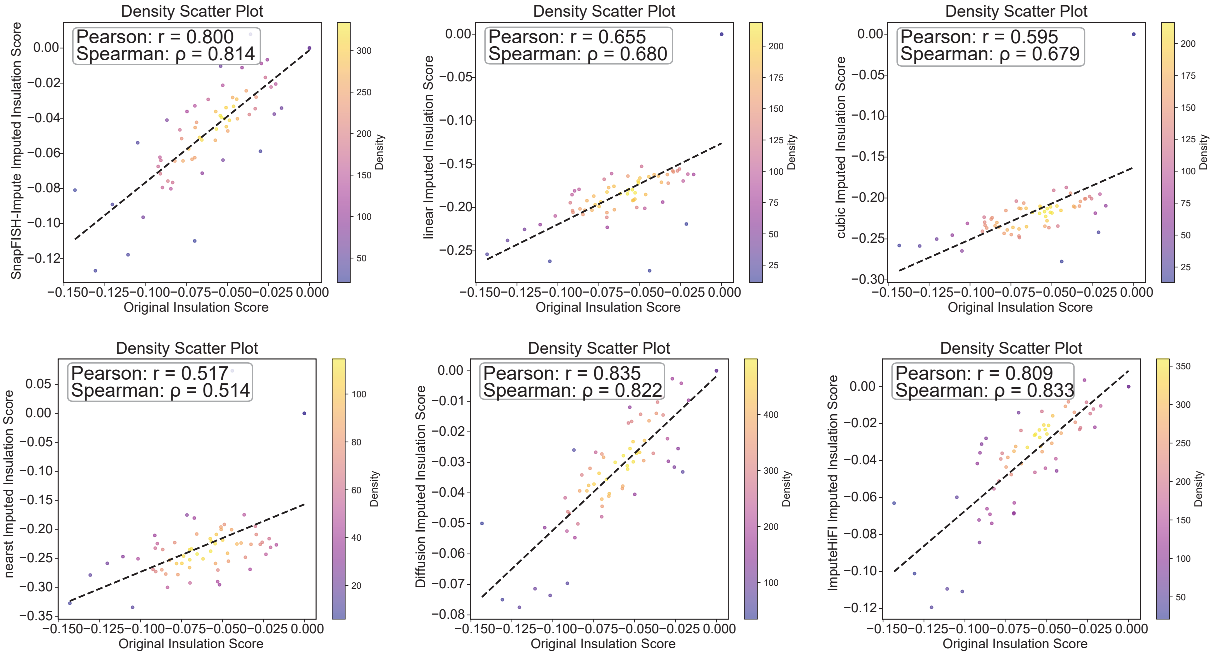

Density Scatter Plot
Pearson: r = 0.800
Spearman: ρ = 0.814
SnapFISH-Impute Imputed Insulation Score
0.00 −0.02 −0.04 −0.06 −0.08 −0.10 −0.12
−0.150 −0.125 −0.100 −0.075 −0.050 −0.025 0.000
Original Insulation Score
Density
300 250 200 150 100 50
Density Scatter Plot
Pearson: r = 0.655
Spearman: ρ = 0.680
linear Imputed Insulation Score
0.00 −0.05 −0.10 −0.15 −0.20 −0.25
−0.150 −0.125 −0.100 −0.075 −0.050 −0.025 0.000
Original Insulation Score
Density
200 175 150 125 100 75 50 25
Density Scatter Plot
Pearson: r = 0.595
Spearman: ρ = 0.679
cubic Imputed Insulation Score
0.00 −0.05 −0.10 −0.15 −0.20 −0.25 −0.30
−0.150 −0.125 −0.100 −0.075 −0.050 −0.025 0.000
Original Insulation Score
Density
200 175 150 125 100 75 50 25
Density Scatter Plot
Pearson: r = 0.517
Spearman: ρ = 0.514
nearst Imputed Insulation Score
0.05 0.00 −0.05 −0.10 −0.15 −0.20 −0.25 −0.30 −0.35
−0.150 −0.125 −0.100 −0.075 −0.050 −0.025 0.000
Original Insulation Score
Density
100 80 60 40 20
Density Scatter Plot
Pearson: r = 0.835
Spearman: ρ = 0.822
Diffusion Imputed Insulation Score
0.00 −0.01 −0.02 −0.03 −0.04 −0.05 −0.06 −0.07 −0.08
−0.150 −0.125 −0.100 −0.075 −0.050 −0.025 0.000
Original Insulation Score
Density
400 300 200 100
Density Scatter Plot
Pearson: r = 0.809
Spearman: ρ = 0.833
ImputeHiFI Imputed Insulation Score
0.00 −0.02 −0.04 −0.06 −0.08 −0.10 −0.12
−0.150 −0.125 −0.100 −0.075 −0.050 −0.025 0.000
Original Insulation Score
Density
350 300 250 200 150 100 50

**Supplementary Figure S1. Benchmarking baseline methods on chromatin contact map imputation and insulation score consistency**. **a,** Comparison of ensemble reconstructed distance matrix: Visualization of SnapFISH-Impute, Nearest interpolation, ImputeHIFI, and Diffusion against the Original reference within a specific genomic region (IMR90, chr21:28–30 Mb). **b,** Insulation score correlation across baseline models (IMR90): Density scatter plots illustrating the consistency between insulation scores calculated from the original matrix and various imputed matrices: SnapFISH-Impute, Linear, Cubic, Nearest, Diffusion, and ImputeHiFI. Pearson and Spearman correlation coefficients are indicated within each panel.

a

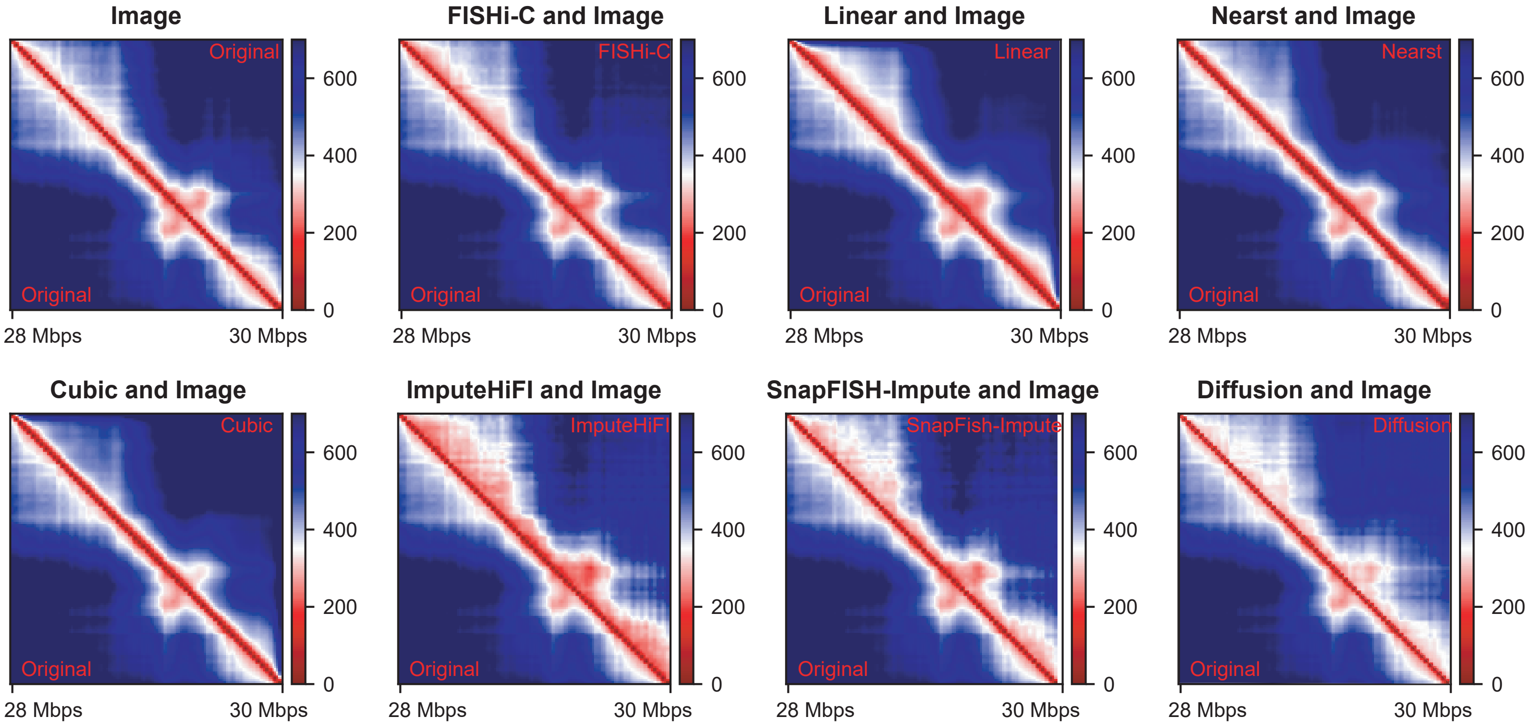

Image
Original
Original
600
400
200
0
28 Mbps
30 Mbps
FISHi-C and Image
FISHi-C
Original
600
400
200
0
28 Mbps
30 Mbps
Linear and Image
Linear
Original
600
400
200
0
28 Mbps
30 Mbps
Nearst and Image
Nearst
Original
600
400
200
0
28 Mbps
30 Mbps
Cubic and Image
Cubic
Original
600
400
200
0
28 Mbps
30 Mbps
ImputeHiFI and Image
ImputeHiFI
Original
600
400
200
0
28 Mbps
30 Mbps
SnapFISH-Impute and Image
SnapFish-Impute
Original
600
400
200
0
28 Mbps
30 Mbps
Diffusion and Image
Diffusion
Original
600
400
200
0
28 Mbps
30 Mbps


b

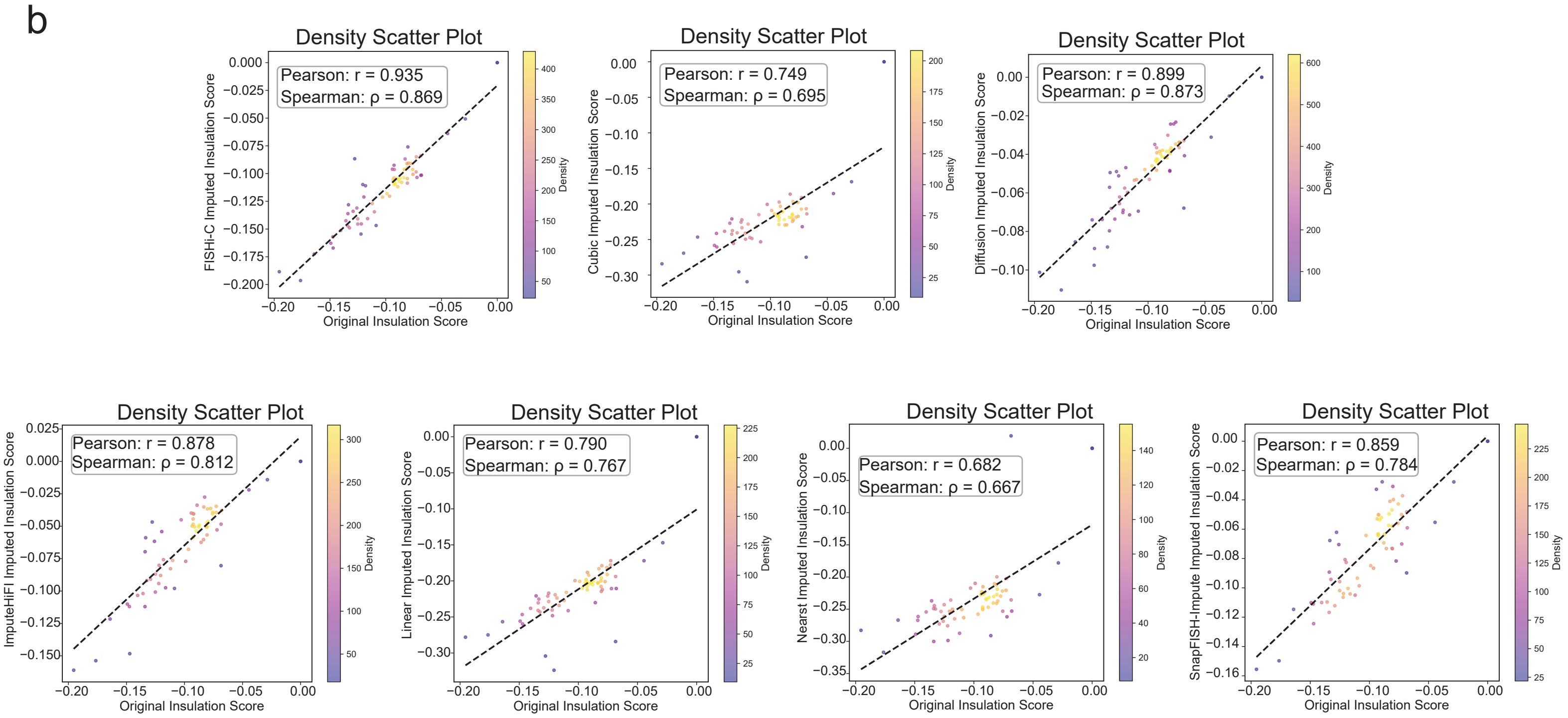

Density Scatter Plot
Pearson: r = 0.935
Spearman: ρ = 0.869
FISHi-C Imputed Insulation Score
0.000 −0.025 −0.050 −0.075 −0.100 −0.125 −0.150 −0.175 −0.200
−0.20 −0.15 −0.10 −0.05 0.00
Original Insulation Score
400 350 300 250 200 150 100 50
Density
Density Scatter Plot
Pearson: r = 0.749
Spearman: ρ = 0.695
Cubic Imputed Insulation Score
0.00 −0.05 −0.10 −0.15 −0.20 −0.25 −0.30
−0.20 −0.15 −0.10 −0.05 0.00
Original Insulation Score
200 175 150 125 100 75 50 25
Density
Density Scatter Plot
Pearson: r = 0.899
Spearman: ρ = 0.873
Diffusion Imputed Insulation Score
0.00 −0.02 −0.04 −0.06 −0.08 −0.10
−0.20 −0.15 −0.10 −0.05 0.00
Original Insulation Score
600 500 400 300 200 100
Density
Density Scatter Plot
Pearson: r = 0.878
Spearman: ρ = 0.812
ImputeHiFI Imputed Insulation Score
0.025 0.000 −0.025 −0.050 −0.075 −0.100 −0.125 −0.150
−0.20 −0.15 −0.10 −0.05 0.00
Original Insulation Score
300 250 200 150 100 50
Density
Density Scatter Plot
Pearson: r = 0.790
Spearman: ρ = 0.767
Linear Imputed Insulation Score
0.00 −0.05 −0.10 −0.15 −0.20 −0.25 −0.30
−0.20 −0.15 −0.10 −0.05 0.00
Original Insulation Score
225 200 175 150 125 100 75 50 25
Density
Density Scatter Plot
Pearson: r = 0.682
Spearman: ρ = 0.667
Nearst Imputed Insulation Score
0.00 −0.05 −0.10 −0.15 −0.20 −0.25 −0.30 −0.35
−0.20 −0.15 −0.10 −0.05 0.00
Original Insulation Score
140 120 100 80 60 40 20
Density
Density Scatter Plot
Pearson: r = 0.859
Spearman: ρ = 0.784
SnapFISH-Impute Imputed Insulation Score
0.00 −0.02 −0.04 −0.06 −0.08 −0.10 −0.12 −0.14 −0.16
−0.20 −0.15 −0.10 −0.05 0.00
Original Insulation Score
225 200 175 150 125 100 75 50 25
Density

**Supplementary Figure S2. Benchmarking baseline methods on chromatin contact map imputation and insulation score consistency**. **a,** Comparison of ensemble reconstructed distance matrix: Visualization of imputation methods against the original reference within a specific genomic region (A549, chr21:28–30 Mb). **b,** Insulation score correlation across baseline models (A549): Density scatter plots illustrating the consistency between insulation scores calculated from the original matrix and various imputed matrices. Pearson and Spearman correlation coefficients are indicated within each panel.

a

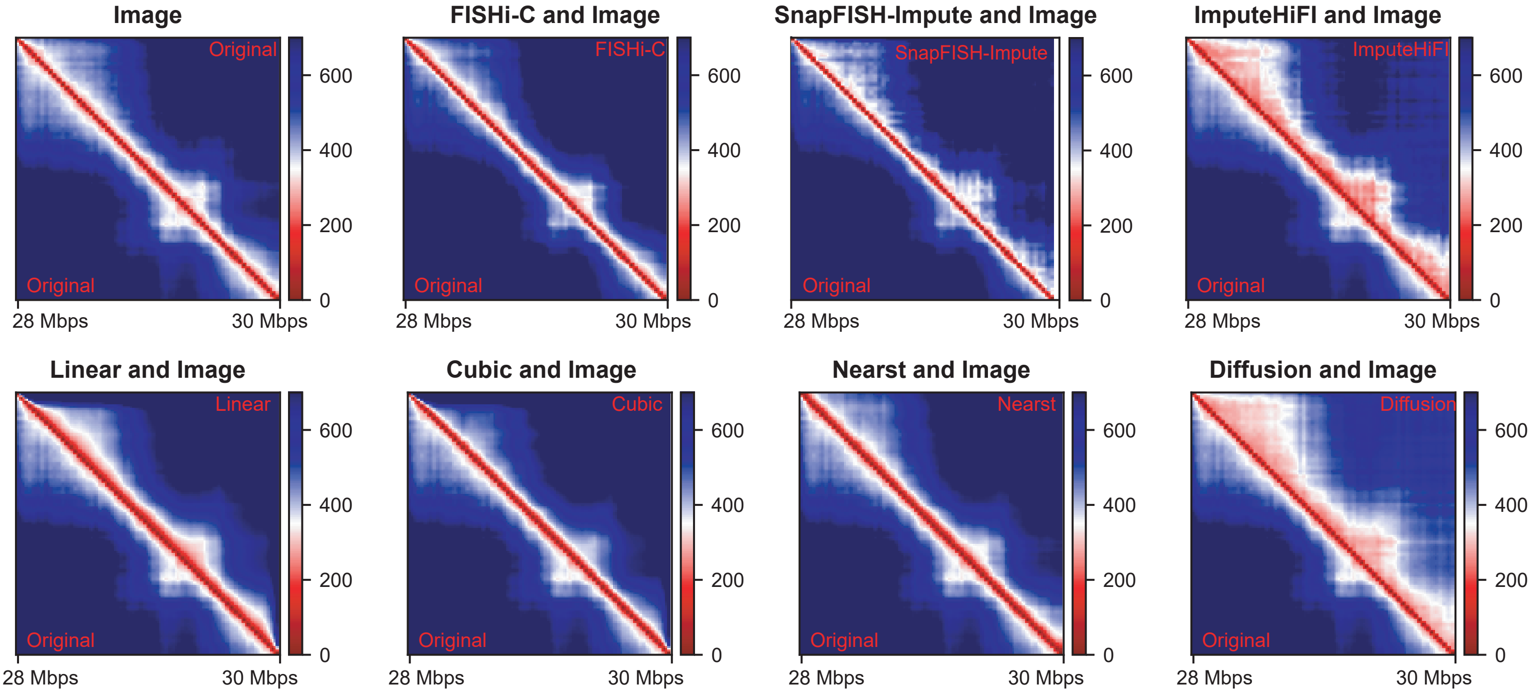


Image
Original
Original
28 Mbps
30 Mbps
0
200
400
600
FISHi-C and Image
FISHi-C
Original
28 Mbps
30 Mbps
0
200
400
600
SnapFISH-Impute and Image
SnapFISH-Impute
Original
28 Mbps
30 Mbps
0
200
400
600
ImputeHiFI and Image
ImputeHiFI
Original
28 Mbps
30 Mbps
0
200
400
600
Linear and Image
Linear
Original
28 Mbps
30 Mbps
0
200
400
600
Cubic and Image
Cubic
Original
28 Mbps
30 Mbps
0
200
400
600
Nearst and Image
Nearst
Original
28 Mbps
30 Mbps
0
200
400
600
Diffusion and Image
Diffusion
Original
28 Mbps
30 Mbps
0
200
400
600


b

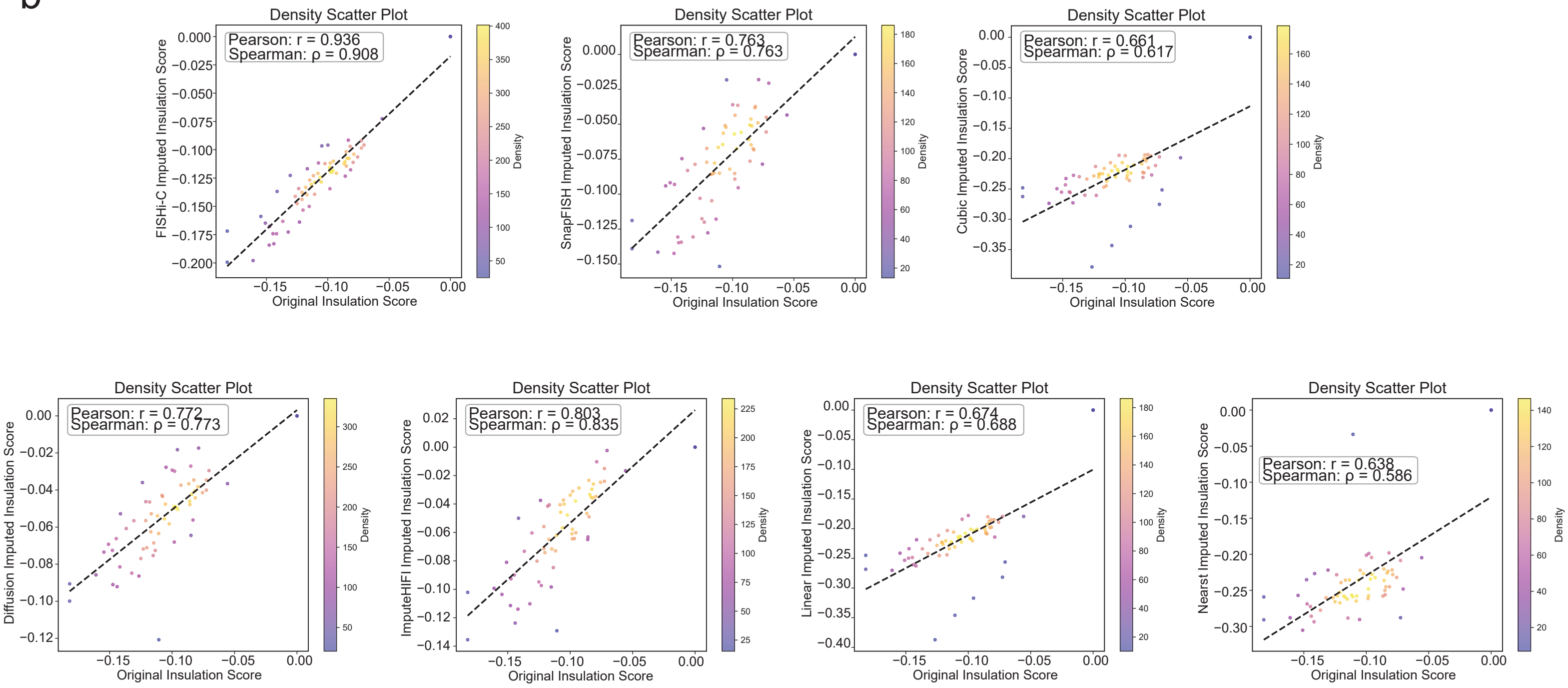


Density Scatter Plot
Pearson: r = 0.936
Spearman: ρ = 0.908
FISHi-C Imputed Insulation Score
0.000 −0.025 −0.050 −0.075 −0.100 −0.125 −0.150 −0.175 −0.200
Original Insulation Score
−0.15 −0.10 −0.05 0.00
Density
400 350 300 250 200 150 100 50
Density Scatter Plot
Pearson: r = 0.763
Spearman: ρ = 0.763
SnapFISH Imputed Insulation Score
0.000 −0.025 −0.050 −0.075 −0.100 −0.125 −0.150
Original Insulation Score
−0.15 −0.10 −0.05 0.00
Density
180 160 140 120 100 80 60 40 20
Density Scatter Plot
Pearson: r = 0.661
Spearman: ρ = 0.617
Cubic Imputed Insulation Score
0.00 −0.05 −0.10 −0.15 −0.20 −0.25 −0.30 −0.35
Original Insulation Score
−0.15 −0.10 −0.05 0.00
Density
160 140 120 100 80 60 40 20
Density Scatter Plot
Pearson: r = 0.772
Spearman: ρ = 0.773
Diffusion Imputed Insulation Score
0.00 −0.02 −0.04 −0.06 −0.08 −0.10 −0.12
Original Insulation Score
−0.15 −0.10 −0.05 0.00
Density
300 250 200 150 100 50
Density Scatter Plot
Pearson: r = 0.803
Spearman: ρ = 0.835
ImputeHIFI Imputed Insulation Score
0.02 0.00 −0.02 −0.04 −0.06 −0.08 −0.10 −0.12 −0.14
Original Insulation Score
−0.15 −0.10 −0.05 0.00
Density
225 200 175 150 125 100 75 50 25
Density Scatter Plot
Pearson: r = 0.674
Spearman: ρ = 0.688
Linear Imputed Insulation Score
0.00 −0.05 −0.10 −0.15 −0.20 −0.25 −0.30 −0.35 −0.40
Original Insulation Score
−0.15 −0.10 −0.05 0.00
Density
180 160 140 120 100 80 60 40 20
Density Scatter Plot
Pearson: r = 0.638
Spearman: ρ = 0.586
Nearst Imputed Insulation Score
0.00 −0.05 −0.10 −0.15 −0.20 −0.25 −0.30
Original Insulation Score
−0.15 −0.10 −0.05 0.00
Density
140 120 100 80 60 40 20

**Supplementary Figure S3. Benchmarking baseline methods on chromatin contact map imputation and insulation score consistency**. **a,** Comparison of ensemble reconstructed distance matrix: Visualization of imputation methods against the original reference within a specific genomic region (HCT116, chr21:28–30 Mb). **b,** Insulation score correlation across baseline models (HCT116): Density scatter plots illustrating the consistency between insulation scores calculated from the original matrix and various imputed matrices. Pearson and Spearman correlation coefficients are indicated within each panel.

a

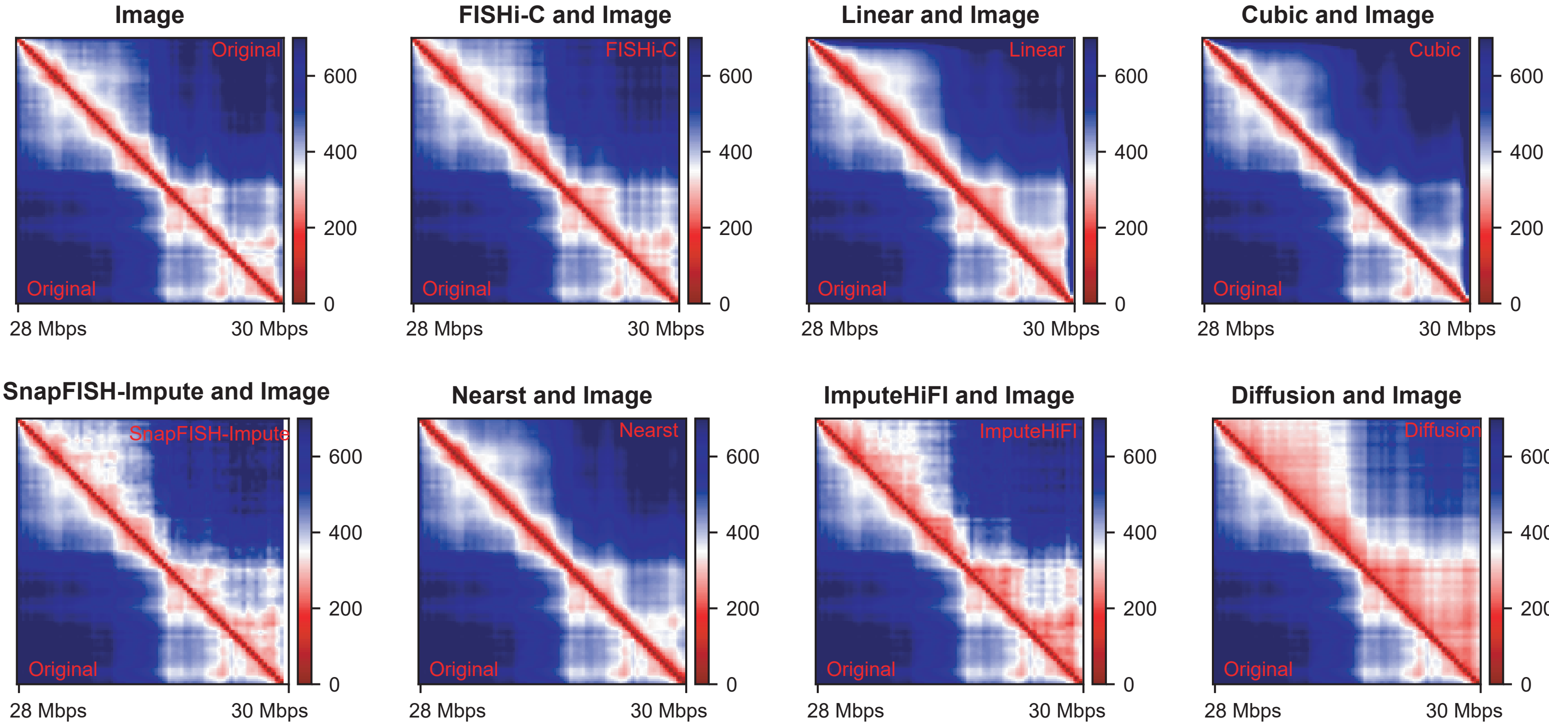

Image
Original
Original
600
400
200
0
28 Mbps
30 Mbps
FISHi-C and Image
FISHi-C
Original
600
400
200
0
28 Mbps
30 Mbps
Linear and Image
Linear
Original
600
400
200
0
28 Mbps
30 Mbps
Cubic and Image
Cubic
Original
600
400
200
0
28 Mbps
30 Mbps
SnapFISH-Impute and Image
SnapFISH-Impute
Original
600
400
200
0
28 Mbps
30 Mbps
Nearst and Image
Nearst
Original
600
400
200
0
28 Mbps
30 Mbps
ImputeHiFI and Image
ImputeHiFI
Original
600
400
200
0
28 Mbps
30 Mbps
Diffusion and Image
Diffusion
Original
0
28 Mbps
30 Mbps


b

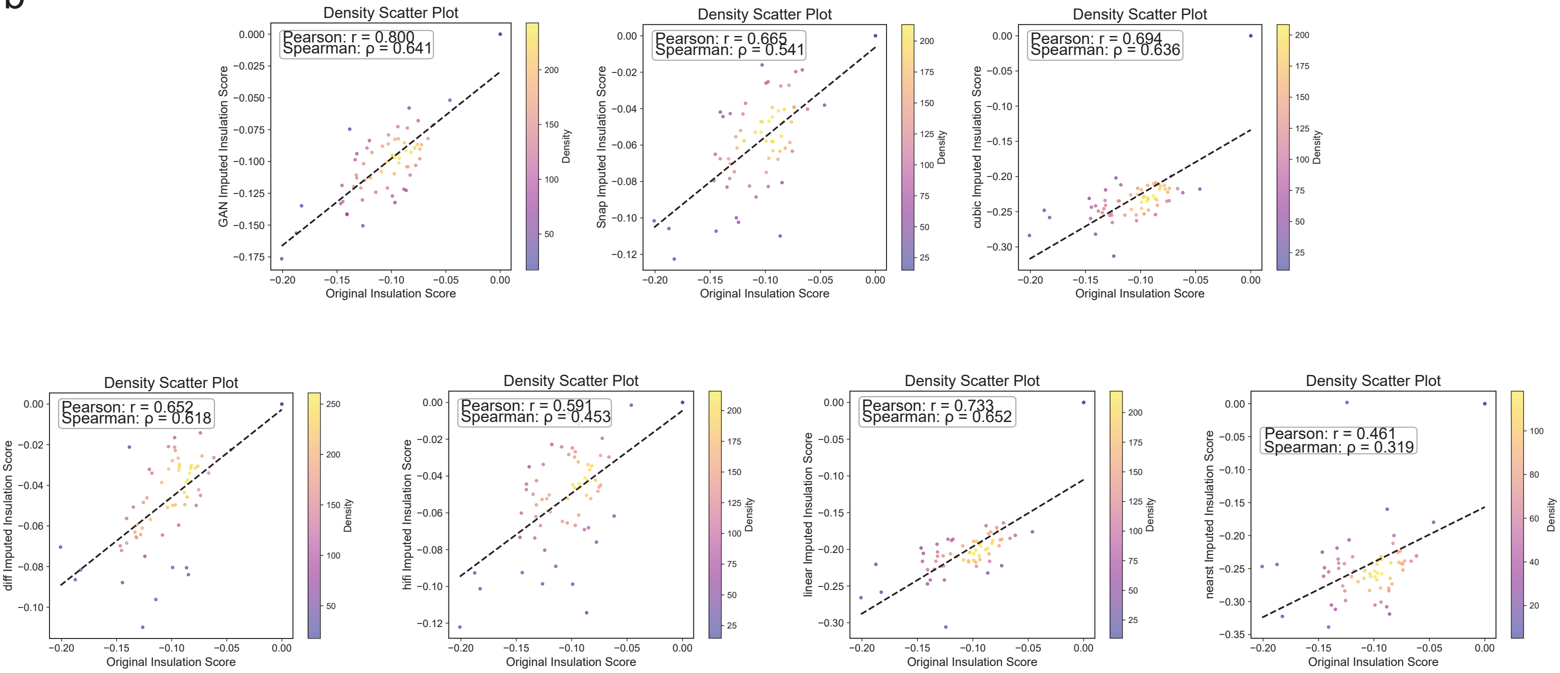

Density Scatter Plot
Pearson: r = 0.800
Spearman: ρ = 0.641
GAN Imputed Insulation Score
0.000 −0.025 −0.050 −0.075 −0.100 −0.125 −0.150 −0.175
Original Insulation Score
−0.20 −0.15 −0.10 −0.05 0.00
Density
200 150 100 50
Density Scatter Plot
Pearson: r = 0.665
Spearman: ρ = 0.541
Snap Imputed Insulation Score
0.00 −0.02 −0.04 −0.06 −0.08 −0.10 −0.12
Original Insulation Score
−0.20 −0.15 −0.10 −0.05 0.00
Density
200 175 150 125 100 75 50 25
Density Scatter Plot
Pearson: r = 0.694
Spearman: ρ = 0.636
cubic Imputed Insulation Score
0.00 −0.05 −0.10 −0.15 −0.20 −0.25 −0.30
Original Insulation Score
−0.20 −0.15 −0.10 −0.05 0.00
Density
200 175 150 125 100 75 50 25
Density Scatter Plot
Pearson: r = 0.652
Spearman: ρ = 0.618
diff Imputed Insulation Score
0.00 −0.02 −0.04 −0.06 −0.08 −0.10
Original Insulation Score
−0.20 −0.15 −0.10 −0.05 0.00
Density
250 200 150 100 50
Density Scatter Plot
Pearson: r = 0.591
Spearman: ρ = 0.453
hifi Imputed Insulation Score
0.00 −0.02 −0.04 −0.06 −0.08 −0.10 −0.12
Original Insulation Score
−0.20 −0.15 −0.10 −0.05 0.00
Density
200 175 150 125 100 75 50 25
Density Scatter Plot
Pearson: r = 0.733
Spearman: ρ = 0.652
linear Imputed Insulation Score
0.00 −0.05 −0.10 −0.15 −0.20 −0.25 −0.30
Original Insulation Score
−0.20 −0.15 −0.10 −0.05 0.00
Density
200 175 150 125 100 75 50 25
Density Scatter Plot
Pearson: r = 0.461
Spearman: ρ = 0.319
nearst Imputed Insulation Score
0.00 −0.05 −0.10 −0.15 −0.20 −0.25 −0.30 −0.35
Original Insulation Score
−0.20 −0.15 −0.10 −0.05 0.00
Density
100 80 60 40 20

**Supplementary Figure S4. Benchmarking baseline methods on chromatin contact map imputation and insulation score consistency**. **a,** Comparison of ensemble reconstructed distance matrix: Visualization of imputation methods against the original reference within a specific genomic region (K562, chr21:28–30 Mb). **b,** Insulation score correlation across baseline models (K562): Density scatter plots illustrating the consistency between insulation scores calculated from the original matrix and various imputed matrices. Pearson and Spearman correlation coefficients are indicated within each panel.

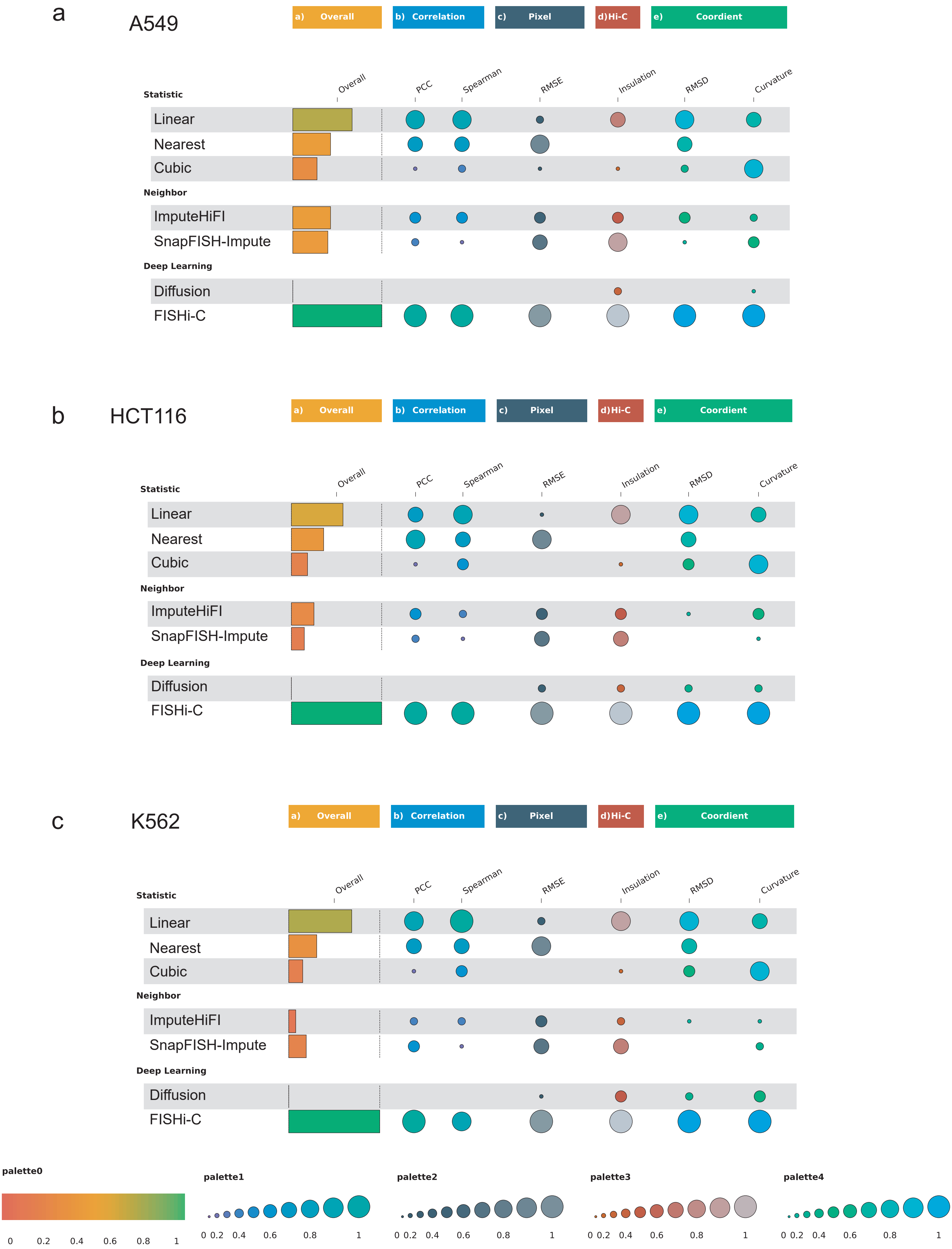

a
A549
a) Overall
b) Correlation
c) Pixel
d) Hi-C
e) Coordient
Overall
PCC
Spearman
RMSE
Insulation
RMSD
Curvature
Statistic
Linear
Nearest
Cubic
Neighbor
ImputeHiFI
SnapFISH-Impute
Deep Learning
Diffusion
FISHi-C
b
HCT116
a) Overall
b) Correlation
c) Pixel
d) Hi-C
e) Coordient
Overall
PCC
Spearman
RMSE
Insulation
RMSD
Curvature
Statistic
Linear
Nearest
Cubic
Neighbor
ImputeHiFI
SnapFISH-Impute
Deep Learning
Diffusion
FISHi-C
c
K562
a) Overall
b) Correlation
c) Pixel
d) Hi-C
e) Coordient
Overall
PCC
Spearman
RMSE
Insulation
RMSD
Curvature
Statistic
Linear
Nearest
Cubic
Neighbor
ImputeHiFI
SnapFISH-Impute
Deep Learning
Diffusion
FISHi-C
palette0
0 0.2 0.4 0.6 0.8 1
palette1
0 0.2 0.4 0.6 0.8 1
palette2
0 0.2 0.4 0.6 0.8 1
palette3
0 0.2 0.4 0.6 0.8 1
palette4
0 0.2 0.4 0.6 0.8 1

**Supplementary Figure S5. Comprehensive benchmarking of FISHi-C and baseline methods across diverse cell lines**. **a,** Benchmarking evaluation on A549 cells: Integrated performance ranking of statistical, neighbor-based, and deep learning methods based on overall score, correlation metrics (PCC, Spearman), pixel-level accuracy (RMSE), Hi-C compatibility (Insulation), and coordinate-level consistency (RMSD, Curvature). **b,** Benchmarking evaluation on HCT116 cells: Multi-metric dot plot and bar chart comparing the imputation and reconstruction fidelity of the evaluated algorithms in HCT116 cells. **c,** Benchmarking evaluation on K562 cells: Performance profile of benchmarking metrics validating the robust superiority and generalizability of FISHi-C across the K562 cell line. Color palettes and dot sizes representing metric values are detailed in the bottom legends.

a

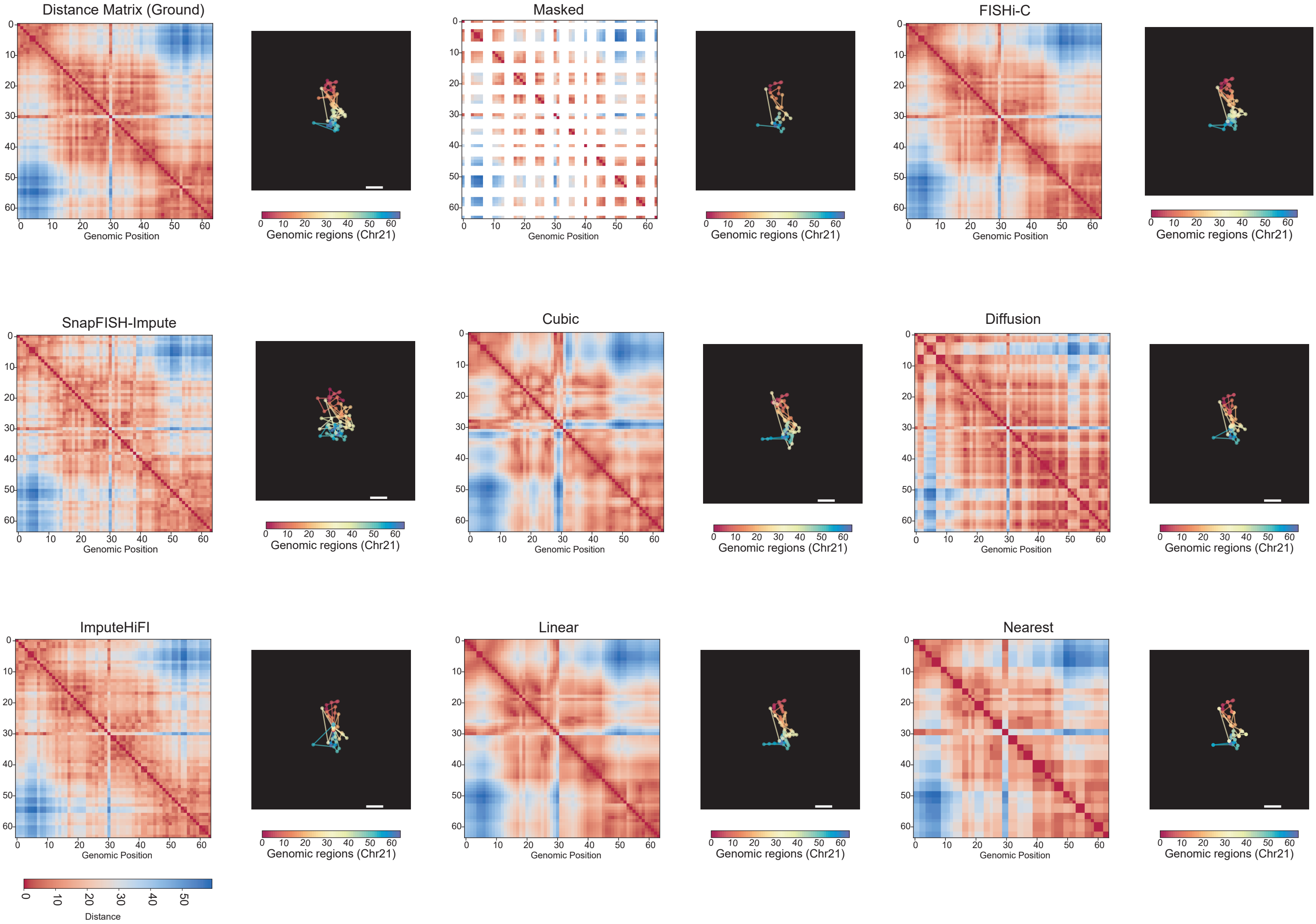

Distance Matrix (Ground)
0 10 20 30 40 50 60
Genomic Position
0 10 20 30 40 50 60
Genomic regions (Chr21)
Masked
0 10 20 30 40 50 60
Genomic Position
0 10 20 30 40 50 60
Genomic regions (Chr21)
FISHi-C
0 10 20 30 40 50 60
Genomic Position
0 10 20 30 40 50 60
Genomic regions (Chr21)
SnapFISH-Impute
0 10 20 30 40 50 60
Genomic Position
0 10 20 30 40 50 60
Genomic regions (Chr21)
Cubic
0 10 20 30 40 50 60
Genomic Position
0 10 20 30 40 50 60
Genomic regions (Chr21)
Diffusion
0 10 20 30 40 50 60
Genomic Position
0 10 20 30 40 50 60
Genomic regions (Chr21)
ImputeHiFI
0 10 20 30 40 50 60
Genomic Position
0 10 20 30 40 50 60
Genomic regions (Chr21)
Linear
0 10 20 30 40 50 60
Genomic Position
0 10 20 30 40 50 60
Genomic regions (Chr21)
Nearest
0 10 20 30 40 50 60
Genomic Position
0 10 20 30 40 50 60
Genomic regions (Chr21)
0 10 20 30 40 50
Distance


b

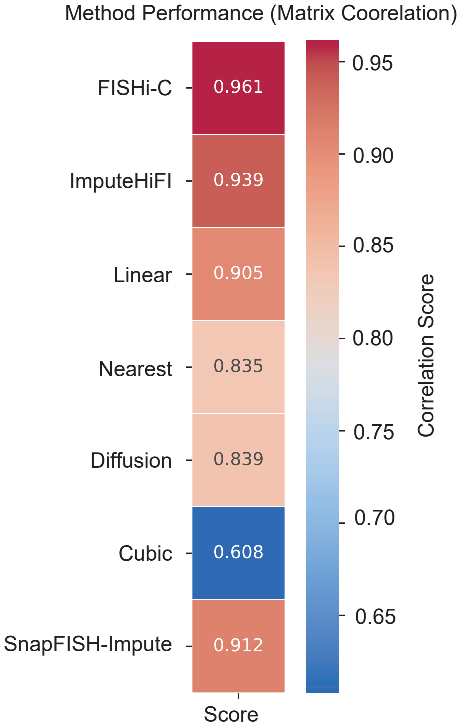

Method Performance (Matrix Coorelation)
FISHi-C 0.961
ImputeHiFI 0.939
Linear 0.905
Nearest 0.835
Diffusion 0.839
Cubic 0.608
SnapFISH-Impute 0.912
Score
0.95
0.90
0.85
0.80
0.75
0.70
0.65
Correlation Score


c

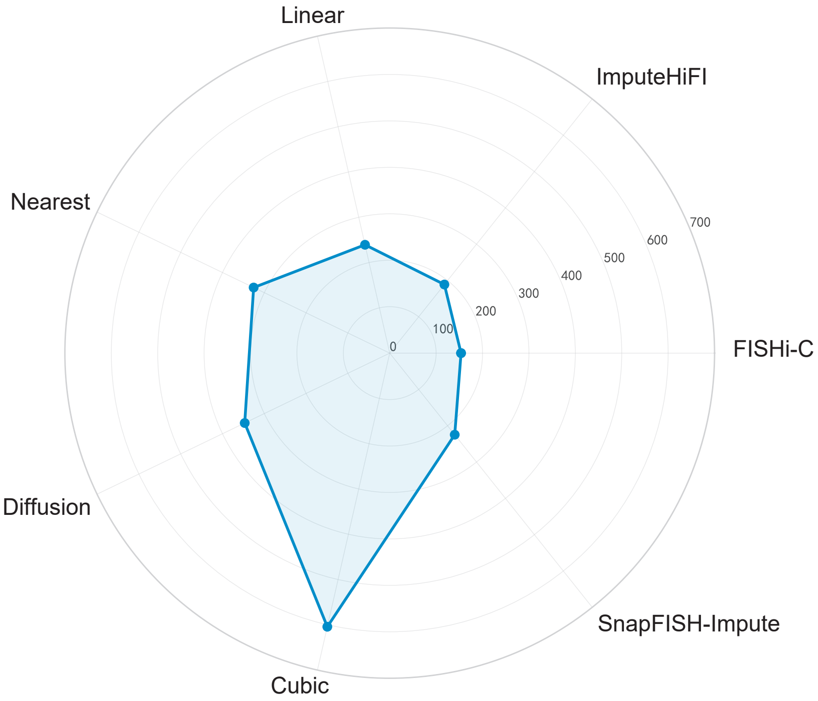

Linear
ImputeHiFI
Nearest
FISHi-C
Diffusion
SnapFISH-Impute
Cubic
0
100
200
300
400
500
600
700

**Supplementary Figure S6. Benchmarking #640 single-cell distance matrix reconstruction and 3D spatial coordinate fidelity.** **a,** Single-cell matrix and 3D trajectory reconstruction: Side-by-side comparison of pairwise genomic distance matrices (heatmaps) and corresponding reconstructed 3D chromatin folding trajectories (Chr21) across the Ground Truth, Masked state, FISHi-C, and various baseline methods. Scale bars are indicated in white. **b,** Matrix correlation performance comparison: Heatmap evaluating the matrix-level Pearson correlation coefficients across different imputation methods against the ground-truth distance matrix. **c,** Radar chart of coordinate reconstruction error (RMSD): Radar plot benchmarking the RMSD values across the evaluated algorithms, illustrating FISHi-C's capacity to minimize spatial reconstruction errors in comparison to baseline methods.

a

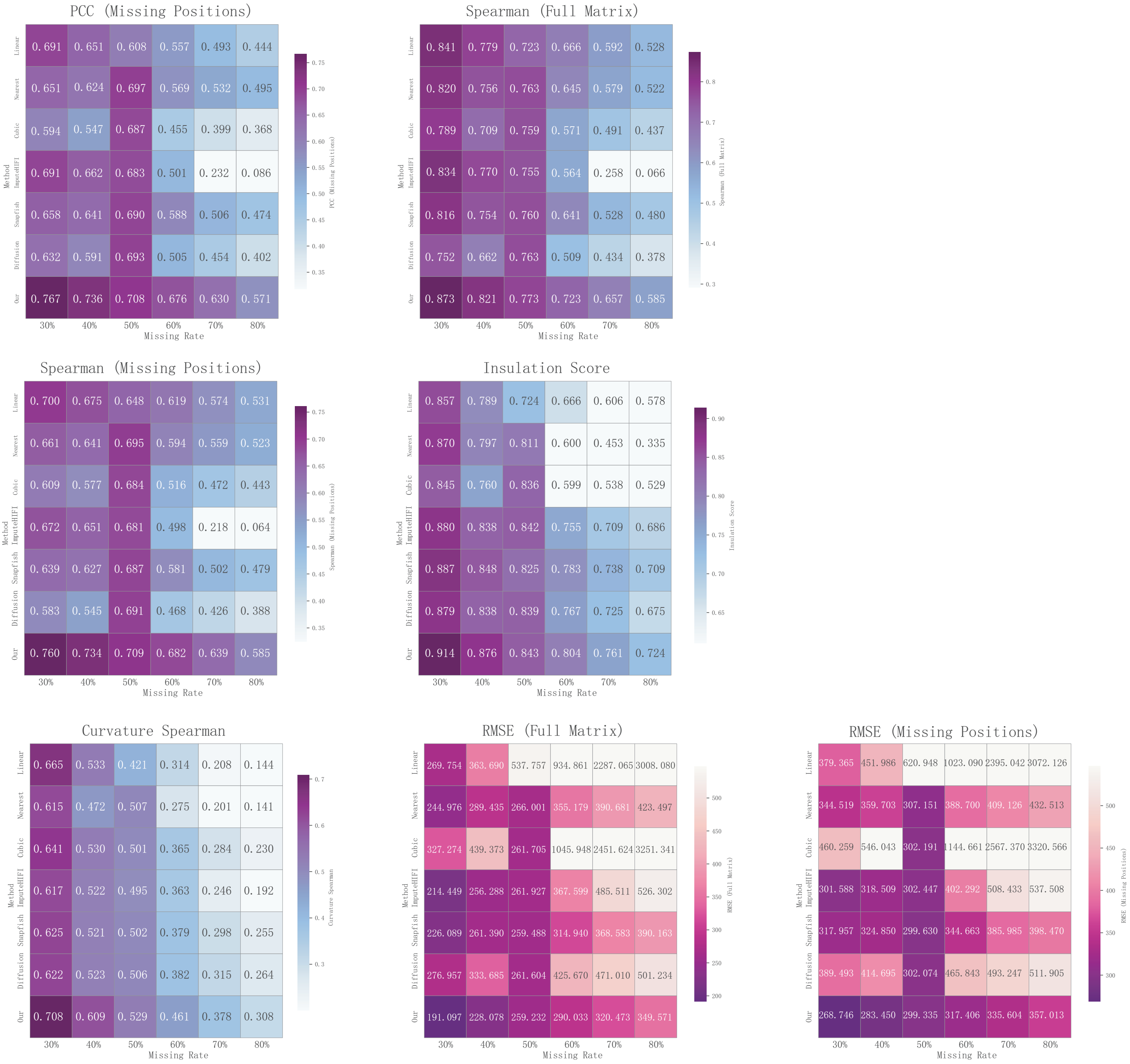

PCC (Missing Positions)
Method
Linear 0.691 0.651 0.608 0.557 0.493 0.444
Nearest 0.651 0.624 0.697 0.569 0.532 0.495
Cubic 0.594 0.547 0.687 0.455 0.399 0.368
ImputeHIFI 0.691 0.662 0.683 0.501 0.232 0.086
Snapfish 0.658 0.641 0.690 0.588 0.506 0.474
Diffusion 0.632 0.591 0.693 0.505 0.454 0.402
Our 0.767 0.736 0.708 0.676 0.630 0.571
30% 40% 50% 60% 70% 80%
Missing Rate
PCC (Missing Positions)
0.75 0.70 0.65 0.60 0.55 0.50 0.45 0.40 0.35

Spearman (Full Matrix)
Method
Linear 0.841 0.779 0.723 0.666 0.592 0.528
Nearest 0.820 0.756 0.763 0.645 0.579 0.522
Cubic 0.789 0.709 0.759 0.571 0.491 0.437
ImputeHIFI 0.834 0.770 0.755 0.564 0.258 0.066
Snapfish 0.816 0.754 0.760 0.641 0.528 0.480
Diffusion 0.752 0.662 0.763 0.509 0.434 0.378
Our 0.873 0.821 0.773 0.723 0.657 0.585
30% 40% 50% 60% 70% 80%
Missing Rate
Spearman (Full Matrix)
0.8 0.7 0.6 0.5 0.4 0.3

Spearman (Missing Positions)
Method
Linear 0.700 0.675 0.648 0.619 0.574 0.531
Nearest 0.661 0.641 0.695 0.594 0.559 0.523
Cubic 0.609 0.577 0.684 0.516 0.472 0.443
ImputeHIFI 0.672 0.651 0.681 0.498 0.218 0.064
Snapfish 0.639 0.627 0.687 0.581 0.502 0.479
Diffusion 0.583 0.545 0.691 0.468 0.426 0.388
Our 0.760 0.734 0.709 0.682 0.639 0.585
30% 40% 50% 60% 70% 80%
Missing Rate
Spearman (Missing Positions)
0.75 0.70 0.65 0.60 0.55 0.50 0.45 0.40 0.35

Insulation Score
Method
Linear 0.857 0.789 0.724 0.666 0.606 0.578
Nearest 0.870 0.797 0.811 0.600 0.453 0.335
Cubic 0.845 0.760 0.836 0.599 0.538 0.529
ImputeHIFI 0.880 0.838 0.842 0.755 0.709 0.686
Snapfish 0.887 0.848 0.825 0.783 0.738 0.709
Diffusion 0.879 0.838 0.839 0.767 0.725 0.675
Our 0.914 0.876 0.843 0.804 0.761 0.724
30% 40% 50% 60% 70% 80%
Missing Rate
Insulation Score
0.90 0.85 0.80 0.75 0.70 0.65

Curvature Spearman
Method
Linear 0.665 0.533 0.421 0.314 0.208 0.144
Nearest 0.615 0.472 0.507 0.275 0.201 0.141
Cubic 0.641 0.530 0.501 0.365 0.284 0.230
ImputeHIFI 0.617 0.522 0.495 0.363 0.246 0.192
Snapfish 0.625 0.521 0.502 0.379 0.298 0.255
Diffusion 0.622 0.523 0.506 0.382 0.315 0.264
Our 0.708 0.609 0.529 0.461 0.378 0.308
30% 40% 50% 60% 70% 80%
Missing Rate
Curvature Spearman
0.7 0.6 0.5 0.4 0.3

RMSE (Full Matrix)
Method
Linear 269.754 363.690 537.757 934.861 2287.065 3008.080
Nearest 244.976 289.435 266.001 355.179 390.681 423.497
Cubic 327.274 439.373 261.705 1045.948 2451.624 3251.341
ImputeHIFI 214.449 256.288 261.927 367.599 485.511 526.302
Snapfish 226.089 261.390 259.488 314.940 368.583 390.163
Diffusion 276.957 333.685 261.604 425.670 471.010 501.234
Our 191.097 228.078 259.232 290.033 320.473 349.571
30% 40% 50% 60% 70% 80%
Missing Rate
RMSE (Full Matrix)
500 450 400 350 300 250 200

RMSE (Missing Positions)
Method
Linear 379.365 451.986 620.948 1023.090 2395.042 3072.126
Nearest 344.519 359.703 307.151 388.700 409.126 432.513
Cubic 460.259 546.043 302.191 1144.661 2567.370 3320.566
ImputeHIFI 301.588 318.509 302.447 402.292 508.433 537.508
Snapfish 317.957 324.850 299.630 344.663 385.985 398.470
Diffusion 389.493 414.695 302.074 465.843 493.247 511.905
Our 268.746 283.450 299.335 317.406 335.604 357.013
30% 40% 50% 60% 70% 80%
Missing Rate
RMSE (Missing Positions)
500 450 400 350 300

**Supplementary Figure S7. Quantitative evaluation and robustness benchmarking across varying missing rates. a,** Multi-metric performance profiles under distinct data degradation regimes: Heatmaps quantifying the imputation and reconstruction fidelity of various methods across missing rates ranging from 30% to 80%. Performance is evaluated using seven complementary metrics.

a

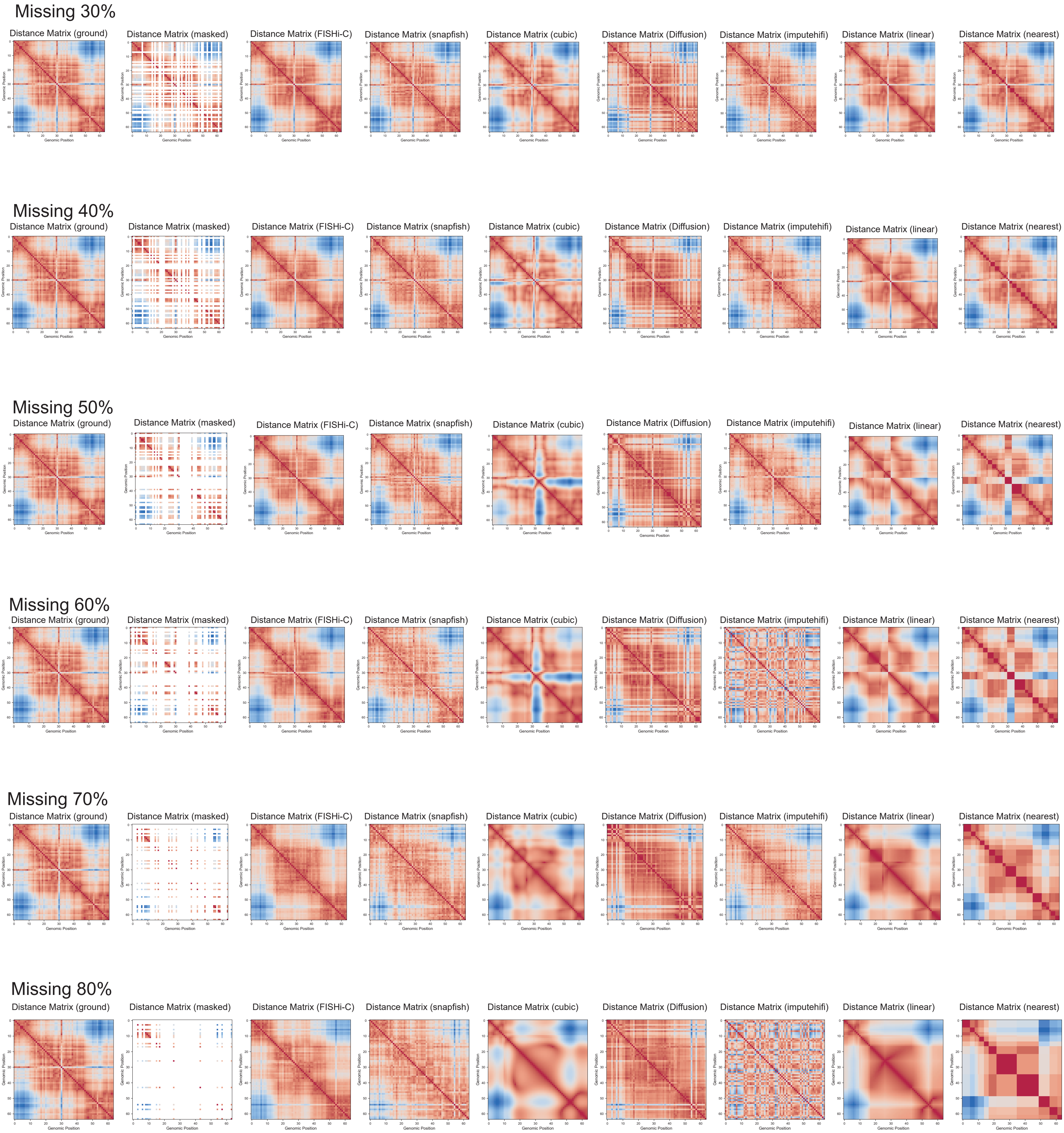

Missing 30%
Distance Matrix (ground)
Genomic Position
0 10 20 30 40 50 60
Genomic Position
0 10 20 30 40 50 60
Distance Matrix (masked)
Genomic Position
0 10 20 30 40 50 60
Genomic Position
0 10 20 30 40 50 60
Distance Matrix (FISHi-C)
Genomic Position
0 10 20 30 40 50 60
Genomic Position
0 10 20 30 40 50 60
Distance Matrix (snapfish)
Genomic Position
0 10 20 30 40 50 60
Genomic Position
0 10 20 30 40 50 60
Distance Matrix (cubic)
Genomic Position
0 10 20 30 40 50 60
Genomic Position
0 10 20 30 40 50 60
Distance Matrix (Diffusion)
Genomic Position
0 10 20 30 40 50 60
Genomic Position
0 10 20 30 40 50 60
Distance Matrix (imputehifi)
Genomic Position
0 10 20 30 40 50 60
Genomic Position
0 10 20 30 40 50 60
Distance Matrix (linear)
Genomic Position
0 10 20 30 40 50 60
Genomic Position
0 10 20 30 40 50 60
Distance Matrix (nearest)
Genomic Position
0 10 20 30 40 50 60
Genomic Position
0 10 20 30 40 50 60
Missing 40%
Distance Matrix (ground)
Genomic Position
0 10 20 30 40 50 60
Genomic Position
0 10 20 30 40 50 60
Distance Matrix (masked)
Genomic Position
0 10 20 30 40 50 60
Genomic Position
0 10 20 30 40 50 60
Distance Matrix (FISHi-C)
Genomic Position
0 10 20 30 40 50 60
Genomic Position
0 10 20 30 40 50 60
Distance Matrix (snapfish)
Genomic Position
0 10 20 30 40 50 60
Genomic Position
0 10 20 30 40 50 60
Distance Matrix (cubic)
Genomic Position
0 10 20 30 40 50 60
Genomic Position
0 10 20 30 40 50 60
Distance Matrix (Diffusion)
Genomic Position
0 10 20 30 40 50 60
Genomic Position
0 10 20 30 40 50 60
Distance Matrix (imputehifi)
Genomic Position
0 10 20 30 40 50 60
Genomic Position
0 10 20 30 40 50 60
Distance Matrix (linear)
Genomic Position
0 10 20 30 40 50 60
Genomic Position
0 10 20 30 40 50 60
Distance Matrix (nearest)
Genomic Position
0 10 20 30 40 50 60
Genomic Position
0 10 20 30 40 50 60
Missing 50%
Distance Matrix (ground)
Genomic Position
0 10 20 30 40 50 60
Genomic Position
0 10 20 30 40 50 60
Distance Matrix (masked)
Genomic Position
0 10 20 30 40 50 60
Genomic Position
0 10 20 30 40 50 60
Distance Matrix (FISHi-C)
Genomic Position
0 10 20 30 40 50 60
Genomic Position
0 10 20 30 40 50 60
Distance Matrix (snapfish)
Genomic Position
0 10 20 30 40 50 60
Genomic Position
0 10 20 30 40 50 60
Distance Matrix (cubic)
Genomic Position
0 10 20 30 40 50 60
Genomic Position
0 10 20 30 40 50 60
Distance Matrix (Diffusion)
Genomic Position
0 10 20 30 40 50 60
Genomic Position
0 10 20 30 40 50 60
Distance Matrix (imputehifi)
Genomic Position
0 10 20 30 40 50 60
Genomic Position
0 10 20 30 40 50 60
Distance Matrix (linear)
Genomic Position
0 10 20 30 40 50 60
Genomic Position
0 10 20 30 40 50 60
Distance Matrix (nearest)
Genomic Position
0 10 20 30 40 50 60
Genomic Position
0 10 20 30 40 50 60
Missing 60%
Distance Matrix (ground)
Genomic Position
0 10 20 30 40 50 60
Genomic Position
0 10 20 30 40 50 60
Distance Matrix (masked)
Genomic Position
0 10 20 30 40 50 60
Genomic Position
0 10 20 30 40 50 60
Distance Matrix (FISHi-C)
Genomic Position
0 10 20 30 40 50 60
Genomic Position
0 10 20 30 40 50 60
Distance Matrix (snapfish)
Genomic Position
0 10 20 30 40 50 60
Genomic Position
0 10 20 30 40 50 60
Distance Matrix (cubic)
Genomic Position
0 10 20 30 40 50 60
Genomic Position
0 10 20 30 40 50 60
Distance Matrix (Diffusion)
Genomic Position
0 10 20 30 40 50 60
Genomic Position
0 10 20 30 40 50 60
Distance Matrix (imputehifi)
Genomic Position
0 10 20 30 40 50 60
Genomic Position
0 10 20 30 40 50 60
Distance Matrix (linear)
Genomic Position
0 10 20 30 40 50 60
Genomic Position
0 10 20 30 40 50 60
Distance Matrix (nearest)
Genomic Position
0 10 20 30 40 50 60
Genomic Position
0 10 20 30 40 50 60
Missing 70%
Distance Matrix (ground)
Genomic Position
0 10 20 30 40 50 60
Genomic Position
0 10 20 30 40 50 60
Distance Matrix (masked)
Genomic Position
0 10 20 30 40 50 60
Genomic Position
0 10 20 30 40 50 60
Distance Matrix (FISHi-C)
Genomic Position
0 10 20 30 40 50 60
Genomic Position
0 10 20 30 40 50 60
Distance Matrix (snapfish)
Genomic Position
0 10 20 30 40 50 60
Genomic Position
0 10 20 30 40 50 60
Distance Matrix (cubic)
Genomic Position
0 10 20 30 40 50 60
Genomic Position
0 10 20 30 40 50 60
Distance Matrix (Diffusion)
Genomic Position
0 10 20 30 40 50 60
Genomic Position
0 10 20 30 40 50 60
Distance Matrix (imputehifi)
Genomic Position
0 10 20 30 40 50 60
Genomic Position
0 10 20 30 40 50 60
Distance Matrix (linear)
Genomic Position
0 10 20 30 40 50 60
Genomic Position
0 10 20 30 40 50 60
Distance Matrix (nearest)
Genomic Position
0 10 20 30 40 50 60
Genomic Position
0 10 20 30 40 50 60
Missing 80%
Distance Matrix (ground)
Genomic Position
0 10 20 30 40 50 60
Genomic Position
0 10 20 30 40 50 60
Distance Matrix (masked)
Genomic Position
0 10 20 30 40 50 60
Genomic Position
0 10 20 30 40 50 60
Distance Matrix (FISHi-C)
Genomic Position
0 10 20 30 40 50 60
Genomic Position
0 10 20 30 40 50 60
Distance Matrix (snapfish)
Genomic Position
0 10 20 30 40 50 60
Genomic Position
0 10 20 30 40 50 60
Distance Matrix (cubic)
Genomic Position
0 10 20 30 40 50 60
Genomic Position
0 10 20 30 40 50 60
Distance Matrix (Diffusion)
Genomic Position
0 10 20 30 40 50 60
Genomic Position
0 10 20 30 40 50 60
Distance Matrix (imputehifi)
Genomic Position
0 10 20 30 40 50 60
Genomic Position
0 10 20 30 40 50 60
Distance Matrix (linear)
Genomic Position
0 10 20 30 40 50 60
Genomic Position
0 10 20 30 40 50 60
Distance Matrix (nearest)
Genomic Position
0 10 20 30 40 50 60
Genomic Position
0 10 20 30 40 50 60

**Supplementary Figure S8. Visual comparison of distance matrix reconstruction across varying degradation ratios. a,** Distance matrix recovery profiles under progressive missingness: Side-by-side heatmap comparison of reconstructed genomic distance matrices across graded missing rates ranging from 30% to 80% (top to bottom rows). Each row displays the reconstruction performance of seven FISH data imputation algorithms.

a

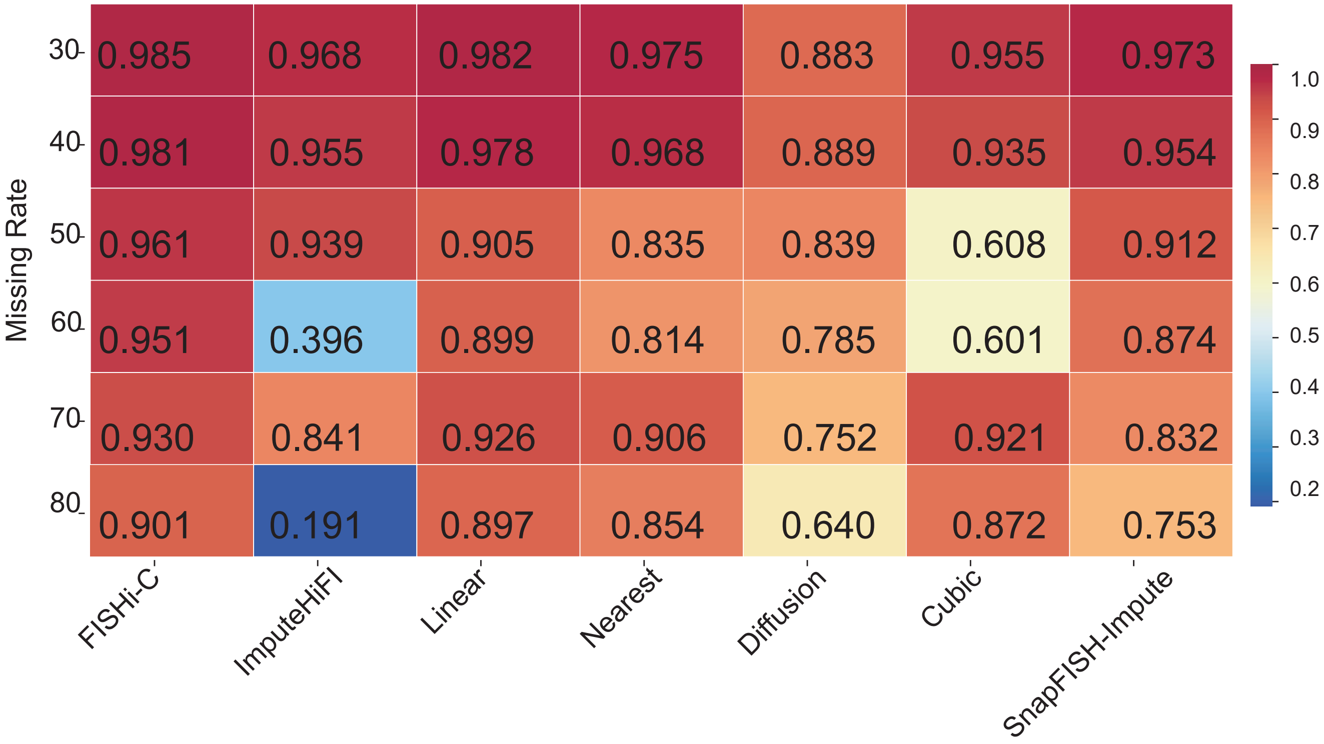

Missing Rate
30 0.985 0.968 0.982 0.975 0.883 0.955 0.973
40 0.981 0.955 0.978 0.968 0.889 0.935 0.954
50 0.961 0.939 0.905 0.835 0.839 0.608 0.912
60 0.951 0.396 0.899 0.814 0.785 0.601 0.874
70 0.930 0.841 0.926 0.906 0.752 0.921 0.832
80 0.901 0.191 0.897 0.854 0.640 0.872 0.753
FISHi-C
ImputeHiFI
Linear
Nearest
Diffusion
Cubic
SnapFISH-Impute
1.0
0.9
0.8
0.7
0.6
0.5
0.4
0.3
0.2


b

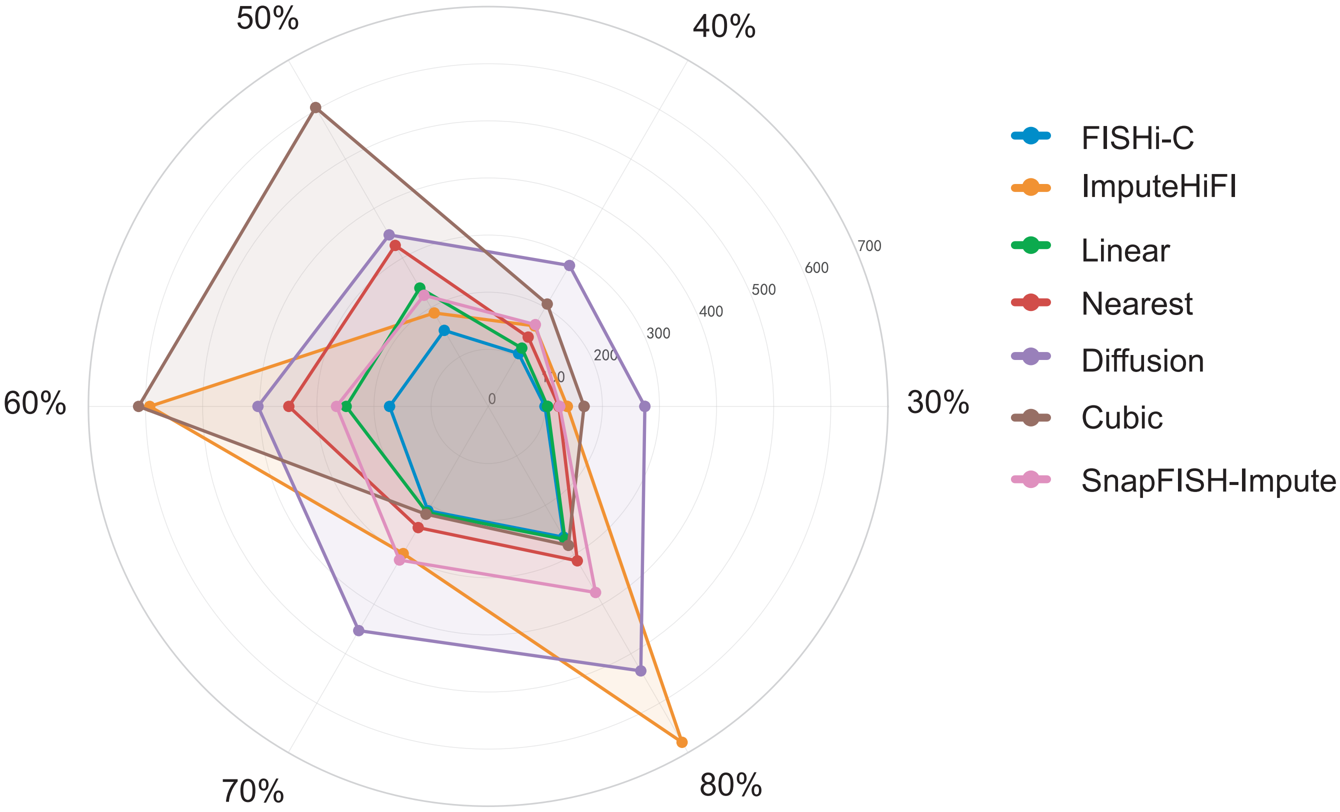

30%
40%
50%
60%
70%
80%
0
200
300
400
500
600
700
FISHi-C
ImputeHiFI
Linear
Nearest
Diffusion
Cubic
SnapFISH-Impute

**Supplementary Figure S9. Quantitative benchmark of matrix correlation and coordinate reconstruction accuracy under progressive missing rates. a,** Matrix correlation under varying missing rates: Heatmap quantifying the Pearson correlation coefficients between reconstructed and ground-truth distance matrices across graded missing rates (30% to 80%) for FISHi-C and six baseline methods, demonstrating FISHi-C's superior robust consistency. **b,** Radar chart of coordinate reconstruction error (RMSD): Radar plot benchmarking the RMSD values across the evaluated algorithms under varying data degradation regimes (30% to 80%). Lower values toward the center indicate higher spatial positioning accuracy, highlighting the geometric fidelity of FISHi-C.

a

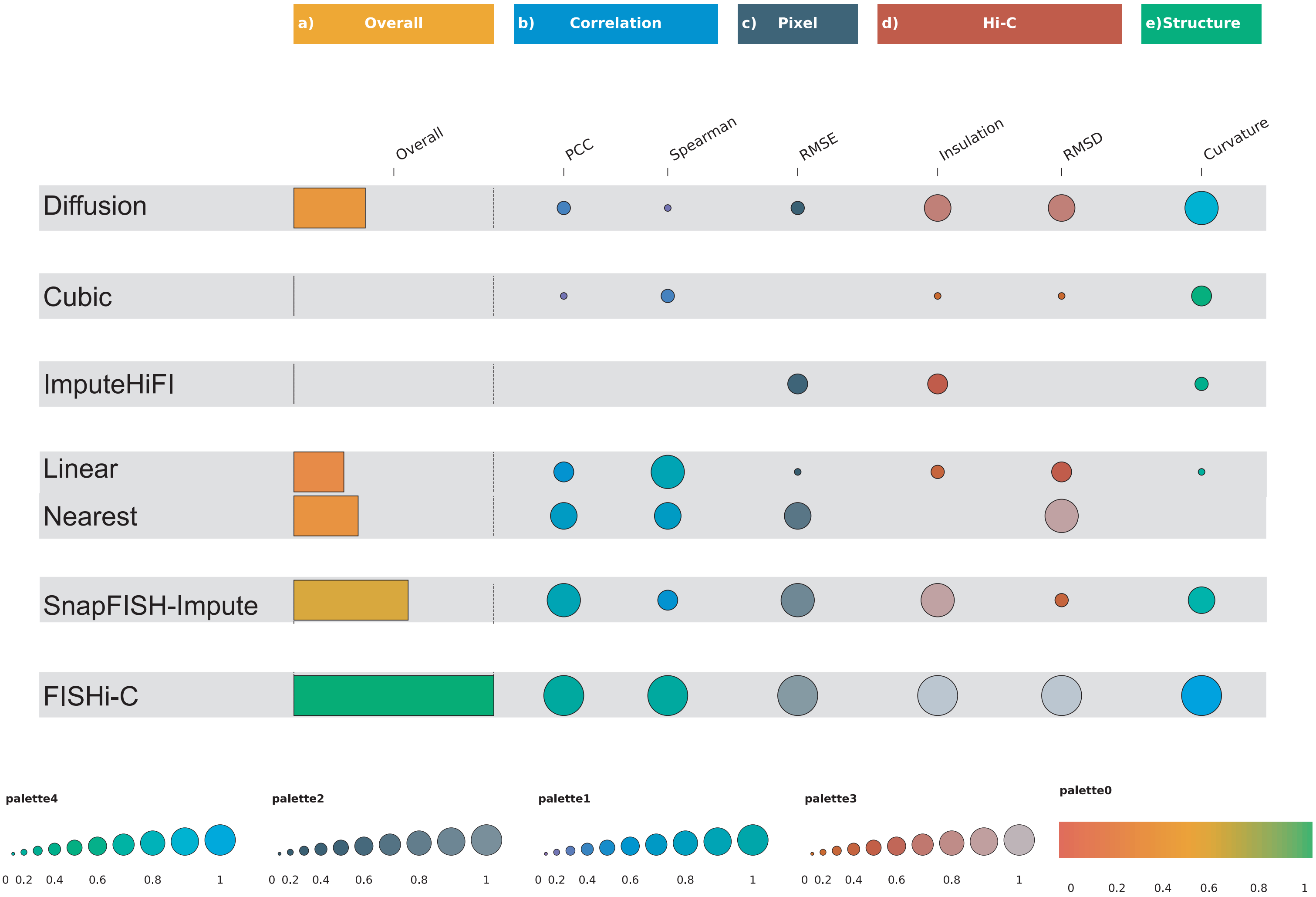

a) Overall
b) Correlation
c) Pixel
d) Hi-C
e) Structure
Overall
PCC
Spearman
RMSE
Insulation
RMSD
Curvature
Diffusion
Cubic
ImputeHiFI
Linear
Nearest
SnapFISH-Impute
FISHi-C
palette4
0 0.2 0.4 0.6 0.8 1
palette2
0 0.2 0.4 0.6 0.8 1
palette1
0 0.2 0.4 0.6 0.8 1
palette3
0 0.2 0.4 0.6 0.8 1
palette0
0 0.2 0.4 0.6 0.8 1

**Supplementary Figure S10. Comprehensive performance benchmarking of averaging metrics across all missing rates. a,** Integrated metric evaluation averaged from 30% to 80% missing rates: Multi-metric profile ranking statistical, neighbor-based, and deep learning methods based on the cumulative mean values across all simulated data degradation regimes. The evaluation framework spans five dimensions.

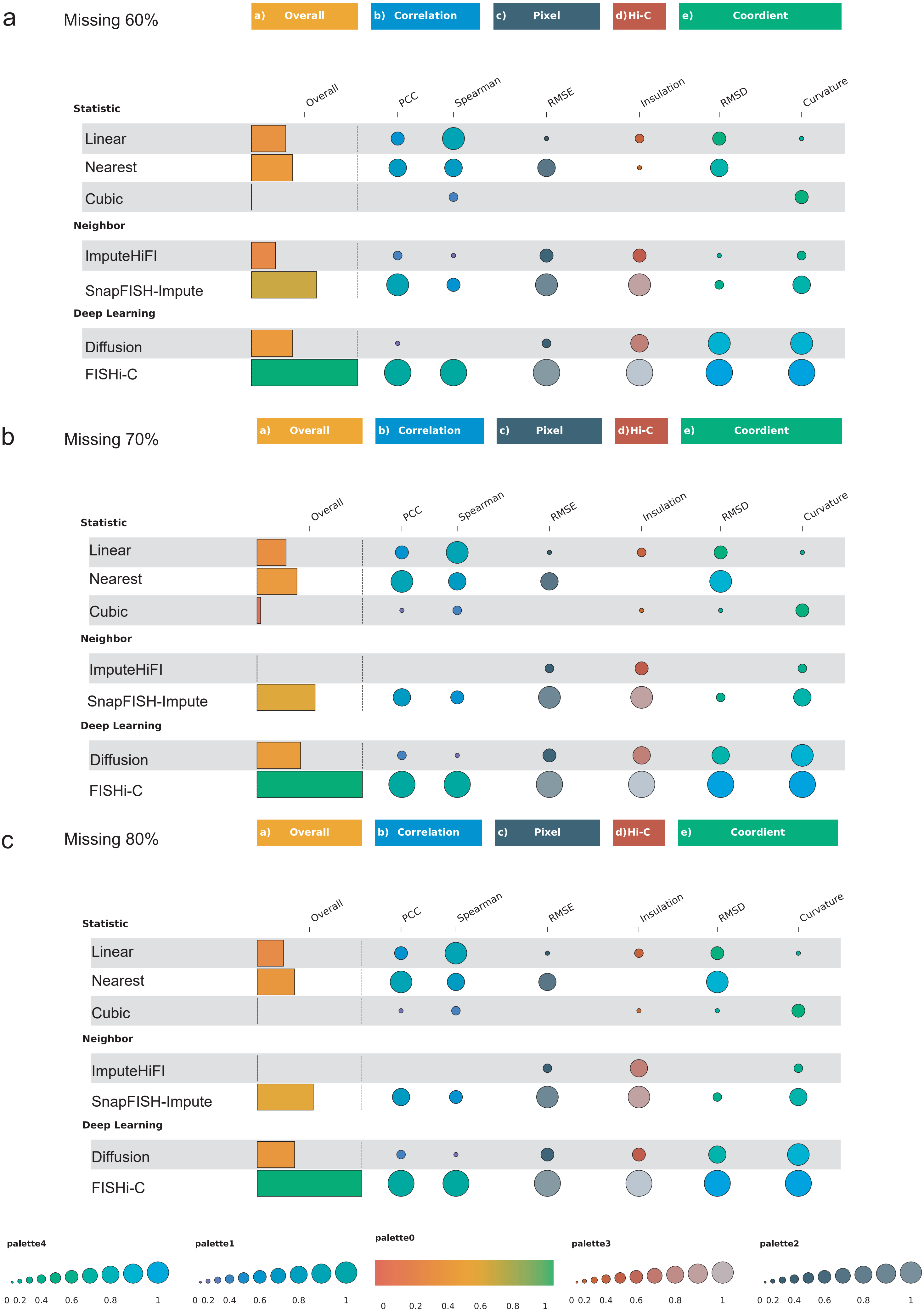

a
Missing 60%
a) Overall
b) Correlation
c) Pixel
d) Hi-C
e) Coordient
Overall
PCC
Spearman
RMSE
Insulation
RMSD
Curvature
Statistic
Linear
Nearest
Cubic
Neighbor
ImputeHiFI
SnapFISH-Impute
Deep Learning
Diffusion
FISHi-C
b
Missing 70%
a) Overall
b) Correlation
c) Pixel
d) Hi-C
e) Coordient
Overall
PCC
Spearman
RMSE
Insulation
RMSD
Curvature
Statistic
Linear
Nearest
Cubic
Neighbor
ImputeHiFI
SnapFISH-Impute
Deep Learning
Diffusion
FISHi-C
c
Missing 80%
a) Overall
b) Correlation
c) Pixel
d) Hi-C
e) Coordient
Overall
PCC
Spearman
RMSE
Insulation
RMSD
Curvature
Statistic
Linear
Nearest
Cubic
Neighbor
ImputeHiFI
SnapFISH-Impute
Deep Learning
Diffusion
FISHi-C
palette4
0 0.2 0.4 0.6 0.8 1
palette1
0 0.2 0.4 0.6 0.8 1
palette0
0 0.2 0.4 0.6 0.8 1
palette3
0 0.2 0.4 0.6 0.8 1
palette2
0 0.2 0.4 0.6 0.8 1

**Supplementary Figure S11. Method performance profiling and metric ranking under high data-degradation rates**. **a,** Comprehensive benchmark ranking at 60% missing rate: Integrated performance profiles of statistical, neighbor-based, and deep learning methods, evaluated across overall scores, correlation metrics, pixel-level deviation, Hi-C compatibility, and 3D spatial coordinate accuracy. **b,** Comprehensive benchmark ranking at 70% missing rate: Metric profile visualization under severe sparsity, demonstrating the comparative resilience and topological preservation of the evaluated algorithms. **c,** Comprehensive benchmark ranking at 80% missing rate: Robustness profiling under an extreme missingness regime. The dot sizes and color gradients mapped across the five dimensions (Overall, Correlation, Pixel, Hi-C, and Gradient/Coordinate) reflect the normalized scale values shown in the bottom color legends.

a

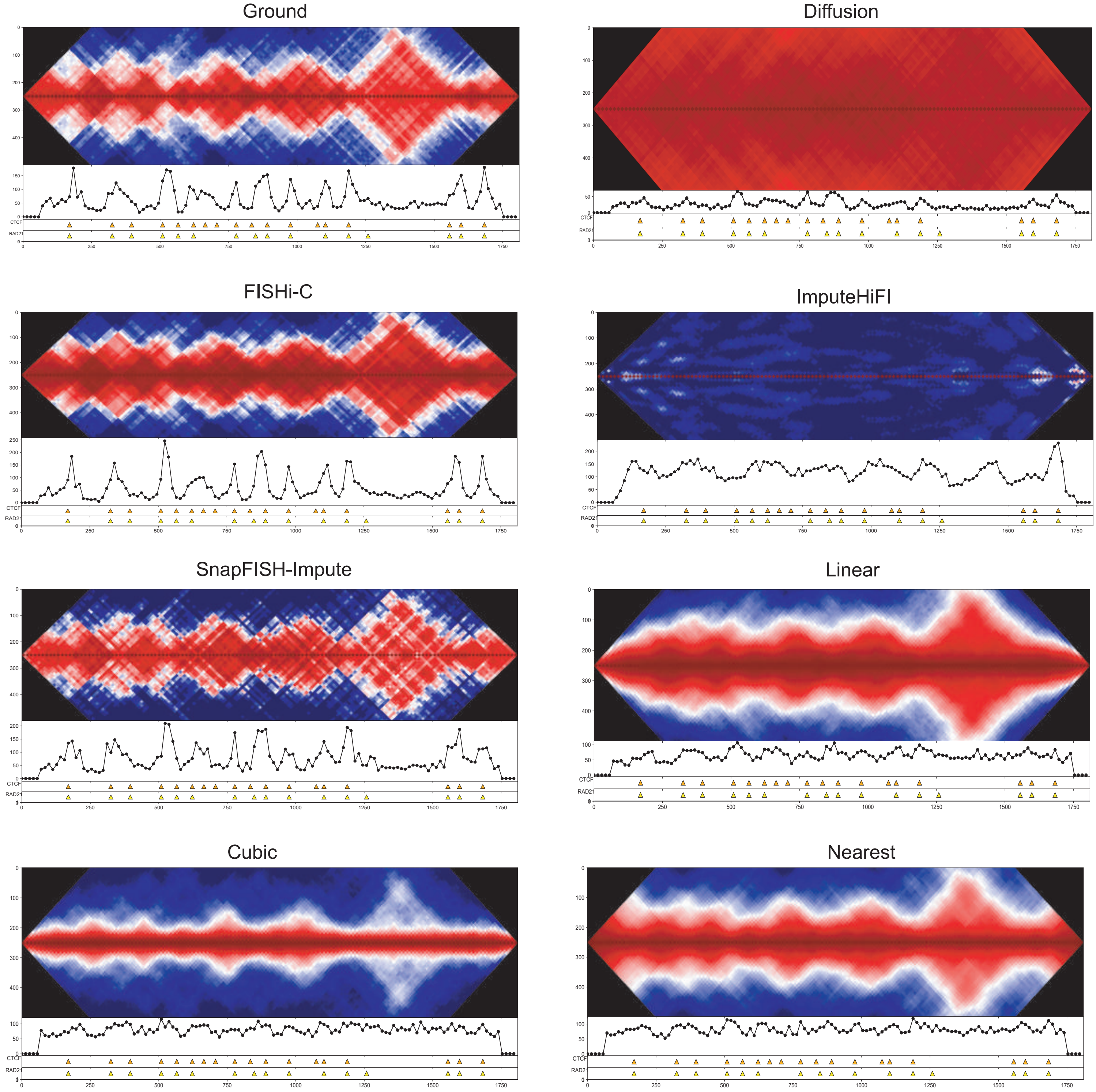

Ground
0 100 200 300 400
0 50 100 150
CTCF
RAD21
0 250 500 750 1000 1250 1500 1750
Diffusion
0 100 200 300 400
0 50
CTCF
RAD21
0 250 500 750 1000 1250 1500 1750
FISHi-C
0 100 200 300 400
0 50 100 150 200 250
CTCF
RAD21
0 250 500 750 1000 1250 1500 1750
ImputeHiFI
0 100 200 300 400
0 50 100 150 200
CTCF
RAD21
0 250 500 750 1000 1250 1500 1750
SnapFISH-Impute
0 100 200 300 400
0 50 100 150 200
CTCF
RAD21
0 250 500 750 1000 1250 1500 1750
Linear
0 100 200 300 400
0 50 100
CTCF
RAD21
0 250 500 750 1000 1250 1500 1750
Cubic
0 100 200 300 400
0 50 100
CTCF
RAD21
0 250 500 750 1000 1250 1500 1750
Nearest
0 100 200 300 400
0 50 100
CTCF
RAD21
0 250 500 750 1000 1250 1500 1750

**Supplementary Figure S12. Visual comparison of continuous chromatin domain structures and insulation boundary alignment. a,** Alignment of TAD architectures and epigenetic tracks across methods: High-resolution visualization of triangular chromatin contact domains (TADs) paired with their corresponding line profiles of continuous insulation scores. The architectural configurations are systematically compared across eight distinct frameworks: Ground Truth (Ground), Diffusion, FISHi-C, ImputeHIFI, SnapFISH-Impute, Linear interpolation, Cubic interpolation, and Nearest interpolation. Chromatographic domain profiles are aligned at the bottom of each panel with consensus CTCF and RAD21 ChIP-seq binding sites.

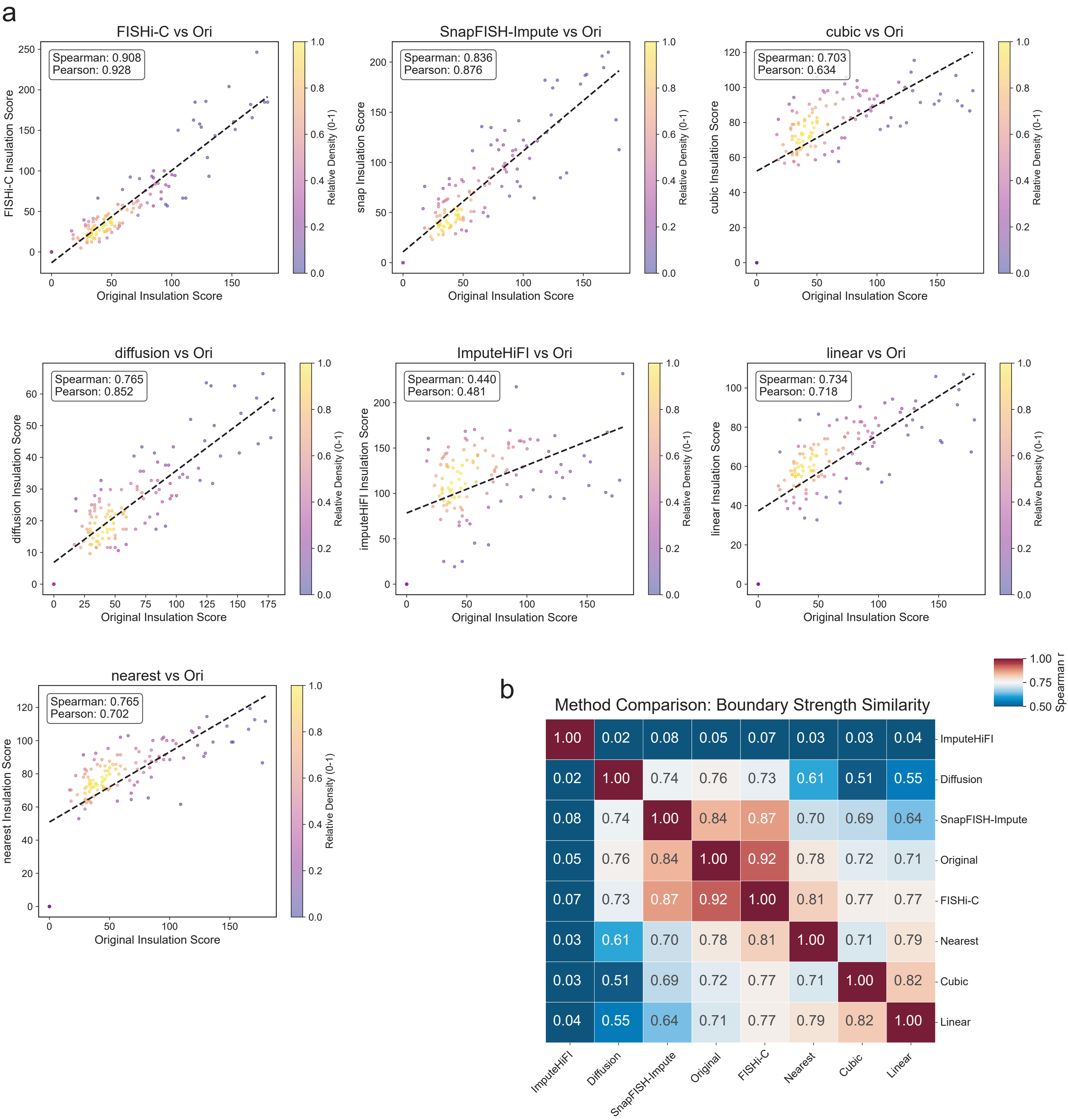

a
FISHi-C vs Ori
Spearman: 0.908
Pearson: 0.928
FISHi-C Insulation Score
0 50 100 150 200 250
Original Insulation Score
0 50 100 150
Relative Density (0-1)
0.0 0.2 0.4 0.6 0.8 1.0

SnapFISH-Impute vs Ori
Spearman: 0.836
Pearson: 0.876
snap Insulation Score
0 50 100 150 200
Original Insulation Score
0 50 100 150
Relative Density (0-1)
0.0 0.2 0.4 0.6 0.8 1.0

cubic vs Ori
Spearman: 0.703
Pearson: 0.634
cubic Insulation Score
0 20 40 60 80 100 120
Original Insulation Score
0 50 100 150
Relative Density (0-1)
0.0 0.2 0.4 0.6 0.8 1.0

diffusion vs Ori
Spearman: 0.765
Pearson: 0.852
diffusion Insulation Score
0 10 20 30 40 50 60
Original Insulation Score
0 25 50 75 100 125 150 175
Relative Density (0-1)
0.0 0.2 0.4 0.6 0.8 1.0

ImputeHiFI vs Ori
Spearman: 0.440
Pearson: 0.481
imputeHiFI Insulation Score
0 50 100 150 200
Original Insulation Score
0 50 100 150
Relative Density (0-1)
0.0 0.2 0.4 0.6 0.8 1.0

linear vs Ori
Spearman: 0.734
Pearson: 0.718
linear Insulation Score
0 20 40 60 80 100
Original Insulation Score
0 50 100 150
Relative Density (0-1)
0.0 0.2 0.4 0.6 0.8 1.0

nearest vs Ori
Spearman: 0.765
Pearson: 0.702
nearest Insulation Score
0 20 40 60 80 100 120
Original Insulation Score
0 50 100 150
Relative Density (0-1)
0.0 0.2 0.4 0.6 0.8 1.0

b
Method Comparison: Boundary Strength Similarity
Spearman r
1.00 0.75 0.50
1.00 0.02 0.08 0.05 0.07 0.03 0.03 0.04 ImputeHiFI
0.02 1.00 0.74 0.76 0.73 0.61 0.51 0.55 Diffusion
0.08 0.74 1.00 0.84 0.87 0.70 0.69 0.64 SnapFISH-Impute
0.05 0.76 0.84 1.00 0.92 0.78 0.72 0.71 Original
0.07 0.73 0.87 0.92 1.00 0.81 0.77 0.77 FISHi-C
0.03 0.61 0.70 0.78 0.81 1.00 0.71 0.79 Nearest
0.03 0.51 0.69 0.72 0.77 0.71 1.00 0.82 Cubic
0.04 0.55 0.64 0.71 0.77 0.79 0.82 1.00 Linear
ImputeHiFI Diffusion SnapFISH-Impute Original FISHi-C Nearest Cubic Linear

**Supplementary Figure S13. Quantitative evaluation of insulation score and boundary strength similarity under 80% missing rate. a,** Insulation score correlation under extreme sparsity (80% missing rate): Density scatter plots benchmarking various imputation methods (FISHi-C, SnapFISH-Impute, Cubic, Diffusion, ImputeHiFI, Linear, and Nearest) against the original reference. Pearson and Spearman correlation coefficients are indicated within each panel, highlighting FISHi-C's robust boundary recovery performance under severe data degradation. **b,** Method comparison on boundary strength similarity: Heatmap illustrating the pairwise Spearman correlation matrix of structural boundary strengths calculated among all evaluated algorithms and the original baseline under the 80% missingness regime.

a

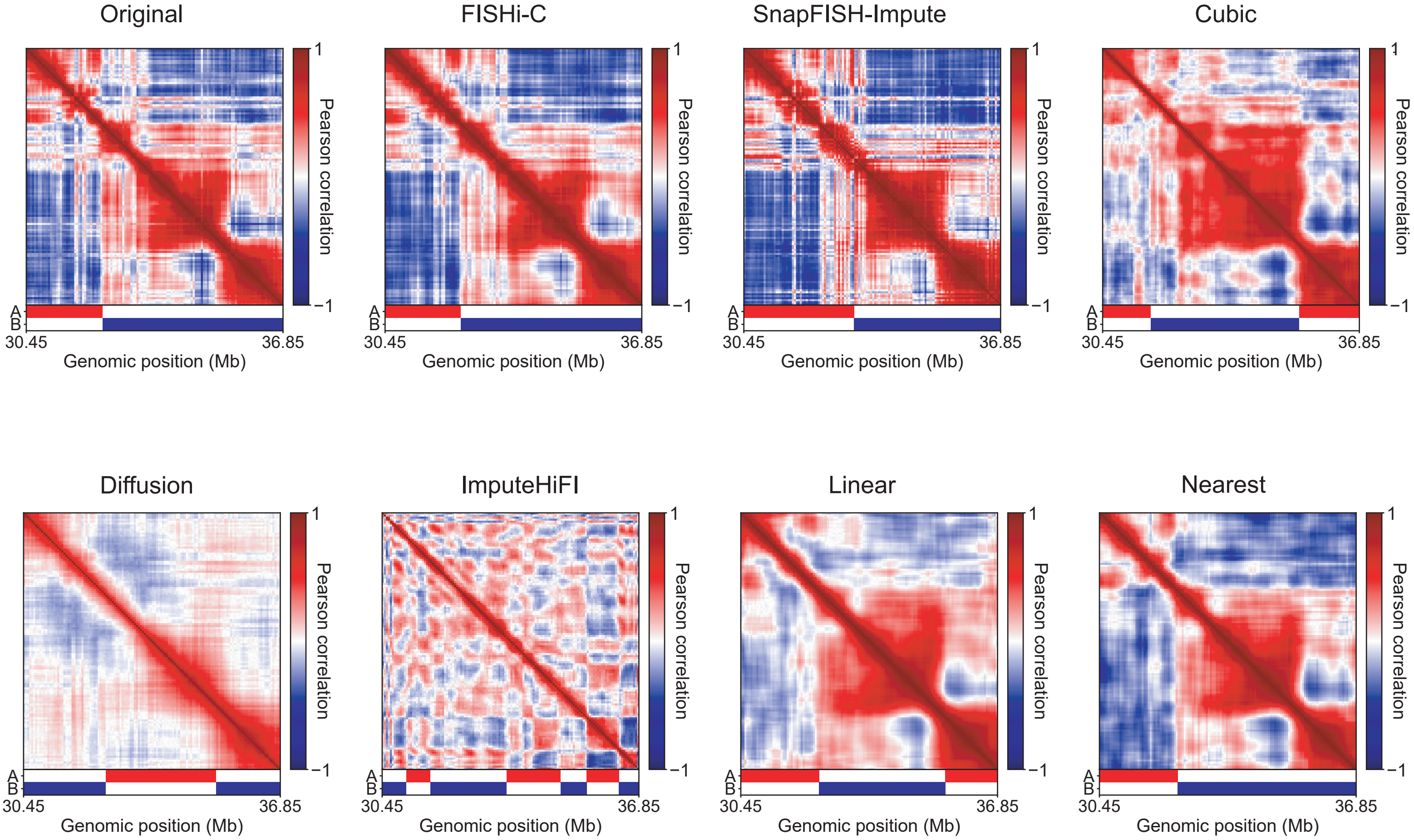

Original
1
Pearson correlation
−1
A
B
30.45
36.85
Genomic position (Mb)
FISHi-C
1
Pearson correlation
−1
A
B
30.45
36.85
Genomic position (Mb)
SnapFISH-Impute
1
Pearson correlation
−1
A
B
30.45
36.85
Genomic position (Mb)
Cubic
1
Pearson correlation
−1
A
B
30.45
36.85
Genomic position (Mb)
Diffusion
1
Pearson correlation
−1
A
B
30.45
36.85
Genomic position (Mb)
ImputeHiFI
1
Pearson correlation
−1
A
B
30.45
36.85
Genomic position (Mb)
Linear
1
Pearson correlation
−1
A
B
30.45
36.85
Genomic position (Mb)
Nearest
1
Pearson correlation
−1
A
B
30.45
36.85
Genomic position (Mb)

**Supplementary Figure S14. Visual benchmarking of localized Pearson correlation matrices and A/B compartment profiles. a,** Alignment of A/B compartment patterns across reconstruction methods: High-resolution heatmaps of localized Pearson correlation matrices within a specific genomic coordinate (30.45–36.85 Mb). The structural fidelity and sub-compartment definitions are compared across eight configurations: Original, FISHi-C, SnapFISH-Impute, Cubic interpolation, Diffusion, ImputeHiFI, Linear interpolation, and Nearest interpolation. Reconstructed contact features are aligned at the bottom of each panel with corresponding genomic A/B compartment assignment tracks.

a

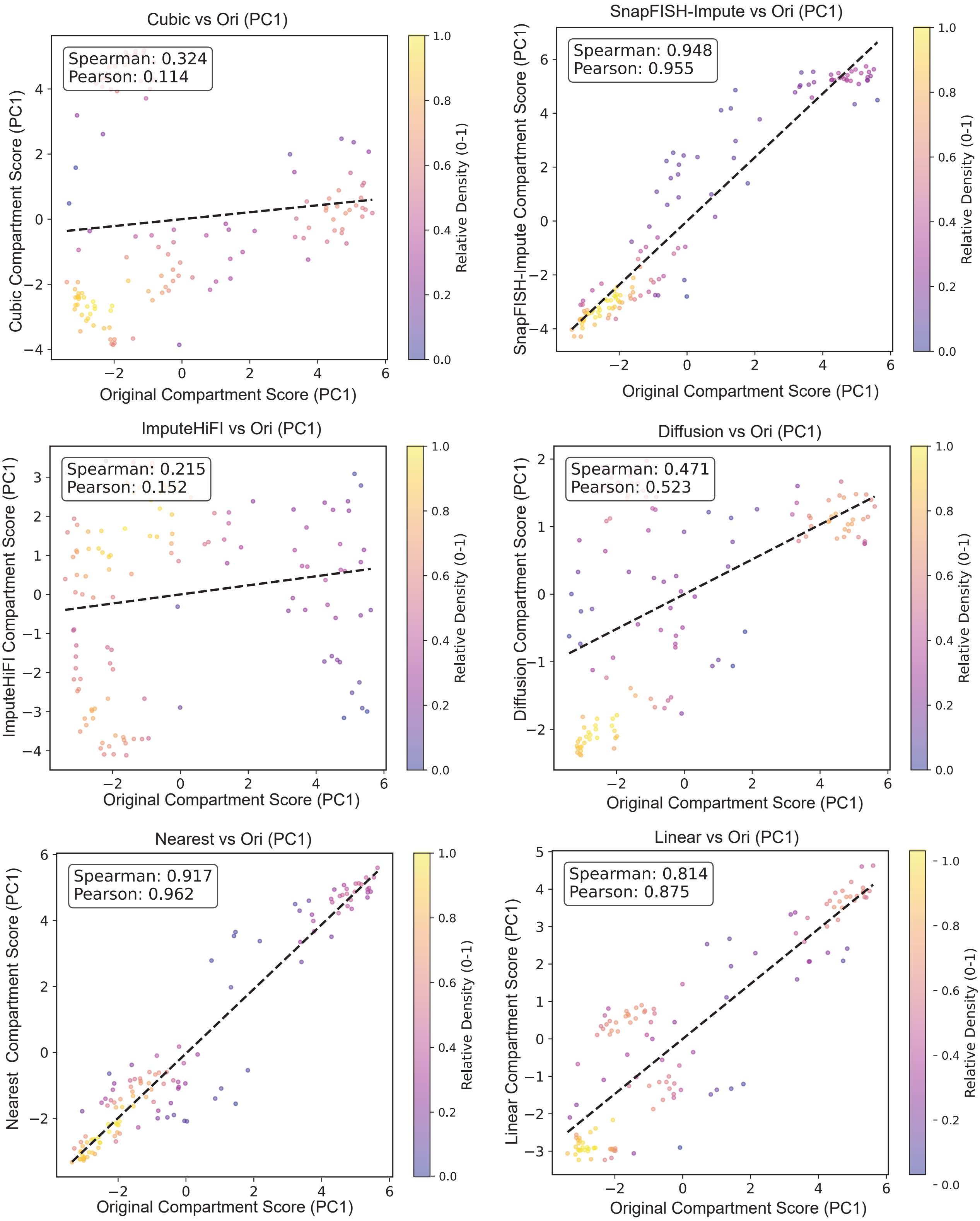


Cubic vs Ori (PC1)
Spearman: 0.324
Pearson: 0.114
Cubic Compartment Score (PC1)
4
2
0
−2
−4
−2 0 2 4 6
Original Compartment Score (PC1)
1.0
0.8
0.6
0.4
0.2
0.0
Relative Density (0-1)

SnapFISH-Impute vs Ori (PC1)
Spearman: 0.948
Pearson: 0.955
SnapFISH-Impute Compartment Score (PC1)
6
4
2
0
−2
−4
−2 0 2 4 6
Original Compartment Score (PC1)
1.0
0.8
0.6
0.4
0.2
0.0
Relative Density (0-1)

ImputeHiFI vs Ori (PC1)
Spearman: 0.215
Pearson: 0.152
ImputeHiFI Compartment Score (PC1)
3
2
1
0
−1
−2
−3
−4
−2 0 2 4 6
Original Compartment Score (PC1)
1.0
0.8
0.6
0.4
0.2
0.0
Relative Density (0-1)

Diffusion vs Ori (PC1)
Spearman: 0.471
Pearson: 0.523
Diffusion Compartment Score (PC1)
2
1
0
−1
−2
−2 0 2 4 6
Original Compartment Score (PC1)
1.0
0.8
0.6
0.4
0.2
0.0
Relative Density (0-1)

Nearest vs Ori (PC1)
Spearman: 0.917
Pearson: 0.962
Nearest Compartment Score (PC1)
6
4
2
0
−2
−2 0 2 4 6
Original Compartment Score (PC1)
1.0
0.8
0.6
0.4
0.2
0.0
Relative Density (0-1)

Linear vs Ori (PC1)
Spearman: 0.814
Pearson: 0.875
Linear Compartment Score (PC1)
5
4
3
2
1
0
−1
−2
−3
−2 0 2 4 6
Original Compartment Score (PC1)
1.0
0.8
0.6
0.4
0.2
0.0
Relative Density (0-1)

**Supplementary Figure S15. Quantitative benchmark of A/B compartment score correlation across reconstruction methods**. **a,** Compartment score consistency via first principal component (PC1) alignment: Density scatter plots benchmarking the reconstruction fidelity of genomic compartment scores (PC1) across six frameworks (SnapFISH-Impute, Cubic, Diffusion, ImputeHiFI, Linear, and Nearest) against the original reference. Each panel displays the calculated Spearman and Pearson correlation.

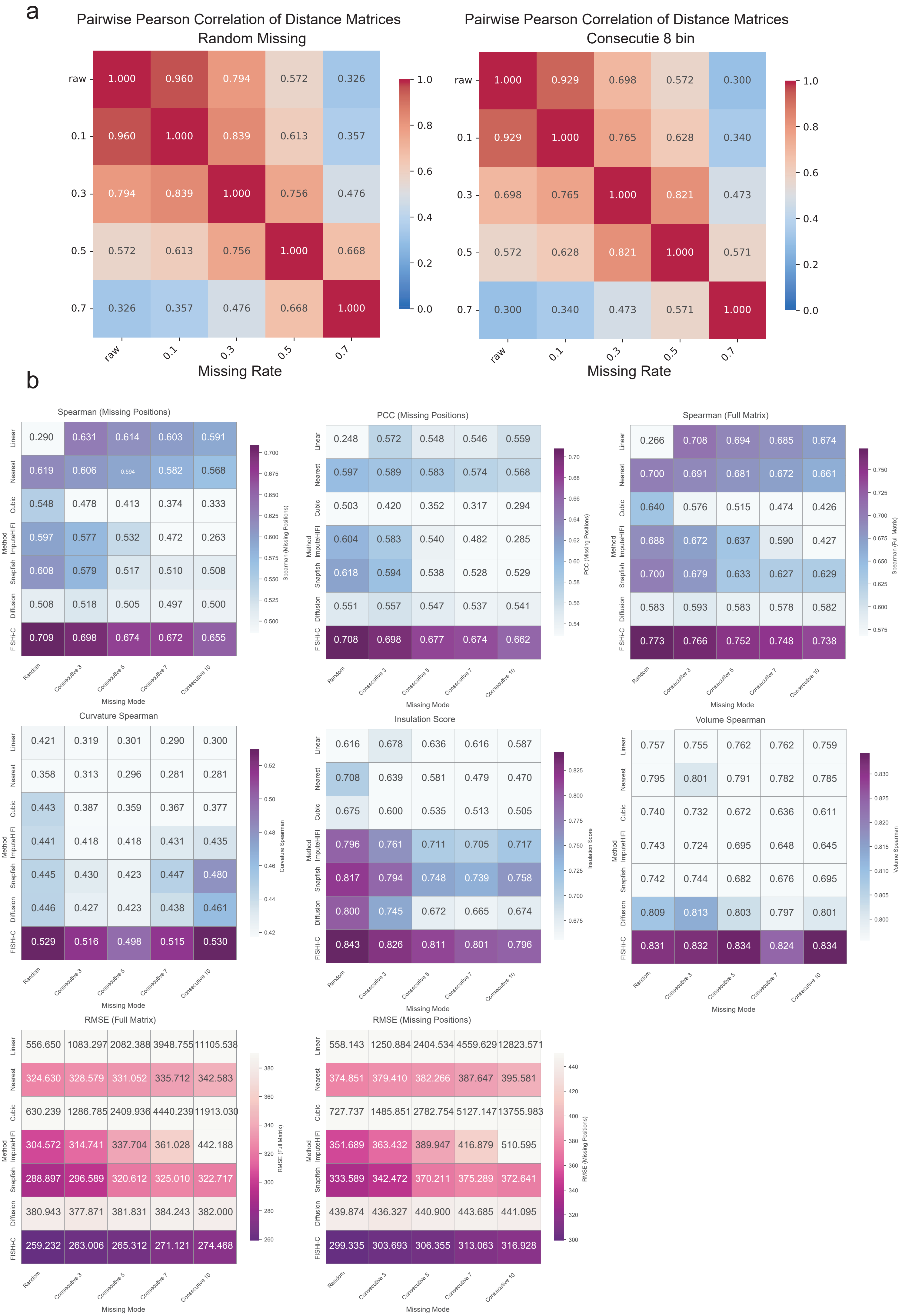

a
Pairwise Pearson Correlation of Distance Matrices
Random Missing
raw 1.000 0.960 0.794 0.572 0.326
0.1 0.960 1.000 0.839 0.613 0.357
0.3 0.794 0.839 1.000 0.756 0.476
0.5 0.572 0.613 0.756 1.000 0.668
0.7 0.326 0.357 0.476 0.668 1.000
raw 0.1 0.3 0.5 0.7
Missing Rate
1.0 0.8 0.6 0.4 0.2 0.0
Pairwise Pearson Correlation of Distance Matrices
Consecutie 8 bin
raw 1.000 0.929 0.698 0.572 0.300
0.1 0.929 1.000 0.765 0.628 0.340
0.3 0.698 0.765 1.000 0.821 0.473
0.5 0.572 0.628 0.821 1.000 0.571
0.7 0.300 0.340 0.473 0.571 1.000
raw 0.1 0.3 0.5 0.7
Missing Rate
1.0 0.8 0.6 0.4 0.2 0.0
b
Spearman (Missing Positions)
Method
Linear 0.290 0.631 0.614 0.603 0.591
Nearest 0.619 0.606 0.594 0.582 0.568
Cubic 0.548 0.478 0.413 0.374 0.333
ImputeHIFI 0.597 0.577 0.532 0.472 0.263
Snapfish 0.608 0.579 0.517 0.510 0.508
Diffusion 0.508 0.518 0.505 0.497 0.500
FISHi-C 0.709 0.698 0.674 0.672 0.655
Random Consecutive 3 Consecutive 5 Consecutive 7 Consecutive 10
Missing Mode
0.700 0.675 0.650 0.625 0.600 0.575 0.550 0.525 0.500
Spearman (Missing Positions)
PCC (Missing Positions)
Method
Linear 0.248 0.572 0.548 0.546 0.559
Nearest 0.597 0.589 0.583 0.574 0.568
Cubic 0.503 0.420 0.352 0.317 0.294
ImputeHIFI 0.604 0.583 0.540 0.482 0.285
Snapfish 0.618 0.594 0.538 0.528 0.529
Diffusion 0.551 0.557 0.547 0.537 0.541
FISHi-C 0.708 0.698 0.677 0.674 0.662
Random Consecutive 3 Consecutive 5 Consecutive 7 Consecutive 10
Missing Mode
0.70 0.68 0.66 0.64 0.62 0.60 0.58 0.56 0.54
PCC (Missing Positions)
Spearman (Full Matrix)
Method
Linear 0.266 0.708 0.694 0.685 0.674
Nearest 0.700 0.691 0.681 0.672 0.661
Cubic 0.640 0.576 0.515 0.474 0.426
ImputeHIFI 0.688 0.672 0.637 0.590 0.427
Snapfish 0.700 0.679 0.633 0.627 0.629
Diffusion 0.583 0.593 0.583 0.578 0.582
FISHi-C 0.773 0.766 0.752 0.748 0.738
Random Consecutive 3 Consecutive 5 Consecutive 7 Consecutive 10
Missing Mode
0.750 0.725 0.700 0.675 0.650 0.625 0.600 0.575
Spearman (Full Matrix)
Curvature Spearman
Method
Linear 0.421 0.319 0.301 0.290 0.300
Nearest 0.358 0.313 0.296 0.281 0.281
Cubic 0.443 0.387 0.359 0.367 0.377
ImputeHIFI 0.441 0.418 0.418 0.431 0.435
Snapfish 0.445 0.430 0.423 0.447 0.480
Diffusion 0.446 0.427 0.423 0.438 0.461
FISHi-C 0.529 0.516 0.498 0.515 0.530
Random Consecutive 3 Consecutive 5 Consecutive 7 Consecutive 10
Missing Mode
0.52 0.50 0.48 0.46 0.44 0.42
Curvature Spearman
Insulation Score
Method
Linear 0.616 0.678 0.636 0.616 0.587
Nearest 0.708 0.639 0.581 0.479 0.470
Cubic 0.675 0.600 0.535 0.513 0.505
ImputeHIFI 0.796 0.761 0.711 0.705 0.717
Snapfish 0.817 0.794 0.748 0.739 0.758
Diffusion 0.800 0.745 0.672 0.665 0.674
FISHi-C 0.843 0.826 0.811 0.801 0.796
Random Consecutive 3 Consecutive 5 Consecutive 7 Consecutive 10
Missing Mode
0.825 0.800 0.775 0.750 0.725 0.700 0.675
Insulation Score
Volume Spearman
Method
Linear 0.757 0.755 0.762 0.762 0.759
Nearest 0.795 0.801 0.791 0.782 0.785
Cubic 0.740 0.732 0.672 0.636 0.611
ImputeHIFI 0.743 0.724 0.695 0.648 0.645
Snapfish 0.742 0.744 0.682 0.676 0.695
Diffusion 0.809 0.813 0.803 0.797 0.801
FISHi-C 0.831 0.832 0.834 0.824 0.834
Random Consecutive 3 Consecutive 5 Consecutive 7 Consecutive 10
Missing Mode
0.830 0.825 0.820 0.815 0.810 0.805 0.800
Volume Spearman
RMSE (Full Matrix)
Method
Linear 556.650 1083.297 2082.388 3948.755 11105.538
Nearest 324.630 328.579 331.052 335.712 342.583
Cubic 630.239 1286.785 2409.936 4440.239 11913.030
ImputeHIFI 304.572 314.741 337.704 361.028 442.188
Snapfish 288.897 296.589 320.612 325.010 322.717
Diffusion 380.943 377.871 381.831 384.243 382.000
FISHi-C 259.232 263.006 265.312 271.121 274.468
Random Consecutive 3 Consecutive 5 Consecutive 7 Consecutive 10
Missing Mode
380 360 340 320 300 280 260
RMSE (Full Matrix)
RMSE (Missing Positions)
Method
Linear 558.143 1250.884 2404.534 4559.629 12823.571
Nearest 374.851 379.410 382.266 387.647 395.581
Cubic 727.737 1485.851 2782.754 5127.147 13755.983
ImputeHIFI 351.689 363.432 389.947 416.879 510.595
Snapfish 333.589 342.472 370.211 375.289 372.641
Diffusion 439.874 436.327 440.900 443.685 441.095
FISHi-C 299.335 303.693 306.355 313.063 316.928
Random Consecutive 3 Consecutive 5 Consecutive 7 Consecutive 10
Missing Mode
440 420 400 380 360 340 320 300
RMSE (Missing Positions)

**Supplementary Figure S16. Influence of missing patterns on intercellular similarity and multi-metric performance benchmarking. a,** Impact of missing patterns on intercellular matrix similarity: Pairwise Pearson correlation matrices of distance maps under two distinct sparsity regimes: Random Missing (left) and Consecutive 8-bin Missing (right) across progressive missing rates (raw to 0.7), illustrating how structural degradation patterns perturb the calculation of single-cell similarities. **b,** Multi-metric performance profiling under distinct missing patterns: Heatmaps evaluating the imputation and reconstruction fidelity of baseline methods against our model (bottom row, "Our":"FISHi-C") under various masking categories (Random, Consecutive 3, Consecutive 5, Consecutive 7, and Consecutive 10). The evaluation matrix spans eight complementary benchmarks.

a

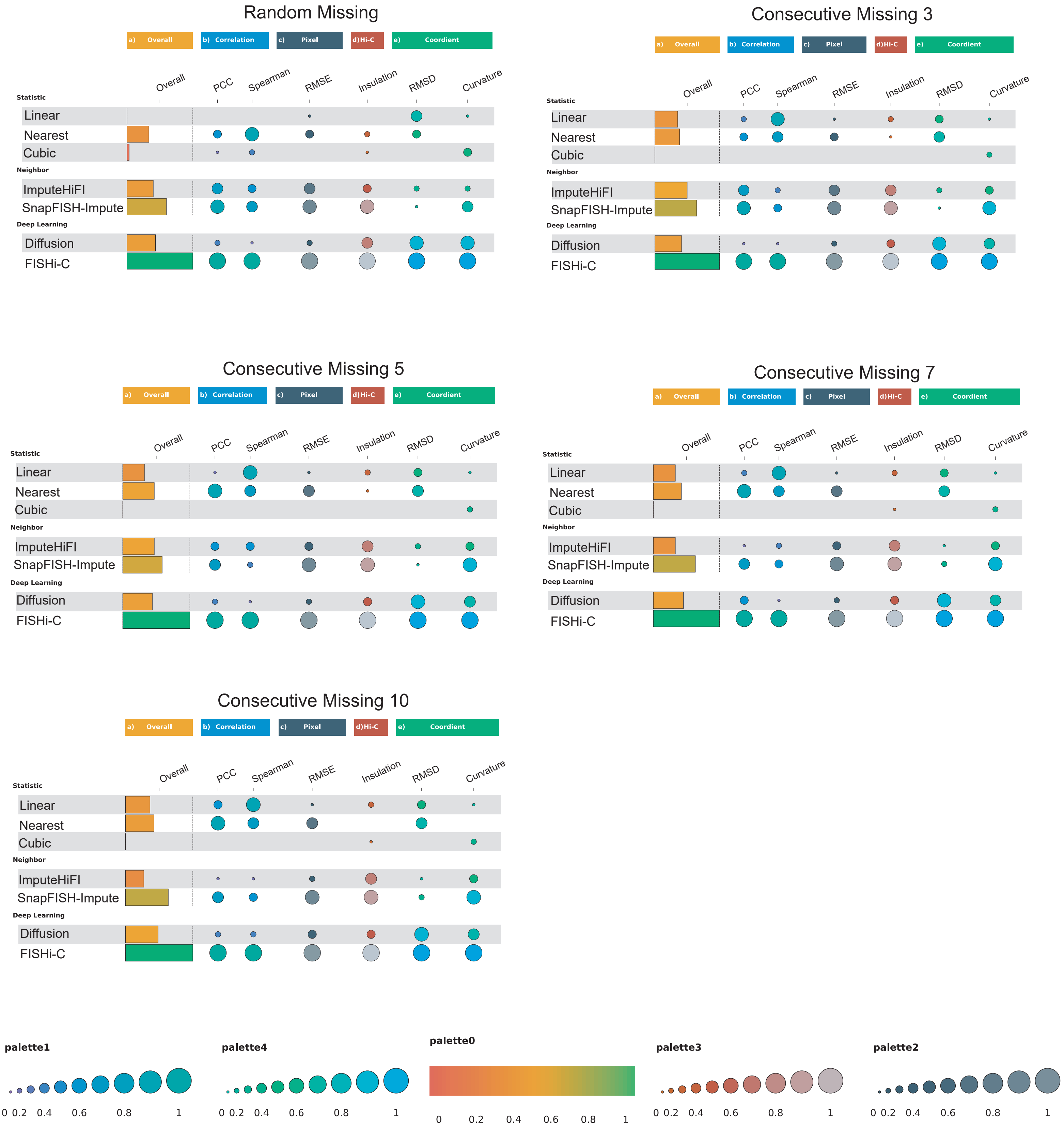

Random Missing
a) Overall
b) Correlation
c) Pixel
d)Hi-C
e) Coordient
Overall
PCC
Spearman
RMSE
Insulation
RMSD
Curvature
Statistic
Linear
Nearest
Cubic
Neighbor
ImputeHiFI
SnapFISH-Impute
Deep Learning
Diffusion
FISHi-C
Consecutive Missing 3
a) Overall
b) Correlation
c) Pixel
d)Hi-C
e) Coordient
Overall
PCC
Spearman
RMSE
Insulation
RMSD
Curvature
Statistic
Linear
Nearest
Cubic
Neighbor
ImputeHiFI
SnapFISH-Impute
Deep Learning
Diffusion
FISHi-C
Consecutive Missing 5
a) Overall
b) Correlation
c) Pixel
d)Hi-C
e) Coordient
Overall
PCC
Spearman
RMSE
Insulation
RMSD
Curvature
Statistic
Linear
Nearest
Cubic
Neighbor
ImputeHiFI
SnapFISH-Impute
Deep Learning
Diffusion
FISHi-C
Consecutive Missing 7
a) Overall
b) Correlation
c) Pixel
d)Hi-C
e) Coordient
Overall
PCC
Spearman
RMSE
Insulation
RMSD
Curvature
Statistic
Linear
Nearest
Cubic
Neighbor
ImputeHiFI
SnapFISH-Impute
Deep Learning
Diffusion
FISHi-C
Consecutive Missing 10
a) Overall
b) Correlation
c) Pixel
d)Hi-C
e) Coordient
Overall
PCC
Spearman
RMSE
Insulation
RMSD
Curvature
Statistic
Linear
Nearest
Cubic
Neighbor
ImputeHiFI
SnapFISH-Impute
Deep Learning
Diffusion
FISHi-C
palette1
0 0.2 0.4 0.6 0.8 1
palette4
0 0.2 0.4 0.6 0.8 1
palette0
0 0.2 0.4 0.6 0.8 1
palette3
0 0.2 0.4 0.6 0.8 1
palette2
0 0.2 0.4 0.6 0.8 1

**Supplementary Figure S17. Multi-metric performance ranking and robustness profiling across distinct missing modes. a,** Comprehensive benchmarking across random and consecutive data-degradation patterns: Integrated performance profiles and multi-metric rankings of statistical, neighbor-based, and deep learning methods evaluated under five distinct masking patterns: Random Missing, Consecutive Missing 3, Consecutive Missing 5, Consecutive Missing 7, and Consecutive Missing 10. For each pattern, algorithmic fidelity is profiled across five dimensional scales: Overall, Correlation, Pixel, Hi-C, and Coordinate. Normalized metric scales, dot sizes, and color palettes are detailed in the legends at the bottom.

a

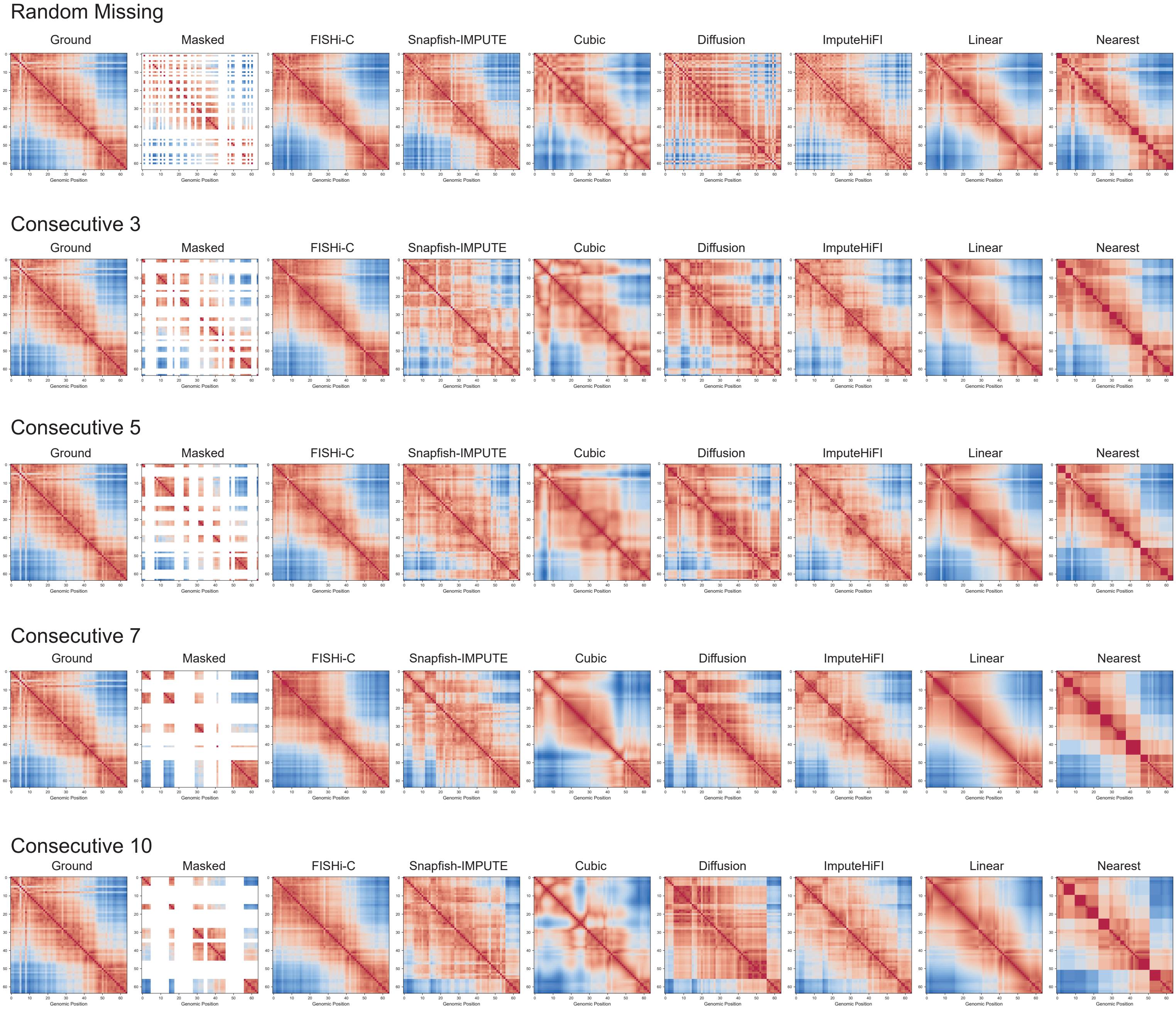

Random Missing
Ground
Masked
FISHi-C
Snapfish-IMPUTE
Cubic
Diffusion
ImputeHiFI
Linear
Nearest
0 10 20 30 40 50 60
Genomic Position
Consecutive 3
Ground
Masked
FISHi-C
Snapfish-IMPUTE
Cubic
Diffusion
ImputeHiFI
Linear
Nearest
0 10 20 30 40 50 60
Genomic Position
Consecutive 5
Ground
Masked
FISHi-C
Snapfish-IMPUTE
Cubic
Diffusion
ImputeHiFI
Linear
Nearest
0 10 20 30 40 50 60
Genomic Position
Consecutive 7
Ground
Masked
FISHi-C
Snapfish-IMPUTE
Cubic
Diffusion
ImputeHiFI
Linear
Nearest
0 10 20 30 40 50 60
Genomic Position
Consecutive 10
Ground
Masked
FISHi-C
Snapfish-IMPUTE
Cubic
Diffusion
ImputeHiFI
Linear
Nearest
0 10 20 30 40 50 60
Genomic Position

**Supplementary Figure S18. Visual comparison of distance matrix reconstruction across distinct missing modes. a,** Spatial distance matrix recovery under random and consecutive masking: Side-by-side heatmap comparison of reconstructed genomic distance matrices evaluated under five operational missing patterns (top to bottom rows): Random Missing, Consecutive Missing 3, Consecutive Missing 5, Consecutive Missing 7, and Consecutive Missing 10. Each row visualizes the structural fidelity recovered by nine independent frameworks: Ground Truth (Distance Matrix ground), the degraded input (Distance Matrix masked), FISHi-C (our), SnapFISH-Impute (snapfish), Cubic interpolation, Diffusion, ImputeHiFI, Linear interpolation, and Nearest interpolation.

a

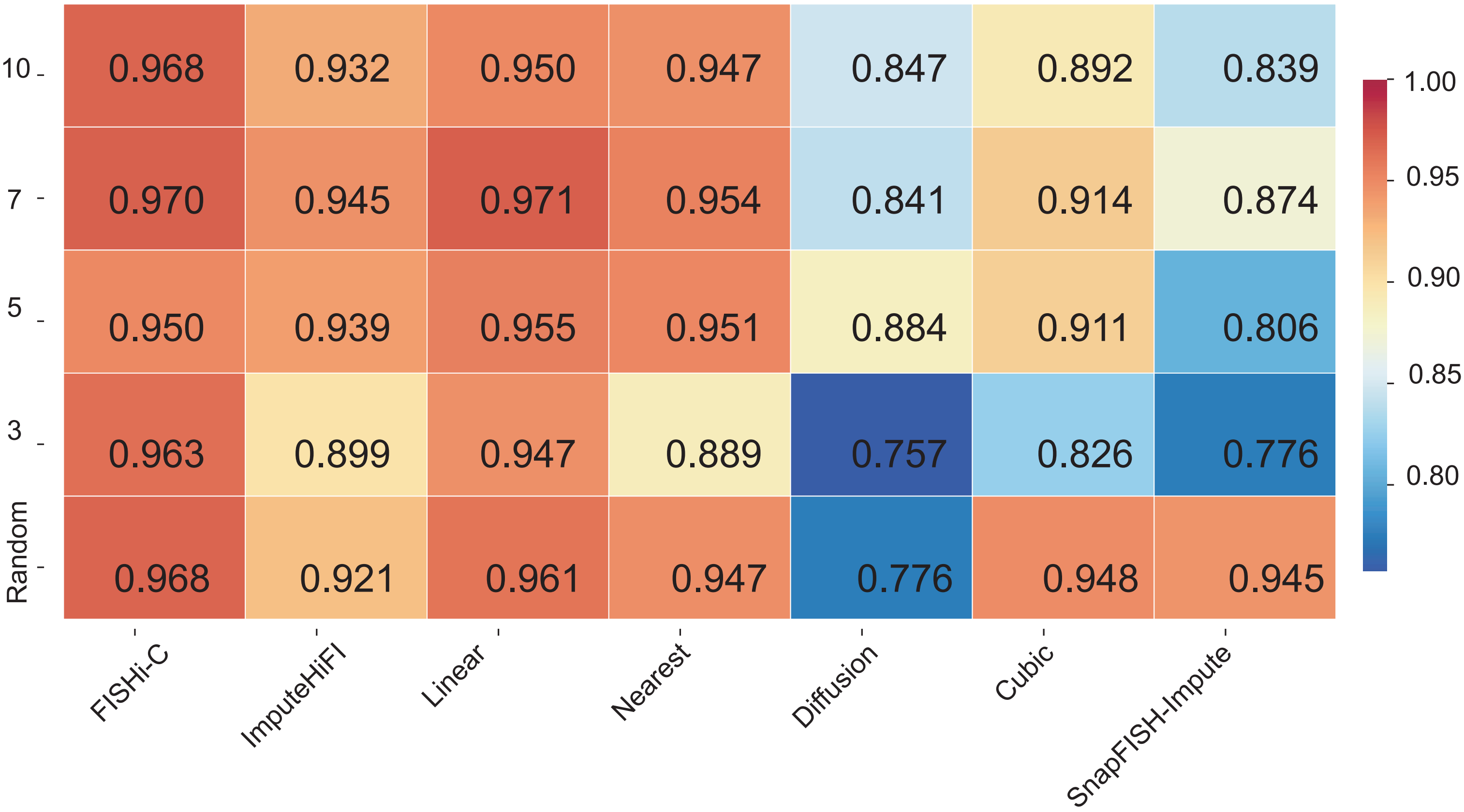

10 0.968 0.932 0.950 0.947 0.847 0.892 0.839
7 0.970 0.945 0.971 0.954 0.841 0.914 0.874
5 0.950 0.939 0.955 0.951 0.884 0.911 0.806
3 0.963 0.899 0.947 0.889 0.757 0.826 0.776
Random 0.968 0.921 0.961 0.947 0.776 0.948 0.945
FISHi-C
ImputeHiFI
Linear
Nearest
Diffusion
Cubic
SnapFISH-Impute
1.00
0.95
0.90
0.85
0.80


b

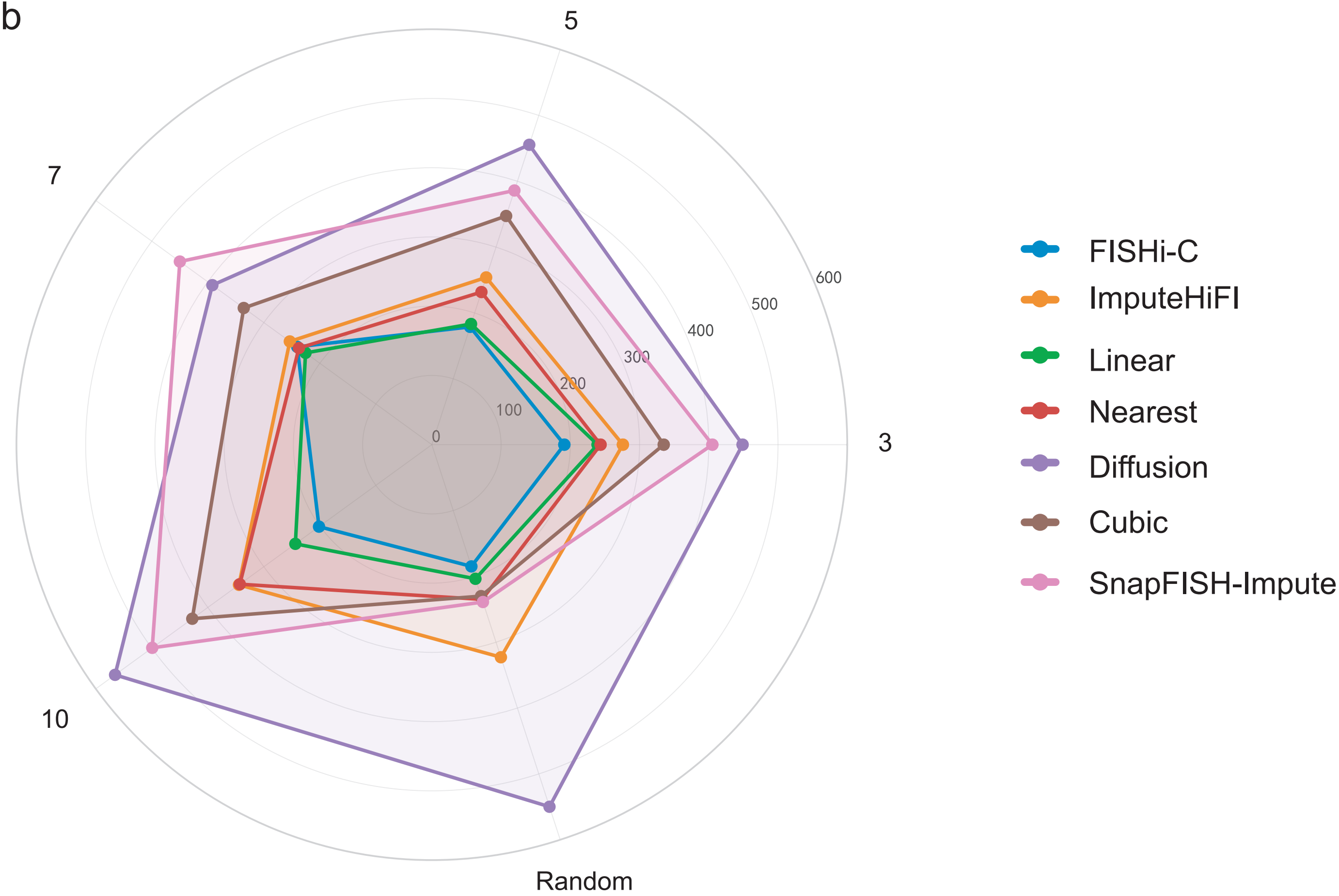

3
5
7
10
Random
0
100
200
300
400
500
600
FISHi-C
ImputeHiFI
Linear
Nearest
Diffusion
Cubic
SnapFISH-Impute

**Supplementary Figure S19. Quantitative benchmark of single cell matrix correlation and coordinate reconstruction accuracy across distinct missing patterns. a,** Matrix correlation across different missing modes: Heatmap quantifying the Pearson correlation coefficients between reconstructed and ground-truth distance matrices across five missing patterns (Random, Consecutive 3, 5, 7, and 10) for FISHi-C and six baseline methods, demonstrating FISHi-C's robust performance. **b,** Radar chart of coordinate reconstruction error (RMSD): Radar plot benchmarking the RMSD values across the evaluated algorithms under the five distinct missing modes. Lower values toward the center indicate higher spatial positioning accuracy, highlighting the geometric fidelity of FISHi-C.

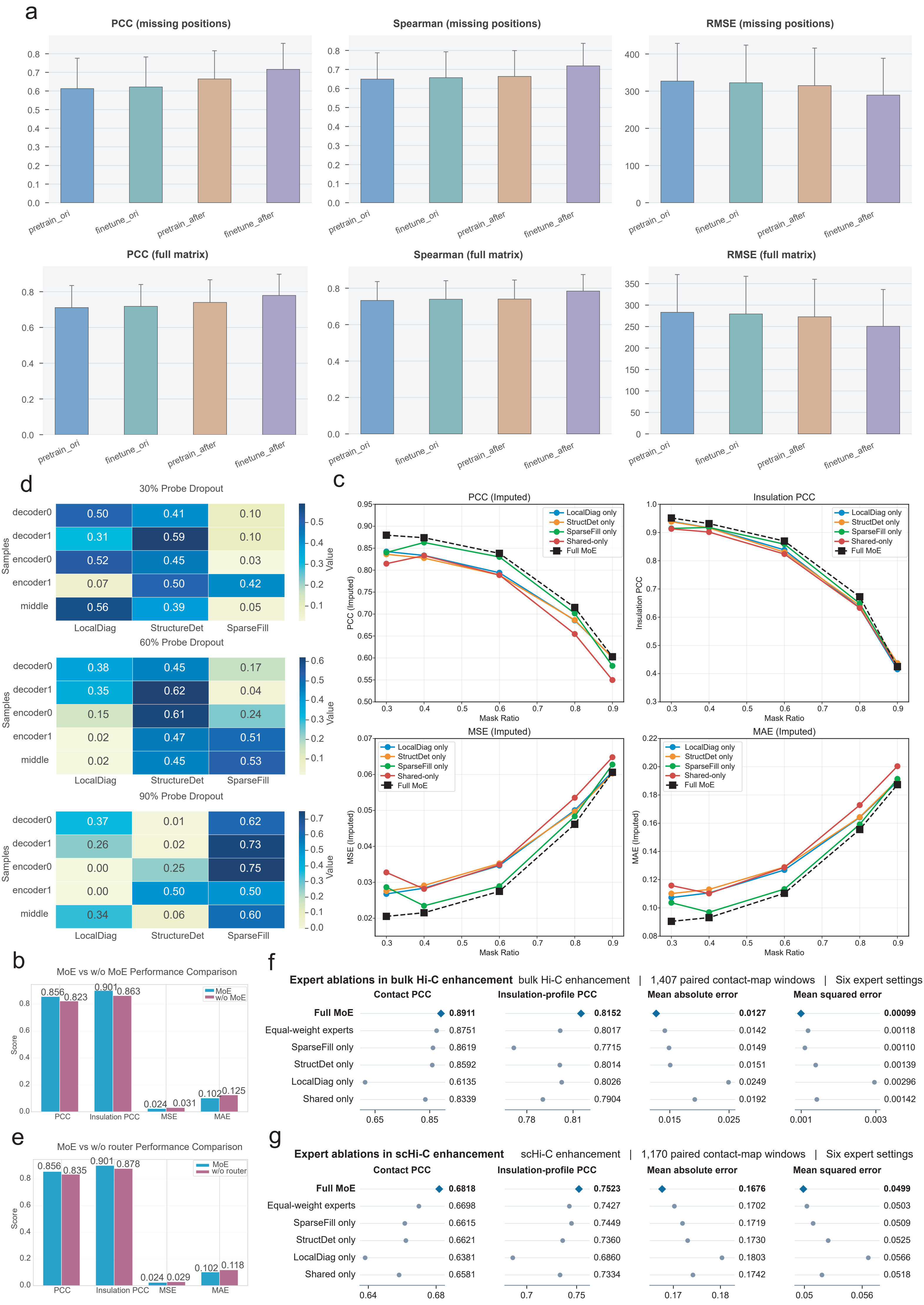

a
PCC (missing positions)
0.8
0.7
0.6
0.5
0.4
0.3
0.2
0.1
0.0
pretrain_ori
finetune_ori
pretrain_after
finetune_after
Spearman (missing positions)
0.8
0.7
0.6
0.5
0.4
0.3
0.2
0.1
0.0
pretrain_ori
finetune_ori
pretrain_after
finetune_after
RMSE (missing positions)
400
300
200
100
0
pretrain_ori
finetune_ori
pretrain_after
finetune_after
PCC (full matrix)
0.8
0.6
0.4
0.2
0.0
pretrain_ori
finetune_ori
pretrain_after
finetune_after
Spearman (full matrix)
0.8
0.6
0.4
0.2
0.0
pretrain_ori
finetune_ori
pretrain_after
finetune_after
RMSE (full matrix)
350
300
250
200
150
100
50
0
pretrain_ori
finetune_ori
pretrain_after
finetune_after
d
30% Probe Dropout
Samples
decoder0 0.50 0.41 0.10
decoder1 0.31 0.59 0.10
encoder0 0.52 0.45 0.03
encoder1 0.07 0.50 0.42
middle 0.56 0.39 0.05
LocalDiag StructureDet SparseFill
Value
0.5
0.4
0.3
0.2
0.1
60% Probe Dropout
Samples
decoder0 0.38 0.45 0.17
decoder1 0.35 0.62 0.04
encoder0 0.15 0.61 0.24
encoder1 0.02 0.47 0.51
middle 0.02 0.45 0.53
LocalDiag StructureDet SparseFill
Value
0.6
0.5
0.4
0.3
0.2
0.1
90% Probe Dropout
Samples
decoder0 0.37 0.01 0.62
decoder1 0.26 0.02 0.73
encoder0 0.00 0.25 0.75
encoder1 0.00 0.50 0.50
middle 0.34 0.06 0.60
LocalDiag StructureDet SparseFill
Value
0.7
0.6
0.5
0.4
0.3
0.2
0.1
0.0
c
PCC (Imputed)
PCC (Imputed)
0.95
0.90
0.85
0.80
0.75
0.70
0.65
0.60
0.55
0.50
0.3 0.4 0.5 0.6 0.7 0.8 0.9
Mask Ratio
LocalDiag only
StructDet only
SparseFill only
Shared-only
Full MoE
Insulation PCC
Insulation PCC
1.0
0.9
0.8
0.7
0.6
0.5
0.4
0.3
0.3 0.4 0.5 0.6 0.7 0.8 0.9
Mask Ratio
LocalDiag only
StructDet only
SparseFill only
Shared-only
Full MoE
MSE (Imputed)
MSE (Imputed)
0.07
0.06
0.05
0.04
0.03
0.02
0.3 0.4 0.5 0.6 0.7 0.8 0.9
Mask Ratio
LocalDiag only
StructDet only
SparseFill only
Shared-only
Full MoE
MAE (Imputed)
MAE (Imputed)
0.22
0.20
0.18
0.16
0.14
0.12
0.10
0.08
0.3 0.4 0.5 0.6 0.7 0.8 0.9
Mask Ratio
LocalDiag only
StructDet only
SparseFill only
Shared-only
Full MoE
b
MoE vs w/o MoE Performance Comparison
Score
0.8
0.6
0.4
0.2
0.0
MoE
w/o MoE
PCC 0.856 0.823
Insulation PCC 0.901 0.863
MSE 0.024 0.031
MAE 0.102 0.125
e
MoE vs w/o router Performance Comparison
Score
0.8
0.6
0.4
0.2
0.0
MoE
w/o router
PCC 0.856 0.835
Insulation PCC 0.901 0.878
MSE 0.024 0.029
MAE 0.102 0.118
f
Expert ablations in bulk Hi-C enhancement bulk Hi-C enhancement | 1,407 paired contact-map windows | Six expert settings
Contact PCC Insulation-profile PCC Mean absolute error Mean squared error
Full MoE 0.8911 0.8152 0.0127 0.00099
Equal-weight experts 0.8751 0.8017 0.0142 0.00118
SparseFill only 0.8619 0.7715 0.0149 0.00110
StructDet only 0.8592 0.8014 0.0151 0.00139
LocalDiag only 0.6135 0.8026 0.0249 0.00296
Shared only 0.8339 0.7904 0.0192 0.00142
0.65 0.85
0.78 0.81
0.015 0.025
0.001 0.003
g
Expert ablations in scHi-C enhancement scHi-C enhancement | 1,170 paired contact-map windows | Six expert settings
Contact PCC Insulation-profile PCC Mean absolute error Mean squared error
Full MoE 0.6818 0.7523 0.1676 0.0499
Equal-weight experts 0.6698 0.7427 0.1702 0.0503
SparseFill only 0.6615 0.7449 0.1719 0.0509
StructDet only 0.6621 0.7360 0.1730 0.0525
LocalDiag only 0.6381 0.6860 0.1803 0.0566
Shared only 0.6581 0.7334 0.1742 0.0518
0.64 0.68
0.7 0.75
0.17 0.18
0.05 0.056

**Supplementary Figure S20. Architectural and training ablation studies of the FISHi-C imputation core.** **a,** Impact of pre-training and task-specific fine-tuning: Bar plots evaluating four framework variants across six quantitative benchmarks: PCC (missing positions), Spearman (missing positions), RMSE (missing positions), PCC (full matrix), Spearman (full matrix), and RMSE (full matrix). The comparison demonstrates progressive performance gains from the initial pre-trained state (pretrain_ori) to the fully adapted fine-tuned configuration (finetune_after). **b,** Performance degradation upon MoE ablation: Bar chart comparing the full FISHi-C framework against a variant lacking the Mixture of Experts module (w/o MoE), evaluated via PCC, Insulation PCC, MSE, and MAE. **c,** Evaluation of MoE expert components: Imputation performance metrics—PCC, Insulation PCC, Mean Squared Error (MSE), and Mean Absolute Error (MAE)—across varying mask ratios (0.3 to 0.9), comparing single-expert configurations against the Full MoE framework. **d,** Context-aware dynamic routing dynamics across sparsity regimes: Heatmaps illustrating the adaptive gating weight assignment among the three specialized experts (LocalDiag, StructureDet, and SparseFill) across different network layers (decoder, encoder, middle) under 30%, 60%, and 90% probe dropout rates. **e,** Evaluation of the dynamic router efficiency: Bar chart benchmarking the full model against a configuration with randomized expert assignment (w/o router), validating that context-dependent routing is essential for optimal hierarchical structural recovery. **f, g,** Comparison of the full MoE model with equal-weight expert combination, single-expert and shared-only configurations on bulk Hi-C (f; 1,407 paired windows) and single-cell Hi-C (g; 1,170 paired windows). Performance was assessed using contact PCC, insulation-profile PCC, MAE and MSE. Blue diamonds indicate the full MoE model, and gray circles indicate comparison configurations. Higher correlations and lower errors indicate better reconstruction.

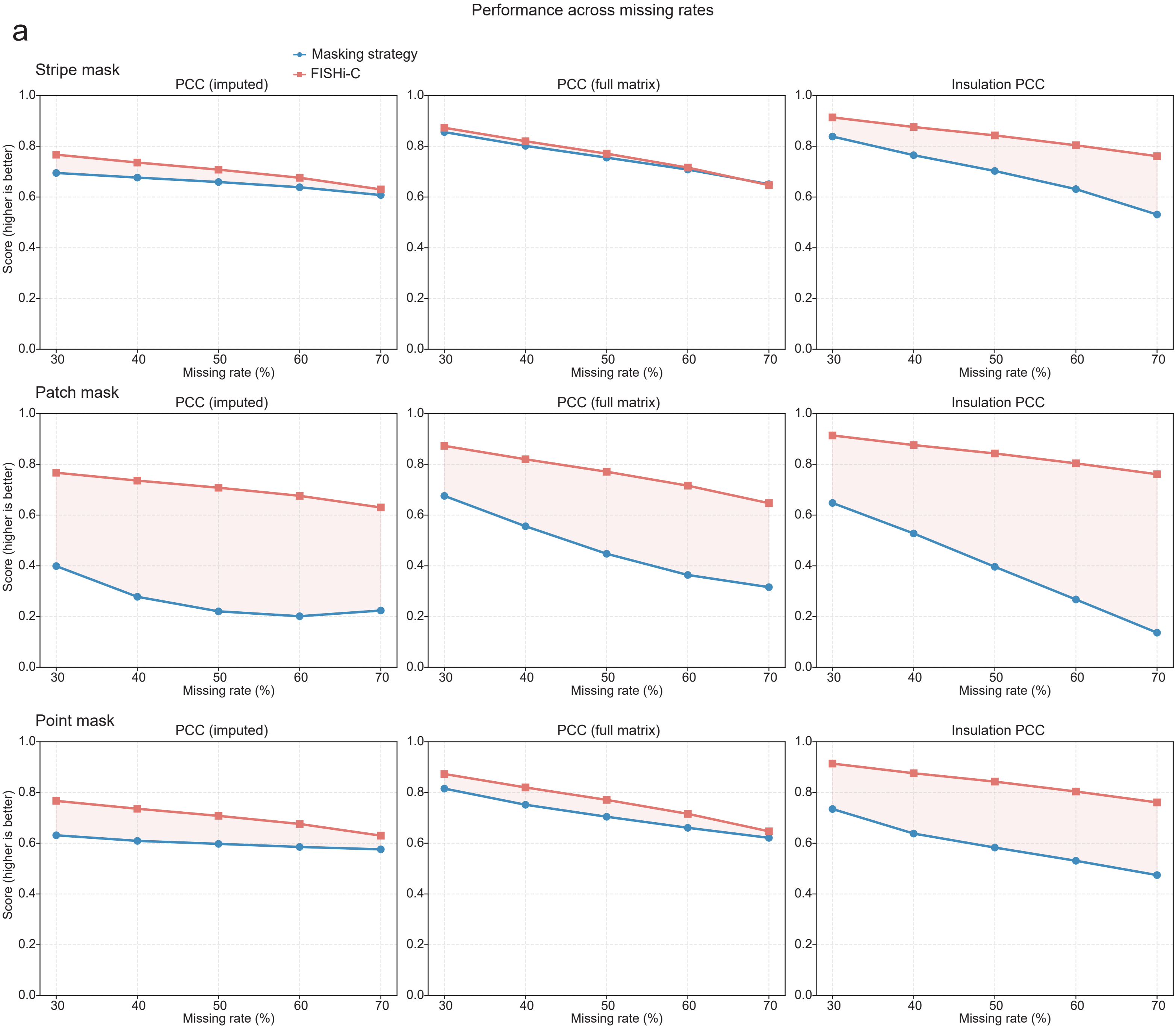

Performance across missing rates
a
Masking strategy
FISHi-C
Stripe mask
PCC (imputed)
Score (higher is better)
1.0 0.8 0.6 0.4 0.2 0.0
30 40 50 60 70
Missing rate (%)
PCC (full matrix)
1.0 0.8 0.6 0.4 0.2 0.0
30 40 50 60 70
Missing rate (%)
Insulation PCC
1.0 0.8 0.6 0.4 0.2 0.0
30 40 50 60 70
Missing rate (%)
Patch mask
PCC (imputed)
Score (higher is better)
1.0 0.8 0.6 0.4 0.2 0.0
30 40 50 60 70
Missing rate (%)
PCC (full matrix)
1.0 0.8 0.6 0.4 0.2 0.0
30 40 50 60 70
Missing rate (%)
Insulation PCC
1.0 0.8 0.6 0.4 0.2 0.0
30 40 50 60 70
Missing rate (%)
Point mask
PCC (imputed)
Score (higher is better)
1.0 0.8 0.6 0.4 0.2 0.0
30 40 50 60 70
Missing rate (%)
PCC (full matrix)
1.0 0.8 0.6 0.4 0.2 0.0
30 40 50 60 70
Missing rate (%)
Insulation PCC
1.0 0.8 0.6 0.4 0.2 0.0
30 40 50 60 70
Missing rate (%)

**Supplementary Figure S21. Impact of single-masking strategies on model performance across missing rates. a,** Evaluation of model performance under single masking regimes (Stripe, Patch, and Point) compared to the full FISHi-C model across missing rates (30%–70%) on the FISH dataset. Performance is measured by PCC (imputed), PCC (full matrix), and Insulation PCC. Single-mask models consistently show degraded performance across all metrics compared to the full model, highlighting the synergistic necessity of multi-scale joint masking.

a

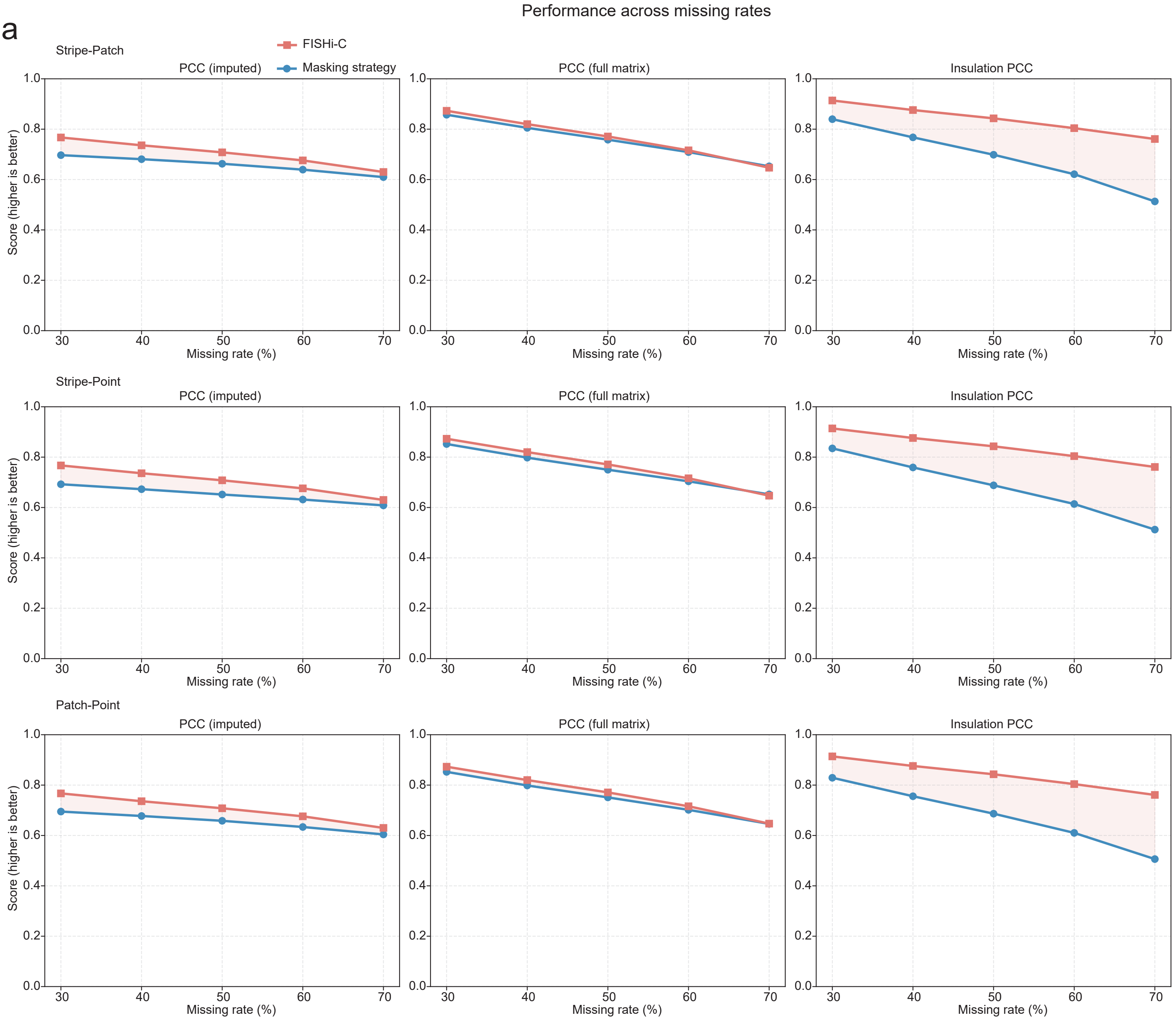

Performance across missing rates
FISHi-C
Masking strategy
Stripe-Patch
PCC (imputed)
PCC (full matrix)
Insulation PCC
Score (higher is better)
1.0
0.8
0.6
0.4
0.2
0.0
30 40 50 60 70
Missing rate (%)
Missing rate (%)
Missing rate (%)
Stripe-Point
PCC (imputed)
PCC (full matrix)
Insulation PCC
Score (higher is better)
1.0
0.8
0.6
0.4
0.2
0.0
30 40 50 60 70
Missing rate (%)
Missing rate (%)
Missing rate (%)
Patch-Point
PCC (imputed)
PCC (full matrix)
Insulation PCC
Score (higher is better)
1.0
0.8
0.6
0.4
0.2
0.0
30 40 50 60 70
Missing rate (%)
Missing rate (%)
Missing rate (%)

**Supplementary Figure S22. Performance evaluation of pairwise mask combinations across varying missing rates on the FISH dataset. a,** Comparison of model performance using pairwise mask strategies (Stripe-Patch, Stripe-Point, and Patch-Point) against the full FISHi-C model across missing rates (30%–70%) on the FISH dataset. Performance is evaluated across PCC (imputed), PCC (full matrix), and Insulation PCC. Dual-mask pretraining consistently falls short of the complete three-mask framework across all tested missing rates.

a

scHi-C

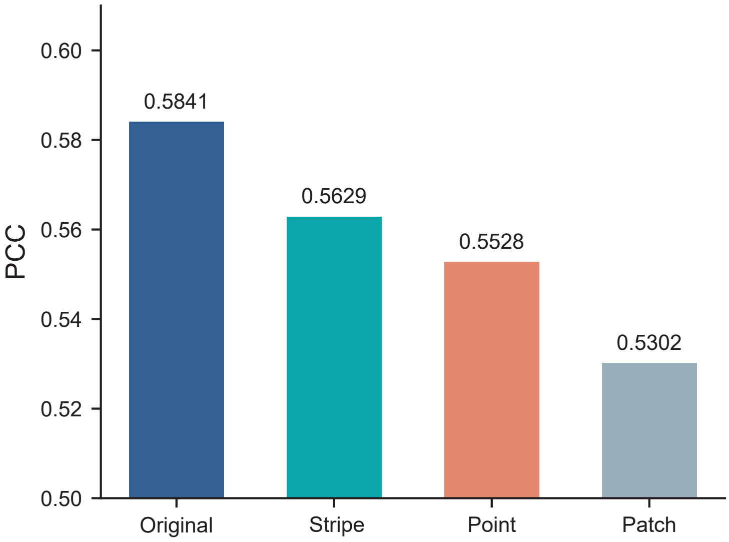


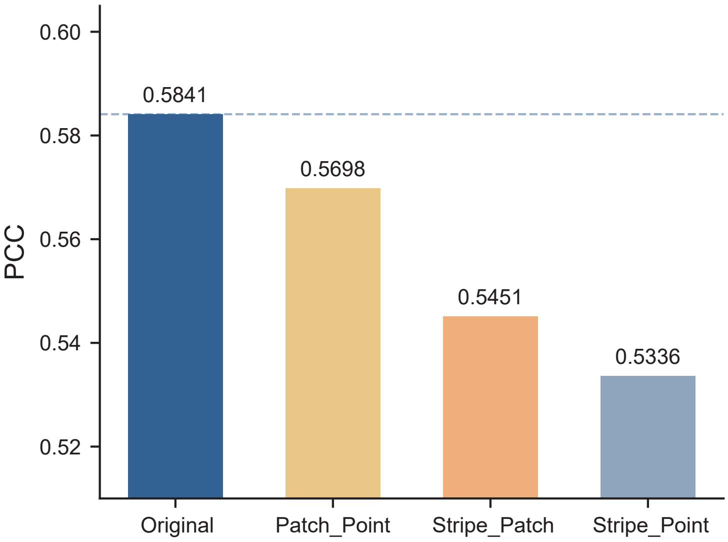


b

Bulk Hi-C

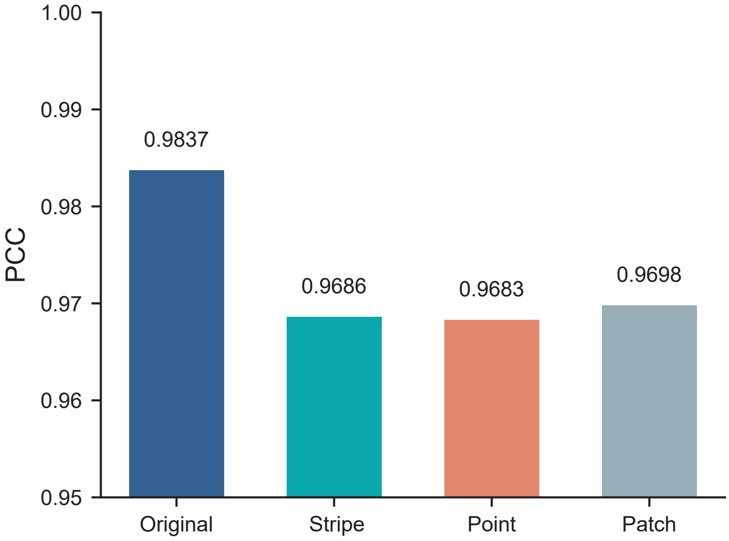


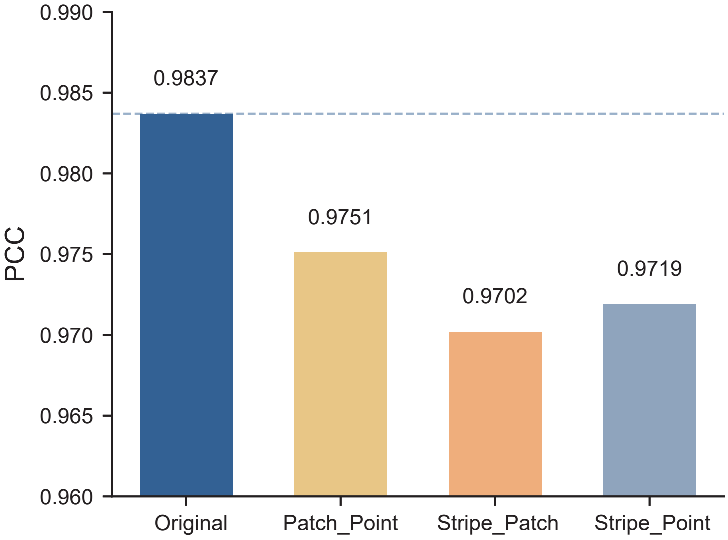

**Supplementary Figure S23. Multi-scale joint masking outperforms single and pairwise masking strategies on scHi-C and bulk Hi-C datasets.** PCC performance of the full multi-scale masking model (Original) compared against single-mask (*left*) and pairwise dual-mask (*right*) variants on **(a)** scHi-C and **(b)** bulk Hi-C datasets. Dashed lines indicate the benchmark score of the original framework. Both single- and dual-mask strategies lead to consistent performance degradation relative to the original three-mask configuration, confirming the synergistic advantage of joint multi-scale masking.

### Prediction accuracy across downstream tasks

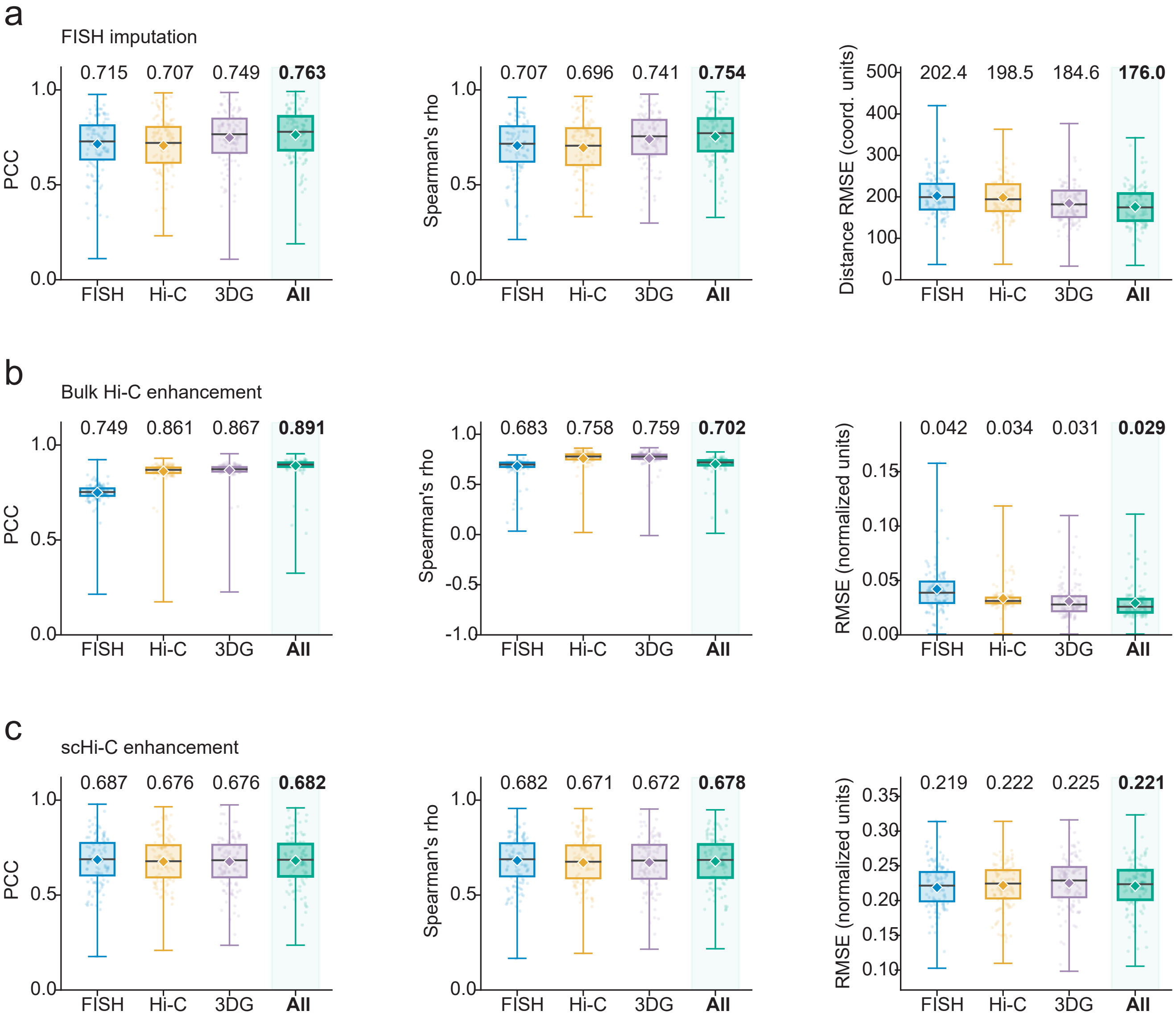

**Supplementary Figure S24. Effects of pretraining data modality on downstream prediction accuracy. a-c,** Comparison of FISH-only, Hi-C-only, 3DG-only and joint (All) pretraining for FISH imputation (a), bulk Hi-C enhancement (b) and scHi-C enhancement (c). Columns show Pearson correlation coefficient (PCC), Spearman correlation and root mean squared error (RMSE). FISH RMSE is reported in coordinate units and Hi-C RMSE in normalized contact units. Higher correlations and lower RMSE indicate better reconstruction. Boxes show the median and interquartile range, whiskers span the full range, points display sampled windows, and diamonds and numerical labels indicate means. Blue, orange, purple and teal denote FISH, Hi-C, 3DG and All, respectively.

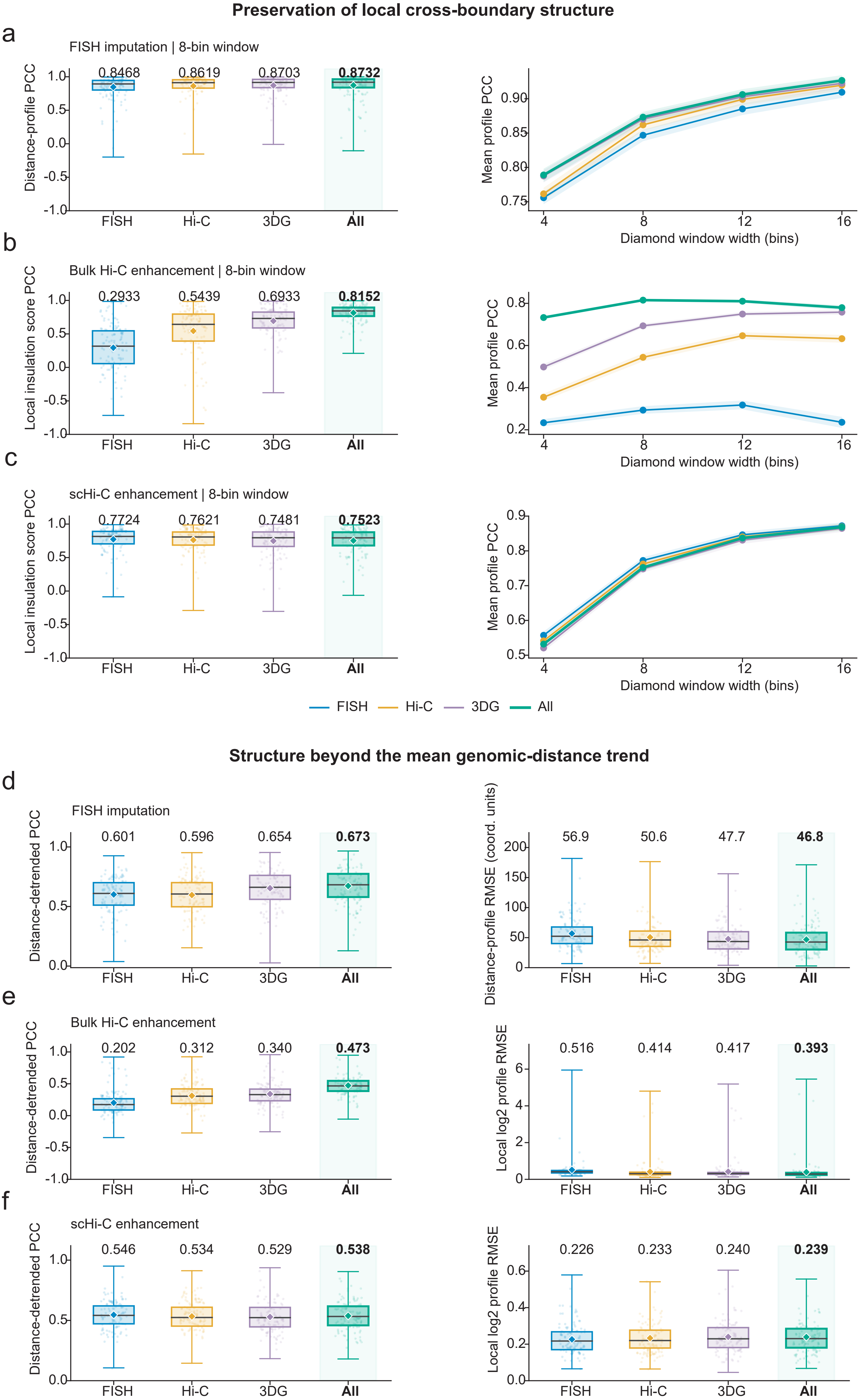

Preservation of local cross-boundary structure
a
FISH imputation | 8-bin window
Distance-profile PCC
1.0
0.5
0.0
-0.5
-1.0
0.8468
0.8619
0.8703
0.8732
FISH
Hi-C
3DG
All
Mean profile PCC
0.90
0.85
0.80
0.75
4
8
12
16
Diamond window width (bins)
b
Bulk Hi-C enhancement | 8-bin window
Local insulation score PCC
1.0
0.5
0.0
-0.5
-1.0
0.2933
0.5439
0.6933
0.8152
FISH
Hi-C
3DG
All
Mean profile PCC
0.8
0.6
0.4
0.2
4
8
12
16
Diamond window width (bins)
c
scHi-C enhancement | 8-bin window
Local insulation score PCC
1.0
0.5
0.0
-0.5
-1.0
0.7724
0.7621
0.7481
0.7523
FISH
Hi-C
3DG
All
Mean profile PCC
0.9
0.8
0.7
0.6
0.5
4
8
12
16
Diamond window width (bins)
FISH
Hi-C
3DG
All
Structure beyond the mean genomic-distance trend
d
FISH imputation
Distance-detrended PCC
1.0
0.5
0.0
0.601
0.596
0.654
0.673
FISH
Hi-C
3DG
All
Distance-profile RMSE (coord. units)
200
150
100
50
0
56.9
50.6
47.7
46.8
FISH
Hi-C
3DG
All
e
Bulk Hi-C enhancement
Distance-detrended PCC
1.0
0.5
0.0
-0.5
-1.0
0.202
0.312
0.340
0.473
FISH
Hi-C
3DG
All
Local log2 profile RMSE
6
4
2
0
0.516
0.414
0.417
0.393
FISH
Hi-C
3DG
All
f
scHi-C enhancement
Distance-detrended PCC
1.0
0.5
0.0
0.546
0.534
0.529
0.538
FISH
Hi-C
3DG
All
Local log2 profile RMSE
0.6
0.4
0.2
0.0
0.226
0.233
0.240
0.239
FISH
Hi-C
3DG
All

**Supplementary Figure S25. Effects of pretraining data modality on local structure and reconstruction beyond the genomic-distance trend. a-c,** Local profile agreement for FISH imputation (a), bulk Hi-C enhancement (b) and scHi-C enhancement (c). Left, profile PCC at an 8-bin diamond window; right, mean profile PCC across window widths of 4, 8, 12 and 16 bins. FISH profiles describe spatial distances and Hi-C profiles describe local contact insulation. Shaded bands indicate 95% window-bootstrap confidence intervals. **d-f,** Distance-detrended PCC (left) and local profile RMSE (right) for the same three tasks, respectively. Higher PCC and lower RMSE indicate better agreement with the reference. Boxes show the median and interquartile range, whiskers span the full range, points display sampled windows, and diamonds and numerical labels indicate means.

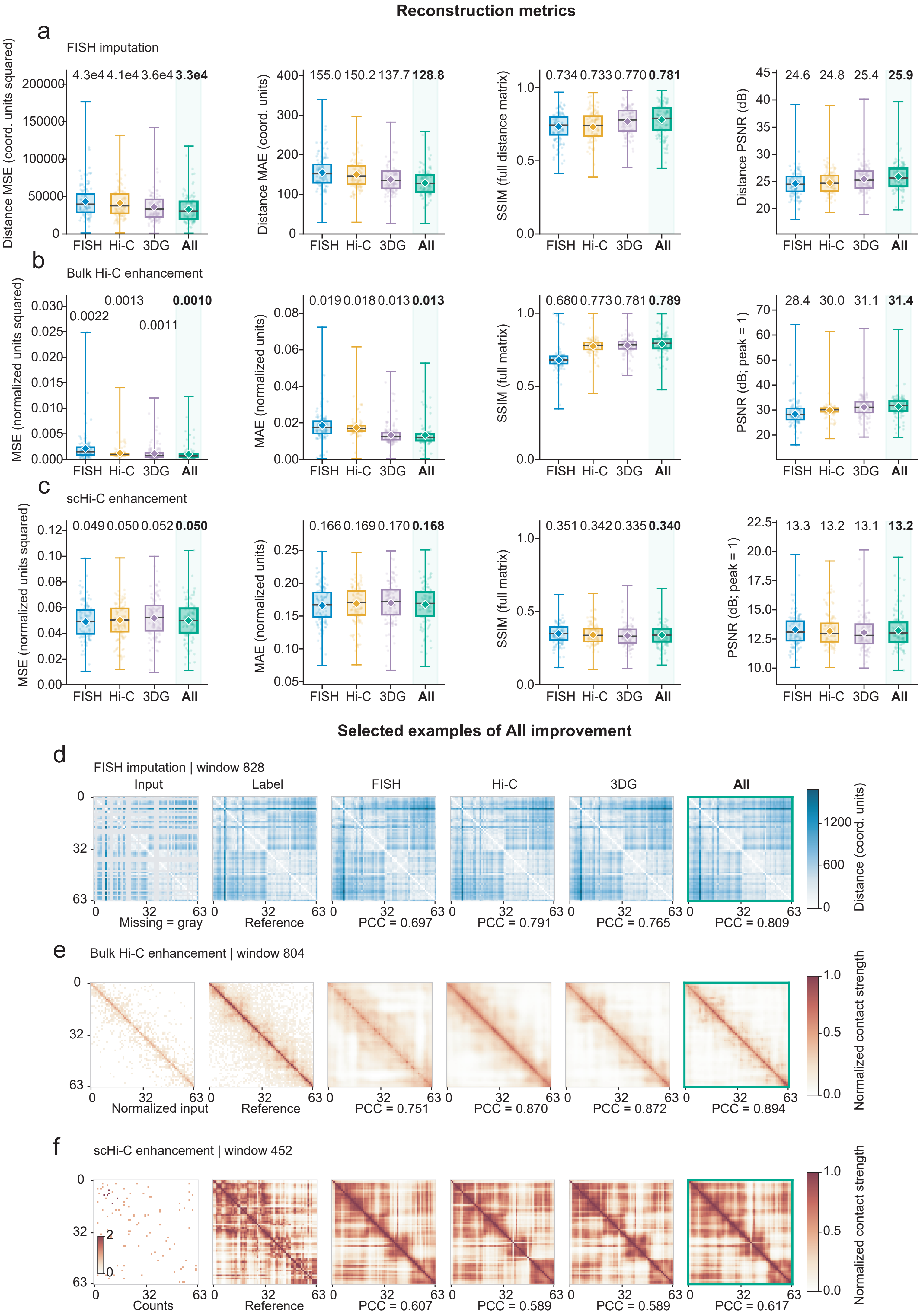

Reconstruction metrics
a
FISH imputation
Distance MSE (coord. units squared)
200000
150000
100000
50000
0
4.3e4 4.1e4 3.6e4 **3.3e4**
FISH Hi-C 3DG **All**
Distance MAE (coord. units)
400
300
200
100
0
155.0 150.2 137.7 **128.8**
FISH Hi-C 3DG **All**
SSIM (full distance matrix)
1.0
0.5
0.0
0.734 0.733 0.770 **0.781**
FISH Hi-C 3DG **All**
Distance PSNR (dB)
45
40
35
30
25
20
24.6 24.8 25.4 **25.9**
FISH Hi-C 3DG **All**
b
Bulk Hi-C enhancement
MSE (normalized units squared)
0.030
0.025
0.020
0.015
0.010
0.005
0.000
0.0022 0.0013 0.0011 **0.0010**
FISH Hi-C 3DG **All**
MAE (normalized units)
0.08
0.06
0.04
0.02
0.00
0.019 0.018 0.013 **0.013**
FISH Hi-C 3DG **All**
SSIM (full matrix)
1.0
0.5
0.0
0.680 0.773 0.781 **0.789**
FISH Hi-C 3DG **All**
PSNR (dB; peak = 1)
70
60
50
40
30
20
28.4 30.0 31.1 **31.4**
FISH Hi-C 3DG **All**
c
scHi-C enhancement
MSE (normalized units squared)
0.12
0.10
0.08
0.06
0.04
0.02
0.00
0.049 0.050 0.052 **0.050**
FISH Hi-C 3DG **All**
MAE (normalized units)
0.25
0.20
0.15
0.10
0.05
0.166 0.169 0.170 **0.168**
FISH Hi-C 3DG **All**
SSIM (full matrix)
1.0
0.5
0.0
0.351 0.342 0.335 **0.340**
FISH Hi-C 3DG **All**
PSNR (dB; peak = 1)
22.5
20.0
17.5
15.0
12.5
10.0
13.3 13.2 13.1 **13.2**
FISH Hi-C 3DG **All**
Selected examples of All improvement
d
FISH imputation | window 828
Input
Label
FISH
Hi-C
3DG
**All**
0 32 63
0 32 63
Missing = gray
0 32 63
Reference
0 32 63
PCC = 0.697
0 32 63
PCC = 0.791
0 32 63
PCC = 0.765
0 32 63
PCC = 0.809
Distance (coord. units)
1200
600
0
e
Bulk Hi-C enhancement | window 804
0 32 63
0 32 63
Normalized input
0 32 63
Reference
0 32 63
PCC = 0.751
0 32 63
PCC = 0.870
0 32 63
PCC = 0.872
0 32 63
PCC = 0.894
Normalized contact strength
1.0
0.5
0.0
f
scHi-C enhancement | window 452
0 32 63
2
0
0 32 63
Counts
0 32 63
Reference
0 32 63
PCC = 0.607
0 32 63
PCC = 0.589
0 32 63
PCC = 0.589
0 32 63
PCC = 0.617
Normalized contact strength
1.0
0.5
0.0

**Supplementary Figure S26. Reconstruction metrics and selected examples across pretraining data modalities. a-c,** Mean squared error (MSE), mean absolute error (MAE), structural similarity index (SSIM) and peak signal-to-noise ratio (PSNR) for FISH imputation (a), bulk Hi-C enhancement (b) and scHi-C enhancement (c). Lower MSE and MAE and higher SSIM and PSNR indicate better reconstruction. Boxes show the median and interquartile range, whiskers span the full range, points display sampled windows, and diamonds and numerical labels indicate means. **d-f,** Selected FISH, bulk Hi-C and scHi-C examples. Columns show the input, reference (Label) and predictions from FISH-only, Hi-C-only, 3DG-only and joint (All) pretraining. Gray entries mark missing FISH distances; color bars show spatial distance or contact strength. PCC values quantify agreement with the reference, and teal outlines identify All. These examples illustrate local improvements.

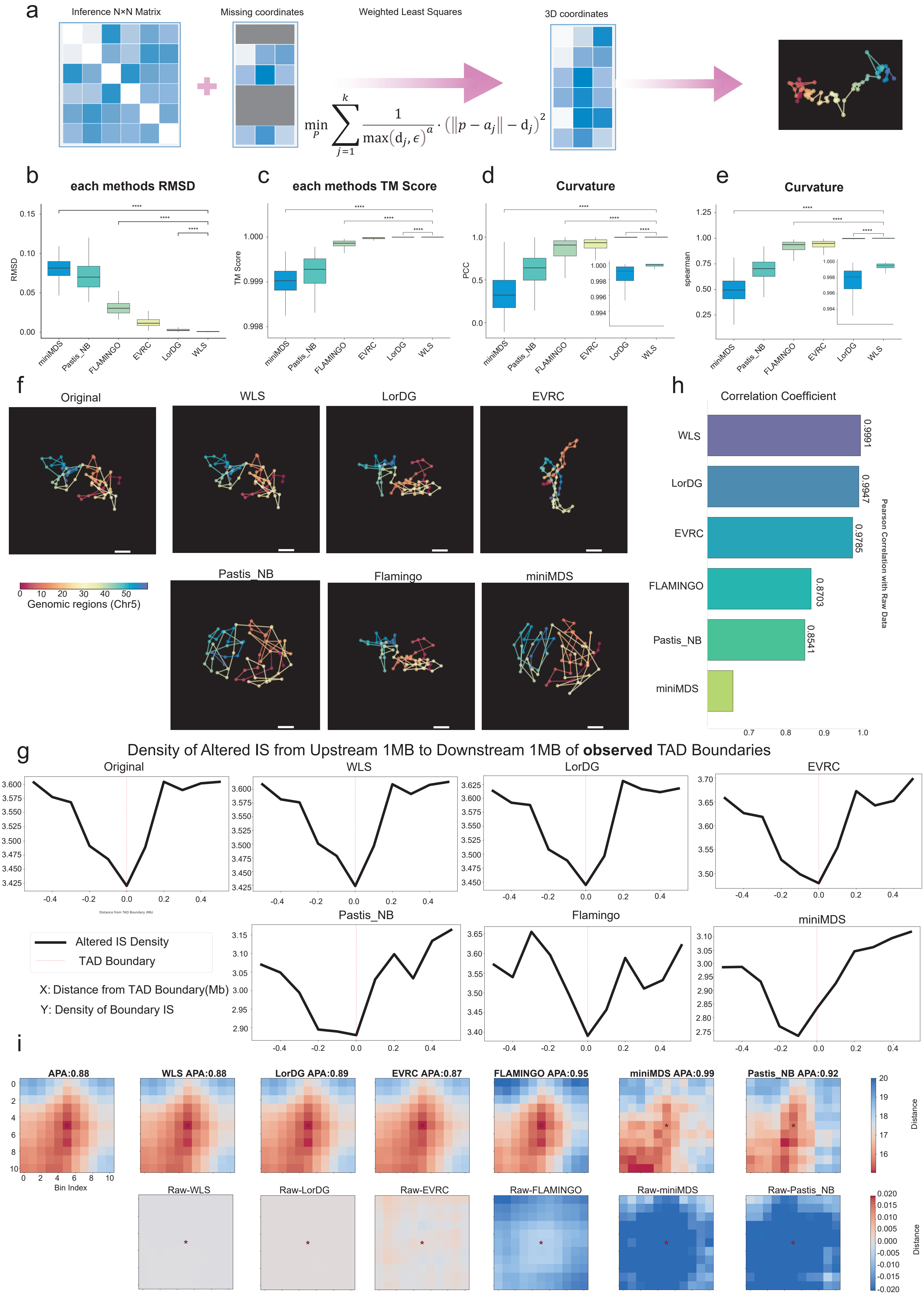

a
Inference N×N Matrix
Missing coordinates
Weighted Least Squares
3D coordinates
$\min_{P} \sum_{j=1}^{k} \frac{1}{\max(d_j, \epsilon)^a} \cdot (\|p - a_j\| - d_j)^2$
b
each methods RMSD
RMSD
0.15
0.10
0.05
0.00
****
****
****
miniMDS
Pastis_NB
FLAMINGO
EVRC
LorDG
WLS
c
each methods TM Score
TM Score
1.000
0.999
0.998
****
****
****
miniMDS
Pastis_NB
FLAMINGO
EVRC
LorDG
WLS
d
Curvature
PCC
1.0
0.5
0.0
****
****
****
1.000
0.998
0.996
0.994
miniMDS
Pastis_NB
FLAMINGO
EVRC
LorDG
WLS
e
Curvature
spearman
1.25
1.00
0.75
0.50
0.25
****
****
****
1.000
0.998
0.996
0.994
miniMDS
Pastis_NB
FLAMINGO
EVRC
LorDG
WLS
f
Original
WLS
LorDG
EVRC
Pastis_NB
Flamingo
miniMDS
0 10 20 30 40 50
Genomic regions (Chr5)
h
Correlation Coefficient
WLS 0.9991
LorDG 0.9947
EVRC 0.9785
FLAMINGO 0.8703
Pastis_NB 0.8541
miniMDS
0.7 0.8 0.9 1.0
Pearson Correlation with Raw Data
g
Density of Altered IS from Upstream 1MB to Downstream 1MB of **observed** TAD Boundaries
Original
3.600 3.575 3.550 3.525 3.500 3.475 3.450 3.425
-0.4 -0.2 0.0 0.2 0.4
Distance from TAD Boundary (Mb)
WLS
3.600 3.575 3.550 3.525 3.500 3.475 3.450 3.425
-0.4 -0.2 0.0 0.2 0.4
LorDG
3.625 3.600 3.575 3.550 3.525 3.500 3.475 3.450
-0.4 -0.2 0.0 0.2 0.4
EVRC
3.70 3.65 3.60 3.55 3.50
-0.4 -0.2 0.0 0.2 0.4
Altered IS Density
TAD Boundary
X: Distance from TAD Boundary(Mb)
Y: Density of Boundary IS
Pastis_NB
3.15 3.10 3.05 3.00 2.95 2.90
-0.4 -0.2 0.0 0.2 0.4
Flamingo
3.65 3.60 3.55 3.50 3.45 3.40
-0.4 -0.2 0.0 0.2 0.4
miniMDS
3.10 3.05 3.00 2.95 2.90 2.85 2.80 2.75
-0.4 -0.2 0.0 0.2 0.4
i
APA:0.88
0 2 4 6 8 10
0 2 4 6 8 10
Bin Index
WLS APA:0.88
LorDG APA:0.89
EVRC APA:0.87
FLAMINGO APA:0.95
miniMDS APA:0.99
Pastis_NB APA:0.92
20 19 18 17 16
Distance
Raw-WLS
Raw-LorDG
Raw-EVRC
Raw-FLAMINGO
Raw-miniMDS
Raw-Pastis_NB
0.020 0.015 0.010 0.005 0.000 -0.005 -0.010 -0.015 -0.020
Distance

**Supplementary Figure S27. Benchmarking coordinate reconstruction algorithms on geometric fidelity and chromatin feature preservation.** **a,** Schematic diagram of Weighted Least Squares (WLS). **b-e,** Benchmark of reconstruction algorithms: Comparison of RMSD, TM score and Curvature consistency (Pearson, Spearman) across six 3D reconstruction algorithms, highlighting the superior geometric fidelity of WLS ($****\ p<0.0001$). **f,** Single-cell 3D trajectory visualizations: Representative 3D chromatin folding trajectories reconstructed from a distance matrix of Chromosome 5, comparing the Ground Truth (Original) against coordinates inferred by WLS, LorDG, EVR, Flamingo, Pastis_NB and miniMDS. Scale bars are indicated in white. **g,** Aggregated insulation score density around TAD boundaries: Metagene alignment profiles showing the density of altered insulation scores within a ±1 Mb window centered around identified TAD boundaries, compared across the Observed control, WLS, LorDG, EVR, Pastis_NB, FLAMINGO, and miniMDS. **h,** Ensemble-level correlation with raw data: Bar chart quantifying the global Pearson correlation coefficients of reconstructed coordinate datasets against the original reference matrix across the evaluated algorithms. **i,** Aggregate Peak Analysis (APA) of chromatin loop enrichment: Heatmaps profiling chromatin loop interaction strengths (top row) alongside corresponding differential enrichment maps (bottom row, Raw minus Method) across the baseline models, assessing the preservation of fine-scale looping topology.

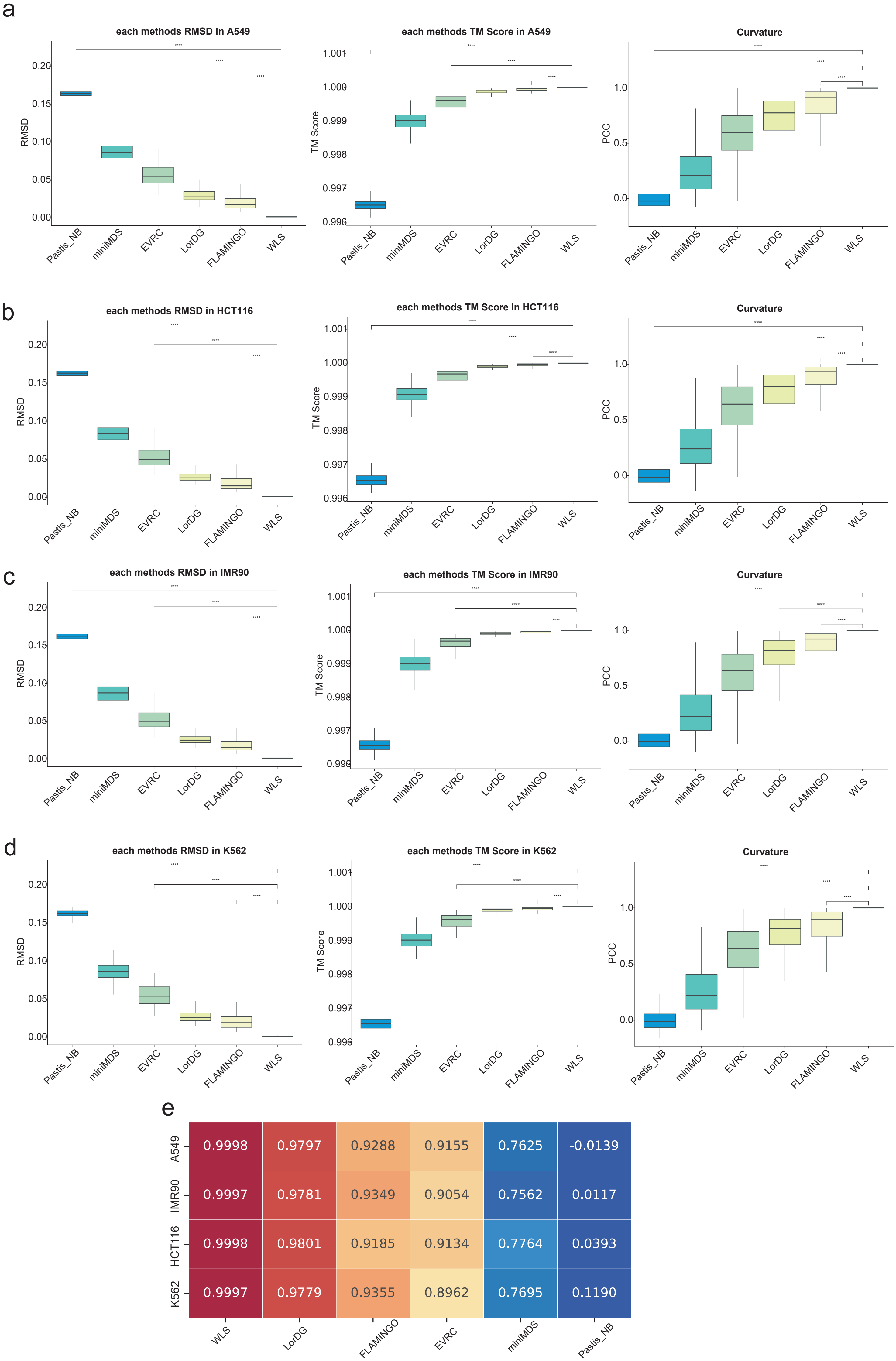


a
each methods RMSD in A549
****
****
****
RMSD
0.20
0.15
0.10
0.05
0.00
Pastis_NB
miniMDS
EVRC
LorDG
FLAMINGO
WLS
each methods TM Score in A549
****
****
****
TM Score
1.001
1.000
0.999
0.998
0.997
0.996
Pastis_NB
miniMDS
EVRC
LorDG
FLAMINGO
WLS
Curvature
****
****
****
PCC
1.0
0.5
0.0
Pastis_NB
miniMDS
EVRC
LorDG
FLAMINGO
WLS
b
each methods RMSD in HCT116
****
****
****
RMSD
0.20
0.15
0.10
0.05
0.00
Pastis_NB
miniMDS
EVRC
LorDG
FLAMINGO
WLS
each methods TM Score in HCT116
****
****
****
TM Score
1.001
1.000
0.999
0.998
0.997
0.996
Pastis_NB
miniMDS
EVRC
LorDG
FLAMINGO
WLS
Curvature
****
****
****
PCC
1.0
0.5
0.0
Pastis_NB
miniMDS
EVRC
LorDG
FLAMINGO
WLS
c
each methods RMSD in IMR90
****
****
****
RMSD
0.20
0.15
0.10
0.05
0.00
Pastis_NB
miniMDS
EVRC
LorDG
FLAMINGO
WLS
each methods TM Score in IMR90
****
****
****
TM Score
1.001
1.000
0.999
0.998
0.997
0.996
Pastis_NB
miniMDS
EVRC
LorDG
FLAMINGO
WLS
Curvature
****
****
****
PCC
1.0
0.5
0.0
Pastis_NB
miniMDS
EVRC
LorDG
FLAMINGO
WLS
d
each methods RMSD in K562
****
****
****
RMSD
0.20
0.15
0.10
0.05
0.00
Pastis_NB
miniMDS
EVRC
LorDG
FLAMINGO
WLS
each methods TM Score in K562
****
****
****
TM Score
1.001
1.000
0.999
0.998
0.997
0.996
Pastis_NB
miniMDS
EVRC
LorDG
FLAMINGO
WLS
Curvature
****
****
****
PCC
1.0
0.5
0.0
Pastis_NB
miniMDS
EVRC
LorDG
FLAMINGO
WLS
e
A549 0.9998 0.9797 0.9288 0.9155 0.7625 -0.0139
IMR90 0.9997 0.9781 0.9349 0.9054 0.7562 0.0117
HCT116 0.9998 0.9801 0.9185 0.9134 0.7764 0.0393
K562 0.9997 0.9779 0.9355 0.8962 0.7695 0.1190
WLS
LorDG
FLAMINGO
EVRC
miniMDS
Pastis_NB

**Supplementary Figure S28. Cross-cell-line evaluation of 3D coordinate reconstruction algorithms on geometric and curvature fidelity. a,** Performance benchmarking on A549 cells: Box plots evaluating six 3D reconstruction algorithms (Pastis_NB, miniMDS, EVRC, LorDG, FLAMINGO, and WLS) across three complementary geometric criteria: Root Mean Square Deviation (RMSD, left), global structural similarity (TM-Score, middle), and local curvature consistency (PCC, right) ($***p < 0.001$). **b,** Performance benchmarking on HCT116 cells: Multi-metric box plot profiles quantifying spatial coordinate positioning errors, topology matching scores, and local geometric curve alignments within the HCT116 cell lineage ($***p < 0.001$). **c,** Performance benchmarking on IMR90 cells: Robustness evaluation of the six spatial optimization paradigms using independent multiplexed DNA FISH or 3DG configurations across the IMR90 cell line ($***p < 0.001$). **d,** Performance benchmarking on K562 cells: Distribution profiles of RMSD, TM-score, and curvature consistency metrics across the evaluated frameworks, validating the robust generalizability and superior structural fidelity of WLS in K562 cells ($***p < 0.001$). **e,** Volume correlation across cell lines: Heatmap of correlation coefficients validating the geometric accuracy of the six embedding algorithms across diverse cell lines.

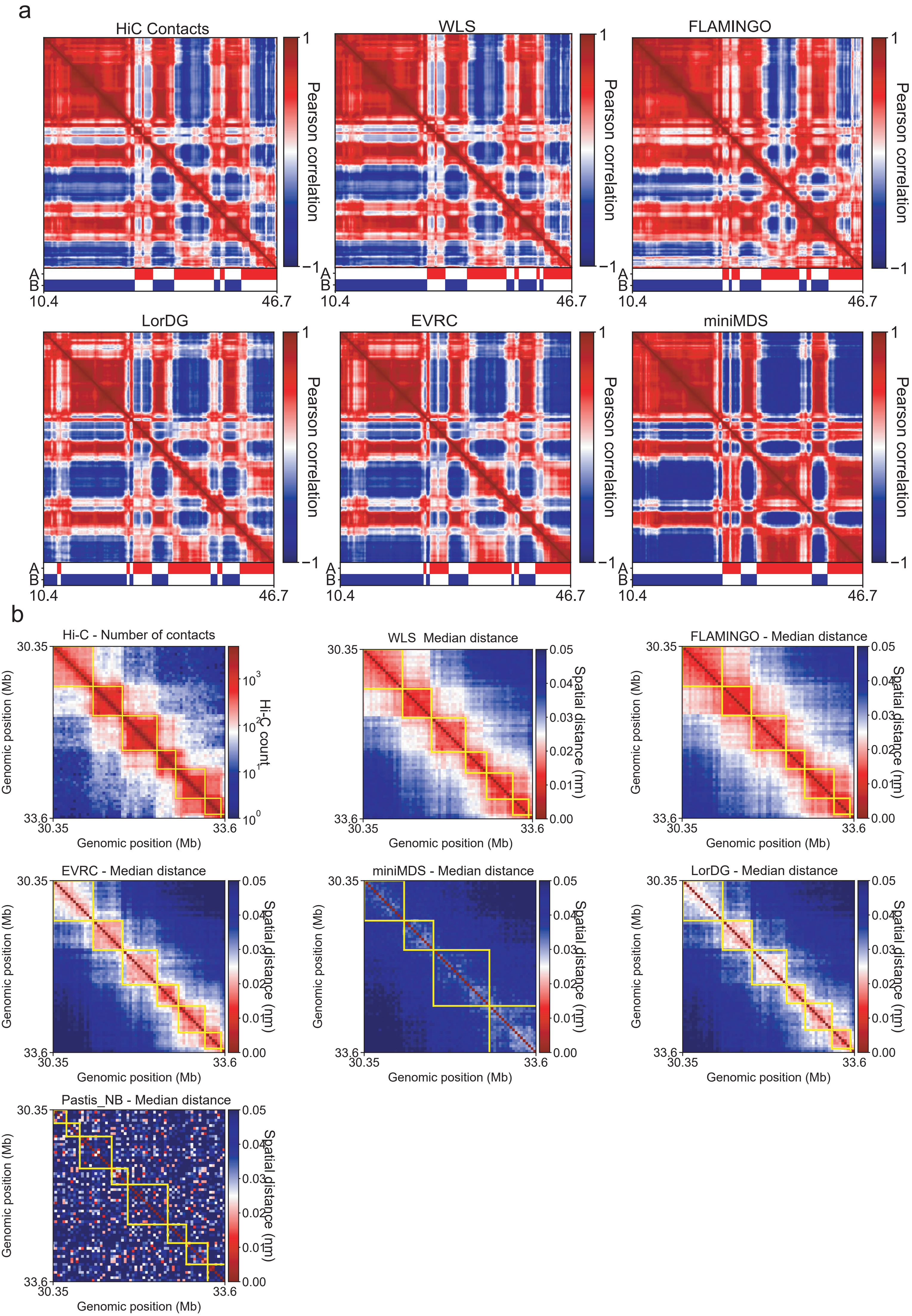

a
HiC Contacts
1
Pearson correlation
−1
A
B
10.4
46.7
WLS
1
Pearson correlation
−1
A
B
10.4
46.7
FLAMINGO
1
Pearson correlation
−1
A
B
10.4
46.7
LorDG
1
Pearson correlation
−1
A
B
10.4
46.7
EVRC
1
Pearson correlation
−1
A
B
10.4
46.7
miniMDS
1
Pearson correlation
−1
A
B
10.4
46.7
b
Hi-C - Number of contacts
30.35
33.6
30.35
33.6
Genomic position (Mb)
Genomic position (Mb)
$10^3$
$10^2$
$10^1$
$10^0$
Hi-C count
WLS Median distance
30.35
33.6
30.35
33.6
Genomic position (Mb)
0.05
0.04
0.03
0.02
0.01
0.00
Spatial distance (nm)
FLAMINGO - Median distance
30.35
33.6
30.35
33.6
Genomic position (Mb)
Genomic position (Mb)
0.05
0.04
0.03
0.02
0.01
0.00
Spatial distance (nm)
EVRC - Median distance
30.35
33.6
30.35
33.6
Genomic position (Mb)
Genomic position (Mb)
0.05
0.04
0.03
0.02
0.01
0.00
Spatial distance (nm)
miniMDS - Median distance
30.35
33.6
30.35
33.6
Genomic position (Mb)
Genomic position (Mb)
0.05
0.04
0.03
0.02
0.01
0.00
Spatial distance (nm)
LorDG - Median distance
30.35
33.6
30.35
33.6
Genomic position (Mb)
Genomic position (Mb)
0.05
0.04
0.03
0.02
0.01
0.00
Spatial distance (nm)
Pastis_NB - Median distance
30.35
33.6
30.35
33.6
Genomic position (Mb)
Genomic position (Mb)
0.05
0.04
0.03
0.02
0.01
0.00
Spatial distance (nm)

**Supplementary Figure S29. Visual validation of macro-scale A/B compartments and fine-scale TAD structures across reconstruction algorithms. a,** Macro-scale A/B compartment profile alignment: Localized Pearson correlation matrices within a chromosome window (Chr21:10.4–46.7 Mb) showing the pattern reproduction across six configurations: Hi-C Contacts reference, WLS, FLAMINGO, LorDG, EVRC, and miniMDS. Reconstructed correlation patterns are aligned at the bottom of each panel with corresponding genomic A/B compartment assignment tracks. **b,** Fine-scale TAD boundary preservation: Comparison of the reference matrix (Hi-C - Number of contacts) and back-calculated median spatial distance maps generated by WLS, FLAMINGO, LorDG, EVRC, miniMDS, and Pastis_NB within a Chr21:30.35–33.6 Mb window. Yellow squares outline the aligned topological boundaries, highlighting the varying capacities of different embedding strategies to maintain domain insulation under downstream coordinate inference.

a

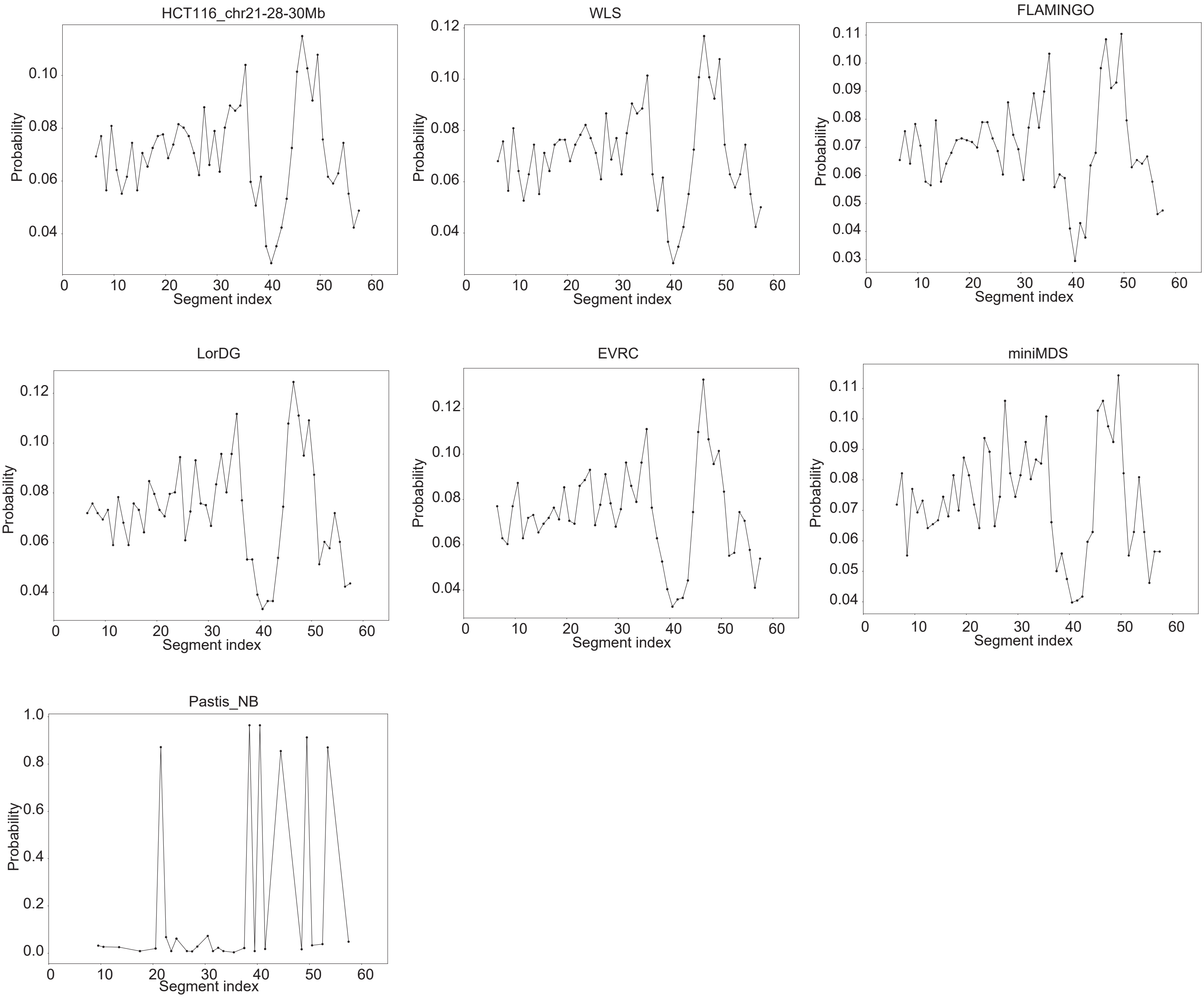

HCT116_chr21-28-30Mb
Probability
0.10
0.08
0.06
0.04
0 10 20 30 40 50 60
Segment index

WLS
Probability
0.12
0.10
0.08
0.06
0.04
0 10 20 30 40 50 60
Segment index

FLAMINGO
Probability
0.11
0.10
0.09
0.08
0.07
0.06
0.05
0.04
0.03
0 10 20 30 40 50 60
Segment index

LorDG
Probability
0.12
0.10
0.08
0.06
0.04
0 10 20 30 40 50 60
Segment index

EVRC
Probability
0.12
0.10
0.08
0.06
0.04
0 10 20 30 40 50 60
Segment index

miniMDS
Probability
0.11
0.10
0.09
0.08
0.07
0.06
0.05
0.04
0 10 20 30 40 50 60
Segment index

Pastis_NB
Probability
1.0
0.8
0.6
0.4
0.2
0.0
0 10 20 30 40 50 60
Segment index


b

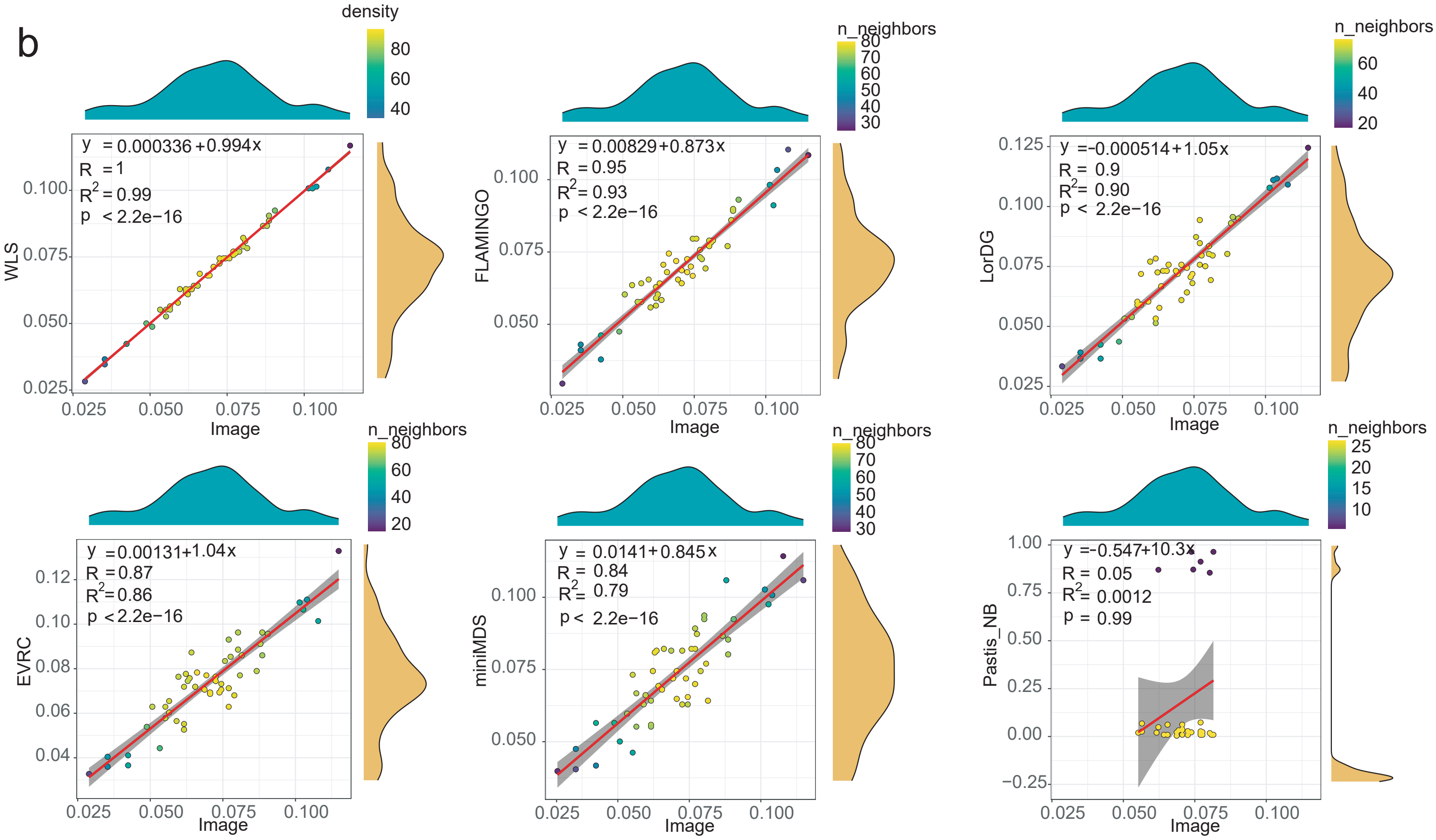

density
80
60
40
$y = 0.000336 + 0.994x$
$R = 1$
$R^2 = 0.99$
$p < 2.2e-16$
WLS
0.100
0.075
0.050
0.025
0.025 0.050 0.075 0.100
Image

n_neighbors
80
70
60
50
40
30
$y = 0.00829 + 0.873x$
$R = 0.95$
$R^2 = 0.93$
$p < 2.2e-16$
FLAMINGO
0.100
0.075
0.050
0.025 0.050 0.075 0.100
Image

n_neighbors
60
40
20
$y = -0.000514 + 1.05x$
$R = 0.9$
$R^2 = 0.90$
$p < 2.2e-16$
LorDG
0.125
0.100
0.075
0.050
0.025
0.025 0.050 0.075 0.100
Image

n_neighbors
80
60
40
20
$y = 0.00131 + 1.04x$
$R = 0.87$
$R^2 = 0.86$
$p < 2.2e-16$
EVRC
0.12
0.10
0.08
0.06
0.04
0.025 0.050 0.075 0.100
Image

n_neighbors
80
70
60
50
40
30
$y = 0.0141 + 0.845x$
$R = 0.84$
$R^2 = 0.79$
$p < 2.2e-16$
miniMDS
0.100
0.075
0.050
0.025 0.050 0.075 0.100
Image

n_neighbors
25
20
15
10
$y = -0.547 + 10.3x$
$R = 0.05$
$R^2 = 0.0012$
$p = 0.99$
Pastis_NB
1.00
0.75
0.50
0.25
0.00
−0.25
0.025 0.050 0.075 0.100
Image

**Supplementary Figure S30. Quantitative calibration and alignment of insulation-derived boundary strength profiles (HCT116).** **a,** Line profiles of boundary probability across segments: Comparison of continuous boundary probability curves across genomic segments (Segment Index 0 to 60) in the HCT116 cell line (chr21: 28–30 Mb). The baseline configurations track the structural mapping output from the reference, WLS, FLAMINGO, LorDG, EVRC, miniMDS, and Pastis_NB. **b,** Regression and correlation analysis against imaging configurations: Density scatter plots with marginal distributions benchmarking back-calculated boundary strengths against imaging references (Image). Each sub-panel details the linear regression formula, Pearson, R-square, and p-value (p) for WLS, FLAMINGO, LorDG, EVRC, miniMDS, and Pastis_NB. The scatter color mapping represents the localized neighborhood data density (n_neighbors).

**a**

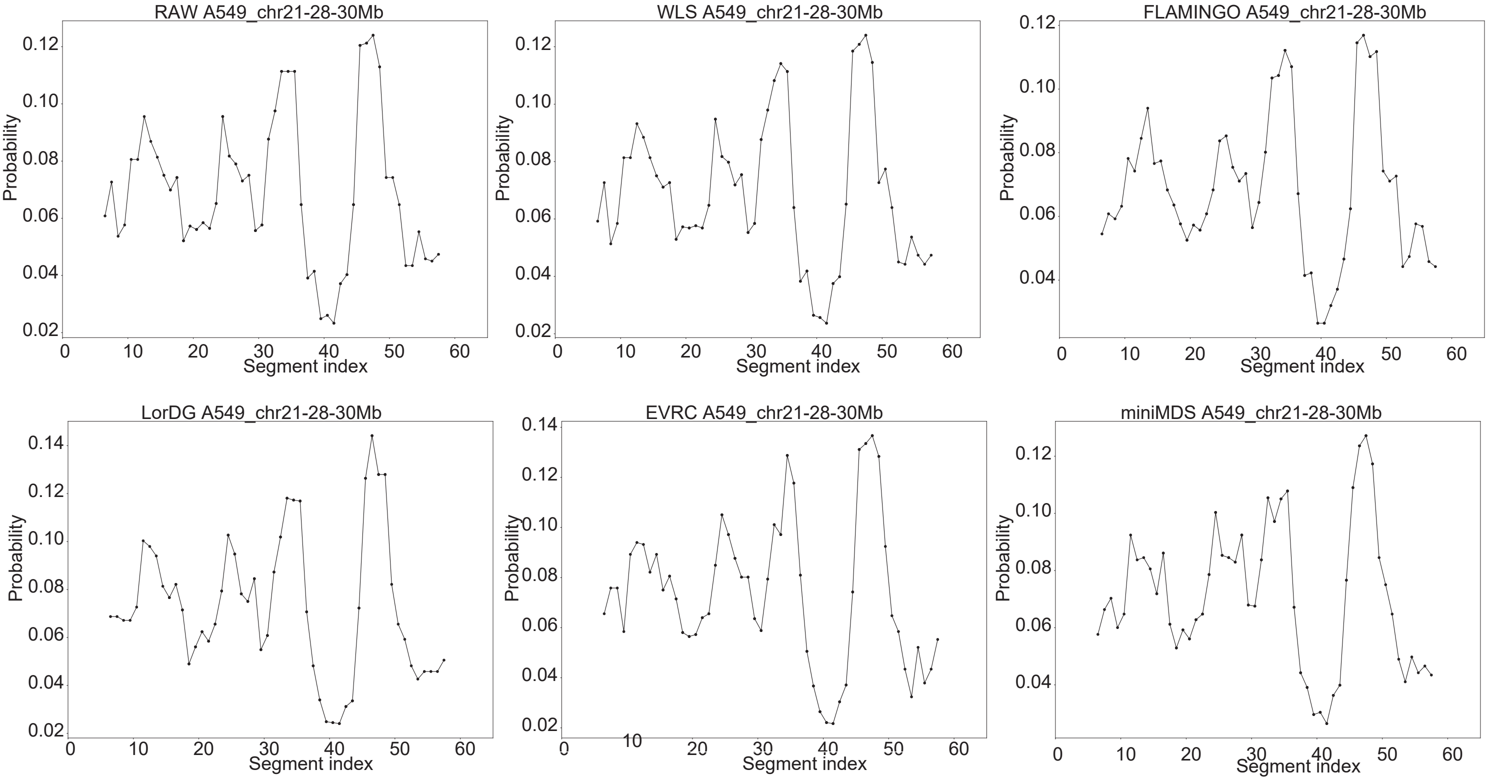


RAW A549_chr21-28-30Mb
Probability
0.12 0.10 0.08 0.06 0.04 0.02
0 10 20 30 40 50 60
Segment index
WLS A549_chr21-28-30Mb
Probability
0.12 0.10 0.08 0.06 0.04 0.02
0 10 20 30 40 50 60
Segment index
FLAMINGO A549_chr21-28-30Mb
Probability
0.12 0.10 0.08 0.06 0.04
0 10 20 30 40 50 60
Segment index
LorDG A549_chr21-28-30Mb
Probability
0.14 0.12 0.10 0.08 0.06 0.04 0.02
0 10 20 30 40 50 60
Segment index
EVRC A549_chr21-28-30Mb
Probability
0.14 0.12 0.10 0.08 0.06 0.04 0.02
0 10 20 30 40 50 60
Segment index
miniMDS A549_chr21-28-30Mb
Probability
0.12 0.10 0.08 0.06 0.04
0 10 20 30 40 50 60
Segment index


**b**

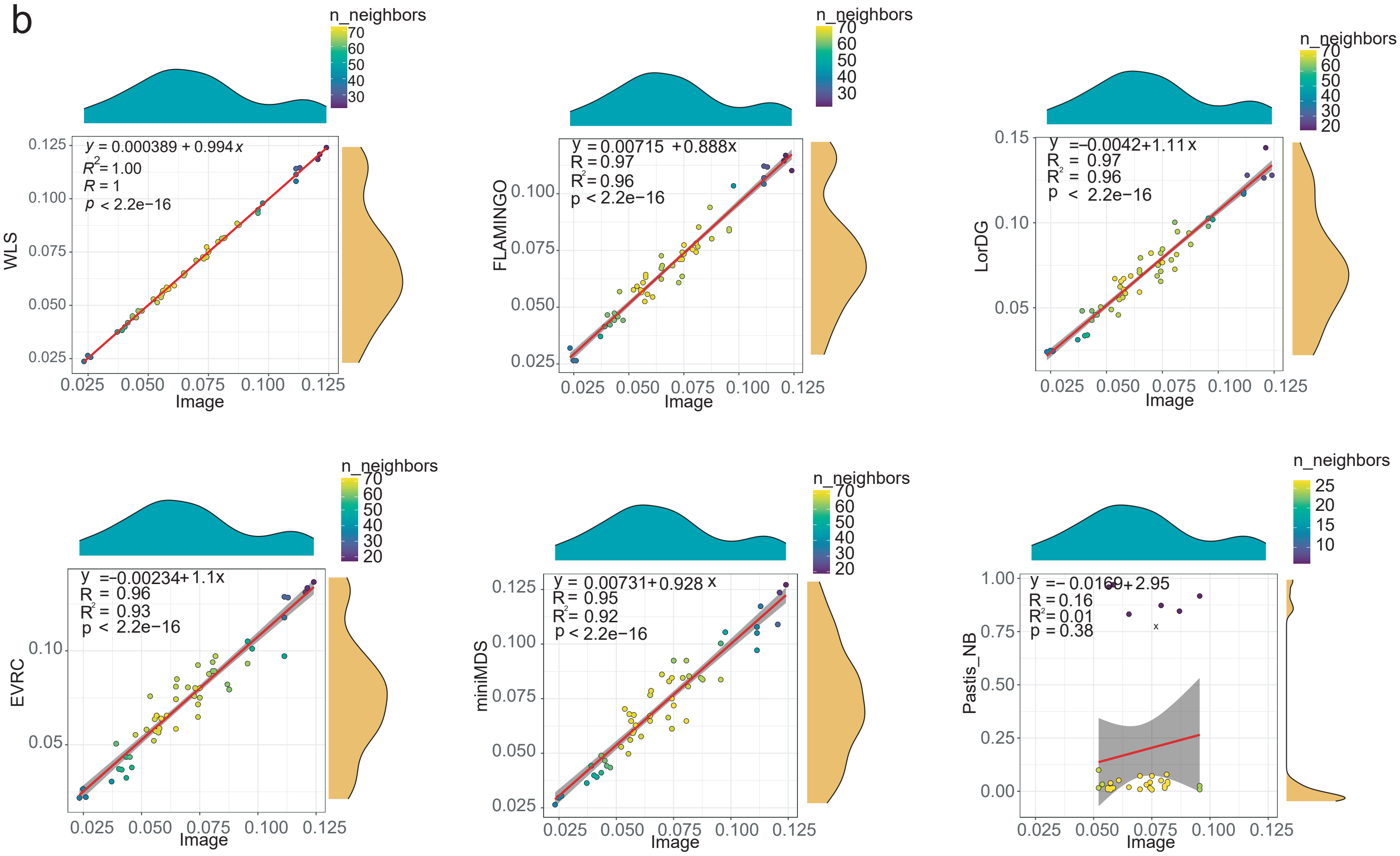


n_neighbors
70 60 50 40 30
$y = 0.000389 + 0.994x$
$R^2 = 1.00$
$R = 1$
$p < 2.2e-16$
WLS
0.125 0.100 0.075 0.050 0.025
0.025 0.050 0.075 0.100 0.125
Image
n_neighbors
70 60 50 40 30
$y = 0.00715 + 0.888x$
$R = 0.97$
$R^2 = 0.96$
$p < 2.2e-16$
FLAMINGO
0.100 0.075 0.050 0.025
0.025 0.050 0.075 0.100 0.125
Image
n_neighbors
70 60 50 40 30 20
$y = -0.0042 + 1.11x$
$R = 0.97$
$R^2 = 0.96$
$p < 2.2e-16$
LorDG
0.15 0.10 0.05
0.025 0.050 0.075 0.100 0.125
Image
n_neighbors
70 60 50 40 30 20
$y = -0.00234 + 1.1x$
$R = 0.96$
$R^2 = 0.93$
$p < 2.2e-16$
EVRC
0.10 0.05
0.025 0.050 0.075 0.100 0.125
Image
n_neighbors
70 60 50 40 30 20
$y = 0.00731 + 0.928x$
$R = 0.95$
$R^2 = 0.92$
$p < 2.2e-16$
miniMDS
0.125 0.100 0.075 0.050 0.025
0.025 0.050 0.075 0.100 0.125
Image
n_neighbors
25 20 15 10
$y = -0.0169 + 2.95x$
$R = 0.16$
$R^2 = 0.01$
$p = 0.38$
Pastis_NB
1.00 0.75 0.50 0.25 0.00
0.025 0.050 0.075 0.100 0.125
Image

**Supplementary Figure S31. Quantitative calibration and alignment of insulation-derived boundary strength profiles (A549). a,** Line profiles of boundary probability across segments: Comparison of continuous boundary probability curves across genomic segments (Segment Index 0 to 60) in the A549 cell line (chr21: 28–30 Mb). The baseline configurations track the structural mapping output from the reference, WLS, FLAMINGO, LorDG, EVRC, miniMDS, and Pastis_NB. **b,** Regression and correlation analysis against imaging configurations: Density scatter plots with marginal distributions benchmarking back-calculated boundary strengths against imaging references (Image). Each sub-panel details the linear regression formula, Pearson, R-square, and p-value (p) for WLS, FLAMINGO, LorDG, EVRC, miniMDS, and Pastis_NB. The scatter color mapping represents the localized neighborhood data density (n_neighbors).

a

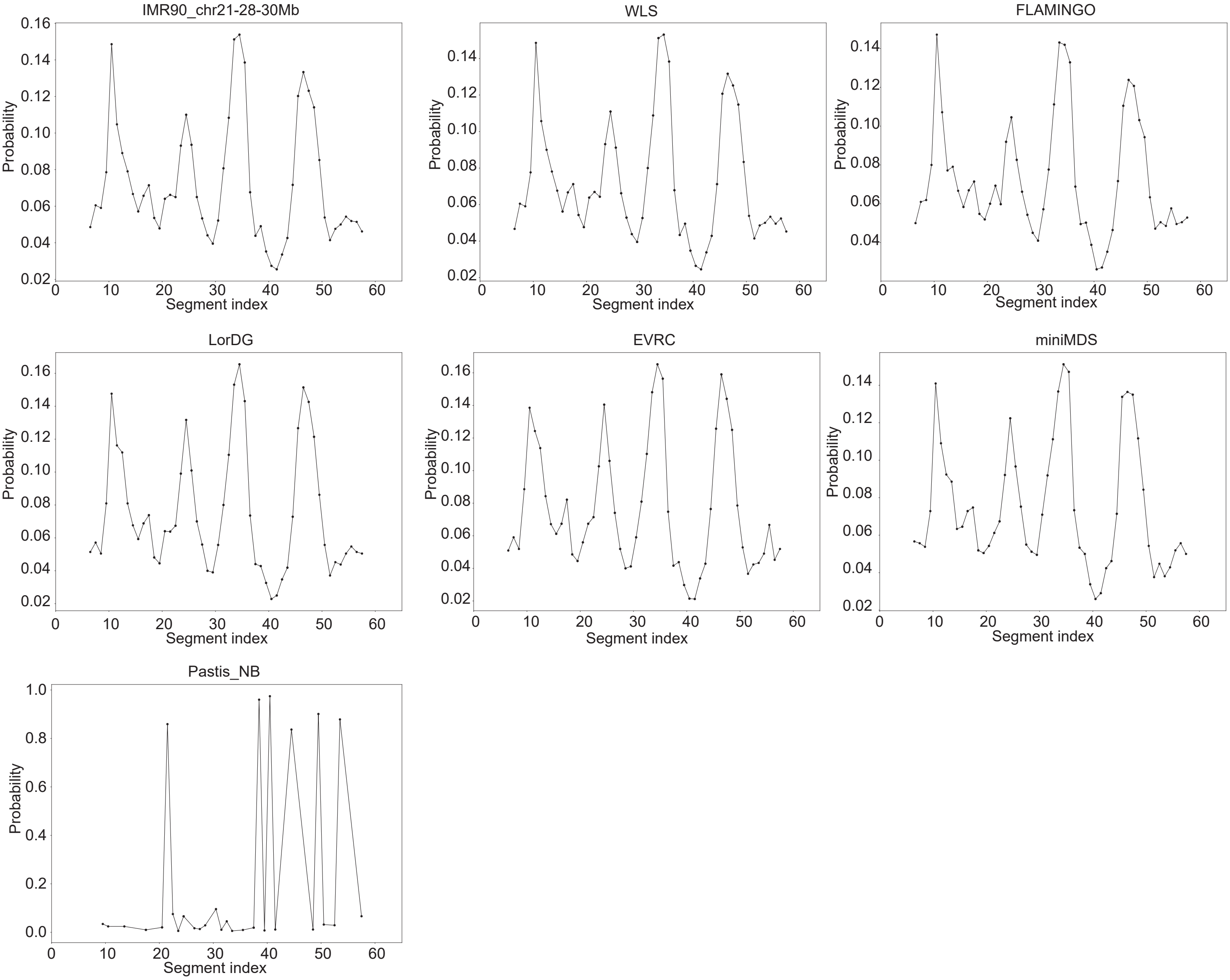

IMR90_chr21-28-30Mb
Probability
0.16 0.14 0.12 0.10 0.08 0.06 0.04 0.02
0 10 20 30 40 50 60
Segment index
WLS
Probability
0.14 0.12 0.10 0.08 0.06 0.04 0.02
0 10 20 30 40 50 60
Segment index
FLAMINGO
Probability
0.14 0.12 0.10 0.08 0.06 0.04
0 10 20 30 40 50 60
Segment index
LorDG
Probability
0.16 0.14 0.12 0.10 0.08 0.06 0.04 0.02
0 10 20 30 40 50 60
Segment index
EVRC
Probability
0.16 0.14 0.12 0.10 0.08 0.06 0.04 0.02
0 10 20 30 40 50 60
Segment index
miniMDS
Probability
0.14 0.12 0.10 0.08 0.06 0.04 0.02
0 10 20 30 40 50 60
Segment index
Pastis_NB
Probability
1.0 0.8 0.6 0.4 0.2 0.0
0 10 20 30 40 50 60
Segment index


b

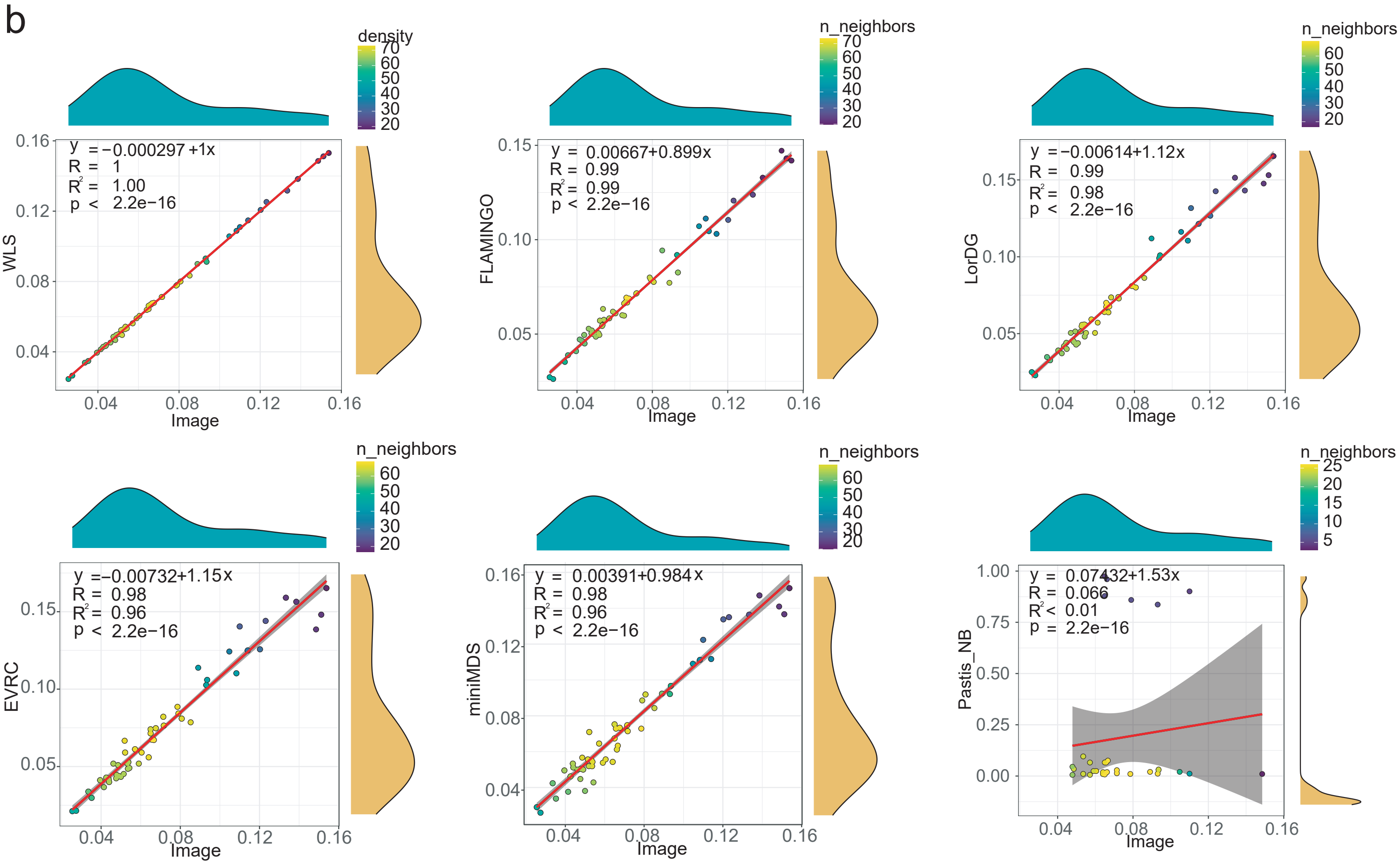

density
70 60 50 40 30 20
WLS
0.16 0.12 0.08 0.04
y = −0.000297 +1x
R = 1
$R^2$ = 1.00
p < 2.2e−16
0.04 0.08 0.12 0.16
Image
n_neighbors
70 60 50 40 30 20
FLAMINGO
0.15 0.10 0.05
y = 0.00667+0.899x
R = 0.99
$R^2$ = 0.99
p < 2.2e−16
0.04 0.08 0.12 0.16
Image
n_neighbors
60 50 40 30 20
LorDG
0.15 0.10 0.05
y = −0.00614+1.12x
R = 0.99
$R^2$ = 0.98
p < 2.2e−16
0.04 0.08 0.12 0.16
Image
n_neighbors
60 50 40 30 20
EVRC
0.15 0.10 0.05
y = −0.00732+1.15x
R = 0.98
$R^2$ = 0.96
p < 2.2e−16
0.04 0.08 0.12 0.16
Image
n_neighbors
60 50 40 30 20
miniMDS
0.16 0.12 0.08 0.04
y = 0.00391+0.984x
R = 0.98
$R^2$ = 0.96
p < 2.2e−16
0.04 0.08 0.12 0.16
Image
n_neighbors
25 20 15 10 5
Pastis_NB
1.00 0.75 0.50 0.25 0.00
y = 0.07432+1.53x
R = 0.066
$R^2$ < 0.01
p = 2.2e−16
0.04 0.08 0.12 0.16
Image

**Supplementary Figure S32. Quantitative calibration and alignment of insulation-derived boundary strength profiles (IMR90). a,** Line profiles of boundary probability across segments: Comparison of continuous boundary probability curves across genomic segments (Segment Index 0 to 60) in the IMR90 cell line (chr21: 28–30 Mb). The baseline configurations track the structural mapping output from the reference, WLS, FLAMINGO, LorDG, EVRC, miniMDS, and Pastis_NB. **b,** Regression and correlation analysis against imaging configurations: Density scatter plots with marginal distributions benchmarking back-calculated boundary strengths against imaging references (Image). Each sub-panel details the linear regression formula, Pearson, R-square, and p-value (p) for WLS, FLAMINGO, LorDG, EVRC, miniMDS, and Pastis_NB. The scatter color mapping represents the localized neighborhood data density (n_neighbors).

# a

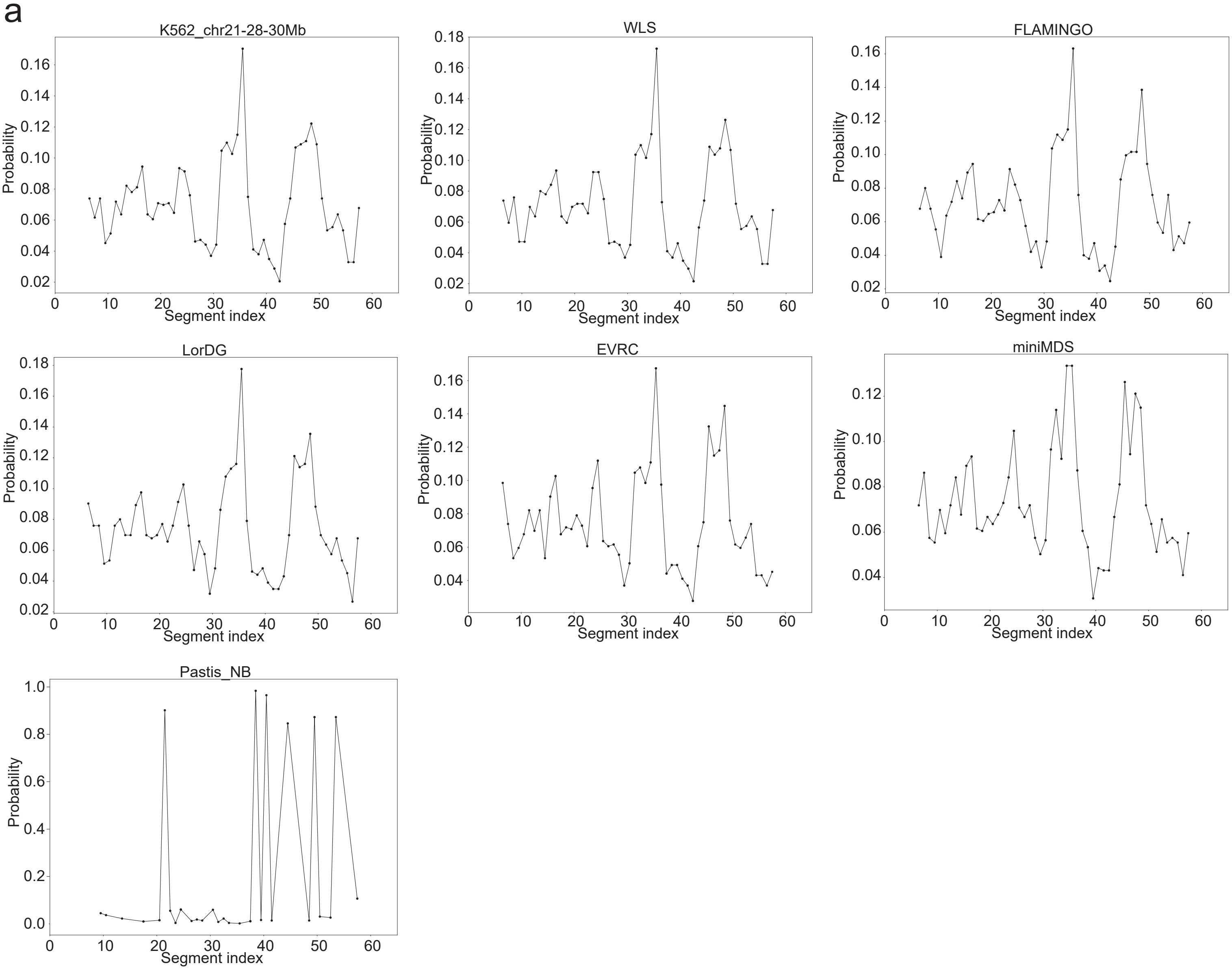


K562_chr21-28-30Mb
Probability
0.16
0.14
0.12
0.10
0.08
0.06
0.04
0.02
0 10 20 30 40 50 60
Segment index

WLS
Probability
0.18
0.16
0.14
0.12
0.10
0.08
0.06
0.04
0.02
0 10 20 30 40 50 60
Segment index

FLAMINGO
Probability
0.16
0.14
0.12
0.10
0.08
0.06
0.04
0.02
0 10 20 30 40 50 60
Segment index

LorDG
Probability
0.18
0.16
0.14
0.12
0.10
0.08
0.06
0.04
0.02
0 10 20 30 40 50 60
Segment index

EVRC
Probability
0.16
0.14
0.12
0.10
0.08
0.06
0.04
0 10 20 30 40 50 60
Segment index

miniMDS
Probability
0.12
0.10
0.08
0.06
0.04
0 10 20 30 40 50 60
Segment index

Pastis_NB
Probability
1.0
0.8
0.6
0.4
0.2
0.0
0 10 20 30 40 50 60
Segment index


# b

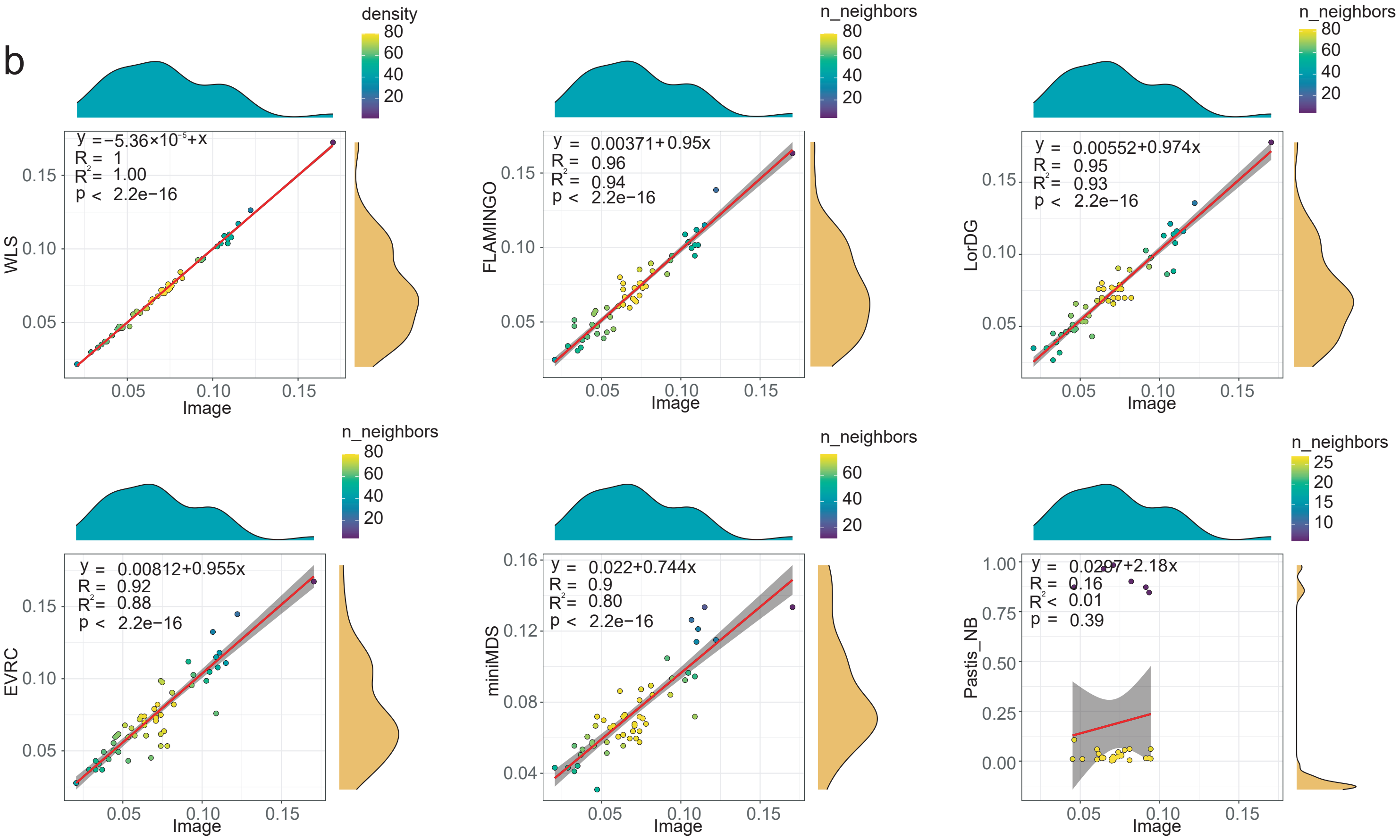


density
80
60
40
20
$y = -5.36 \times 10^{-5} + x$
$R = 1$
$R^2 = 1.00$
$p < 2.2e-16$
WLS
0.15
0.10
0.05
0.05 0.10 0.15
Image

n_neighbors
80
60
40
20
$y = 0.00371 + 0.95x$
$R = 0.96$
$R^2 = 0.94$
$p < 2.2e-16$
FLAMINGO
0.15
0.10
0.05
0.05 0.10 0.15
Image

n_neighbors
80
60
40
20
$y = 0.00552 + 0.974x$
$R = 0.95$
$R^2 = 0.93$
$p < 2.2e-16$
LorDG
0.15
0.10
0.05
0.05 0.10 0.15
Image

n_neighbors
80
60
40
20
$y = 0.00812 + 0.955x$
$R = 0.92$
$R^2 = 0.88$
$p < 2.2e-16$
EVRC
0.15
0.10
0.05
0.05 0.10 0.15
Image

n_neighbors
60
40
20
$y = 0.022 + 0.744x$
$R = 0.9$
$R^2 = 0.80$
$p < 2.2e-16$
miniMDS
0.16
0.12
0.08
0.04
0.05 0.10 0.15
Image

n_neighbors
25
20
15
10
$y = 0.0297 + 2.18x$
$R = 0.16$
$R^2 < 0.01$
$p = 0.39$
Pastis_NB
1.00
0.75
0.50
0.25
0.00
0.05 0.10 0.15
Image

**Supplementary Figure S33. Quantitative calibration and alignment of insulation-derived boundary strength profiles (K562). a,** Line profiles of boundary probability across segments: Comparison of continuous boundary probability curves across genomic segments (Segment Index 0 to 60) in the K562 cell line (chr21: 28–30 Mb). The baseline configurations track the structural mapping output from the reference, WLS, FLAMINGO, LorDG, EVRC, miniMDS, and Pastis_NB. **b,** Regression and correlation analysis against imaging configurations: Density scatter plots with marginal distributions benchmarking back-calculated boundary strengths against imaging references (Image). Each sub-panel details the linear regression formula, Pearson, R-square, and p-value (p) for WLS, FLAMINGO, LorDG, EVRC, miniMDS, and Pastis_NB. The scatter color mapping represents the localized neighborhood data density (n_neighbors).

a

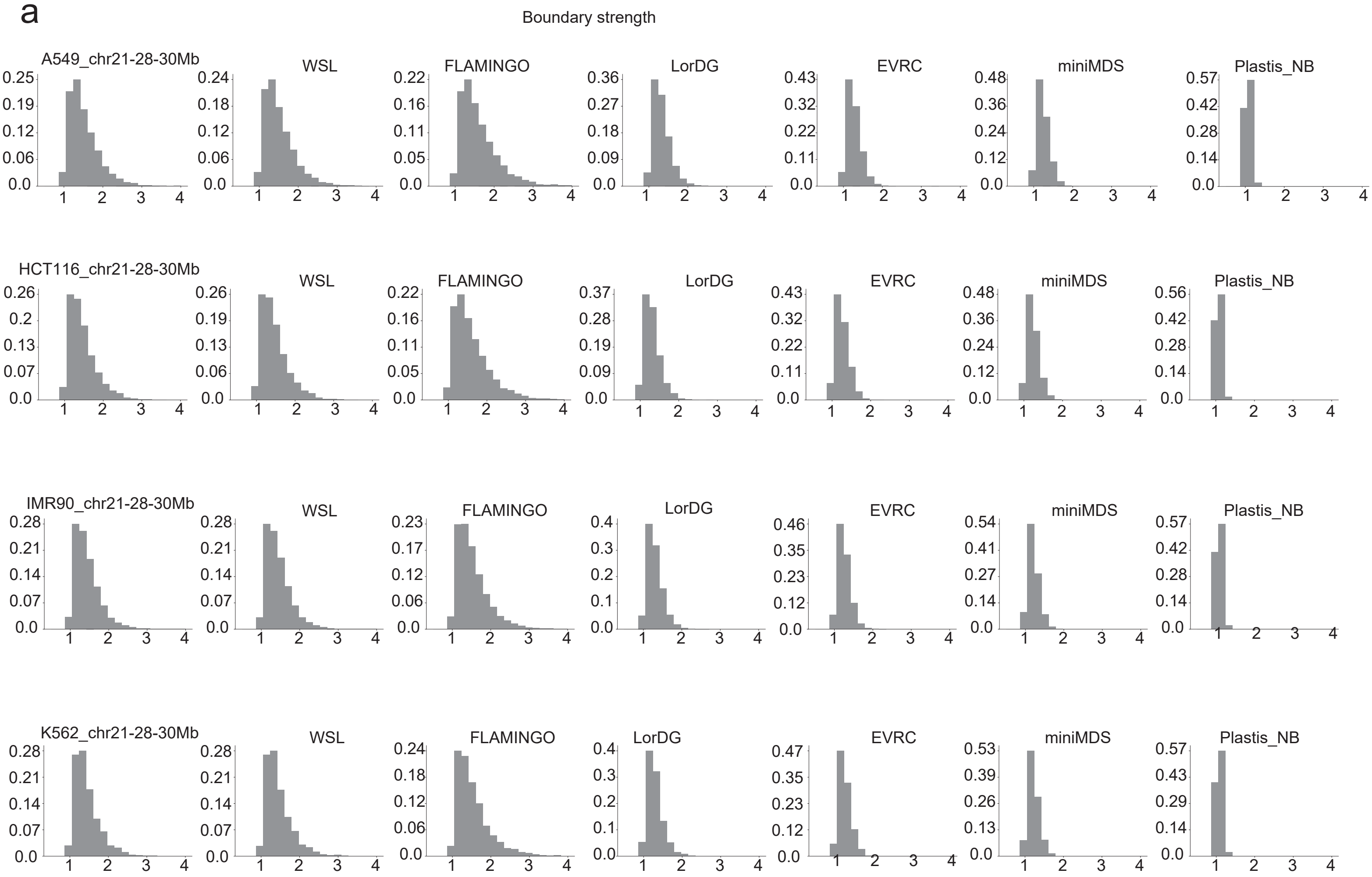

Boundary strength
A549_chr21-28-30Mb
0.25 0.19 0.12 0.06 0.0
1 2 3 4
WSL
0.24 0.18 0.12 0.06 0.0
1 2 3 4
FLAMINGO
0.22 0.16 0.11 0.05 0.0
1 2 3 4
LorDG
0.36 0.27 0.18 0.09 0.0
1 2 3 4
EVRC
0.43 0.32 0.22 0.11 0.0
1 2 3 4
miniMDS
0.48 0.36 0.24 0.12 0.0
1 2 3 4
Plastis_NB
0.57 0.42 0.28 0.14 0.0
1 2 3 4
HCT116_chr21-28-30Mb
0.26 0.2 0.13 0.07 0.0
1 2 3 4
WSL
0.26 0.19 0.13 0.06 0.0
1 2 3 4
FLAMINGO
0.22 0.16 0.11 0.05 0.0
1 2 3 4
LorDG
0.37 0.28 0.19 0.09 0.0
1 2 3 4
EVRC
0.43 0.32 0.22 0.11 0.0
1 2 3 4
miniMDS
0.48 0.36 0.24 0.12 0.0
1 2 3 4
Plastis_NB
0.56 0.42 0.28 0.14 0.0
1 2 3 4
IMR90_chr21-28-30Mb
0.28 0.21 0.14 0.07 0.0
1 2 3 4
WSL
0.28 0.21 0.14 0.07 0.0
1 2 3 4
FLAMINGO
0.23 0.17 0.12 0.06 0.0
1 2 3 4
LorDG
0.4 0.3 0.2 0.1 0.0
1 2 3 4
EVRC
0.46 0.35 0.23 0.12 0.0
1 2 3 4
miniMDS
0.54 0.41 0.27 0.14 0.0
1 2 3 4
Plastis_NB
0.57 0.42 0.28 0.14 0.0
1 2 3 4
K562_chr21-28-30Mb
0.28 0.21 0.14 0.07 0.0
1 2 3 4
WSL
0.28 0.21 0.14 0.07 0.0
1 2 3 4
FLAMINGO
0.24 0.18 0.12 0.06 0.0
1 2 3 4
LorDG
0.4 0.3 0.2 0.1 0.0
1 2 3 4
EVRC
0.47 0.35 0.23 0.12 0.0
1 2 3 4
miniMDS
0.53 0.39 0.26 0.13 0.0
1 2 3 4
Plastis_NB
0.57 0.43 0.29 0.14 0.0
1 2 3 4


b

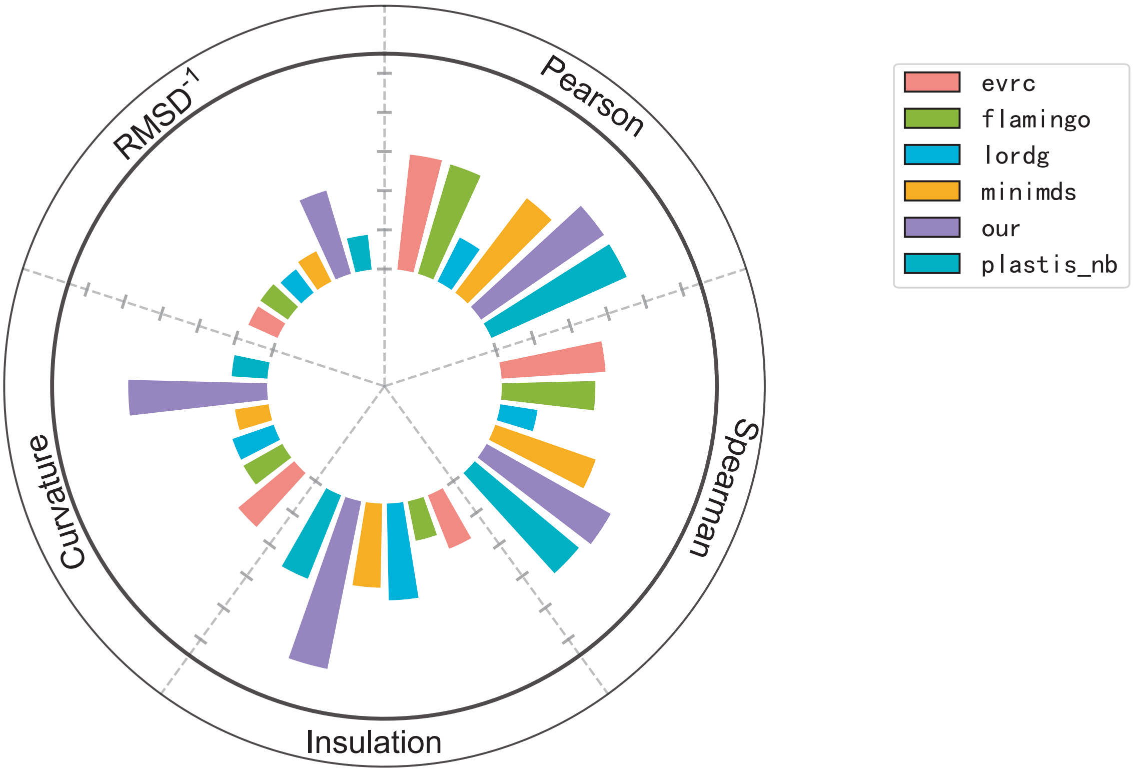

Pearson
Spearman
Insulation
Curvature
$RMSD^{-1}$
evrc
flamingo
lordg
minimds
our
plastis_nb

**Supplementary Figure S34. Evaluation of boundary strength distributions and pipeline synergistic optimization. a,** Distribution of insulation-derived boundary strengths across cell lines: Histograms profiling the statistical distribution of back-calculated boundary intensities across four reference cell lines (A549, HCT116, IMR90, and K562 within the chr21: 28–30 Mb window). The structural mappings from the original imaging reference are compared row-wise against six algorithmic embedding implementations: WLS, FLAMINGO, LorDG, EVRC, miniMDS, and Pastis_NB. **b,** Circular benchmark of full-pipeline coordinate embedding variants: Circular bar plot benchmarking the final coordinate reconstruction fidelity under a 50% missingness regime, comparing our full framework (purple bars, "our" featuring the integrated WLS solver) against variant pipelines where the coordinate inference step is substituted with alternative embedding algorithms (evrc, flamingo, lordg, minimds, and plastis_nb). Performance is evaluated across five complementary multi-scale dimensions: RMSD, Pearson correlation, Spearman correlation, Insulation boundary score consistency, and geometric Curvature preservation.

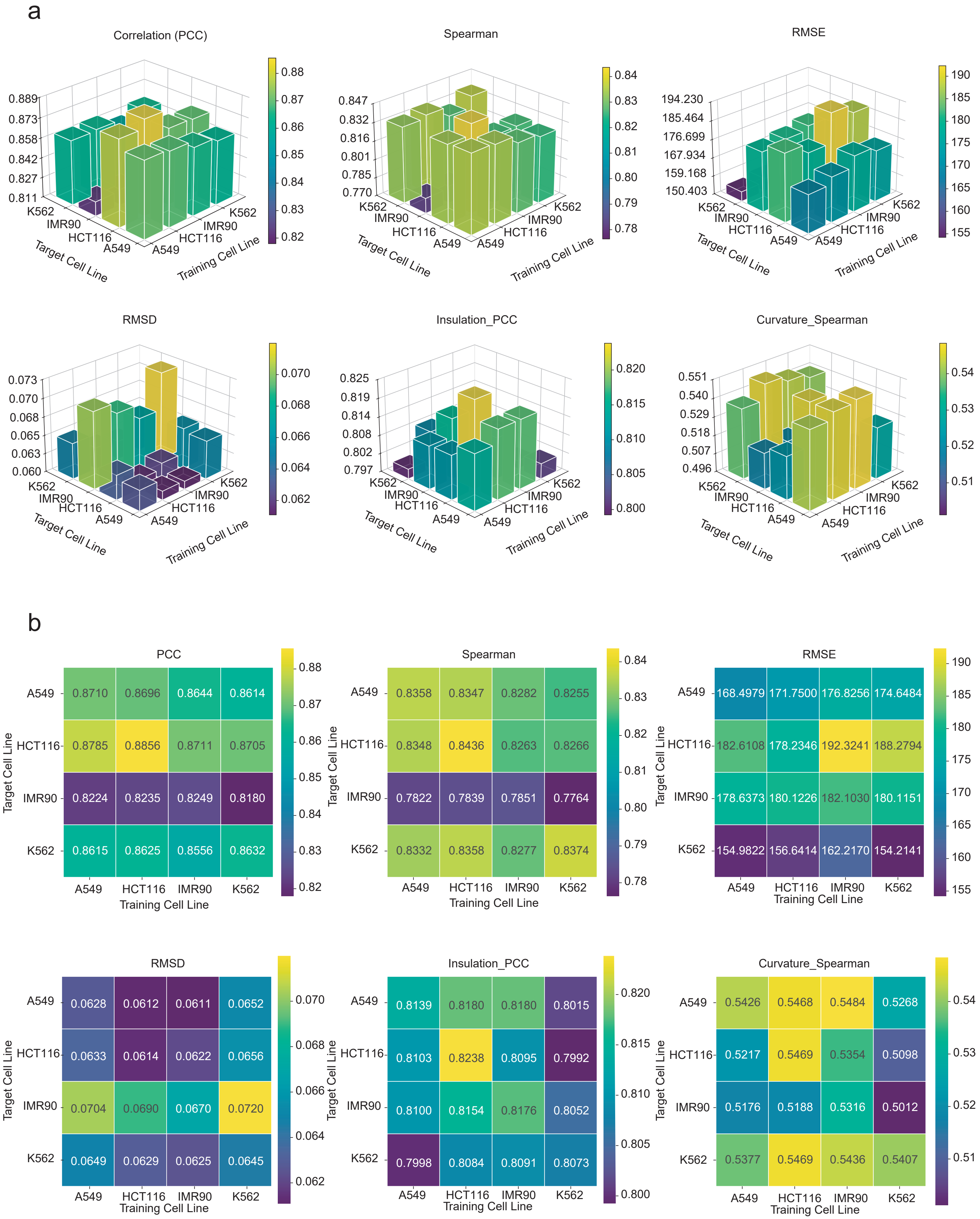

a

Correlation (PCC)
0.889 0.873 0.858 0.842 0.827 0.811
K562 IMR90 HCT116 A549
Target Cell Line
A549 HCT116 IMR90 K562
Training Cell Line
0.88 0.87 0.86 0.85 0.84 0.83 0.82

Spearman
0.847 0.832 0.816 0.801 0.785 0.770
K562 IMR90 HCT116 A549
Target Cell Line
A549 HCT116 IMR90 K562
Training Cell Line
0.84 0.83 0.82 0.81 0.80 0.79 0.78

RMSE
194.230 185.464 176.699 167.934 159.168 150.403
K562 IMR90 HCT116 A549
Target Cell Line
A549 HCT116 IMR90 K562
Training Cell Line
190 185 180 175 170 165 160 155

RMSD
0.073 0.070 0.068 0.065 0.063 0.060
K562 IMR90 HCT116 A549
Target Cell Line
A549 HCT116 IMR90 K562
Training Cell Line
0.070 0.068 0.066 0.064 0.062

Insulation_PCC
0.825 0.819 0.814 0.808 0.802 0.797
K562 IMR90 HCT116 A549
Target Cell Line
A549 HCT116 IMR90 K562
Training Cell Line
0.820 0.815 0.810 0.805 0.800

Curvature_Spearman
0.551 0.540 0.529 0.518 0.507 0.496
K562 IMR90 HCT116 A549
Target Cell Line
A549 HCT116 IMR90 K562
Training Cell Line
0.54 0.53 0.52 0.51

b

PCC
Target Cell Line
A549 0.8710 0.8696 0.8644 0.8614
HCT116 0.8785 0.8856 0.8711 0.8705
IMR90 0.8224 0.8235 0.8249 0.8180
K562 0.8615 0.8625 0.8556 0.8632
A549 HCT116 IMR90 K562
Training Cell Line
0.88 0.87 0.86 0.85 0.84 0.83 0.82

Spearman
Target Cell Line
A549 0.8358 0.8347 0.8282 0.8255
HCT116 0.8348 0.8436 0.8263 0.8266
IMR90 0.7822 0.7839 0.7851 0.7764
K562 0.8332 0.8358 0.8277 0.8374
A549 HCT116 IMR90 K562
Training Cell Line
0.84 0.83 0.82 0.81 0.80 0.79 0.78

RMSE
Target Cell Line
A549 168.4979 171.7500 176.8256 174.6484
HCT116 182.6108 178.2346 192.3241 188.2794
IMR90 178.6373 180.1226 182.1030 180.1151
K562 154.9822 156.6414 162.2170 154.2141
A549 HCT116 IMR90 K562
Training Cell Line
190 185 180 175 170 165 160 155

RMSD
Target Cell Line
A549 0.0628 0.0612 0.0611 0.0652
HCT116 0.0633 0.0614 0.0622 0.0656
IMR90 0.0704 0.0690 0.0670 0.0720
K562 0.0649 0.0629 0.0625 0.0645
A549 HCT116 IMR90 K562
Training Cell Line
0.070 0.068 0.066 0.064 0.062

Insulation_PCC
Target Cell Line
A549 0.8139 0.8180 0.8180 0.8015
HCT116 0.8103 0.8238 0.8095 0.7992
IMR90 0.8100 0.8154 0.8176 0.8052
K562 0.7998 0.8084 0.8091 0.8073
A549 HCT116 IMR90 K562
Training Cell Line
0.820 0.815 0.810 0.805 0.800

Curvature_Spearman
Target Cell Line
A549 0.5426 0.5468 0.5484 0.5268
HCT116 0.5217 0.5469 0.5354 0.5098
IMR90 0.5176 0.5188 0.5316 0.5012
K562 0.5377 0.5469 0.5436 0.5407
A549 HCT116 IMR90 K562
Training Cell Line
0.54 0.53 0.52 0.51

**Supplementary Figure S35. Quantitative evaluation of cross-cell-line model transferability and generalization. a,** 3D bar plots of cross-cell-line performance variations: 3D bar charts displaying framework performance when trained on a source cell line (Training Cell Line) and directly transferred to an unseen target lineage (Target Cell Line). Model robustness is mapped across five core structural benchmarks: PCC, Spearman, RMSE, RMSD, Insulation_PCC, and Curvature_Spearman. **b,** Heatmap profiles of pairwise transferability matrices: Direct evaluation matrices illustrating the quantitative scores across combinations of four reference cell lines (A549, HCT116, IMR90, and K562). Diagonal values represent in-situ trained configurations, while off-diagonal cells quantify cross-line performance across six dimensional metrics (PCC, Spearman, RMSE, RMSD, Insulation_PCC, and Curvature_Spearman).

a

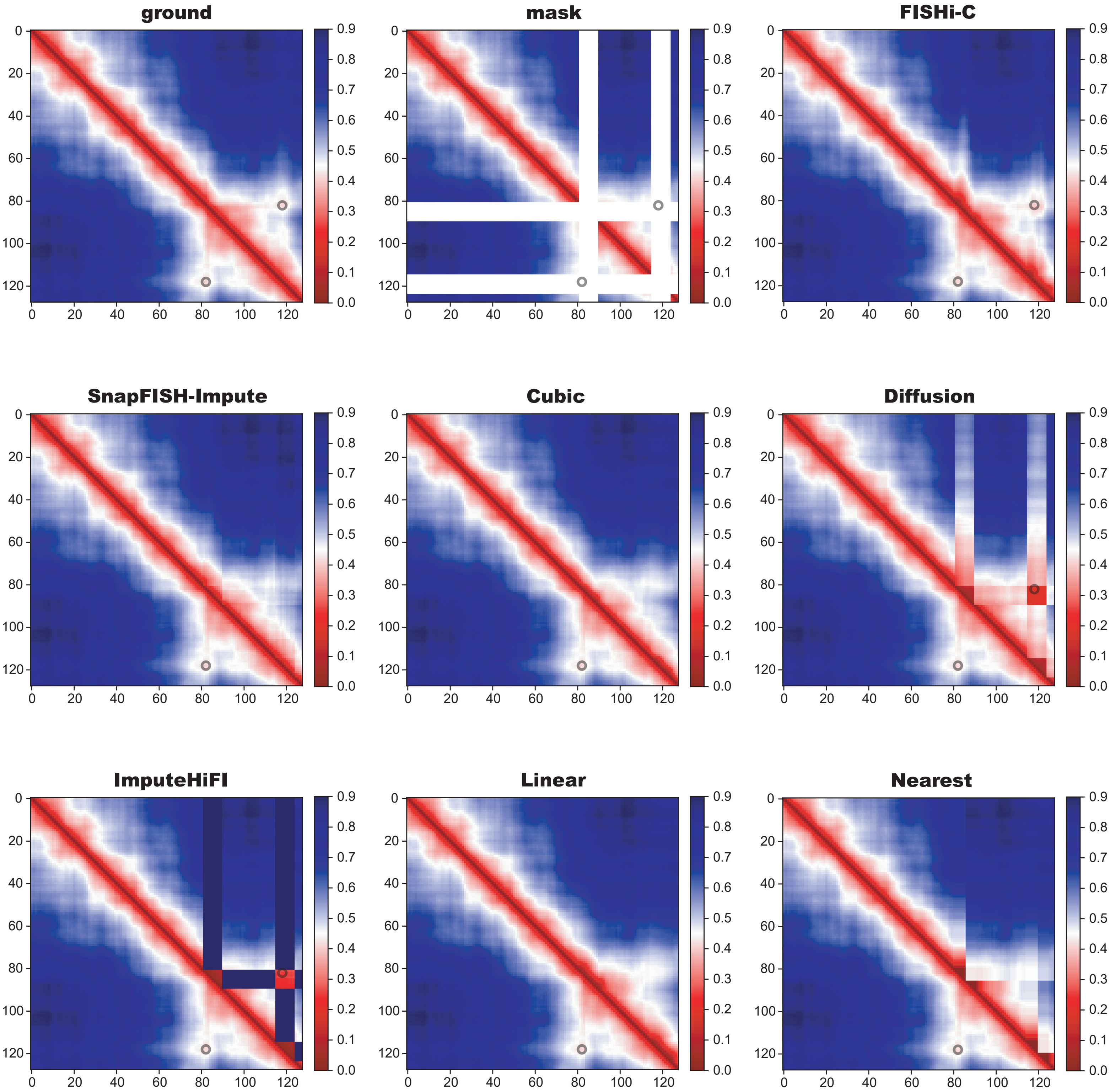

ground
mask
FISHi-C
SnapFISH-Impute
Cubic
Diffusion
ImputeHiFI
Linear
Nearest
0 20 40 60 80 100 120
0.0 0.1 0.2 0.3 0.4 0.5 0.6 0.7 0.8 0.9

**Supplementary Figure S36. Visual evaluation of loop-level architecture reconstruction under loop anchor dropout. a,** Restoration of focal chromatin loops under selective anchor deletion: Side-by-side heatmap comparison of reconstructed chromatin interaction matrices simulating the selective loss of loop anchors. The configurations track the structural recovery performance across nine panels: Ground Truth (ground), the degraded input showing unobserved horizontal and vertical stripes at anchor positions (mask), FISHi-C, SnapFISH-Impute, Cubic interpolation, Diffusion, ImputeHiFI, Linear interpolation, and Nearest interpolation. Small grey circles overlaying the matrices highlight the precise coordinates of target chromatin loop anchors, demonstrating FISHi-C's capacity to accurately interpolate missing multi-scale contact voids and pin down focal looping loci.

a

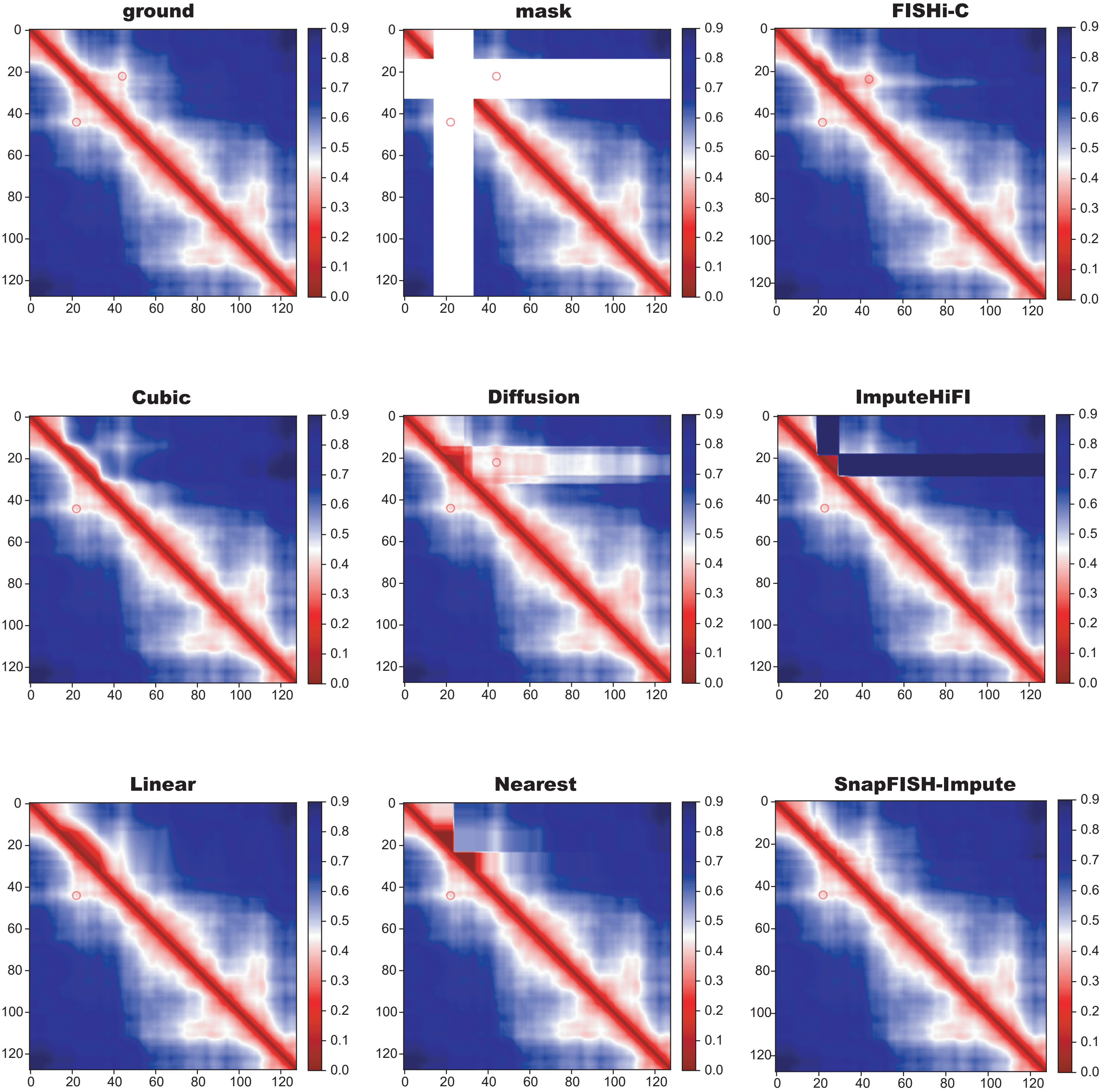

ground
0 20 40 60 80 100 120
0 20 40 60 80 100 120
0.9 0.8 0.7 0.6 0.5 0.4 0.3 0.2 0.1 0.0
mask
0 20 40 60 80 100 120
0 20 40 60 80 100 120
0.9 0.8 0.7 0.6 0.5 0.4 0.3 0.2 0.1 0.0
FISHi-C
0 20 40 60 80 100 120
0 20 40 60 80 100 120
0.9 0.8 0.7 0.6 0.5 0.4 0.3 0.2 0.1 0.0
Cubic
0 20 40 60 80 100 120
0 20 40 60 80 100 120
0.9 0.8 0.7 0.6 0.5 0.4 0.3 0.2 0.1 0.0
Diffusion
0 20 40 60 80 100 120
0 20 40 60 80 100 120
0.9 0.8 0.7 0.6 0.5 0.4 0.3 0.2 0.1 0.0
ImputeHiFI
0 20 40 60 80 100 120
0 20 40 60 80 100 120
0.9 0.8 0.7 0.6 0.5 0.4 0.3 0.2 0.1 0.0
Linear
0 20 40 60 80 100 120
0 20 40 60 80 100 120
0.9 0.8 0.7 0.6 0.5 0.4 0.3 0.2 0.1 0.0
Nearest
0 20 40 60 80 100 120
0 20 40 60 80 100 120
0.9 0.8 0.7 0.6 0.5 0.4 0.3 0.2 0.1 0.0
SnapFISH-Impute
0 20 40 60 80 100 120
0 20 40 60 80 100 120
0.9 0.8 0.7 0.6 0.5 0.4 0.3 0.2 0.1 0.0

**Supplementary Figure S37. Visual evaluation of loop-level architecture reconstruction under loop interior dropout. a,** Restoration of chromatin loops under contiguous domain interior masking: Side-by-side heatmap comparison of reconstructed chromatin interaction matrices simulating the block-wise dropout of loop interiors. The configurations track the structural recovery performance across nine panels: Ground Truth (ground), the degraded input with a contiguous white block blanking out the domain interior (mask), FISHi-C, Cubic interpolation, Diffusion, ImputeHiFI, Linear interpolation, Nearest interpolation, and SnapFISH-Impute. Small orange circles overlaying the matrices mark the precise positions of target chromatin loop anchors, highlighting FISHi-C's robust capacity to interpolate large contiguous data voids and accurately reconcile macro-scale domain boundaries with fine-scale looping structures.

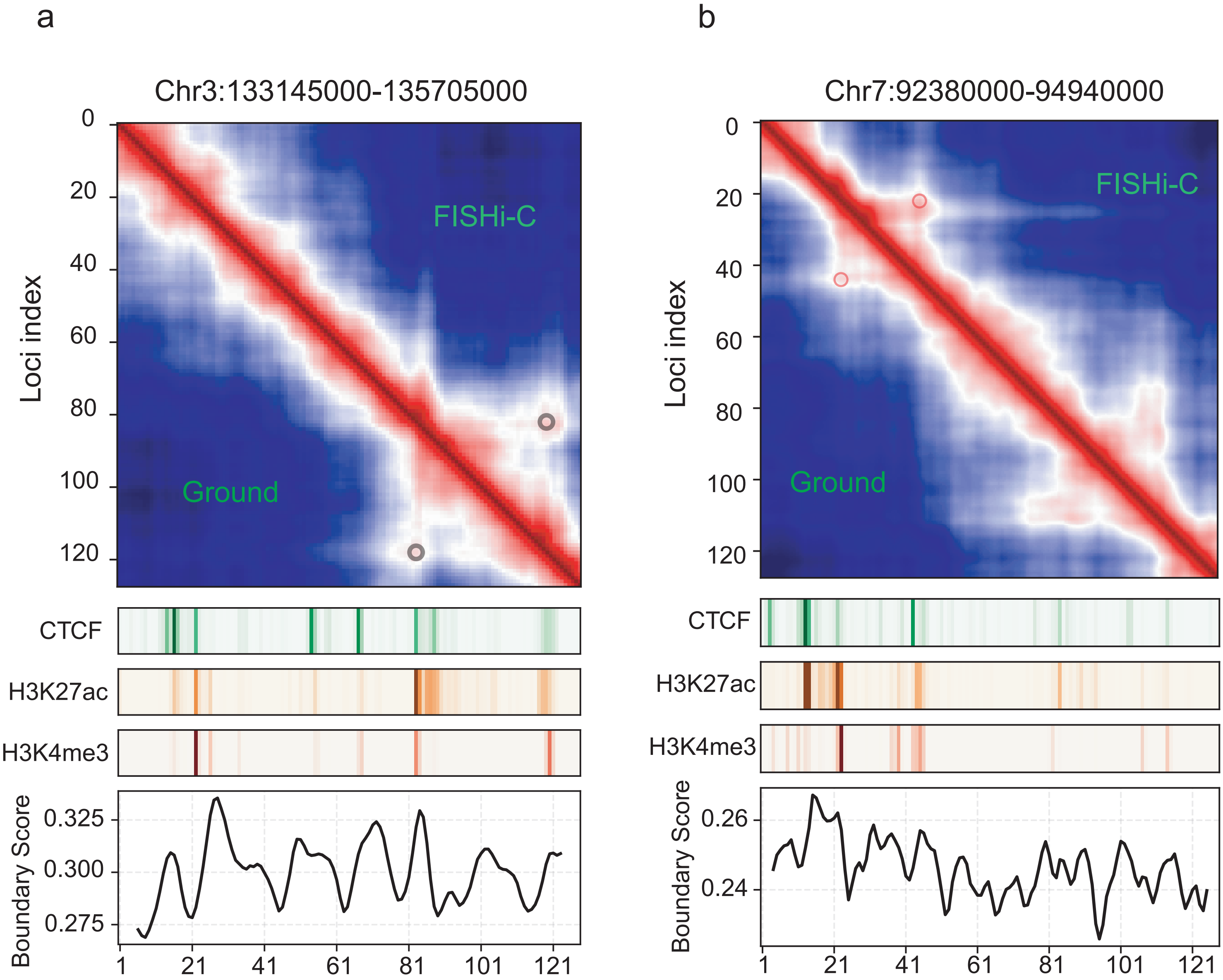

a
Chr3:133145000-135705000
Loci index
0
20
40
60
80
100
120
FISHi-C
Ground
CTCF
H3K27ac
H3K4me3
Boundary Score
0.325
0.300
0.275
1
21
41
61
81
101
121
b
Chr7:92380000-94940000
Loci index
0
20
40
60
80
100
120
FISHi-C
Ground
CTCF
H3K27ac
H3K4me3
Boundary Score
0.26
0.24
1
21
41
61
81
101
121

**Supplementary Figure S38. Validation of loop structural with epigenetic feature tracks.** (**a,**) Epigenetic alignment at the chromosome 3 domain region: High-resolution mean spatial distance matrix within a specific genomic coordinate (chr3: 133,145,000–135,705,000) for GM12878 cells. Reconstructed folding patterns (top) are vertically aligned with corresponding reference ChIP-seq tracks for architectural proteins (CTCF) and active histone modifications (H3K27ac and H3K4me3), alongside the continuous line profile of the insulation-derived Boundary Score (Mean Dist) across genomic bins. **b,** Epigenetic alignment at the chromosome 7 domain region: Architectural and multi-omic validation track profiling within a separate coordinate window (chr7: 92,380,000–94,940,000), illustrating that reconstructed topological boundary valleys systematically colocalize with active transcriptional markers and insulation peaks.

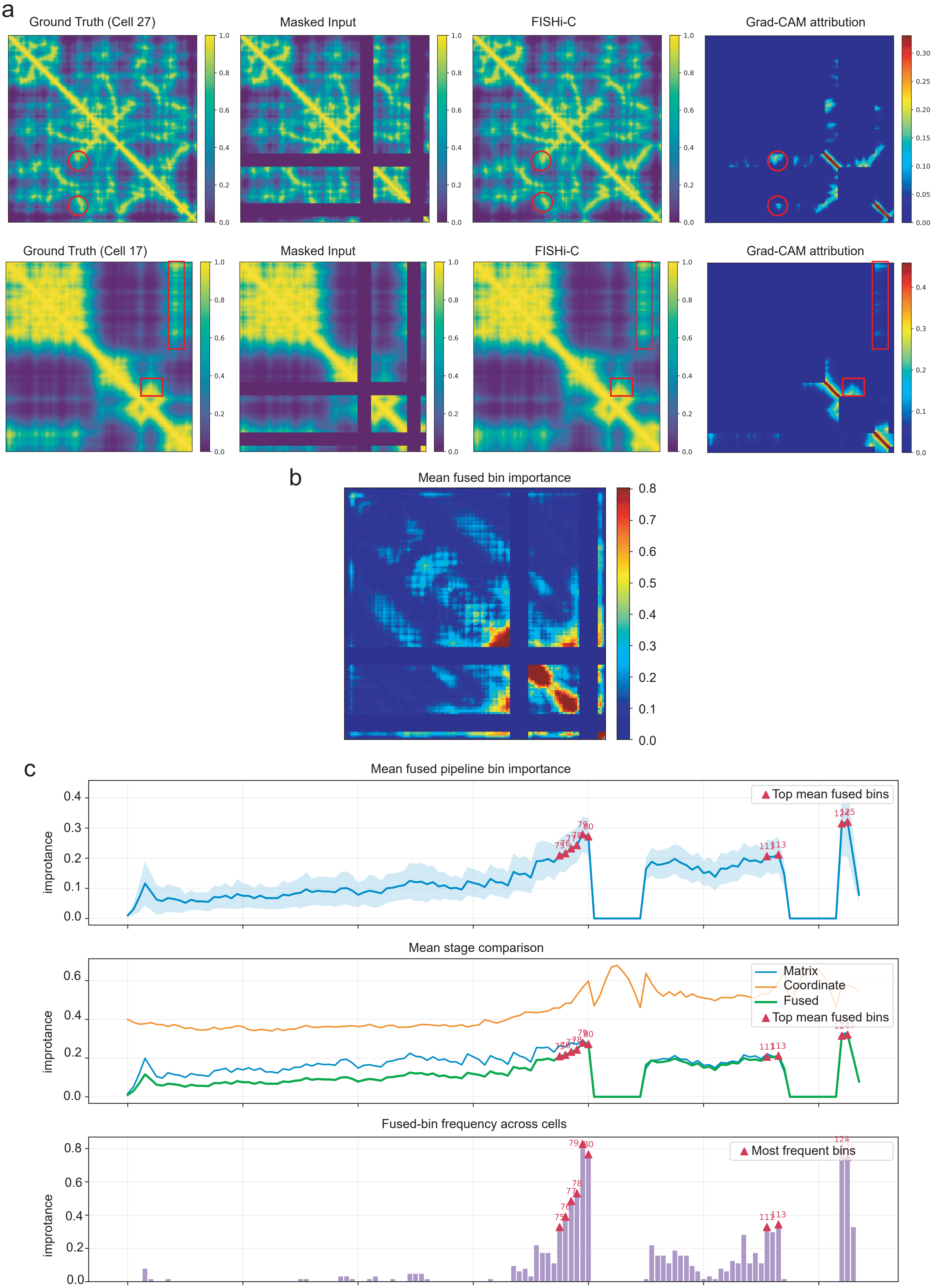


a
Ground Truth (Cell 27)
1.0
0.8
0.6
0.4
0.2
0.0
Masked Input
1.0
0.8
0.6
0.4
0.2
0.0
FISHi-C
1.0
0.8
0.6
0.4
0.2
0.0
Grad-CAM attribution
0.30
0.25
0.20
0.15
0.10
0.05
0.00
Ground Truth (Cell 17)
1.0
0.8
0.6
0.4
0.2
0.0
Masked Input
1.0
0.8
0.6
0.4
0.2
0.0
FISHi-C
1.0
0.8
0.6
0.4
0.2
0.0
Grad-CAM attribution
0.4
0.3
0.2
0.1
0.0
b
Mean fused bin importance
0.8
0.7
0.6
0.5
0.4
0.3
0.2
0.1
0.0
c
Mean fused pipeline bin importance
improtance
0.4
0.3
0.2
0.1
0.0
Top mean fused bins
75
76
77
78
79
80
111
113
124
125
Mean stage comparison
improtance
0.6
0.4
0.2
0.0
Matrix
Coordinate
Fused
Top mean fused bins
75
76
77
78
79
80
111
113
124
125
Fused-bin frequency across cells
improtance
0.8
0.6
0.4
0.2
0.0
Most frequent bins
75
76
77
78
79
80
111
113
124
125

**Supplementary Figure S39. Interpretability analysis of the reconstruction strategy upon loop anchor information loss. a,** Single-cell-level feature extraction via Grad-CAM: Attribution maps for representative single cells (Cell 27 and Cell 17) experiencing loop anchor masking. From left to right: Ground Truth heatmap, Masked Input, FISHi-C reconstructed heatmap, and the corresponding Grad-CAM attribution map. Red circles and rectangles highlight salient interaction signals within the masked regions that the model actively targets and extracts. **b,** Spatial distribution of feature importance: Heatmap showing the mean fused bin importance score across non-missing regions, demonstrating that the model preferentially leverages genomic bins adjacent to the masked boundaries for local inference. **c,** Quantitative analysis of genomic bin importance: Top panel: Mean fused pipeline bin importance across all genomic positions, with red triangles highlighting the top-scoring bins contributing to the reconstruction. Middle panel: Comparison of mean importance scores across different algorithmic stages (Matrix, Coordinate, and Fused). Bottom panel: Selection frequency of the highest-importance fused bins across the single-cell population, indicating stable reliance on specific proximal boundaries.

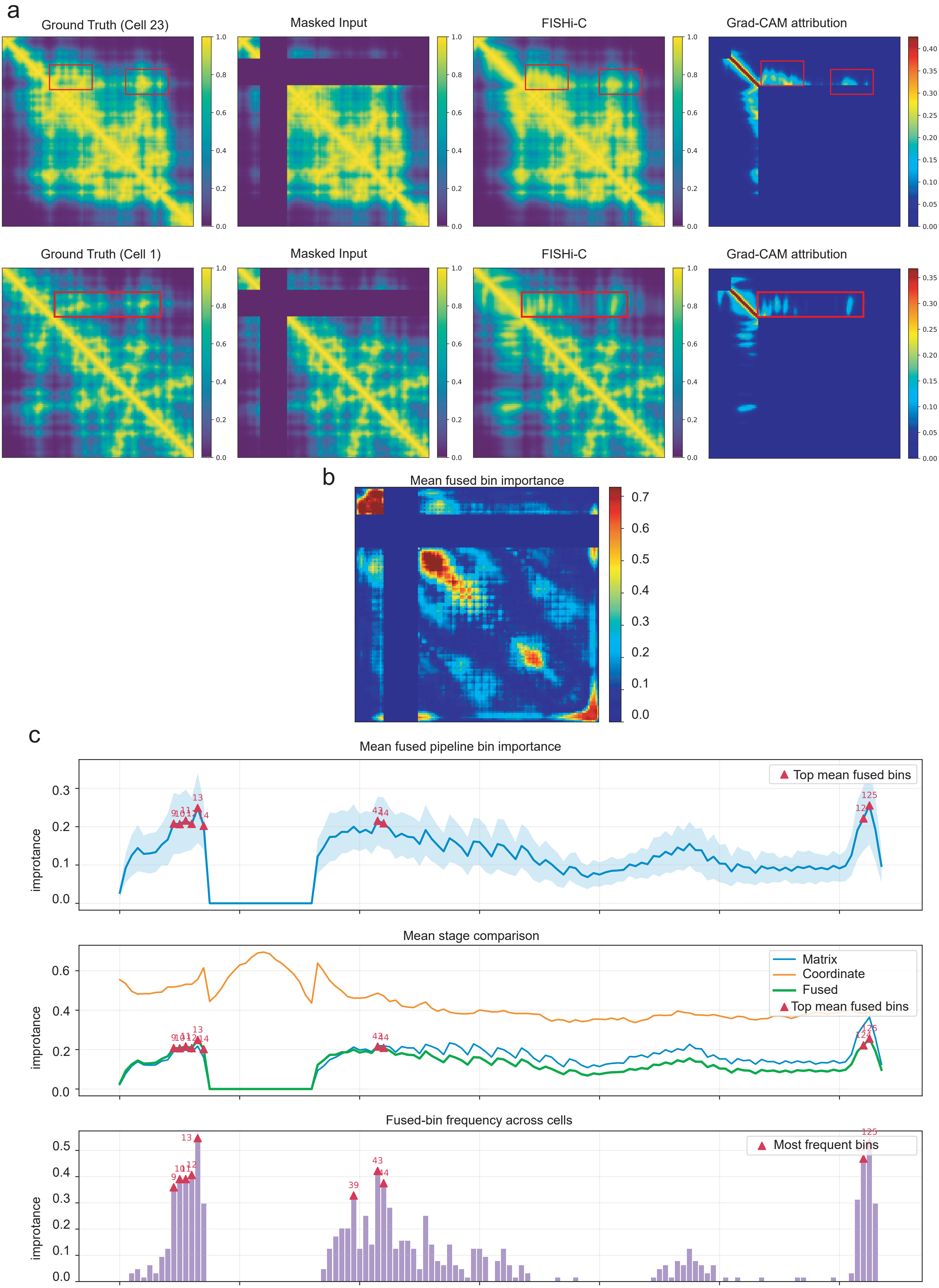

a
Ground Truth (Cell 23)
Masked Input
FISHi-C
Grad-CAM attribution
1.0 0.8 0.6 0.4 0.2 0.0
1.0 0.8 0.6 0.4 0.2 0.0
1.0 0.8 0.6 0.4 0.2 0.0
0.40 0.35 0.30 0.25 0.20 0.15 0.10 0.05 0.00
Ground Truth (Cell 1)
Masked Input
FISHi-C
Grad-CAM attribution
1.0 0.8 0.6 0.4 0.2 0.0
1.0 0.8 0.6 0.4 0.2 0.0
1.0 0.8 0.6 0.4 0.2 0.0
0.35 0.30 0.25 0.20 0.15 0.10 0.05 0.00
b
Mean fused bin importance
0.7 0.6 0.5 0.4 0.3 0.2 0.1 0.0
c
Mean fused pipeline bin importance
improtance
0.3 0.2 0.1 0.0
Top mean fused bins
9 10 11 12 13 14 43 44 124 125
Mean stage comparison
improtance
0.6 0.4 0.2 0.0
Matrix
Coordinate
Fused
Top mean fused bins
9 10 11 12 13 14 43 44 124 125
Fused-bin frequency across cells
improtance
0.5 0.4 0.3 0.2 0.1 0.0
Most frequent bins
9 10 11 12 13 39 43 44 125

**Supplementary Figure S40. Interpretability analysis of the reconstruction strategy upon complete loss of loop interiors. a,** Single-cell-level feature extraction via Grad-CAM: Attribution maps for representative single cells (Cell 23 and Cell 1) under extreme scenarios involving the complete loss of loop interiors. From left to right: Ground Truth heatmap, Masked Input, FISHi-C reconstructed heatmap, and the corresponding Grad-CAM attribution map. Red rectangles highlight the internal structural features within the heavily masked interior zones targeted by the model. **b**, Spatial distribution of feature importance: Heatmap displaying the mean fused bin importance score, capturing how the model dynamically expands its receptive field to systemically upweight distal regions while maintaining its reliance on proximal information. **c**, Quantitative analysis of genomic bin importance: Top panel: Mean fused pipeline bin importance across all genomic positions under interior-loss scenarios, with red triangles highlighting the top-scoring distal and proximal bins. Middle panel: Comparison of mean importance scores across different algorithmic stages (Matrix, Coordinate, and Fused). Bottom panel: Selection frequency of the highest-importance fused bins across individual cells, illustrating the robust and adaptive global chromatin structural context utilized by the model.

a

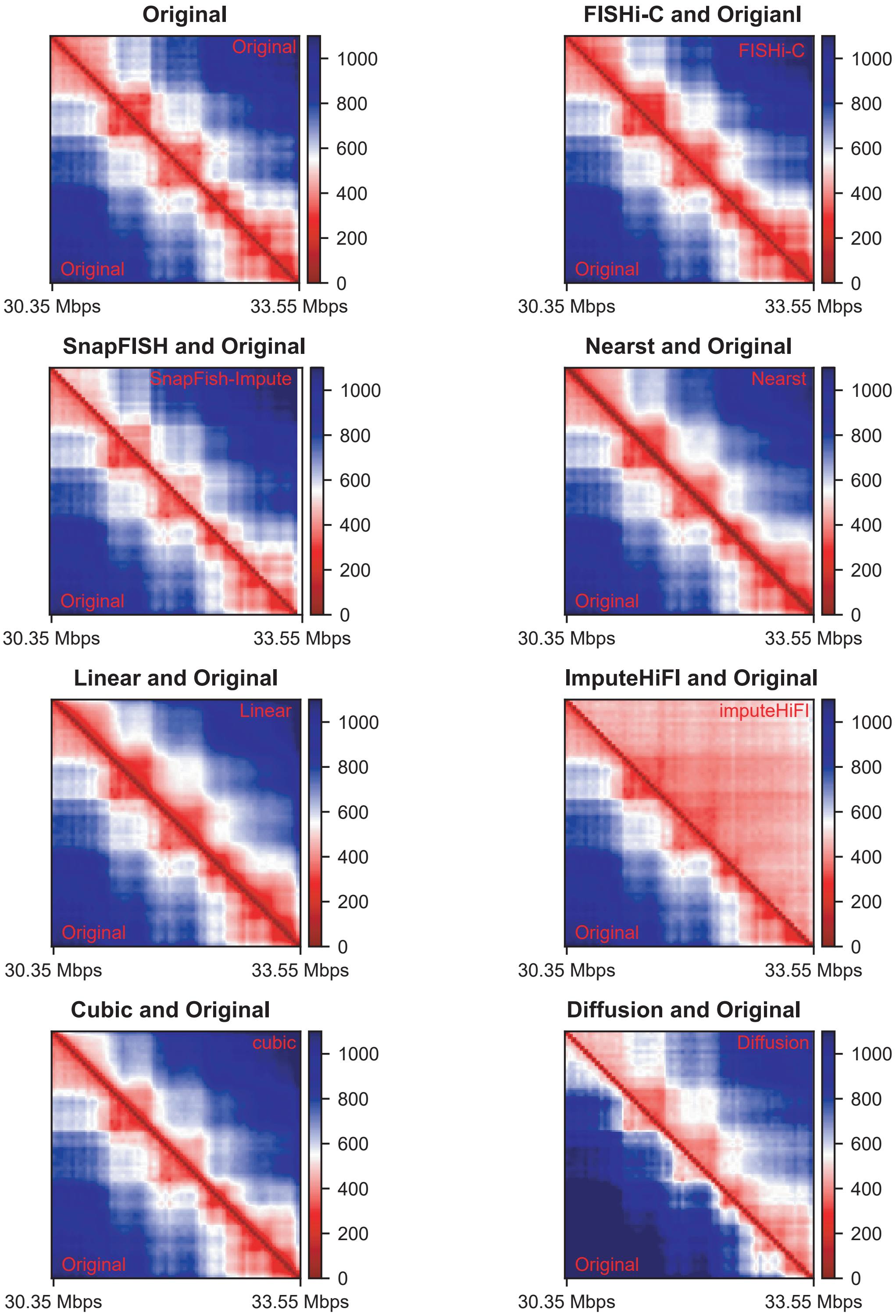

Original
Original
Original
1000
800
600
400
200
0
30.35 Mbps
33.55 Mbps
FISHi-C and Origianl
FISHi-C
Original
1000
800
600
400
200
0
30.35 Mbps
33.55 Mbps
SnapFISH and Original
SnapFish-Impute
Original
1000
800
600
400
200
0
30.35 Mbps
33.55 Mbps
Nearst and Original
Nearst
Original
1000
800
600
400
200
0
30.35 Mbps
33.55 Mbps
Linear and Original
Linear
Original
1000
800
600
400
200
0
30.35 Mbps
33.55 Mbps
ImputeHiFI and Original
imputeHiFI
Original
1000
800
600
400
200
0
30.35 Mbps
33.55 Mbps
Cubic and Original
cubic
Original
1000
800
600
400
200
0
30.35 Mbps
33.55 Mbps
Diffusion and Original
Diffusion
Original
1000
800
600
400
200
0
30.35 Mbps
33.55 Mbps

**Supplementary Figure S41. Visual evaluation of TAD-level chromatin contact matrix reconstruction**. **a,** Comparison of reconstructed TAD architectures across methods: Side-by-side comparison of local chromatin contact maps to assess domain-level structural fidelity. The panels evaluate eight independent configurations against the ground-truth standard: Original (Origianl), FISHi-C, SnapFISH-Impute, Nearest interpolation, Linear interpolation, ImputeHIFI, Cubic interpolation, and Diffusion. Each matrix split-view illustrates how effectively the respective computational framework can clear up sparse, noisy signals to restore localized topological domain (TAD) blocks and domain-insulating stripes.

a

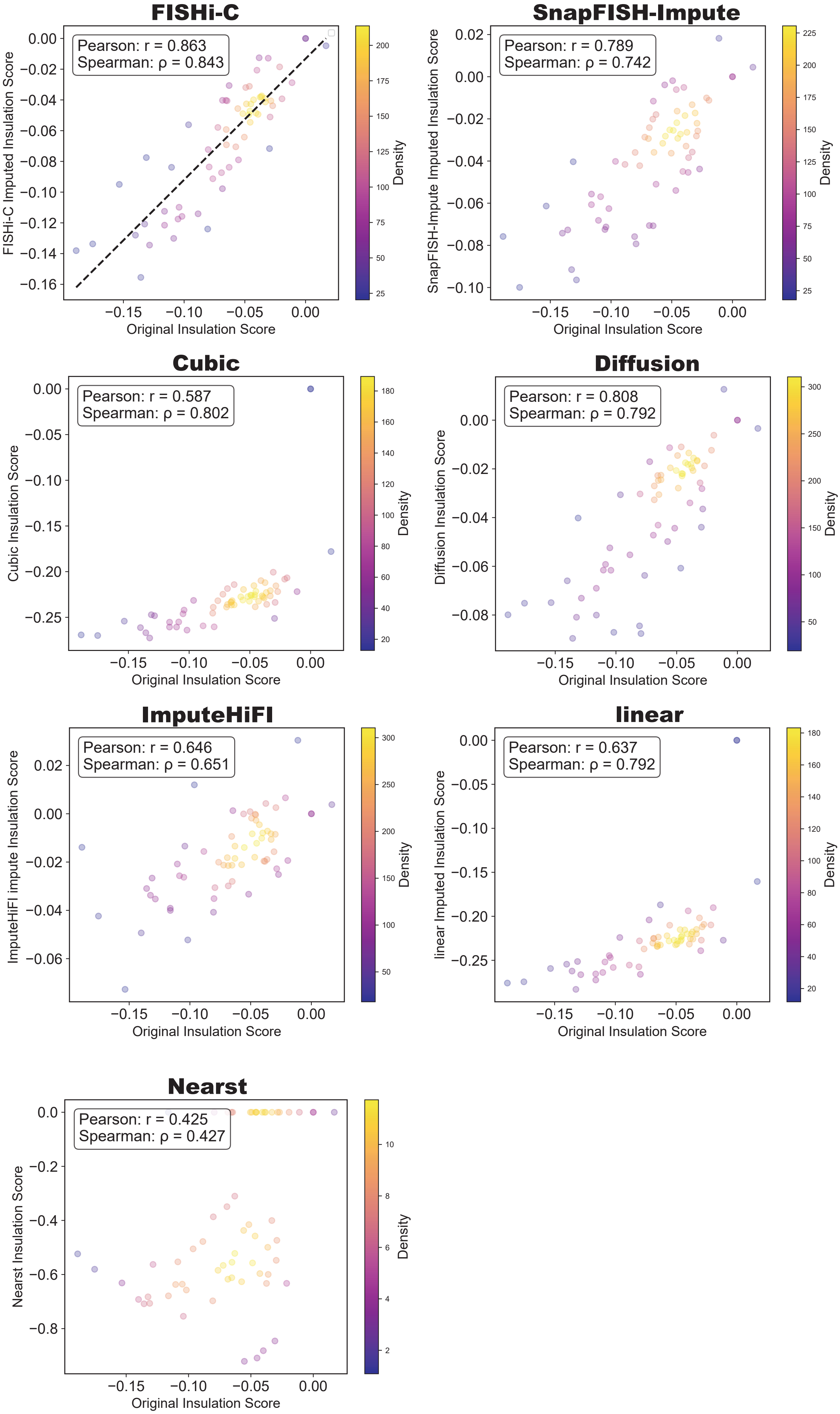


FISHi-C
Pearson: r = 0.863
Spearman: ρ = 0.843
FISHi-C Imputed Insulation Score
0.00 −0.02 −0.04 −0.06 −0.08 −0.10 −0.12 −0.14 −0.16
Original Insulation Score
−0.15 −0.10 −0.05 0.00
Density
200 175 150 125 100 75 50 25

SnapFISH-Impute
Pearson: r = 0.789
Spearman: ρ = 0.742
SnapFISH-Impute Imputed Insulation Score
0.02 0.00 −0.02 −0.04 −0.06 −0.08 −0.10
Original Insulation Score
−0.15 −0.10 −0.05 0.00
Density
225 200 175 150 125 100 75 50 25

Cubic
Pearson: r = 0.587
Spearman: ρ = 0.802
Cubic Insulation Score
0.00 −0.05 −0.10 −0.15 −0.20 −0.25
Original Insulation Score
−0.15 −0.10 −0.05 0.00
Density
180 160 140 120 100 80 60 40 20

Diffusion
Pearson: r = 0.808
Spearman: ρ = 0.792
Diffusion Insulation Score
0.00 −0.02 −0.04 −0.06 −0.08
Original Insulation Score
−0.15 −0.10 −0.05 0.00
Density
300 250 200 150 100 50

ImputeHiFI
Pearson: r = 0.646
Spearman: ρ = 0.651
ImputeHiFI impute Insulation Score
0.02 0.00 −0.02 −0.04 −0.06
Original Insulation Score
−0.15 −0.10 −0.05 0.00
Density
300 250 200 150 100 50

linear
Pearson: r = 0.637
Spearman: ρ = 0.792
linear Imputed Insulation Score
0.00 −0.05 −0.10 −0.15 −0.20 −0.25
Original Insulation Score
−0.15 −0.10 −0.05 0.00
Density
180 160 140 120 100 80 60 40 20

Nearst
Pearson: r = 0.425
Spearman: ρ = 0.427
Nearst Insulation Score
0.0 −0.2 −0.4 −0.6 −0.8
Original Insulation Score
−0.15 −0.10 −0.05 0.00
Density
10 8 6 4 2

**Supplementary Figure S42. Quantitative benchmarking of TAD-level insulation score correlation. a,** Insulation score consistency across reconstruction methods: Density scatter plots evaluating the reconstruction fidelity of topological domain insulation profiles across seven frameworks (FISHi-C, SnapFISH-Impute, Cubic, Diffusion, ImputeHiFI, Linear, and Nearest) against the Original reference standard. Each panel provides the calculated Pearson and Spearman correlation coefficients alongside a dashed diagonal identity line, measuring the framework's capability to preserve the native continuous insulation landscape crucial for stable TAD boundary determination.

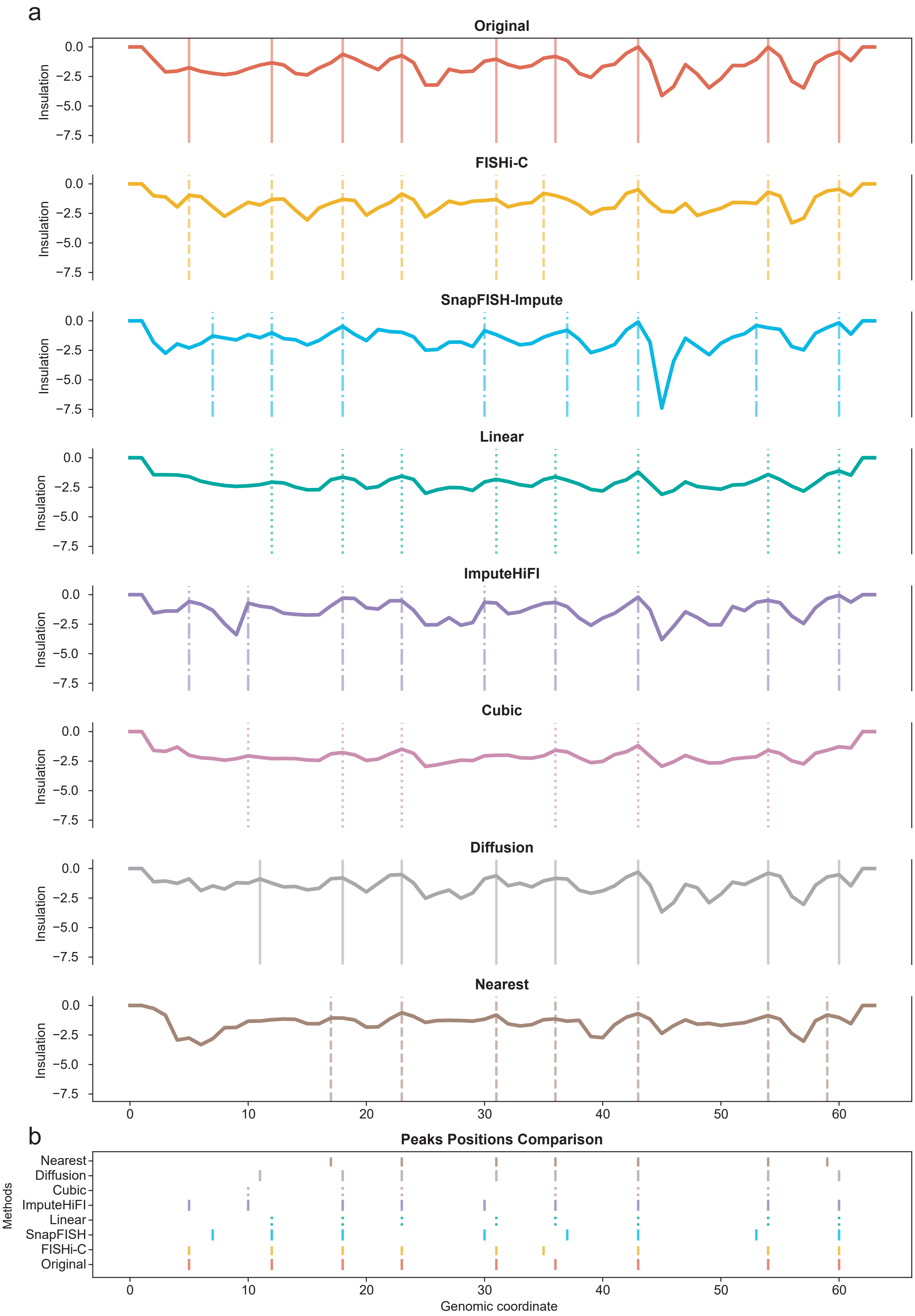

a
Original
Insulation
0.0
−2.5
−5.0
−7.5
FISHi-C
Insulation
0.0
−2.5
−5.0
−7.5
SnapFISH-Impute
Insulation
0.0
−2.5
−5.0
−7.5
Linear
Insulation
0.0
−2.5
−5.0
−7.5
ImputeHiFI
Insulation
0.0
−2.5
−5.0
−7.5
Cubic
Insulation
0.0
−2.5
−5.0
−7.5
Diffusion
Insulation
0.0
−2.5
−5.0
−7.5
Nearest
Insulation
0.0
−2.5
−5.0
−7.5
0 10 20 30 40 50 60
b
Peaks Positions Comparison
Methods
Nearest
Diffusion
Cubic
ImputeHiFI
Linear
SnapFISH
FISHi-C
Original
0 10 20 30 40 50 60
Genomic coordinate

**Supplementary Figure S43. Alignment of predicted TAD boundary positions and insulation score peaks. a,** Continuous insulation tracks and topological boundary detection: Line profiles tracking the localized insulation score signals generated across eight independent configurations: Original, FISHi-C, SnapFISH-Impute, Linear interpolation, ImputeHiFI, Cubic interpolation, Diffusion, and Nearest interpolation. Vertical dashed indicator lines across the panels represent the specific topological boundaries (valleys/peaks) called by the respective frameworks. **b,** Peaks positions comparison matrix: Summary alignment track tracking the genomic coordinates of detected boundary peaks across all evaluated algorithms benchmarked against the original reference baseline (Ori). This comparative alignment demonstrates FISHi-C’s capacity to preserve native domain transitions with minimal spatial displacement or artifactual false positives.

a

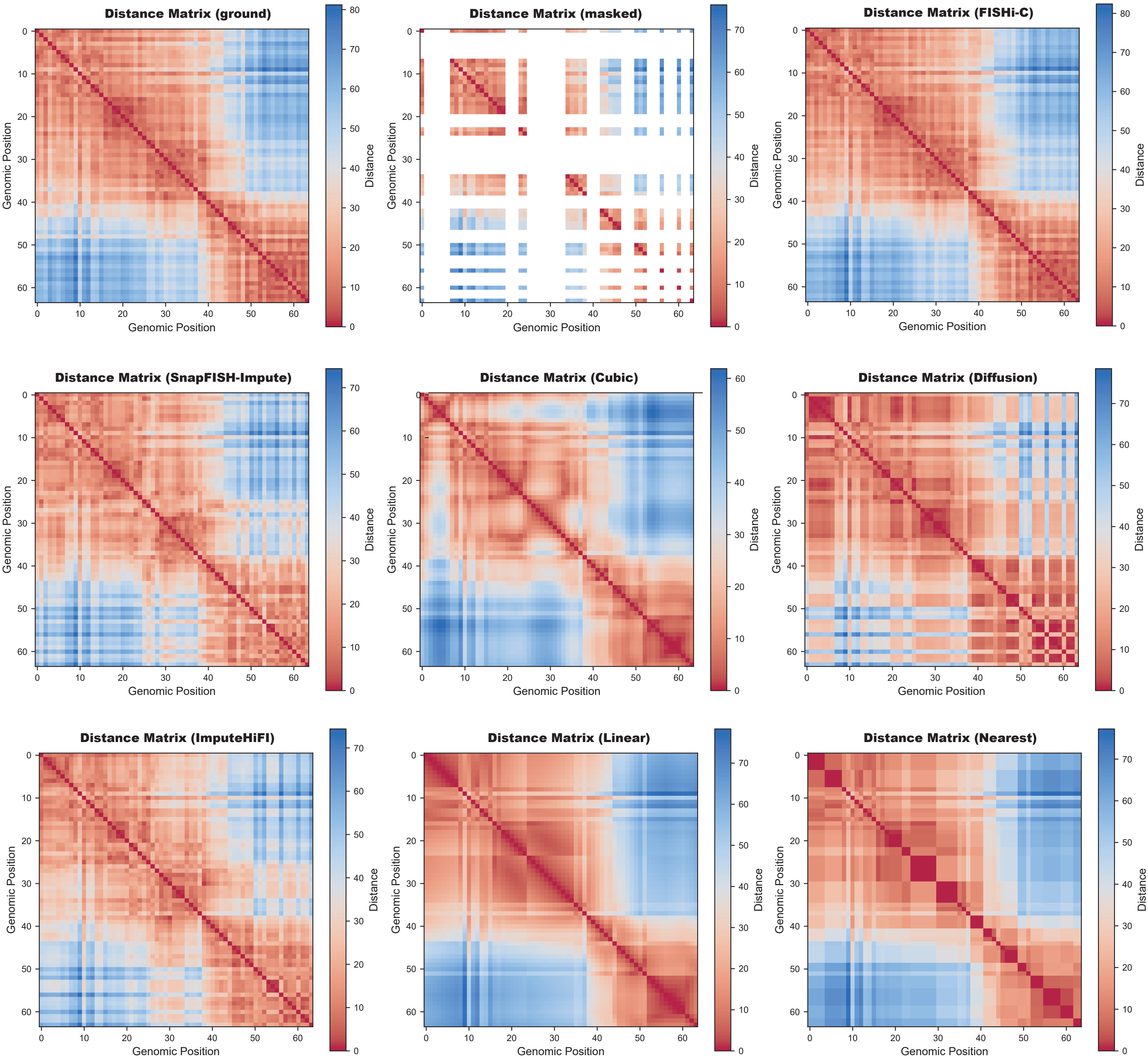


Distance Matrix (ground)
Genomic Position
Genomic Position
0 10 20 30 40 50 60
0 10 20 30 40 50 60
Distance
0 10 20 30 40 50 60 70 80

Distance Matrix (masked)
Genomic Position
Genomic Position
0 10 20 30 40 50 60
0 10 20 30 40 50 60
Distance
0 10 20 30 40 50 60 70

Distance Matrix (FISHi-C)
Genomic Position
Genomic Position
0 10 20 30 40 50 60
0 10 20 30 40 50 60
Distance
0 10 20 30 40 50 60 70 80

Distance Matrix (SnapFISH-Impute)
Genomic Position
Genomic Position
0 10 20 30 40 50 60
0 10 20 30 40 50 60
Distance
0 10 20 30 40 50 60 70

Distance Matrix (Cubic)
Genomic Position
Genomic Position
0 10 20 30 40 50 60
0 10 20 30 40 50 60
Distance
0 10 20 30 40 50 60

Distance Matrix (Diffusion)
Genomic Position
Genomic Position
0 10 20 30 40 50 60
0 10 20 30 40 50 60
Distance
0 10 20 30 40 50 60 70

Distance Matrix (ImputeHiFI)
Genomic Position
Genomic Position
0 10 20 30 40 50 60
0 10 20 30 40 50 60
Distance
0 10 20 30 40 50 60 70

Distance Matrix (Linear)
Genomic Position
Genomic Position
0 10 20 30 40 50 60
0 10 20 30 40 50 60
Distance
0 10 20 30 40 50 60 70

Distance Matrix (Nearest)
Genomic Position
Genomic Position
0 10 20 30 40 50 60
0 10 20 30 40 50 60
Distance
0 10 20 30 40 50 60 70

**Supplementary Figure S44. Visual evaluation of single-cell spatial distance matrix reconstruction. a,** Single-cell distance matrix recovery under sparse operational masking: Side-by-side heatmap comparison tracking the structural reconstruction of localized genomic distance matrices within an individual representative cell. Algorithmic completion fidelity is systematically benchmarked across nine structural configurations: Ground Truth (Distance Matrix ground), the highly degraded/masked input matrix (Distance Matrix masked), FISHi-C, SnapFISH-Impute, Cubic interpolation, Diffusion, ImputeHiFI, Linear interpolation, and Nearest interpolation. The matrix plots illustrate FISHi-C's capacity to restore continuous physical distances and fine-scale single-cell topological transitions without introducing blocky artifacts or oversmoothed geometric domains.

a

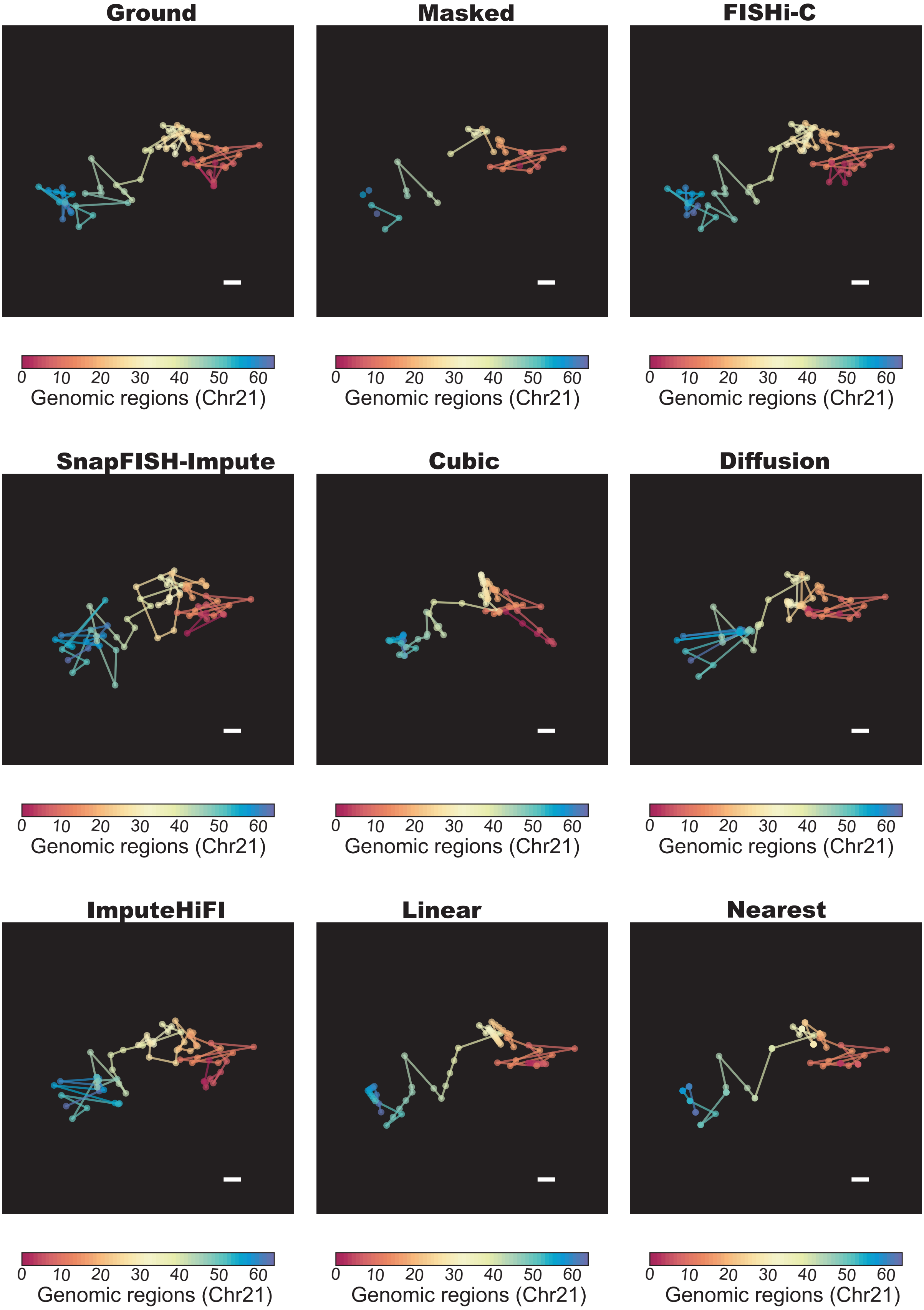

Ground
0 10 20 30 40 50 60
Genomic regions (Chr21)
Masked
0 10 20 30 40 50 60
Genomic regions (Chr21)
FISHi-C
0 10 20 30 40 50 60
Genomic regions (Chr21)
SnapFISH-Impute
0 10 20 30 40 50 60
Genomic regions (Chr21)
Cubic
0 10 20 30 40 50 60
Genomic regions (Chr21)
Diffusion
0 10 20 30 40 50 60
Genomic regions (Chr21)
ImputeHiFI
0 10 20 30 40 50 60
Genomic regions (Chr21)
Linear
0 10 20 30 40 50 60
Genomic regions (Chr21)
Nearest
0 10 20 30 40 50 60
Genomic regions (Chr21)

**Supplementary Figure S45. Visual comparison of single-cell 3D spatial chromatin folding trajectories. a,** Single-cell 3D trajectory reconstruction across imputation frameworks: Representative 3D spatial folding pathways mapping the physical coordinate structures of Chromosome 21 reconstructed within an individual cell. The performance in recovering global geometric topology is compared across nine distinct states: Ground Truth (Ground), the unobserved degraded entry configuration (Masked), FISHi-C, SnapFISH-Impute, Cubic interpolation, Diffusion, ImputeHiFI, Linear interpolation, and Nearest interpolation. Points and segments are color-coded continuously according to their linear genomic position to trace the chain trajectory. Scale bars are shown in white at the bottom right of each panel.

a

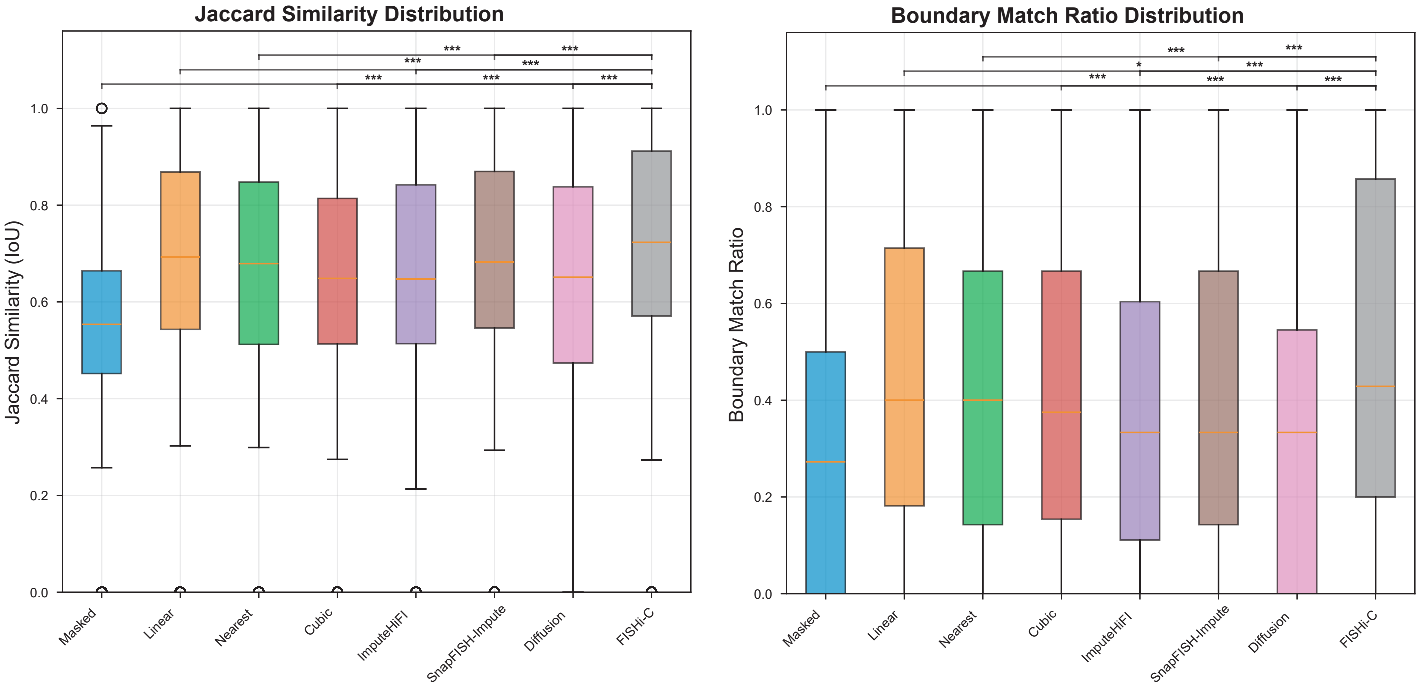

Jaccard Similarity Distribution
Jaccard Similarity (IoU)
1.0
0.8
0.6
0.4
0.2
0.0
***
***
***
***
***
***
***
Masked
Linear
Nearest
Cubic
ImputeHiFI
SnapFISH-Impute
Diffusion
FISHi-C
Boundary Match Ratio Distribution
Boundary Match Ratio
1.0
0.8
0.6
0.4
0.2
0.0
***
***
*
***
***
***
***
Masked
Linear
Nearest
Cubic
ImputeHiFI
SnapFISH-Impute
Diffusion
FISHi-C

**Supplementary Figure S46. Robustness of TAD boundaries under 50% random locus masking. a,** Jaccard similarity and boundary match ratio profiles: Quantitative evaluation of the architectural recovery and boundary stability using the FISHNet framework. Left: Inter-cell distribution of Jaccard similarity for identified TADs across eight configurations (Masked, Linear, Nearest, Cubic, ImputeHiFI, SnapFISH-Impute, Diffusion, and FISHi-C) relative to the unmasked baseline. Right: Distribution of exact boundary match ratios across the corresponding methods. Statistical significance is indicated by horizontal brackets (*$p < 0.05$, ***$p < 0.001$).

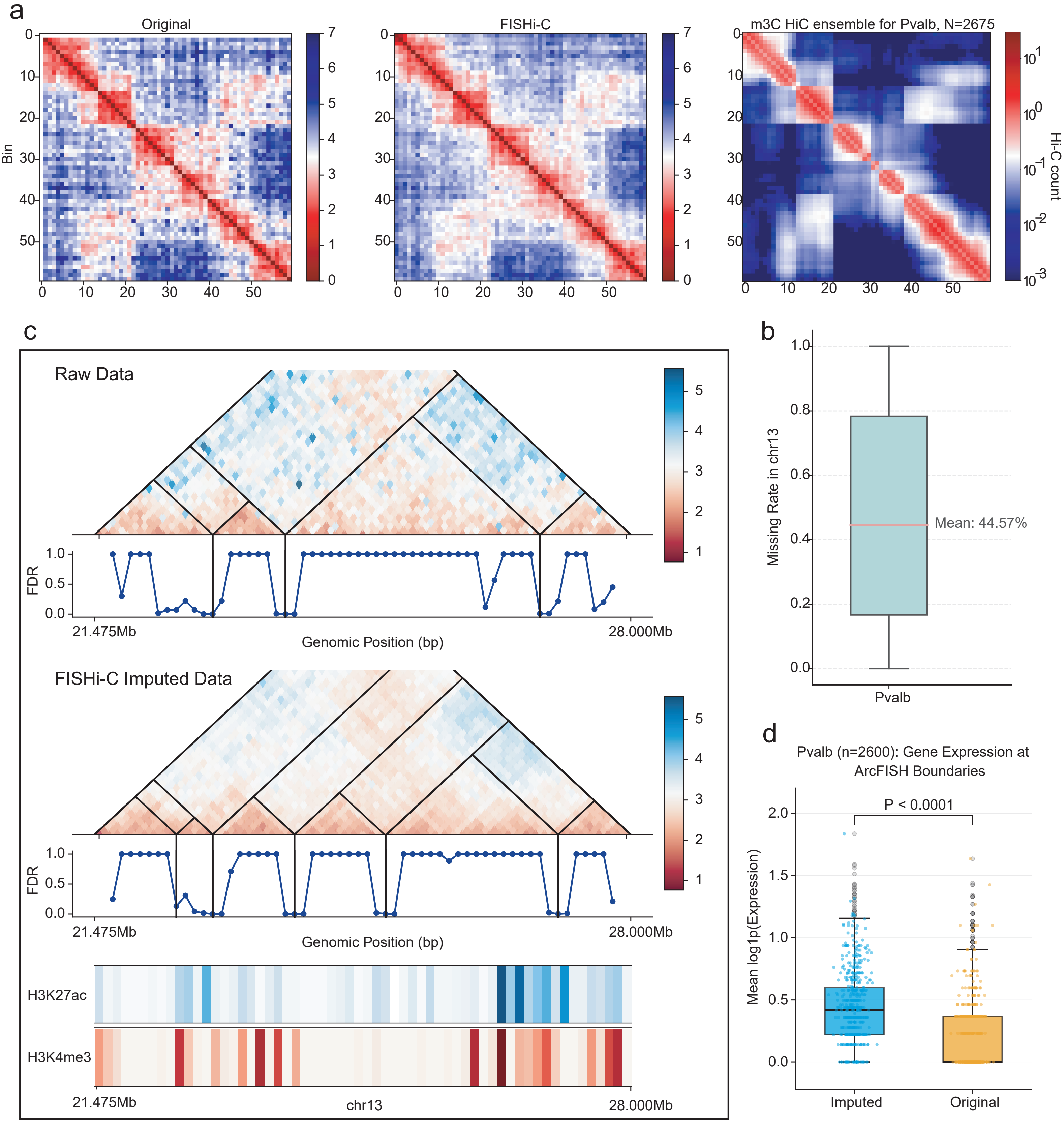


a
Original
Bin
0 10 20 30 40 50
0 10 20 30 40 50
7 6 5 4 3 2 1 0
FISHi-C
0 10 20 30 40 50
0 10 20 30 40 50
7 6 5 4 3 2 1 0
m3C HiC ensemble for Pvalb, N=2675
0 10 20 30 40 50
0 10 20 30 40 50
$10^1$ $10^0$ $10^{-1}$ $10^{-2}$ $10^{-3}$
Hi-C count
b
Missing Rate in chr13
1.0 0.8 0.6 0.4 0.2 0.0
Mean: 44.57%
Pvalb
c
Raw Data
5 4 3 2 1
FDR
1.0 0.5 0.0
21.475Mb
28.000Mb
Genomic Position (bp)
FISHi-C Imputed Data
5 4 3 2 1
FDR
1.0 0.5 0.0
21.475Mb
28.000Mb
Genomic Position (bp)
H3K27ac
H3K4me3
21.475Mb
chr13
28.000Mb
d
Pvalb (n=2600): Gene Expression at ArcFISH Boundaries
P < 0.0001
Mean log1p(Expression)
2.0 1.5 1.0 0.5 0.0
Imputed
Original

**Supplementary Figure S47. FISHi-C reconstruction of chromatin domains in a mouse brain spatial genomics dataset with inherent probe dropout. a,** Comparison of spatial distance heatmaps for the Original and FISHi-C-imputed data alongside the orthogonal m3C Hi-C ensemble contact matrix for the Pvalb cell subpopulation (N=2675). The imputed data exhibits structural concordance with the scHi-C profile. **b,** Boxplot illustrating the distribution of the probe missing rate on chromosome 13 for the Pvalb cell subpopulation, highlighting an average dropout rate of 44.57%. **c,** TAD boundary detection and multi-omics integration. The top and middle panels show the chromatin domains and corresponding FDR scores for boundary detection in the Raw Data and FISHi-C Imputed Data, respectively, demonstrating the detection of additional TAD boundaries post-imputation. The bottom panel aligns these regions with active histone modification tracks (H3K27ac and H3K4me3), showing the colocalization of recovered boundaries with functional epigenetic identities. **d,** Boxplot comparing the mean log1p(Expression) of genes located at FISHi-C imputed boundaries versus original ArcFISH boundaries. Genes at the imputed boundaries exhibit significantly higher expression levels ($P < 0.0001$), validating their biological relevance.

a

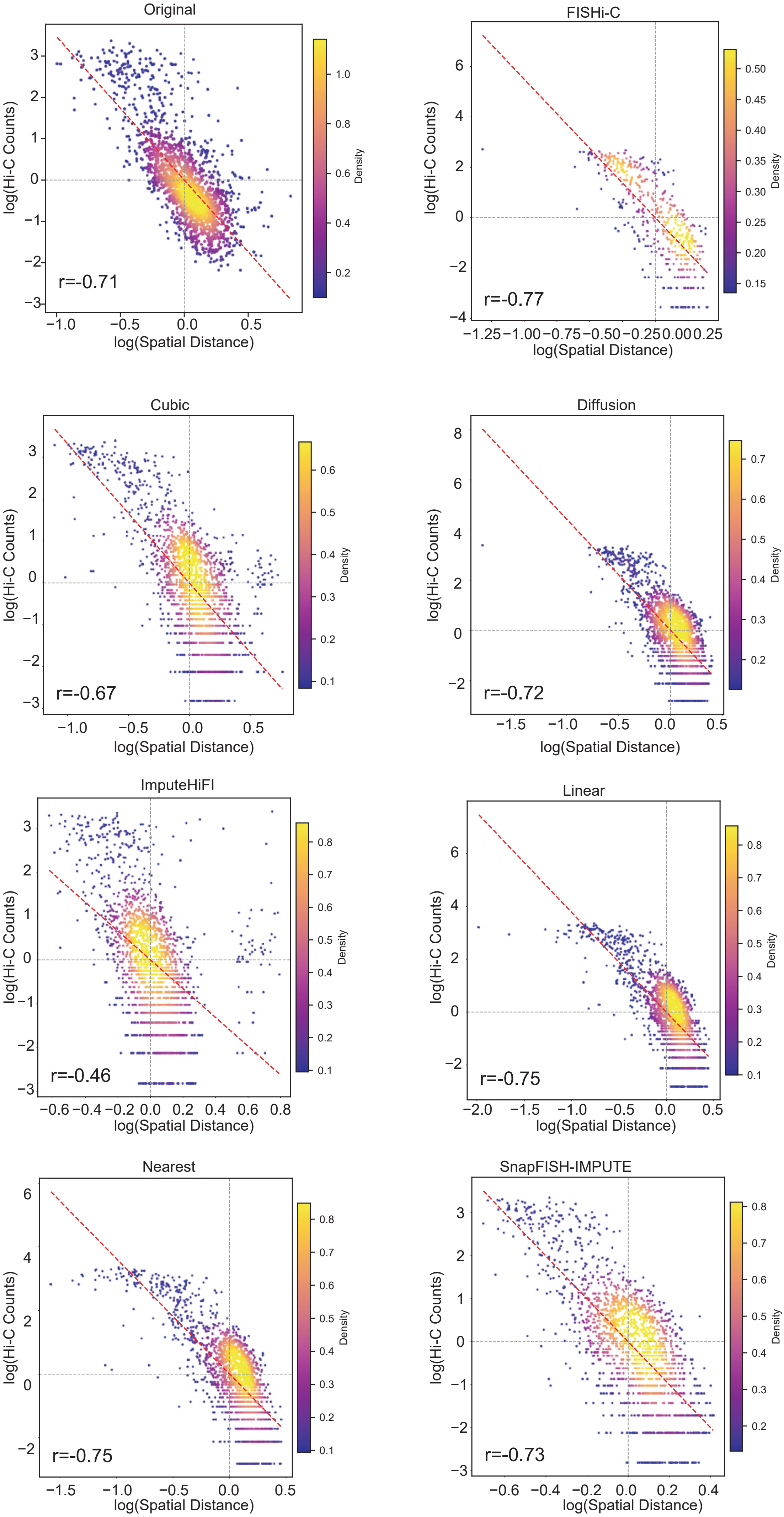

Original
log(Hi-C Counts)
3
2
1
0
−1
−2
−3
−1.0 −0.5 0.0 0.5
log(Spatial Distance)
r=-0.71
Density
1.0
0.8
0.6
0.4
0.2
FISHi-C
log(Hi-C Counts)
6
4
2
0
−2
−4
−1.25 −1.00 −0.75 −0.50 −0.25 0.00 0.25
log(Spatial Distance)
r=-0.77
Density
0.50
0.45
0.40
0.35
0.30
0.25
0.20
0.15
Cubic
log(Hi-C Counts)
3
2
1
0
−1
−2
−3
−1.0 −0.5 0.0 0.5
log(Spatial Distance)
r=-0.67
Density
0.6
0.5
0.4
0.3
0.2
0.1
Diffusion
log(Hi-C Counts)
8
6
4
2
0
−2
−1.5 −1.0 −0.5 0.0 0.5
log(Spatial Distance)
r=-0.72
Density
0.7
0.6
0.5
0.4
0.3
0.2
ImputeHiFI
log(Hi-C Counts)
3
2
1
0
−1
−2
−3
−0.6 −0.4 −0.2 0.0 0.2 0.4 0.6 0.8
log(Spatial Distance)
r=-0.46
Density
0.8
0.7
0.6
0.5
0.4
0.3
0.2
0.1
Linear
log(Hi-C Counts)
6
4
2
0
−2
−2.0 −1.5 −1.0 −0.5 0.0 0.5
log(Spatial Distance)
r=-0.75
Density
0.8
0.7
0.6
0.5
0.4
0.3
0.2
0.1
Nearest
log(Hi-C Counts)
6
4
2
0
−2
−1.5 −1.0 −0.5 0.0 0.5
log(Spatial Distance)
r=-0.75
Density
0.8
0.7
0.6
0.5
0.4
0.3
0.2
0.1
SnapFISH-IMPUTE
log(Hi-C Counts)
3
2
1
0
−1
−2
−3
−0.6 −0.4 −0.2 0.0 0.2 0.4
log(Spatial Distance)
r=-0.73
Density
0.8
0.7
0.6
0.5
0.4
0.3
0.2

**Supplementary Figure S48. Enhanced concordance of FISHi-C imputations with orthogonal scHi-C profiles. a,** 2D density scatter plots evaluating the correlation between log-transformed spatial distances and log-transformed Hi-C counts. The panels compare the Original data, FISHi-C, and six alternative imputation methods (Cubic, Diffusion, ImputeHiFI, Linear, Nearest, and SnapFISH-IMPUTE). FISHi-C demonstrates the highest negative correlation ($r = -0.77$), underscoring its superior capacity to faithfully reconstruct chromatin architecture and its broad generalizability compared to other baseline methods.

a

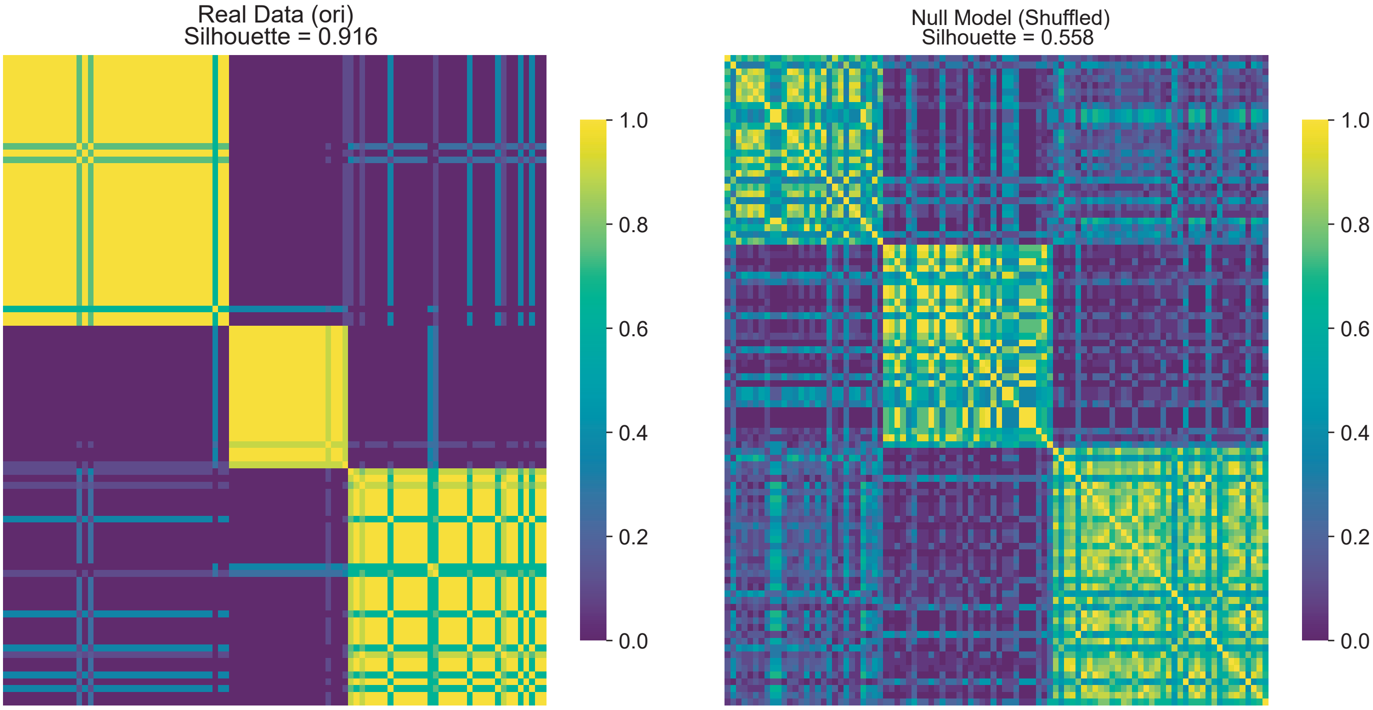

Real Data (ori)
Silhouette = 0.916
1.0
0.8
0.6
0.4
0.2
0.0
Null Model (Shuffled)
Silhouette = 0.558
1.0
0.8
0.6
0.4
0.2
0.0


b

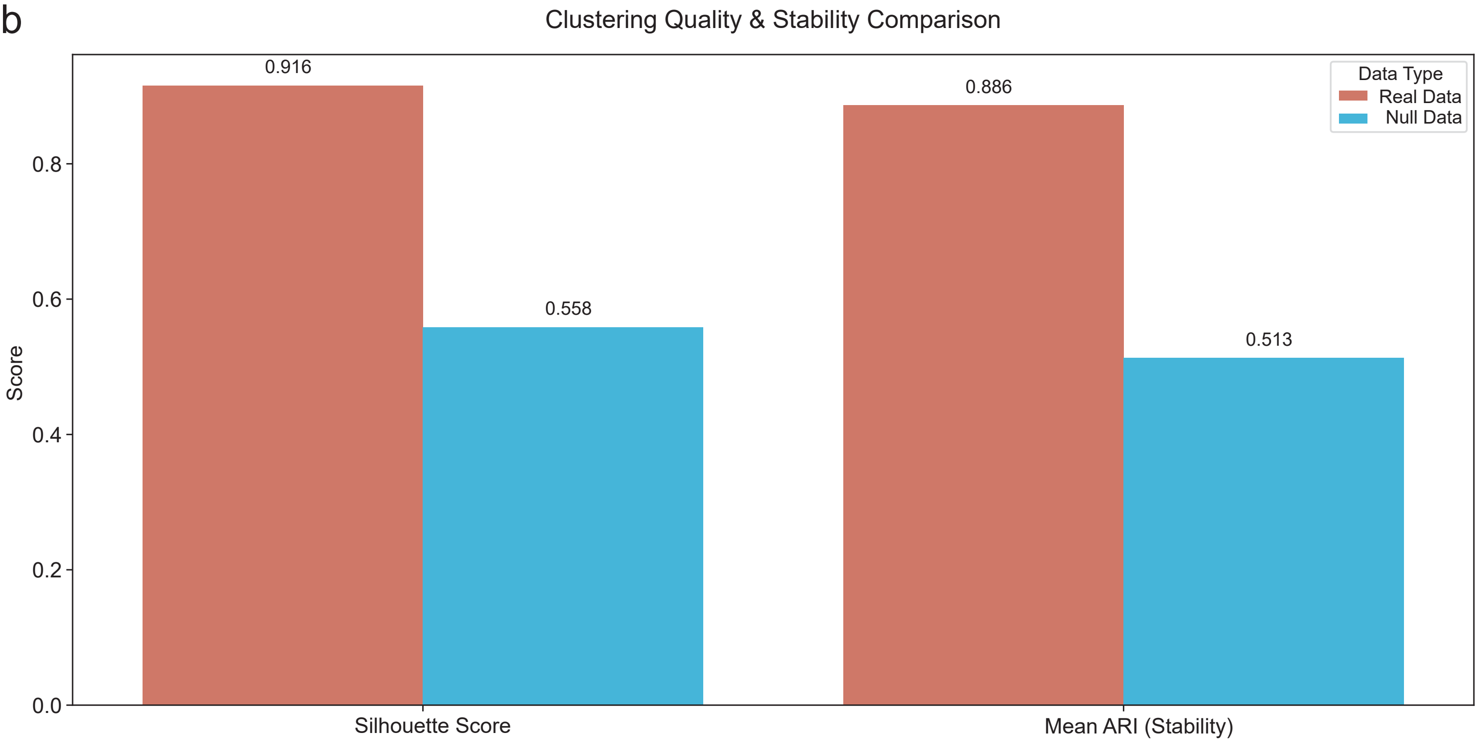

Clustering Quality & Stability Comparison
Score
0.8
0.6
0.4
0.2
0.0
0.916
0.558
0.886
0.513
Silhouette Score
Mean ARI (Stability)
Data Type
Real Data
Null Data

**Supplementary Figure S49. Validation of intercellular clustering quality and structural stability. a,** Consensus clustering matrices of single-cell spatial architectures: Heatmaps profiling the consensus matrix values (scaled from 0.0 to 1.0) derived from unsupervised clustering of GM12878 cells ($n = 96$) within the chr5: 15.86–18.42 Mb region. The original structural matrix (Real Data, Silhouette = 0.916; left) partitions the cellular population into three highly discrete spatial interaction blocks, whereas the randomized baseline matrix (Null Model, Silhouette = 0.558; right) exhibits disrupted modularity. **b,** Evaluation of clustering quality and topological assignment stability: Bar chart benchmarking the Silhouette Score and Mean Adjusted Rand Index (ARI) between the biological configuration (Real Data) and the randomized control (Null Data). Higher values in the real dataset validate that the resolved single-cell chromatin folding subpopulations reflect true biological heterogeneity rather than algorithmic stochasticity.

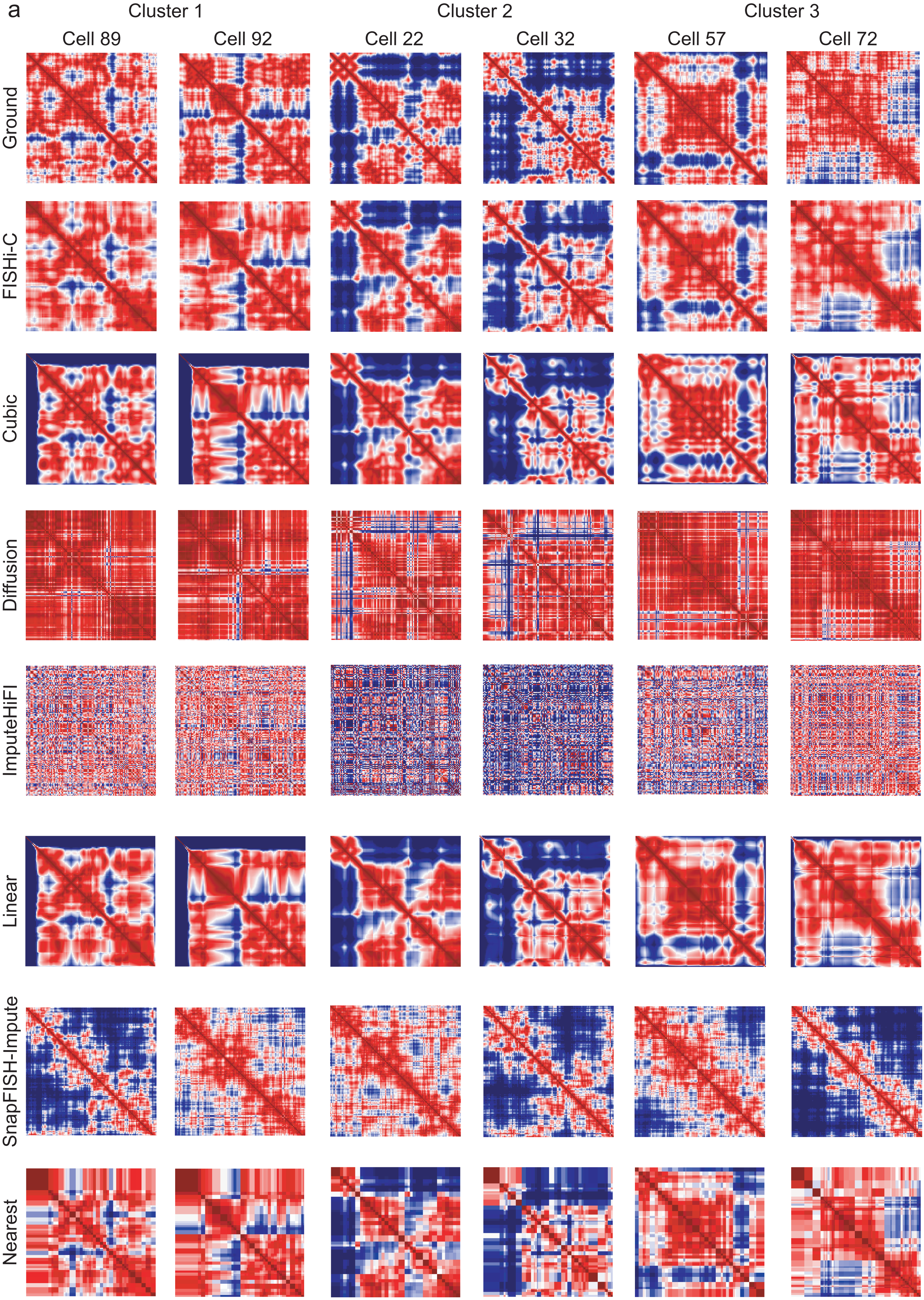

a
Cluster 1
Cluster 2
Cluster 3
Cell 89
Cell 92
Cell 22
Cell 32
Cell 57
Cell 72
Ground
FISHi-C
Cubic
Diffusion
ImputeHiFI
Linear
SnapFISH-Impute
Nearest

**Supplementary Figure S50. Single-cell distance matrix reconstruction across distinct structural clusters**. **a,** Visual evaluation of cluster-specific single-cell matrix recovery: Heatmap matrix comparison profiling the reconstruction fidelity of distance maps across representative single cells (Cell 89 and Cell 92 for Cluster 1; Cell 22 and Cell 32 for Cluster 2; Cell 57 and Cell 72 for Cluster 3) under a 50% simulated probe dropout regime. Performance is evaluated across eight distinct algorithmic tracks arranged row-wise against the ground-truth target: Ground, FISHi-C, Cubic interpolation, Diffusion, ImputeHiFI, Linear interpolation, SnapFISH-Impute, and Nearest interpolation. The comparative layout underscores FISHi-C's capacity to preserve cell-specific conformational variations and distinct domain interaction patterns without introducing blocky distortions or uniform blurring.

a

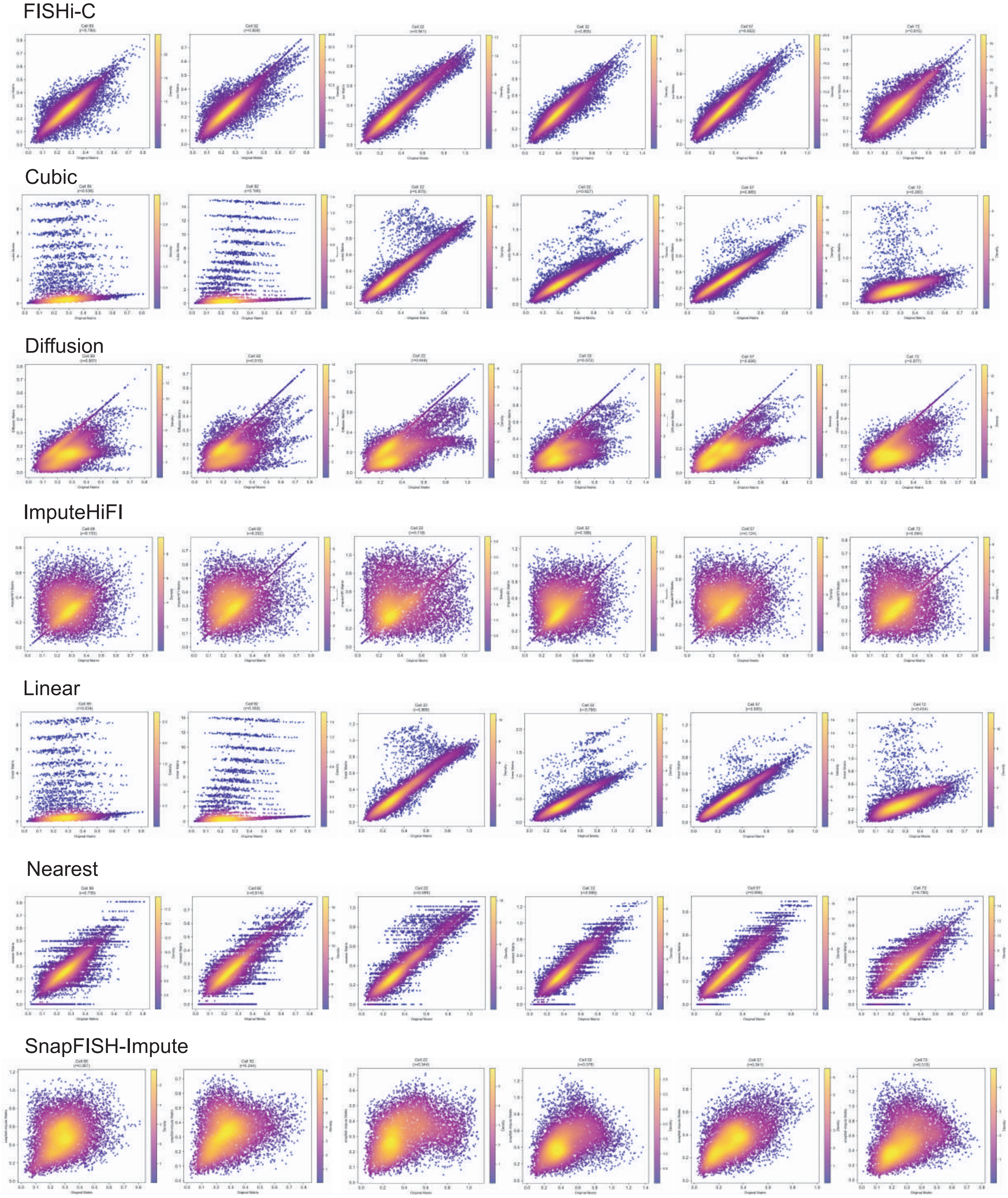

FISHi-C
Cell 22
Cell 32
Cell 57
Cell 72
Original Matrix
Density
Cubic
Diffusion
Diffusion Matrix
ImputeHiFI
ImputeHiFI Matrix
Linear
Nearest
SnapFISH-Impute

**Supplementary Figure S51. Quantitative correlation analysis of single-cell distance matrix reconstruction. a,** Pairwise distance correlation plots for cluster-specific single cells: Density scatter plots evaluating the quantitative reconstruction accuracy of distance values across representative individual cells (from left to right: Cell 89 and Cell 92 for Cluster 1; Cell 22 and Cell 32 for Cluster 2; Cell 57 and Cell 72 for Cluster 3) under a 50% simulated probe dropout regime. The performance is stratified row-wise across seven imputation frameworks: FISHi-C, Cubic interpolation, Diffusion, ImputeHiFI, Linear interpolation, Nearest interpolation, and SnapFISH-Impute. Each scatter plot maps the back-calculated distances against the native ground-truth entries, illustrating FISHi-C's superior capacity to maintain a tight linear alignment and high correlation consistency across distinct heterogenous configurations.

a

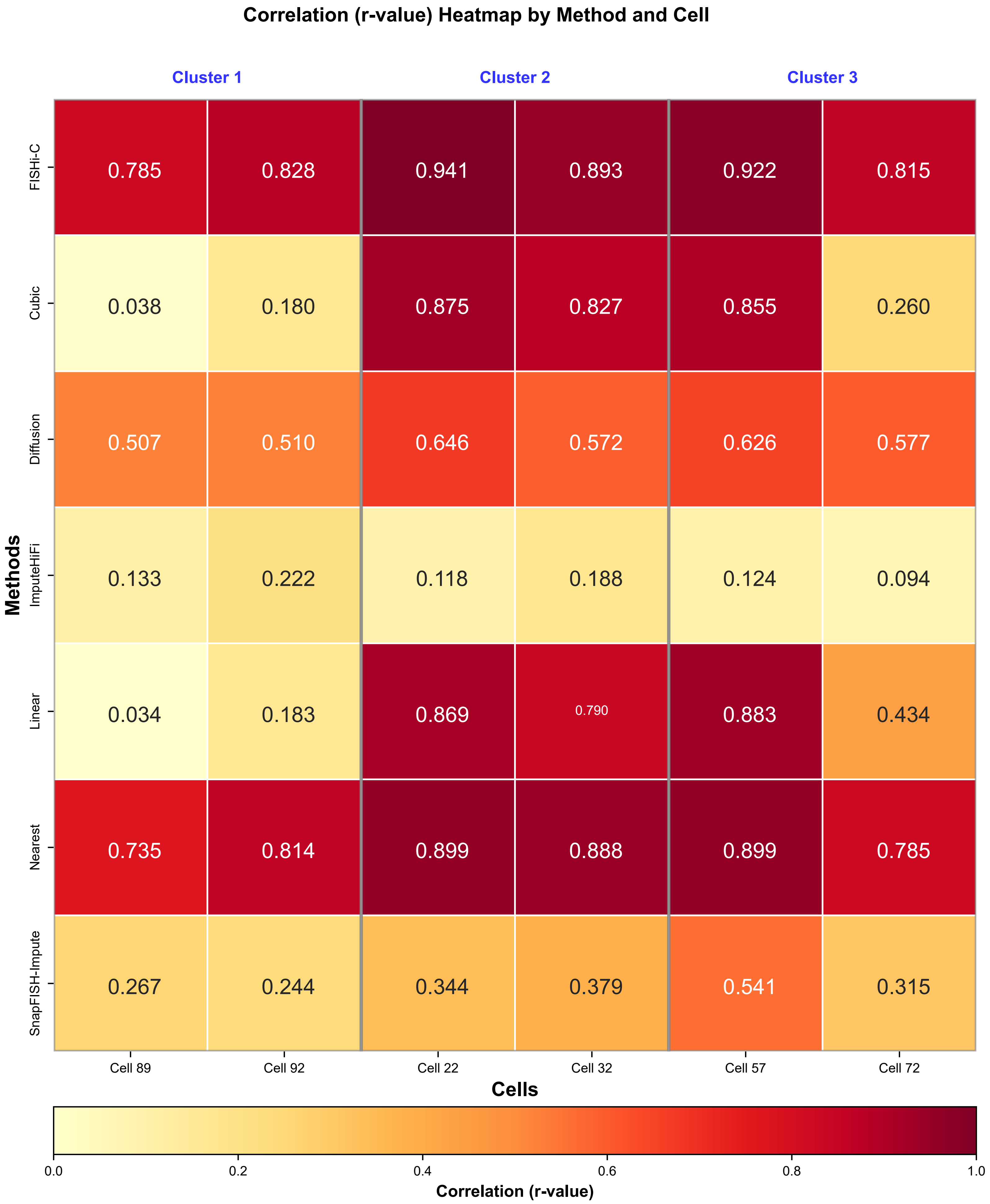

Correlation (r-value) Heatmap by Method and Cell
Cluster 1
Cluster 2
Cluster 3
Methods
FISHi-C 0.785 0.828 0.941 0.893 0.922 0.815
Cubic 0.038 0.180 0.875 0.827 0.855 0.260
Diffusion 0.507 0.510 0.646 0.572 0.626 0.577
ImputeHiFi 0.133 0.222 0.118 0.188 0.124 0.094
Linear 0.034 0.183 0.869 0.790 0.883 0.434
Nearest 0.735 0.814 0.899 0.888 0.899 0.785
SnapFISH-Impute 0.267 0.244 0.344 0.379 0.541 0.315
Cell 89 Cell 92 Cell 22 Cell 32 Cell 57 Cell 72
Cells
0.0 0.2 0.4 0.6 0.8 1.0
Correlation (r-value)

**Supplementary Figure S52. Quantitative summary matrix of single-cell reconstruction correlations across clusters. a,** Pairwise reconstruction correlation heatmap across methods and subpopulation cells: Integrated summary matrix profiling the exact Pearson correlation coefficients for distance matrix completion under a 50% simulated probe dropout regime. Performance metrics are cross-indexed row-wise by seven benchmarking frameworks (FISHi-C, Cubic, Diffusion, ImputeHiFI, Linear, Nearest, and SnapFISH-Impute) and column-wise across the selected prototypical individual cells partitioned into their respective subpopulation states (Cluster 1: Cell 89, Cell 92; Cluster 2: Cell 22, Cell 32; Cluster 3: Cell 57, Cell 72).

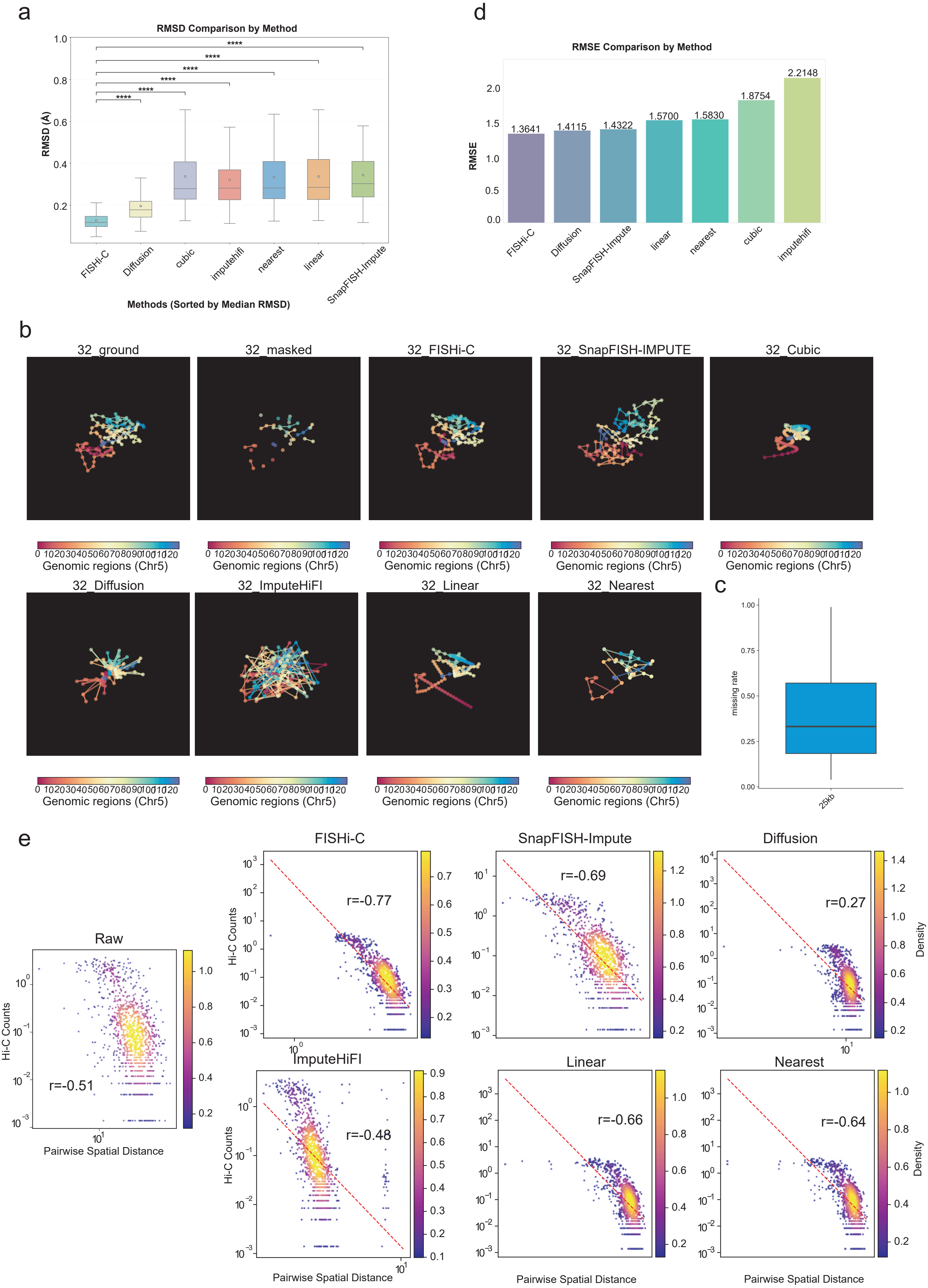

a
RMSD Comparison by Method
RMSD (Å)
1.0
0.8
0.6
0.4
0.2
****
****
****
****
****
****
FISHi-C
Diffusion
cubic
imputehifi
nearest
linear
SnapFISH-Impute
Methods (Sorted by Median RMSD)
d
RMSE Comparison by Method
RMSE
2.0
1.5
1.0
0.5
0.0
1.3641
1.4115
1.4322
1.5700
1.5830
1.8754
2.2148
FISHi-C
Diffusion
SnapFISH-Impute
linear
nearest
cubic
imputehifi
b
32_ground
0 10 20 30 40 50 60 70 80 90 100 110 120
Genomic regions (Chr5)
32_masked
0 10 20 30 40 50 60 70 80 90 100 110 120
Genomic regions (Chr5)
32_FISHi-C
0 10 20 30 40 50 60 70 80 90 100 110 120
Genomic regions (Chr5)
32_SnapFISH-IMPUTE
0 10 20 30 40 50 60 70 80 90 100 110 120
Genomic regions (Chr5)
32_Cubic
0 10 20 30 40 50 60 70 80 90 100 110 120
Genomic regions (Chr5)
32_Diffusion
0 10 20 30 40 50 60 70 80 90 100 110 120
Genomic regions (Chr5)
32_ImputeHiFI
0 10 20 30 40 50 60 70 80 90 100 110 120
Genomic regions (Chr5)
32_Linear
0 10 20 30 40 50 60 70 80 90 100 110 120
Genomic regions (Chr5)
32_Nearest
0 10 20 30 40 50 60 70 80 90 100 110 120
Genomic regions (Chr5)
c
missing rate
1.00
0.75
0.50
0.25
0.00
25kb
e
Raw
r=-0.51
Hi-C Counts
$10^0$ $10^{-1}$ $10^{-2}$ $10^{-3}$
$10^1$
Pairwise Spatial Distance
1.0 0.8 0.6 0.4 0.2
FISHi-C
r=-0.77
Hi-C Counts
$10^3$ $10^2$ $10^1$ $10^0$ $10^{-1}$ $10^{-2}$ $10^{-3}$
$10^0$
0.7 0.6 0.5 0.4 0.3 0.2
SnapFISH-Impute
r=-0.69
$10^1$ $10^0$ $10^{-1}$ $10^{-2}$ $10^{-3}$
1.2 1.0 0.8 0.6 0.4 0.2
Diffusion
r=0.27
$10^4$ $10^3$ $10^2$ $10^1$ $10^0$ $10^{-1}$ $10^{-2}$ $10^{-3}$
$10^1$
1.4 1.2 1.0 0.8 0.6 0.4 0.2
Density
ImputeHiFI
r=-0.48
Hi-C Counts
$10^0$ $10^{-1}$ $10^{-2}$ $10^{-3}$
$10^1$
Pairwise Spatial Distance
0.9 0.8 0.7 0.6 0.5 0.4 0.3 0.2 0.1
Linear
r=-0.66
$10^3$ $10^2$ $10^1$ $10^0$ $10^{-1}$ $10^{-2}$ $10^{-3}$
Pairwise Spatial Distance
1.0 0.8 0.6 0.4 0.2
Nearest
r=-0.64
$10^3$ $10^2$ $10^1$ $10^0$ $10^{-1}$ $10^{-2}$ $10^{-3}$
Pairwise Spatial Distance
1.0 0.8 0.6 0.4 0.2
Density

**Supplementary Figure S53. Quantitative coordinate validation, single-cell 3D trajectory reconstruction, and platform cross-validation. a,** Box plots profiling the structural coordinate-level reconstruction errors (RMSD, Å) across the 96-cell cohort under a 50% simulated probe dropout regime. Methods are sorted by median performance, with comparison brackets highlighting statistical significance level differences ($****\ p<0.0001$). **b,** Single-cell 3D trajectory reconstruction of a prototypical cell: Visual comparison of reconstructed 3D spatial folding pathways for a representative cell (Cell 32, Chromosome 5). The chain topologies from nine discrete structural states (ground, masked, FISHi-C, SnapFISH-IMPUTE, Cubic, Diffusion, ImputeHiFI, Linear, and Nearest) are color-coded continuously along the genomic axis. **c,** The box plot illustrates the extent of data missingness. **d,** Benchmark of ensemble matrix recovery on mouse cerebral cortex cells: Bar chart displaying the aggregate Root Mean Square Error (RMSE) between imputed and empirical reference ensemble distance matrices across 2,762 multiplexed DNA FISH cells, sorted from lowest to highest error rates. **e,** Cross-platform validation against orthogonal scHi-C features: Density scatter plots correlating back-calculated physical spatial distances against matched empirical scHi-C contact counts. Each panel displays the respective Pearson correlation coefficient (r), with the red dashed line mapping the negative power-law decay trend.

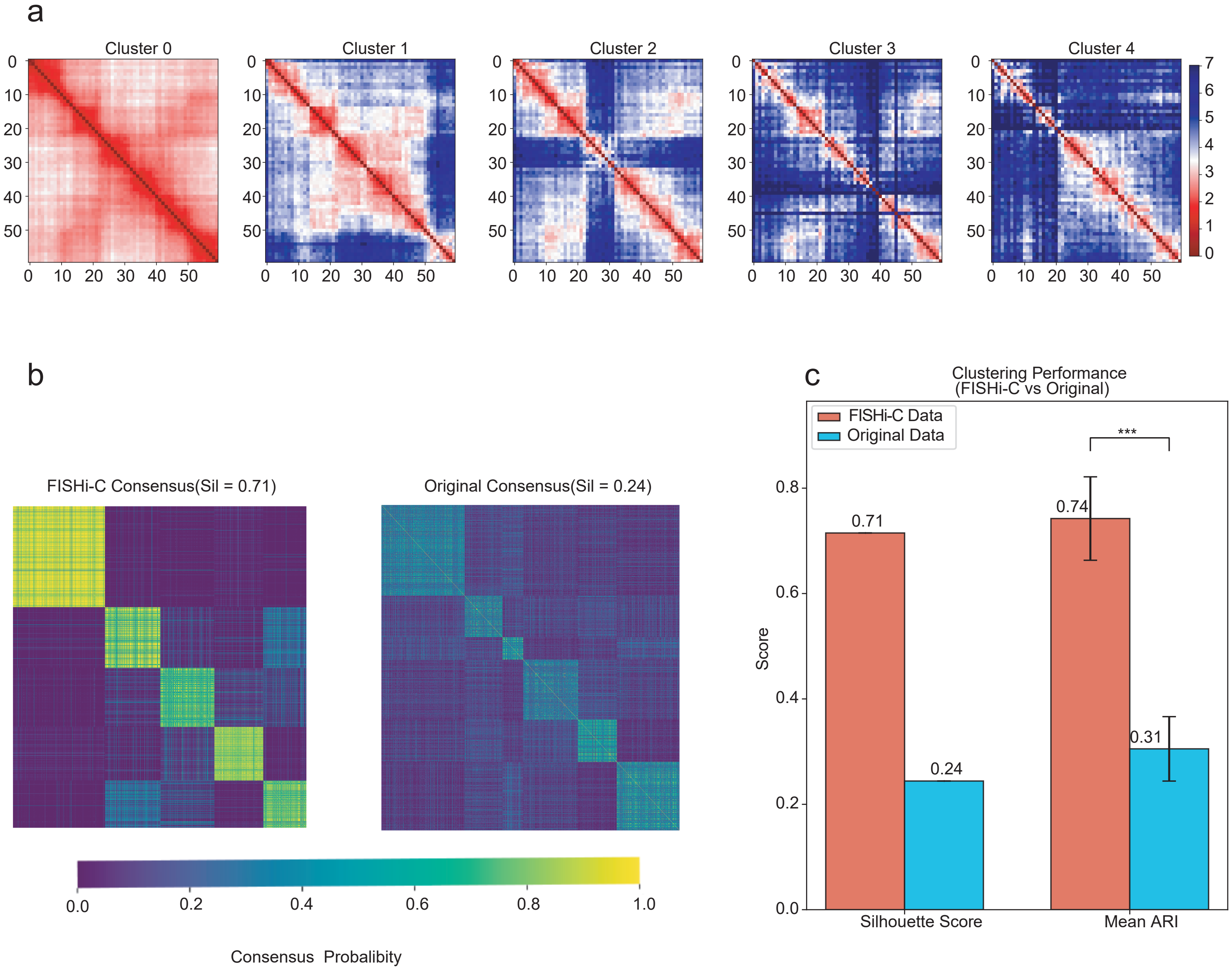

a
Cluster 0
0 10 20 30 40 50
0 10 20 30 40 50
Cluster 1
0 10 20 30 40 50
0 10 20 30 40 50
Cluster 2
0 10 20 30 40 50
0 10 20 30 40 50
Cluster 3
0 10 20 30 40 50
0 10 20 30 40 50
Cluster 4
0 10 20 30 40 50
0 10 20 30 40 50
7 6 5 4 3 2 1 0
b
FISHi-C Consensus(Sil = 0.71)
Original Consensus(Sil = 0.24)
0.0 0.2 0.4 0.6 0.8 1.0
Consensus Probalibity
c
Clustering Performance
(FISHi-C vs Original)
FISHi-C Data
Original Data
***
Score
0.8
0.6
0.4
0.2
0.0
0.71
0.24
0.74
0.31
Silhouette Score
Mean ARI

**Supplementary Figure S54. Resolution of single-cell chromatin conformational heterogeneity in the mouse cerebral cortex.** **a,** Representative spatial interaction signatures of resolved clusters: Heatmaps profiling the mean spatial distance configurations across the five conformationally distinct subpopulations (Cluster 0 to Cluster 4) identified from the mouse cerebral cortex dataset. Each cluster displays a unique structural fingerprint, ranging from uniform global relaxation to localized domain-biased partitioning. **b,** Consensus clustering probability matrices: Visual comparison of consensus matrices (scaled from 0.0 to 1.0) derived from unsupervised clustering of the imputation output (FISHi-C Consensus, Silhouette = 0.71; left) versus the raw uncompleted data (Original Consensus, Silhouette = 0.24; right). FISHi-C significantly enhances population modularity, partitioning the cells into five highly stable, discrete diagonal blocks. **c,** Quantitative benchmarking of single-cell clustering performance: Bar chart evaluating clustering stability and quality between FISHi-C completed structures (coral bars) and raw observations (cyan bars). Performance is measured via Silhouette Score and Mean Adjusted Rand Index (Mean ARI) ($***p < 0.001$), demonstrating that mitigating technical missingness uncovers robust cellular heterogeneity.

a

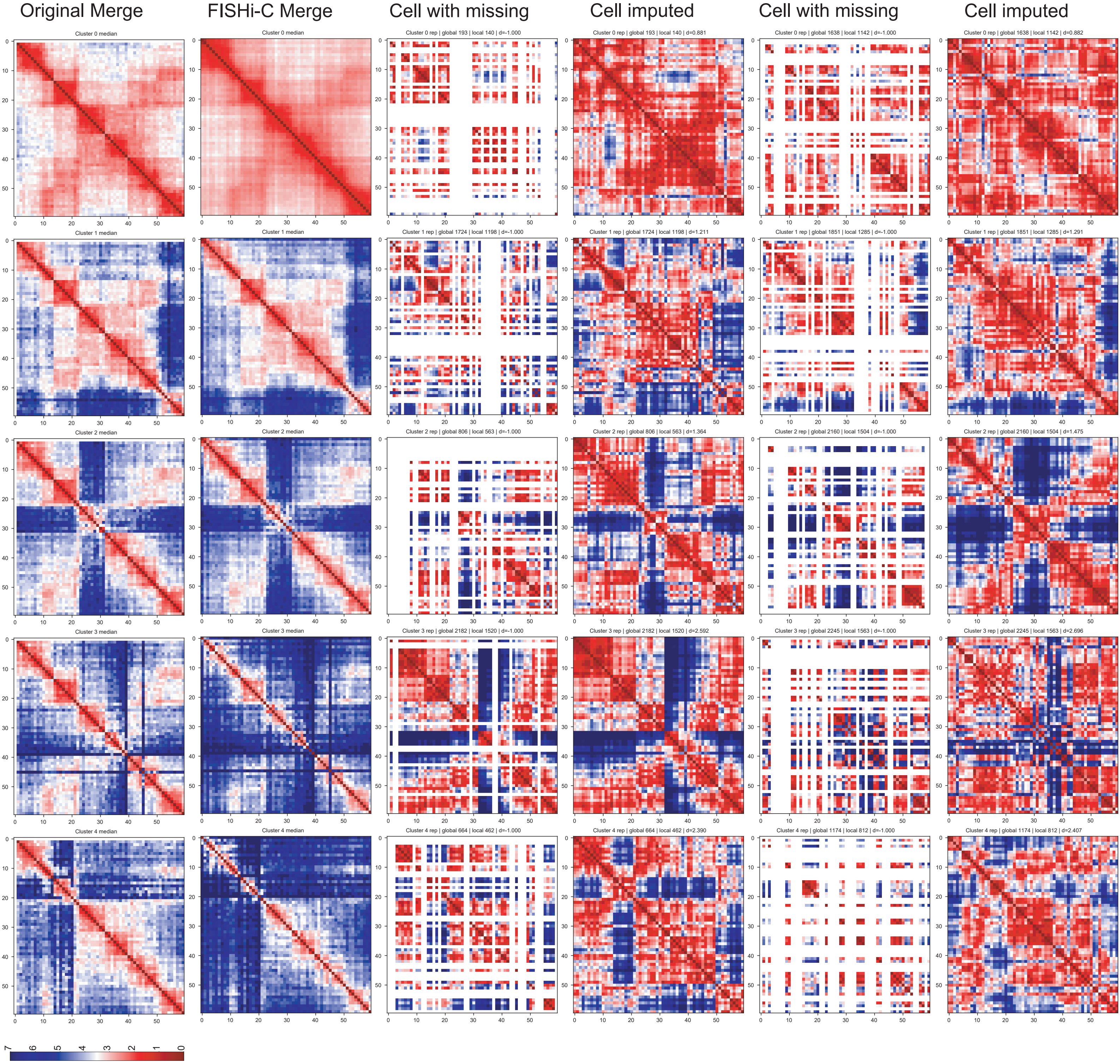

Original Merge
FISHi-C Merge
Cell with missing
Cell imputed
Cell with missing
Cell imputed
Cluster 0 median
Cluster 0 median
Cluster 0 rep | global 193 | local 140 | d=-1.000
Cluster 0 rep | global 193 | local 140 | d=0.881
Cluster 0 rep | global 1638 | local 1142 | d=-1.000
Cluster 0 rep | global 1638 | local 1142 | d=0.882
Cluster 1 median
Cluster 1 median
Cluster 1 rep | global 1724 | local 1198 | d=-1.000
Cluster 1 rep | global 1724 | local 1198 | d=1.211
Cluster 1 rep | global 1851 | local 1285 | d=-1.000
Cluster 1 rep | global 1851 | local 1285 | d=1.291
Cluster 2 median
Cluster 2 median
Cluster 2 rep | global 806 | local 563 | d=-1.000
Cluster 2 rep | global 806 | local 563 | d=1.364
Cluster 2 rep | global 2160 | local 1504 | d=-1.000
Cluster 2 rep | global 2160 | local 1504 | d=1.475
Cluster 3 median
Cluster 3 median
Cluster 3 rep | global 2182 | local 1520 | d=-1.000
Cluster 3 rep | global 2182 | local 1520 | d=2.592
Cluster 3 rep | global 2245 | local 1563 | d=-1.000
Cluster 3 rep | global 2245 | local 1563 | d=2.696
Cluster 4 median
Cluster 4 median
Cluster 4 rep | global 664 | local 462 | d=-1.000
Cluster 4 rep | global 664 | local 462 | d=2.390
Cluster 4 rep | global 1174 | local 812 | d=-1.000
Cluster 4 rep | global 1174 | local 812 | d=2.407
0 10 20 30 40 50
7 6 5 4 3 2 1 0

**Supplementary Figure S55. Validation of cluster-specific archetypes and single-cell imputation patterns. a,** Single-cell structural recovery across mouse cortex subpopulation clusters: Visual matrix comparison layout arranged row-wise across the five resolved conformational subpopulations (Cluster 0 to Cluster 4 from top to bottom). Columns 1 & 2 (Population Profiles): Median ensemble distance maps before imputation (Original Merge) and after completion (FISHi-C Merge), defining the structural archetypes of each subgroup. Columns 3 to 6 (Single-Cell Profiles): Detailed paired tracks tracking two representative individual cells per cluster. For each cell, the degraded, sparse input matrix featuring severe experimental locus dropout (Cell with missing) is placed side-by-side with its corresponding FISHi-C completed matrix (Cell imputed).

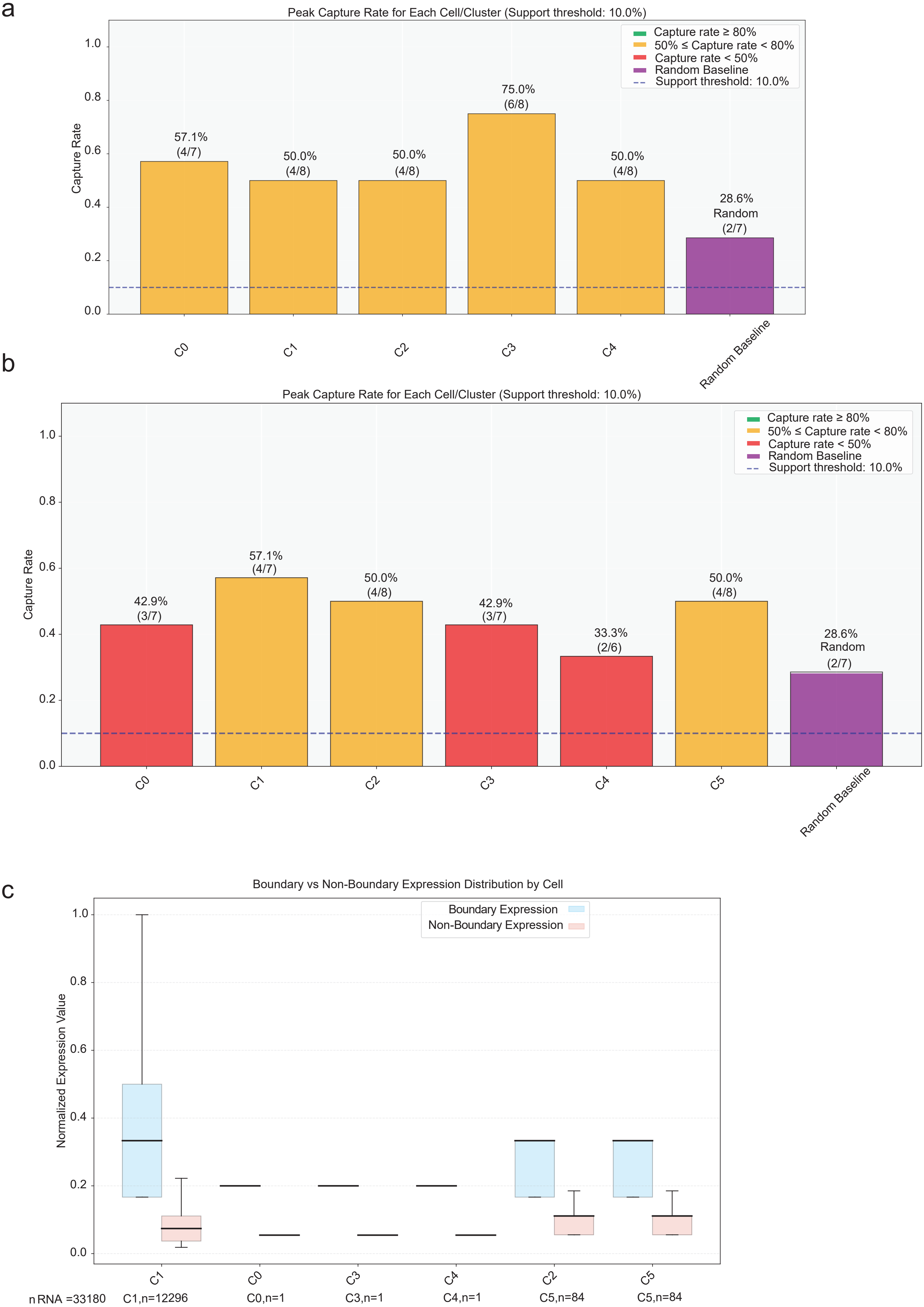

a
Peak Capture Rate for Each Cell/Cluster (Support threshold: 10.0%)
Capture Rate
1.0
0.8
0.6
0.4
0.2
0.0
Capture rate ≥ 80%
50% ≤ Capture rate < 80%
Capture rate < 50%
Random Baseline
Support threshold: 10.0%
57.1% (4/7)
50.0% (4/8)
50.0% (4/8)
75.0% (6/8)
50.0% (4/8)
28.6% Random (2/7)
C0
C1
C2
C3
C4
Random Baseline
b
Peak Capture Rate for Each Cell/Cluster (Support threshold: 10.0%)
Capture Rate
1.0
0.8
0.6
0.4
0.2
0.0
Capture rate ≥ 80%
50% ≤ Capture rate < 80%
Capture rate < 50%
Random Baseline
Support threshold: 10.0%
42.9% (3/7)
57.1% (4/7)
50.0% (4/8)
42.9% (3/7)
33.3% (2/6)
50.0% (4/8)
28.6% Random (2/7)
C0
C1
C2
C3
C4
C5
Random Baseline
c
Boundary vs Non-Boundary Expression Distribution by Cell
Normalized Expression Value
1.0
0.8
0.6
0.4
0.2
0.0
Boundary Expression
Non-Boundary Expression
C1
C0
C3
C4
C2
C5
nRNA =33180
C1,n=12296
C0,n=1
C3,n=1
C4,n=1
C5,n=84
C5,n=84

**Supplementary Figure S56. Transcriptional support and gene expression distributions at chromatin domain boundaries.** **a,** Boundary peak capture rate by transcriptional activity in FISHi-C imputed data: Bar chart quantifying the proportion of reconstructed TAD boundaries supported by active transcription across the five resolved mouse cortex subpopulations (C0 to C4) post-imputation. The purple dashed line indicates the random baseline threshold (10.0%). All subgroups exhibit a 50% support rate, with color coding categorizing the programmatic capture intensity tiers. **b,** Boundary peak capture rate by transcriptional activity in raw uncompleted data: Companion bar chart profiling the boundary capture rates within the raw observation tracks. In contrast to the imputed results, half of the subpopulation groups fall below the 50% support threshold (indicated by red bars), illustrating how technical missingness masks the empirical structure–transcription coupling. **c,** Gene expression profiles at boundary versus non-boundary genomic regions: Box plots showing the normalized transcript levels compared between TAD boundary zones (light pink boxes) and non-boundary regions (light blue boxes) across the individual cellular clusters ($n = 33,180$).

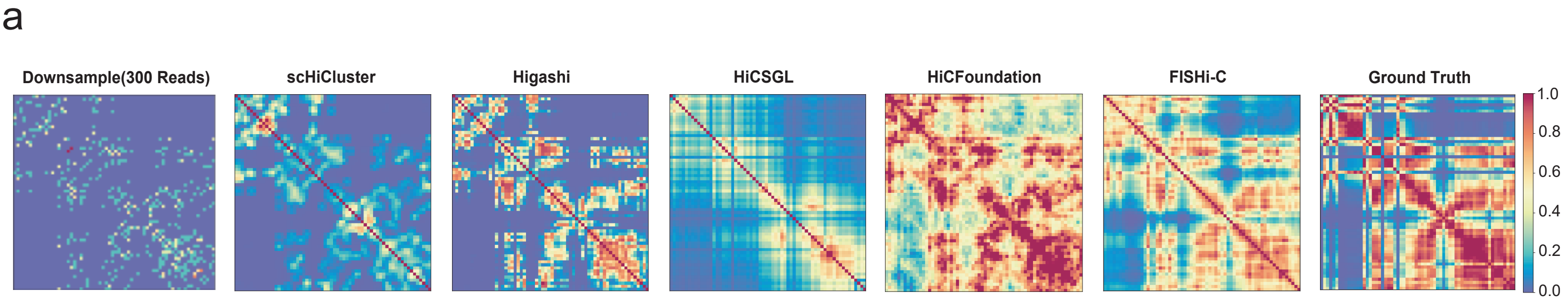

a
Downsample(300 Reads)
scHiCluster
Higashi
HiCSGL
HiCFoundation
FISHi-C
Ground Truth
1.0
0.8
0.6
0.4
0.2
0.0


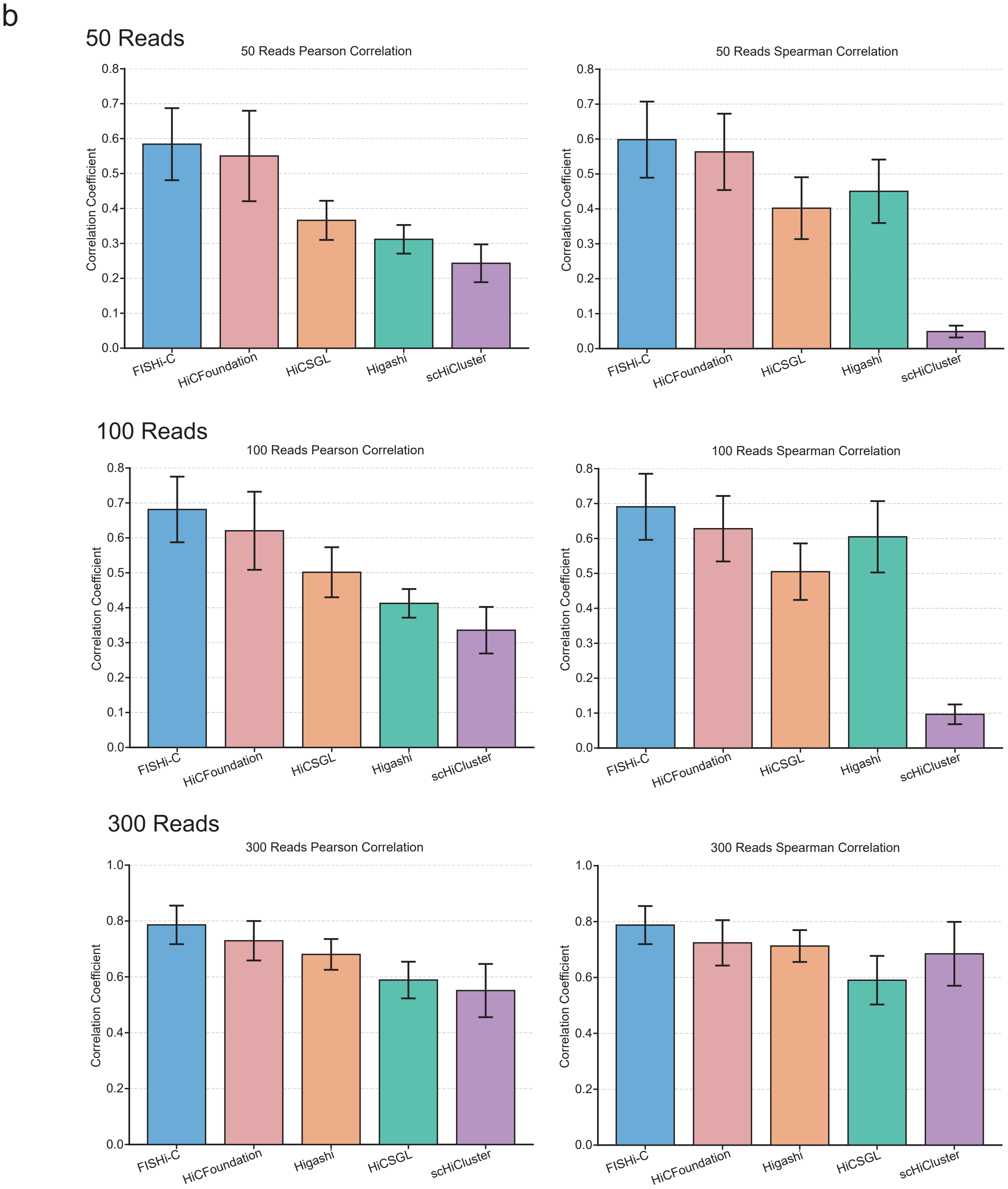

b
50 Reads
50 Reads Pearson Correlation
Correlation Coefficient
0.8
0.7
0.6
0.5
0.4
0.3
0.2
0.1
0.0
FISHi-C
HiCFoundation
HiCSGL
Higashi
scHiCluster
50 Reads Spearman Correlation
Correlation Coefficient
0.8
0.7
0.6
0.5
0.4
0.3
0.2
0.1
0.0
FISHi-C
HiCFoundation
HiCSGL
Higashi
scHiCluster
100 Reads
100 Reads Pearson Correlation
Correlation Coefficient
0.8
0.7
0.6
0.5
0.4
0.3
0.2
0.1
0.0
FISHi-C
HiCFoundation
HiCSGL
Higashi
scHiCluster
100 Reads Spearman Correlation
Correlation Coefficient
0.8
0.7
0.6
0.5
0.4
0.3
0.2
0.1
0.0
FISHi-C
HiCFoundation
HiCSGL
Higashi
scHiCluster
300 Reads
300 Reads Pearson Correlation
Correlation Coefficient
1.0
0.8
0.6
0.4
0.2
0.0
FISHi-C
HiCFoundation
Higashi
HiCSGL
scHiCluster
300 Reads Spearman Correlation
Correlation Coefficient
1.0
0.8
0.6
0.4
0.2
0.0
FISHi-C
HiCFoundation
Higashi
HiCSGL
scHiCluster


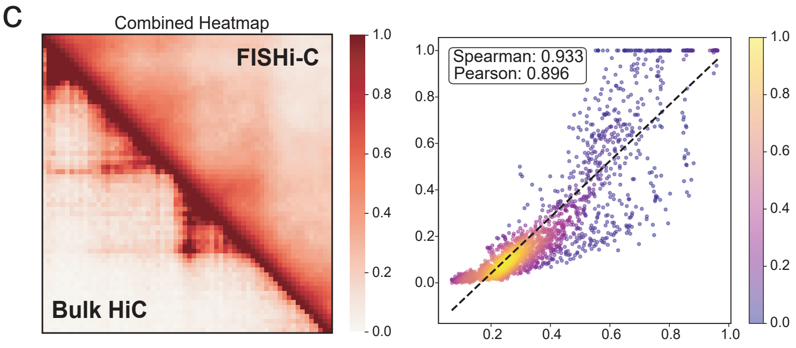

c
Combined Heatmap
FISHi-C
Bulk HiC
1.0
0.8
0.6
0.4
0.2
0.0
Spearman: 0.933
Pearson: 0.896
1.0
0.8
0.6
0.4
0.2
0.0
0.2
0.4
0.6
0.8
1.0
1.0
0.8
0.6
0.4
0.2
0.0

**Supplementary Figure S57. Benchmark of single-cell Hi-C contact matrix imputation across graded sequencing depths. a,** Visual recovery of single-cell contact maps under downsampling: Heatmap comparison tracking the structural imputation of a single-cell interaction matrix at a downsampled depth of 300 reads. The matrices map the reconstruction outputs across four state-of-the-art frameworks (scHiCluster, Higashi, HiCSGL, and FISHi-C) benchmarked against the sparse raw input (Downsample (300 Reads)) and the high-coverage baseline (Ground Truth). **b,** Quantitative evaluation of matrix recovery across read-depth regimes: Bar charts profiling the Pearson and Spearman correlation coefficients calculated between imputed matrices and the ground truth standard under three ultralow sequencing depth settings: 50 reads (top), 100 reads (middle), and 300 reads (bottom). Error bars indicate standard deviation, highlighting FISHi-C's robust and superior capacity to capture native structural features under extreme observation sparsity. **c,** Concordance with matched bulk Hi-C ensembles: Combined heatmap evaluation against bulk Hi-C data (left) and the corresponding multi-scale feature correlation plot (right; Pearson: 0.896, Spearman: 0.933).

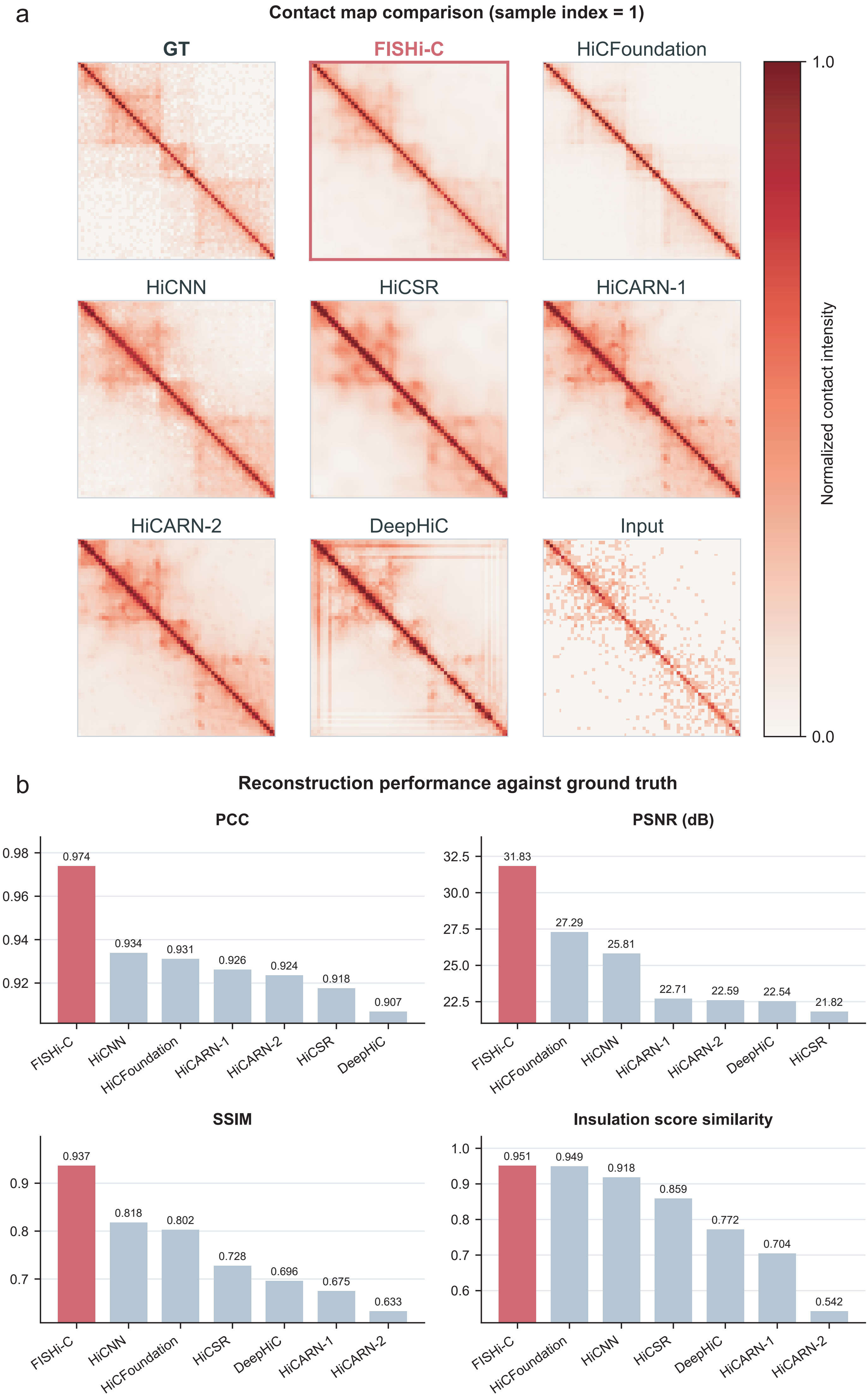

a
Contact map comparison (sample index = 1)
GT
FISHi-C
HiCFoundation
HiCNN
HiCSR
HiCARN-1
HiCARN-2
DeepHiC
Input
1.0
Normalized contact intensity
0.0
b
Reconstruction performance against ground truth
PCC
0.98
0.96
0.94
0.92
0.974
0.934
0.931
0.926
0.924
0.918
0.907
FISHi-C
HiCNN
HiCFoundation
HiCARN-1
HiCARN-2
HiCSR
DeepHiC
PSNR (dB)
32.5
30.0
27.5
25.0
22.5
31.83
27.29
25.81
22.71
22.59
22.54
21.82
FISHi-C
HiCFoundation
HiCNN
HiCARN-1
HiCARN-2
DeepHiC
HiCSR
SSIM
0.9
0.8
0.7
0.937
0.818
0.802
0.728
0.696
0.675
0.633
FISHi-C
HiCNN
HiCFoundation
HiCSR
DeepHiC
HiCARN-1
HiCARN-2
Insulation score similarity
1.0
0.9
0.8
0.7
0.6
0.951
0.949
0.918
0.859
0.772
0.704
0.542
FISHi-C
HiCFoundation
HiCNN
HiCSR
DeepHiC
HiCARN-1
HiCARN-2

**Supplementary Figure S58. Performance benchmarking of algorithmic frameworks on bulk Hi-C contact matrix enhancement. a,** Visual comparison of chromatin contact maps (sample index = 1, Chr12: 42,400,000–45,600,000). Contact maps are shown for Ground Truth (GT), low-resolution Input, the proposed method (FISHi-C, highlighted with a red frame), and baseline models (HiCFoundation, HiCNN, HiCSR, HiCARN-1, HiCARN-2, and DeepHiC). The color bar on the right indicates normalized contact intensity ranging from 0.0 to 1.0. **b,** Quantitative evaluation of reconstruction performance against Ground Truth. Bar plots display model performance across four metrics: Pearson Correlation Coefficient (PCC), Peak Signal-to-Noise Ratio (PSNR, in dB), Structural Similarity Index Measure (SSIM), and Insulation score similarity. The proposed method, FISHi-C, is highlighted in red, with baseline models in gray. Numerical values above each bar indicate the corresponding metric score.

a

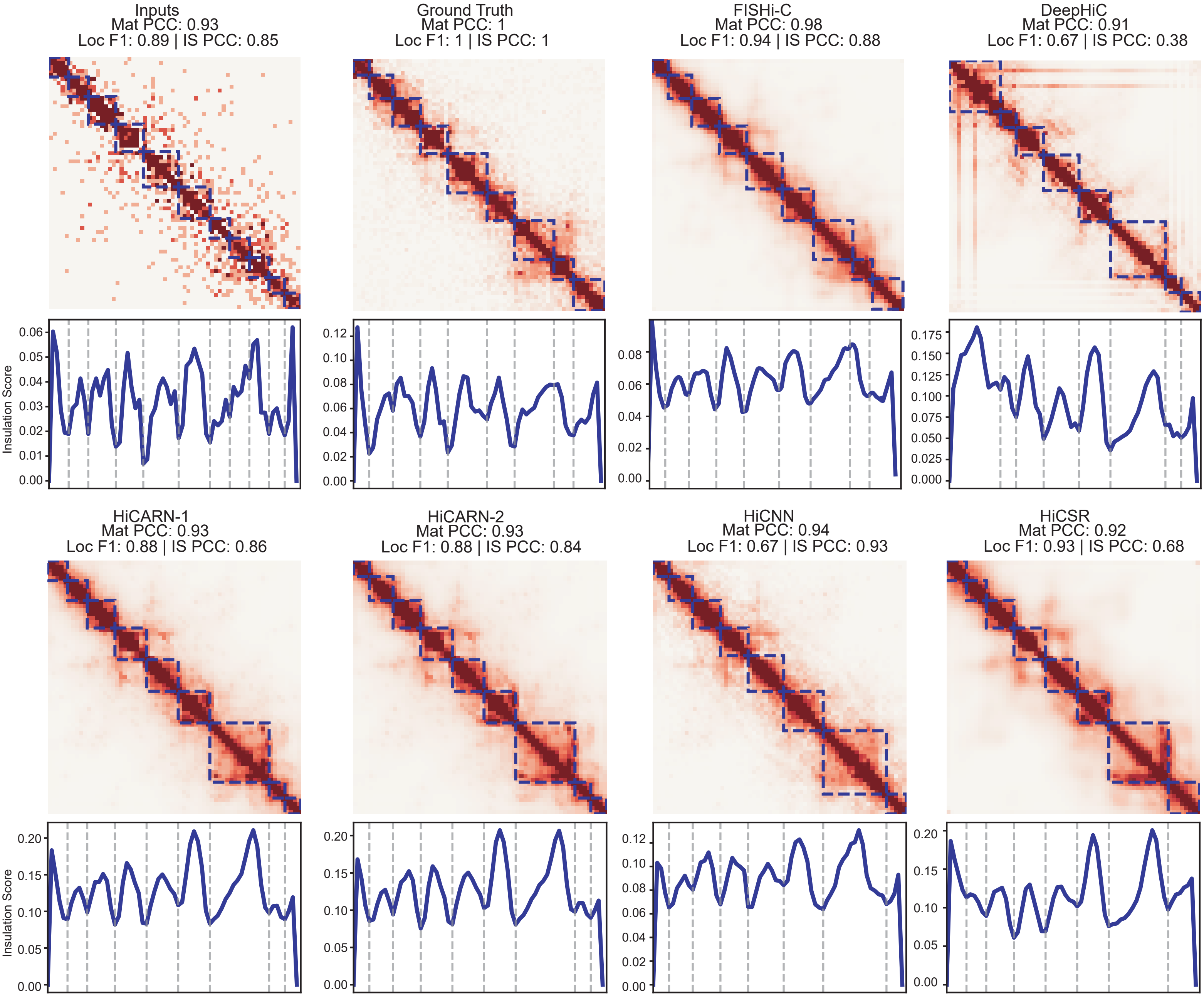

Inputs
Mat PCC: 0.93
Loc F1: 0.89 | IS PCC: 0.85
Insulation Score
0.06
0.05
0.04
0.03
0.02
0.01
0.00

Ground Truth
Mat PCC: 1
Loc F1: 1 | IS PCC: 1
0.12
0.10
0.08
0.06
0.04
0.02
0.00

FISHi-C
Mat PCC: 0.98
Loc F1: 0.94 | IS PCC: 0.88
0.08
0.06
0.04
0.02
0.00

DeepHiC
Mat PCC: 0.91
Loc F1: 0.67 | IS PCC: 0.38
0.175
0.150
0.125
0.100
0.075
0.050
0.025
0.000

HiCARN-1
Mat PCC: 0.93
Loc F1: 0.88 | IS PCC: 0.86
Insulation Score
0.20
0.15
0.10
0.05
0.00

HiCARN-2
Mat PCC: 0.93
Loc F1: 0.88 | IS PCC: 0.84
0.20
0.15
0.10
0.05
0.00

HiCNN
Mat PCC: 0.94
Loc F1: 0.67 | IS PCC: 0.93
0.12
0.10
0.08
0.06
0.04
0.02
0.00

HiCSR
Mat PCC: 0.92
Loc F1: 0.93 | IS PCC: 0.68
0.20
0.15
0.10
0.05
0.00


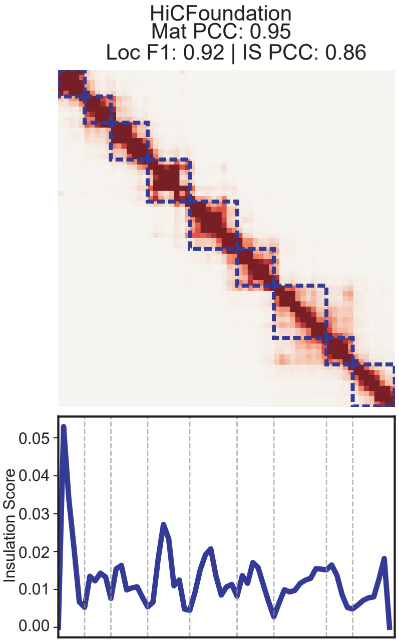

HiCFoundation
Mat PCC: 0.95
Loc F1: 0.92 | IS PCC: 0.86
Insulation Score
0.05
0.04
0.03
0.02
0.01
0.00


b

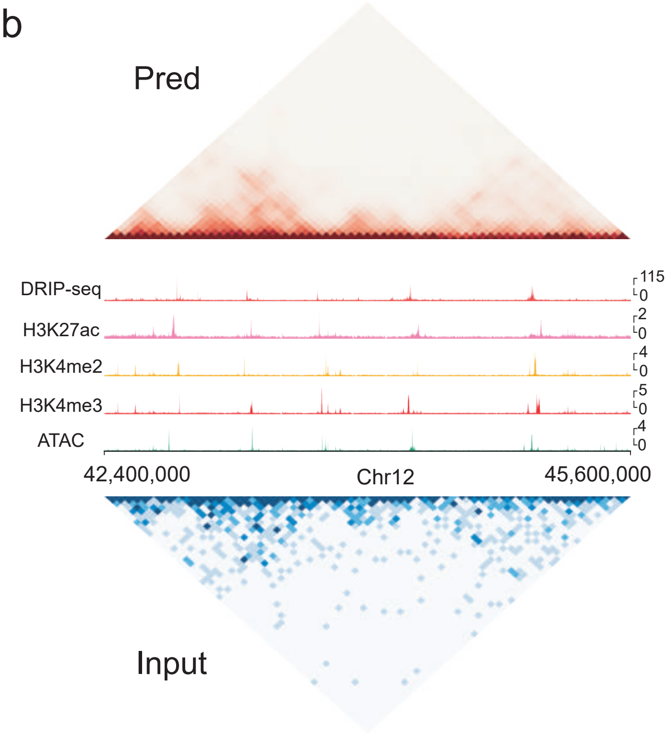

Pred
DRIP-seq
115
0
H3K27ac
2
0
H3K4me2
4
0
H3K4me3
5
0
ATAC
4
0
42,400,000
Chr12
45,600,000
Input

**Supplementary Figure S59. Validation of TAD boundaries and epigenetic feature alignment under cross-cell-line bulk Hi-C enhancement. a,** Preservation of TAD structures and continuous insulation profiles: Heatmap matrices overlaying predicted topological domains (blue dashed squares) alongside corresponding continuous Insulation Score curves across eight configurations within the MOLM13 cell line window: Inputs, Ground Truth, FISHi-C, DeepHiC, HiCARN-1, HiCARN-2, HiCNN, and HiCSR. Each sub-panel lists local performance benchmarks: overall matrix correlation (Mat PCC), exact boundary localization F1 score (Loc F1), and insulation track correlation (IS PCC) (Chr15:74.4Mb–77.6Mb). **b,** Functional genomics alignment at enhanced domain boundaries: Epigenetic track validation across the Chr12: 42,400,000–45,600,000 genomic coordinate. The triangle matrix plots display the enhanced structural output (Pred, top red) relative to the sparse observation (Input, bottom blue). Reconstructed chromatin architectures are vertically aligned with reference multi-omic profiles, including chromatin accessibility (ATAC) and active epigenetic modifications (ChIP-seq tracks for DRIP-seq, H3K27ac, H3K4me2, and H3K4me3).

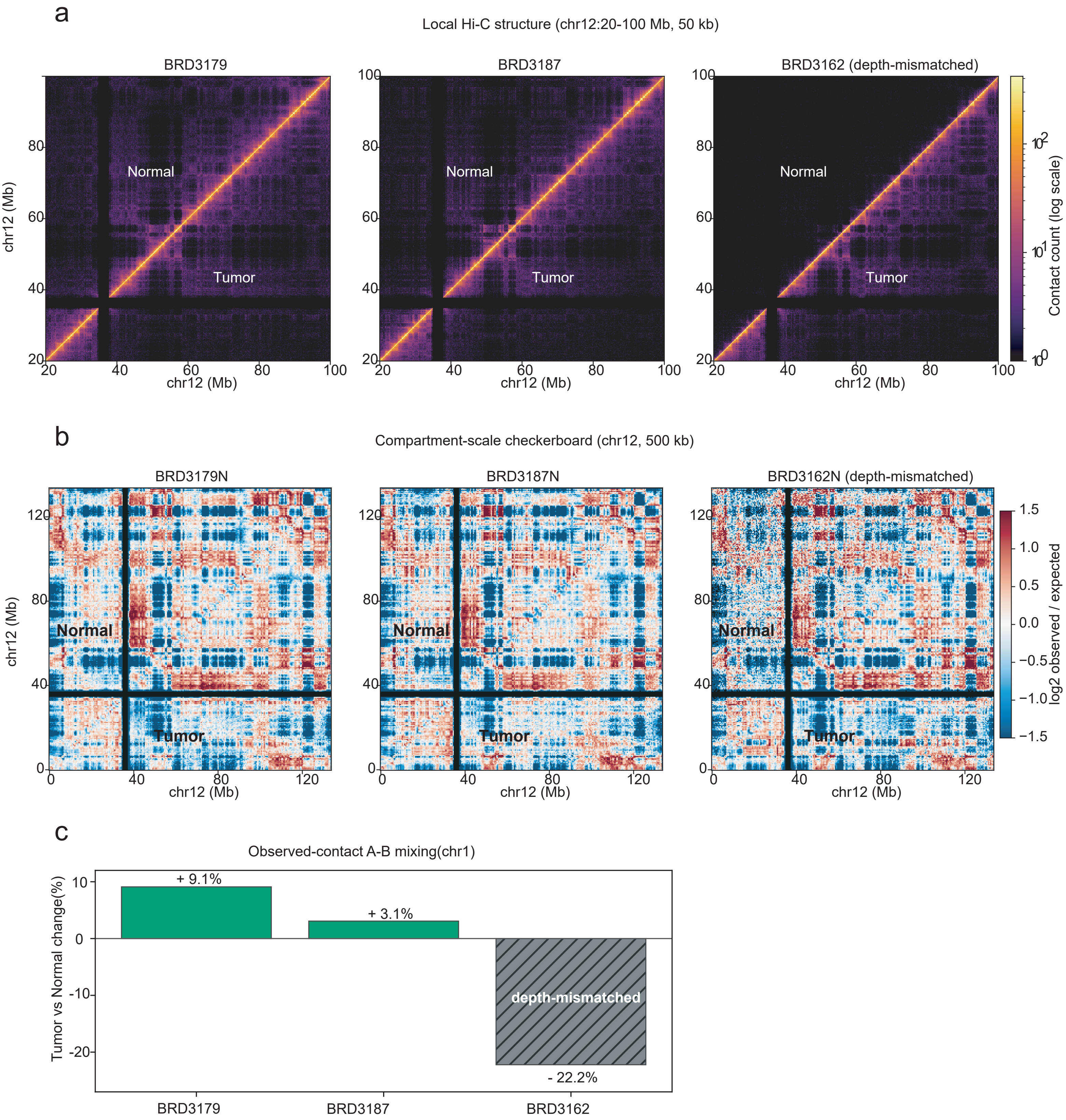

a
Local Hi-C structure (chr12:20-100 Mb, 50 kb)
BRD3179
BRD3187
BRD3162 (depth-mismatched)
chr12 (Mb)
80
60
40
20
100
80
60
40
20
100
80
60
40
20
Normal
Tumor
Normal
Tumor
Normal
Tumor
20 40 60 80 100
chr12 (Mb)
20 40 60 80 100
chr12 (Mb)
20 40 60 80 100
chr12 (Mb)
$10^2$
$10^1$
$10^0$
Contact count (log scale)
b
Compartment-scale checkerboard (chr12, 500 kb)
BRD3179N
BRD3187N
BRD3162N (depth-mismatched)
chr12 (Mb)
120
80
40
0
120
80
40
0
120
80
40
0
Normal
Tumor
Normal
Tumor
Normal
Tumor
0 40 80 120
chr12 (Mb)
0 40 80 120
chr12 (Mb)
0 40 80 120
chr12 (Mb)
1.5
1.0
0.5
0.0
−0.5
−1.0
−1.5
log2 observed / expected
c
Observed-contact A-B mixing(chr1)
Tumor vs Normal change(%)
10
0
-10
-20
+ 9.1%
+ 3.1%
depth-mismatched
- 22.2%
BRD3179
BRD3187
BRD3162

**Supplementary Figure S60. Sequencing-depth imbalance confounds normal-to-tumor chromatin comparisons in BRD3162. a,** Paired normal (upper triangle) and tumor (lower triangle) Hi-C contact maps across chr12:20–100 Mb at 50-kb resolution. Contact counts are shown on a logarithmic scale. **b,** Corresponding observed/expected contact maps across chromosome 12 at 500-kb resolution, illustrating compartment-scale organization. Colors indicate log2(observed/expected) values. **c,** Percentage change in observed A–B compartment mixing from normal to tumor on chr1. BRD3179 and BRD3187 showed increases of 9.1% and 3.1%, respectively, whereas the depth-mismatched BRD3162 pair showed an apparent decrease of 22.2%. The hatched bar denotes the depth-mismatched comparison.

a

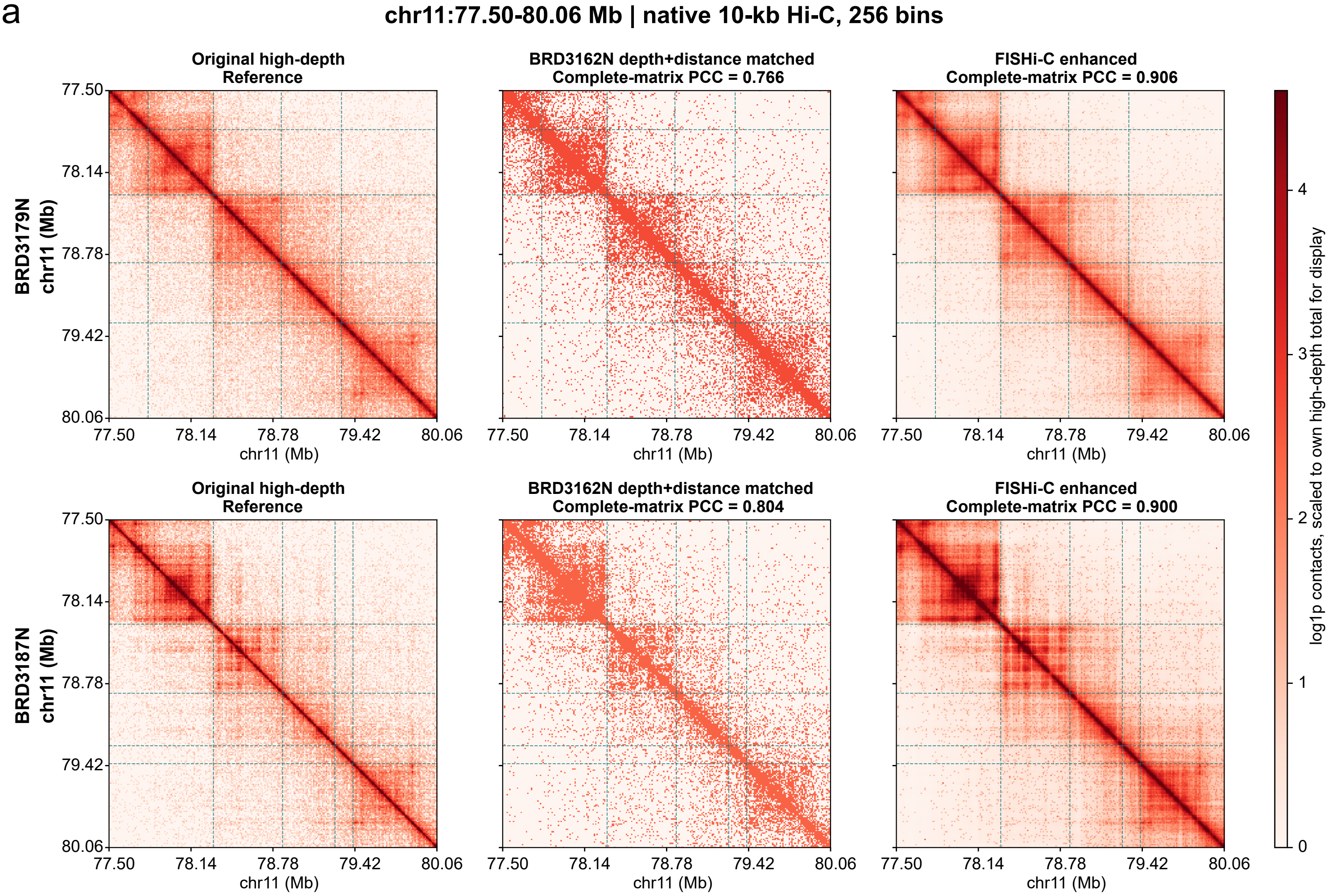

chr11:77.50-80.06 Mb | native 10-kb Hi-C, 256 bins
BRD3179N
chr11 (Mb)
Original high-depth
Reference
77.50
78.14
78.78
79.42
80.06
77.50 78.14 78.78 79.42 80.06
chr11 (Mb)
BRD3162N depth+distance matched
Complete-matrix PCC = 0.766
77.50 78.14 78.78 79.42 80.06
chr11 (Mb)
FISHi-C enhanced
Complete-matrix PCC = 0.906
77.50 78.14 78.78 79.42 80.06
chr11 (Mb)
BRD3187N
chr11 (Mb)
Original high-depth
Reference
77.50
78.14
78.78
79.42
80.06
77.50 78.14 78.78 79.42 80.06
chr11 (Mb)
BRD3162N depth+distance matched
Complete-matrix PCC = 0.804
77.50 78.14 78.78 79.42 80.06
chr11 (Mb)
FISHi-C enhanced
Complete-matrix PCC = 0.900
77.50 78.14 78.78 79.42 80.06
chr11 (Mb)
4
3
2
1
0
log1p contacts, scaled to own high-depth total for display


b

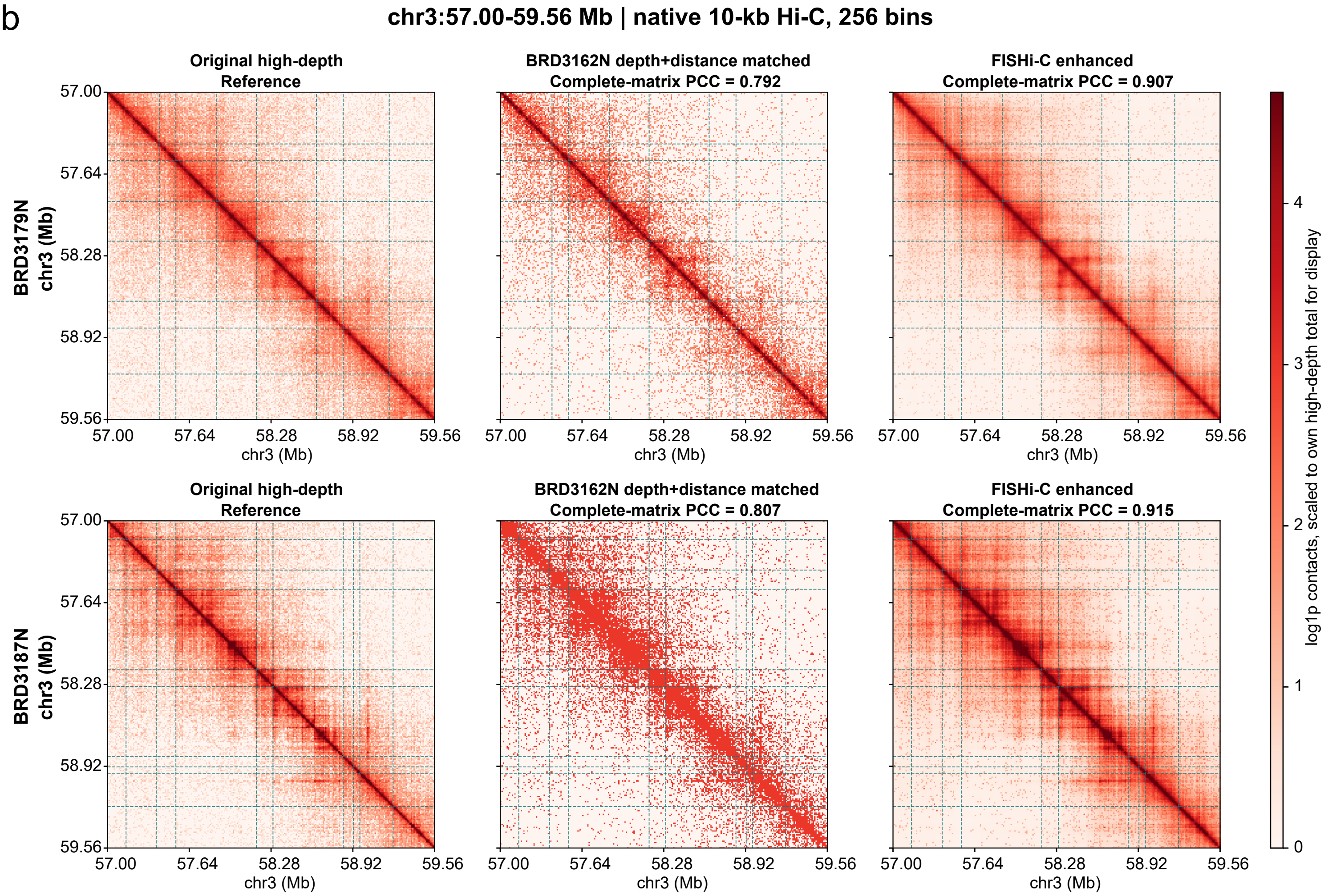

chr3:57.00-59.56 Mb | native 10-kb Hi-C, 256 bins
BRD3179N
chr3 (Mb)
Original high-depth
Reference
57.00
57.64
58.28
58.92
59.56
57.00 57.64 58.28 58.92 59.56
chr3 (Mb)
BRD3162N depth+distance matched
Complete-matrix PCC = 0.792
57.00 57.64 58.28 58.92 59.56
chr3 (Mb)
FISHi-C enhanced
Complete-matrix PCC = 0.907
57.00 57.64 58.28 58.92 59.56
chr3 (Mb)
BRD3187N
chr3 (Mb)
Original high-depth
Reference
57.00
57.64
58.28
58.92
59.56
57.00 57.64 58.28 58.92 59.56
chr3 (Mb)
BRD3162N depth+distance matched
Complete-matrix PCC = 0.807
57.00 57.64 58.28 58.92 59.56
chr3 (Mb)
FISHi-C enhanced
Complete-matrix PCC = 0.915
57.00 57.64 58.28 58.92 59.56
chr3 (Mb)
4
3
2
1
0
log1p contacts, scaled to own high-depth total for display

**Supplementary Figure S61. Recovery of local chromatin architecture after BRD3162N-matched downsampling. a,b,** Hi-C contact maps for chr11:77.50–80.06 Mb (**a**) and chr3:57.00–59.56 Mb (**b**) at 10-kb resolution. Rows show BRD3179N and BRD3187N; columns show the original high-depth reference, downsampled input and model-enhanced output. Contacts were sampled without replacement to match the total contact count and counts within seven predefined genomic-distance strata of BRD3162N at the same coordinates. Each $256 \times 256$ input matrix was enhanced directly using the fixed model trained and selected on chromosome 12, without additional training, fine-tuning or calibration. Both displayed chromosomes were excluded from training and model selection. Pearson correlation coefficients (PCCs) were calculated against the corresponding original high-depth reference using complete, unscaled log1p-transformed count matrices, including zeros and the main diagonal. Teal dashed lines mark boundaries identified in the high-depth reference using O/E-based insulation with 200-kb (**a**) or 100-kb (**b**) flanks on each side; the same guides are overlaid across each row. For visualization only, each matrix was scaled to its corresponding original high-depth contact total before log1p transformation, with a shared color scale across the six maps within each panel.

a

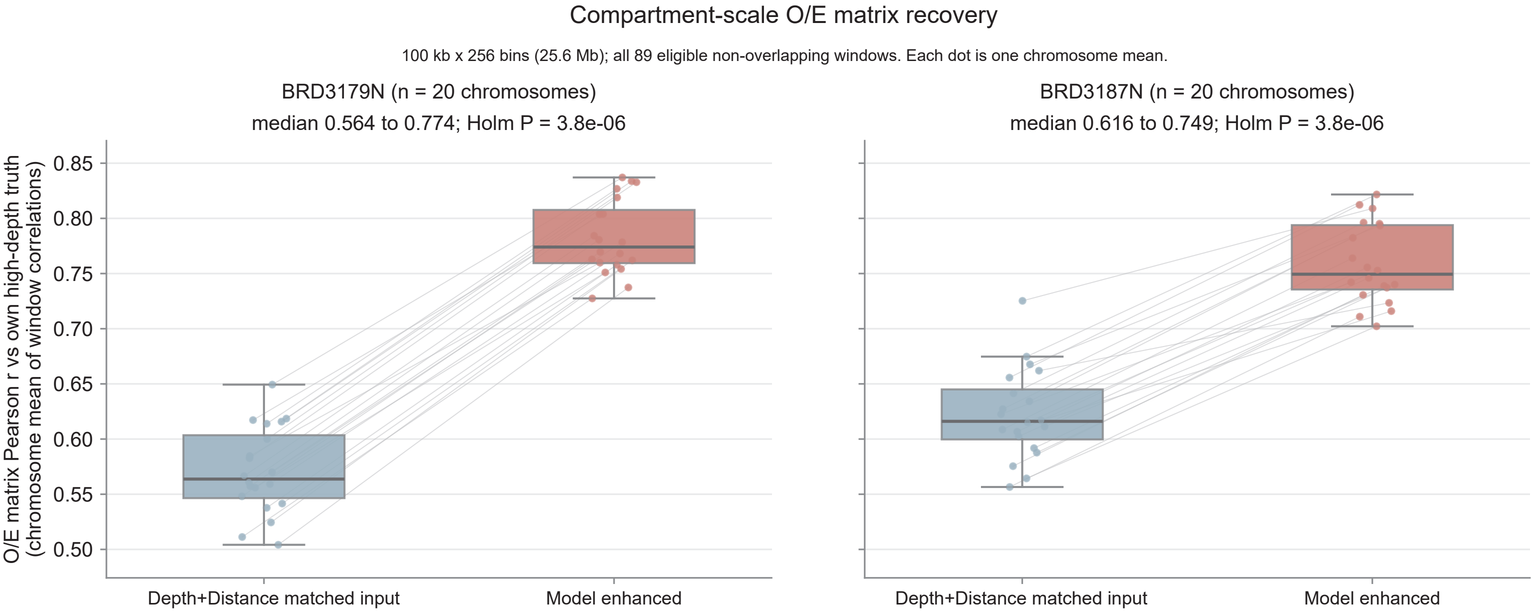

Compartment-scale O/E matrix recovery
100 kb x 256 bins (25.6 Mb); all 89 eligible non-overlapping windows. Each dot is one chromosome mean.
BRD3179N (n = 20 chromosomes)
median 0.564 to 0.774; Holm P = 3.8e-06
BRD3187N (n = 20 chromosomes)
median 0.616 to 0.749; Holm P = 3.8e-06
O/E matrix Pearson r vs own high-depth truth
(chromosome mean of window correlations)
0.85
0.80
0.75
0.70
0.65
0.60
0.55
0.50
Depth+Distance matched input
Model enhanced
Depth+Distance matched input
Model enhanced


b

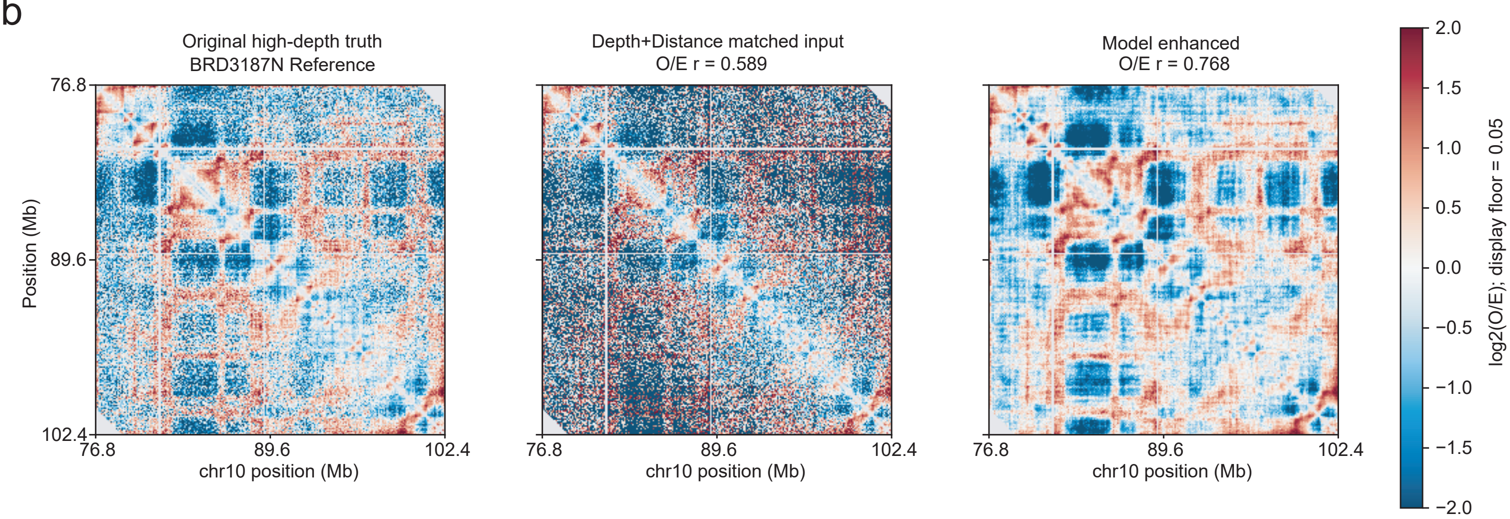

Original high-depth truth
BRD3187N Reference
Depth+Distance matched input
O/E r = 0.589
Model enhanced
O/E r = 0.768
Position (Mb)
76.8
89.6
102.4
76.8
89.6
102.4
chr10 position (Mb)
76.8
89.6
102.4
chr10 position (Mb)
76.8
89.6
102.4
chr10 position (Mb)
2.0
1.5
1.0
0.5
0.0
−0.5
−1.0
−1.5
−2.0
log2(O/E); display floor = 0.05

**Supplementary Figure S62. Compartment-scale recovery of depth-matched Hi-C maps. a,** O/E matrix Pearson correlations with the corresponding high-depth references before and after enhancement for BRD3179N and BRD3187N. Analysis included 89 non-overlapping 25.6-Mb windows at 100-kb resolution, excluding chromosome 12. Inputs were downsampled to match BRD3162N contact depth and genomic-distance distribution. Dots represent chromosome means ($n = 20$); lines connect paired measurements. Boxes show medians and interquartile ranges; whiskers indicate 1.5× interquartile ranges. Two-sided paired Wilcoxon tests with Holm correction were used. **b,** Example contact maps for BRD3187N at chr10:76.8–102.4 Mb, showing the high-depth reference, matched input and enhanced output. Heatmaps display $\log_2(\mathrm{O/E})$; correlations were calculated on untransformed O/E values using identical valid-pixel masks.

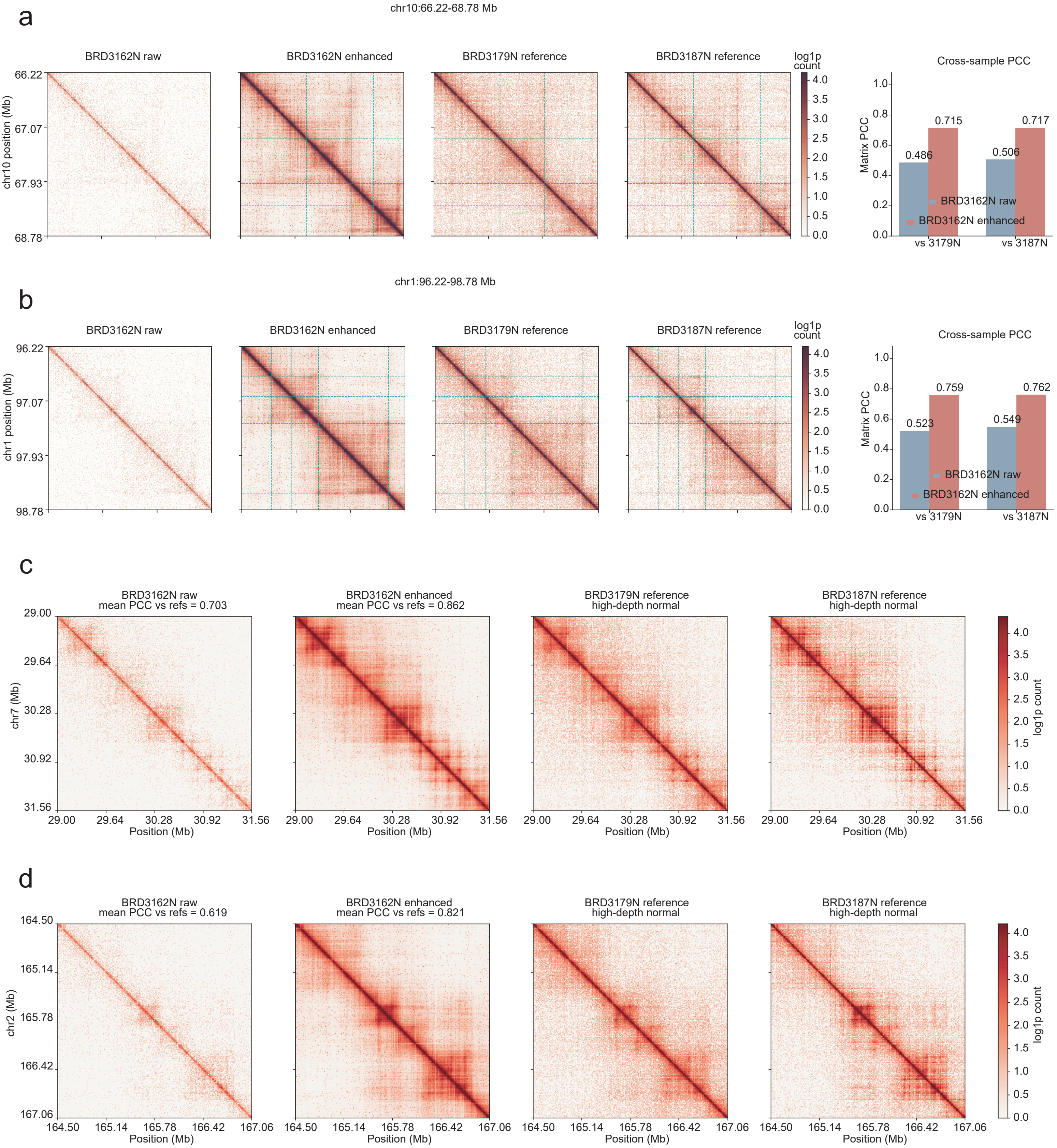

a
chr10:66.22-68.78 Mb
BRD3162N raw
BRD3162N enhanced
BRD3179N reference
BRD3187N reference
chr10 position (Mb)
66.22
67.07
67.93
68.78
log1p count
4.0
3.5
3.0
2.5
2.0
1.5
1.0
0.5
0.0
Cross-sample PCC
Matrix PCC
1.0
0.8
0.6
0.4
0.2
0.0
0.486
0.715
0.506
0.717
BRD3162N raw
BRD3162N enhanced
vs 3179N
vs 3187N
b
chr1:96.22-98.78 Mb
BRD3162N raw
BRD3162N enhanced
BRD3179N reference
BRD3187N reference
chr1 position (Mb)
96.22
97.07
97.93
98.78
log1p count
4.0
3.5
3.0
2.5
2.0
1.5
1.0
0.5
0.0
Cross-sample PCC
Matrix PCC
1.0
0.8
0.6
0.4
0.2
0.0
0.523
0.759
0.549
0.762
BRD3162N raw
BRD3162N enhanced
vs 3179N
vs 3187N
c
BRD3162N raw
mean PCC vs refs = 0.703
BRD3162N enhanced
mean PCC vs refs = 0.862
BRD3179N reference
high-depth normal
BRD3187N reference
high-depth normal
chr7 (Mb)
29.00
29.64
30.28
30.92
31.56
29.00 29.64 30.28 30.92 31.56
Position (Mb)
29.00 29.64 30.28 30.92 31.56
Position (Mb)
29.00 29.64 30.28 30.92 31.56
Position (Mb)
29.00 29.64 30.28 30.92 31.56
Position (Mb)
log1p count
4.0
3.5
3.0
2.5
2.0
1.5
1.0
0.5
0.0
d
BRD3162N raw
mean PCC vs refs = 0.619
BRD3162N enhanced
mean PCC vs refs = 0.821
BRD3179N reference
high-depth normal
BRD3187N reference
high-depth normal
chr2 (Mb)
164.50
165.14
165.78
166.42
167.06
164.50 165.14 165.78 166.42 167.06
Position (Mb)
164.50 165.14 165.78 166.42 167.06
Position (Mb)
164.50 165.14 165.78 166.42 167.06
Position (Mb)
164.50 165.14 165.78 166.42 167.06
Position (Mb)
log1p count
4.0
3.5
3.0
2.5
2.0
1.5
1.0
0.5
0.0

**Supplementary Figure S63. Enhancement of local chromatin interaction maps in BRD3162N. a–d,** Hi-C maps before and after enhancement alongside BRD3179N and BRD3187N high-depth references at chr10:66.22–68.78 Mb (**a**), chr1:96.22–98.78 Mb (**b**), chr7:29.00–31.56 Mb (**c**) and chr2:164.50–167.06 Mb (**d**). Each 2.56-Mb region was enhanced using the fixed 256-bin model at 10-kb resolution. Heatmaps display log1p-transformed contact counts; cyan dashed lines in **a,b** indicate independently detected insulation boundaries. Bars show Pearson correlations with each reference; annotations in **c,d** report the mean correlation across both references. Correlations were calculated using complete log1p-transformed matrices, including zeros and the diagonal. References represent other individuals rather than matched high-depth BRD3162N ground truth.

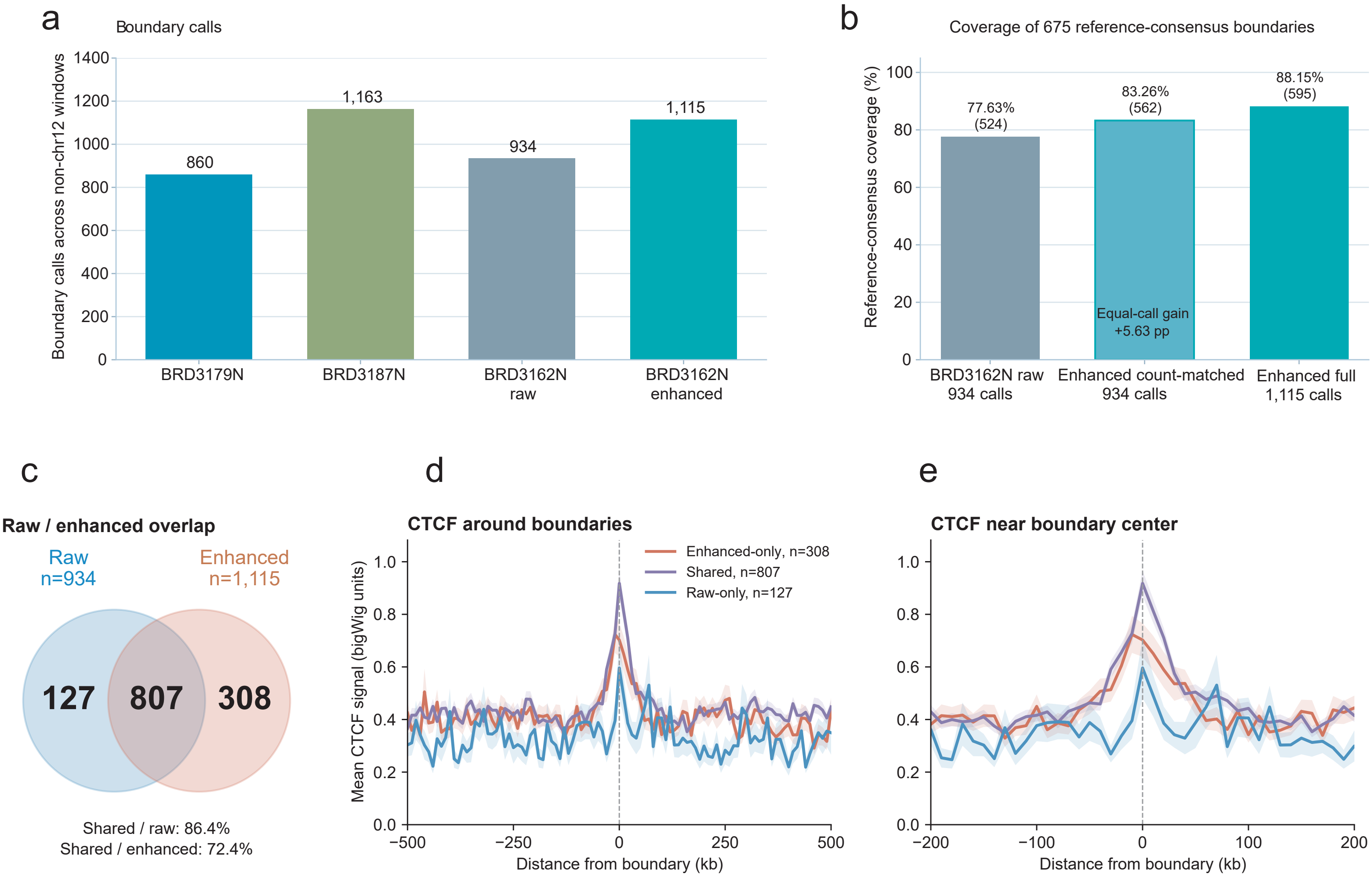

a
Boundary calls
Boundary calls across non-chr12 windows
0 200 400 600 800 1000 1200 1400
860
1,163
934
1,115
BRD3179N
BRD3187N
BRD3162N raw
BRD3162N enhanced
b
Coverage of 675 reference-consensus boundaries
Reference-consensus coverage (%)
0 20 40 60 80 100
77.63% (524)
83.26% (562)
88.15% (595)
Equal-call gain +5.63 pp
BRD3162N raw 934 calls
Enhanced count-matched 934 calls
Enhanced full 1,115 calls
c
Raw / enhanced overlap
Raw n=934
Enhanced n=1,115
127
807
308
Shared / raw: 86.4%
Shared / enhanced: 72.4%
d
CTCF around boundaries
Mean CTCF signal (bigWig units)
0.0 0.2 0.4 0.6 0.8 1.0
Enhanced-only, n=308
Shared, n=807
Raw-only, n=127
−500 −250 0 250 500
Distance from boundary (kb)
e
CTCF near boundary center
0.0 0.2 0.4 0.6 0.8 1.0
−200 −100 0 100 200
Distance from boundary (kb)

**Supplementary Figure S64. Boundary recovery and CTCF enrichment following BRD3162N enhancement.** **a,** Boundary counts across 501 non-chr12, 2.56-Mb windows, using insulation scores in BRD3179N, BRD3187N, and BRD3162N before and after enhancement. **b,** Recovery of 675 BRD3179N–BRD3187N consensus boundaries by raw, count-matched enhanced and full enhanced boundary sets. Consensus sites were defined by midpoints of reference boundary pairs matched within ±2 bins; recovery used the same tolerance. The count-matched set comprises the 934 enhanced calls with highest peak prominence. **c,** Overlap between boundaries identified before and after enhancement. **d,e,** Mean BRD3162 CTCF ChIP–seq signal around raw-only, shared and enhanced-only boundaries, shown over ±500 kb (**d**) and ±200 kb (**e**). Profiles use 10-kb bins; shading indicates ±s.e.m. Shared profiles are centred on enhanced boundary coordinates. CTCF data derive from tumour tissue, whereas Hi-C data derive from normal tissue. Parameters were selected through exploratory analysis of reference concordance and CTCF enrichment.

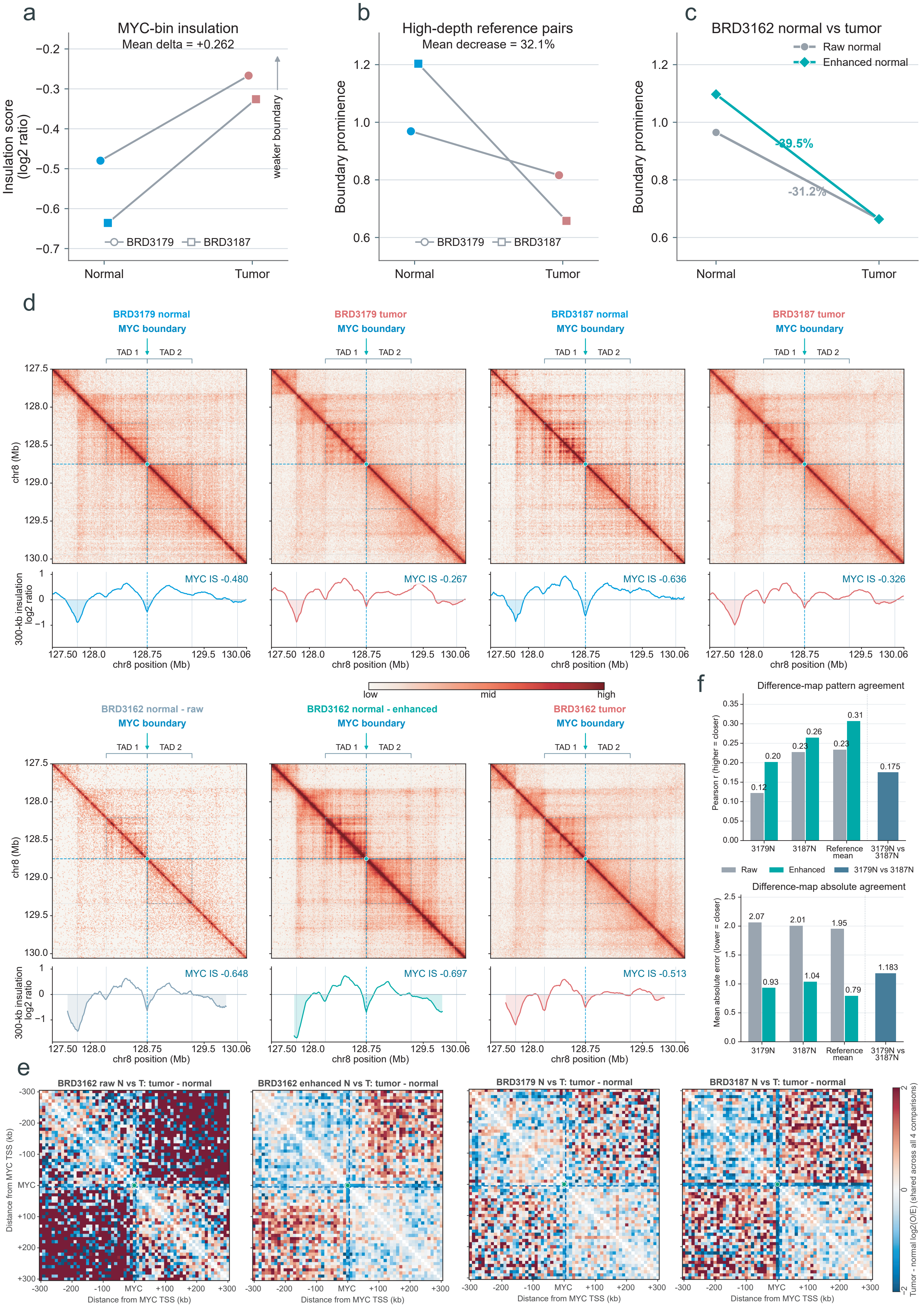

a
MYC-bin insulation
Mean delta = +0.262
Insulation score (log2 ratio)
−0.2
−0.3
−0.4
−0.5
−0.6
−0.7
weaker boundary
BRD3179
BRD3187
Normal
Tumor
b
High-depth reference pairs
Mean decrease = 32.1%
Boundary prominence
1.2
1.0
0.8
0.6
BRD3179
BRD3187
Normal
Tumor
c
BRD3162 normal vs tumor
Raw normal
Enhanced normal
Boundary prominence
1.2
1.0
0.8
0.6
-39.5%
-31.2%
Normal
Tumor
d
BRD3179 normal
MYC boundary
TAD 1
TAD 2
chr8 (Mb)
127.5
128.0
128.5
129.0
129.5
130.0
300-kb insulation log2 ratio
1
0
−1
MYC IS -0.480
127.50 128.0 128.75 129.5 130.06
chr8 position (Mb)
BRD3179 tumor
MYC boundary
TAD 1
TAD 2
MYC IS -0.267
127.50 128.0 128.75 129.5 130.06
chr8 position (Mb)
BRD3187 normal
MYC boundary
TAD 1
TAD 2
MYC IS -0.636
127.50 128.0 128.75 129.5 130.06
chr8 position (Mb)
BRD3187 tumor
MYC boundary
TAD 1
TAD 2
MYC IS -0.326
127.50 128.0 128.75 129.5 130.06
chr8 position (Mb)
low
mid
high
BRD3162 normal - raw
MYC boundary
TAD 1
TAD 2
chr8 (Mb)
127.5
128.0
128.5
129.0
129.5
130.0
300-kb insulation log2 ratio
1
0
−1
MYC IS -0.648
127.50 128.0 128.75 129.5 130.06
chr8 position (Mb)
BRD3162 normal - enhanced
MYC boundary
TAD 1
TAD 2
MYC IS -0.697
127.50 128.0 128.75 129.5 130.06
chr8 position (Mb)
BRD3162 tumor
MYC boundary
TAD 1
TAD 2
MYC IS -0.513
127.50 128.0 128.75 129.5 130.06
chr8 position (Mb)
e
BRD3162 raw N vs T: tumor - normal
Distance from MYC TSS (kb)
-300
-200
-100
MYC
+100
+200
+300
-300 -200 -100 MYC +100 +200 +300
Distance from MYC TSS (kb)
BRD3162 enhanced N vs T: tumor - normal
-300 -200 -100 MYC +100 +200 +300
Distance from MYC TSS (kb)
BRD3179 N vs T: tumor - normal
-300 -200 -100 MYC +100 +200 +300
Distance from MYC TSS (kb)
BRD3187 N vs T: tumor - normal
-300 -200 -100 MYC +100 +200 +300
Distance from MYC TSS (kb)
2
0
−2
Tumor - normal log2(O/E) (shared across all 4 comparisons)
f
Difference-map pattern agreement
Pearson r (higher = closer)
0.35
0.30
0.25
0.20
0.15
0.10
0.05
0.00
0.12
0.20
0.23
0.26
0.23
0.31
0.175
3179N
3187N
Reference mean
3179N vs 3187N
Raw
Enhanced
3179N vs 3187N
Difference-map absolute agreement
Mean absolute error (lower = closer)
2.5
2.0
1.5
1.0
0.5
0.0
2.07
0.93
2.01
1.04
1.95
0.79
1.183
3179N
3187N
Reference mean
3179N vs 3187N

**Supplementary Figure S65. MYC-associated chromatin boundary changes in normal and tumour tissues.** **a,** Insulation scores at the MYC boundary in paired BRD3179 and BRD3187 samples; higher scores indicate weaker insulation. **b,** Boundary prominence in the high-depth reference pairs. **c,** Normal-to-tumour changes in boundary prominence for BRD3162 using raw or enhanced normal Hi-C data. **d,** Hi-C maps and corresponding insulation profiles across chr8:127.50–130.06 Mb at 10-kb resolution. BRD3162N was enhanced using FISHi-C. Dashed lines and brackets mark the MYC boundary and flanking TADs. **e,** Tumour-minus-normal differential interaction maps around MYC, calculated from stabilized $\log_2(O/E)$ values. Red and blue indicate increased and decreased interactions in tumour, respectively. **f,** Agreement of BRD3162 differential maps with BRD3179, BRD3187 and their mean, measured by Pearson correlation (top) and mean absolute error (bottom). Reference-to-reference agreement is shown for comparison.

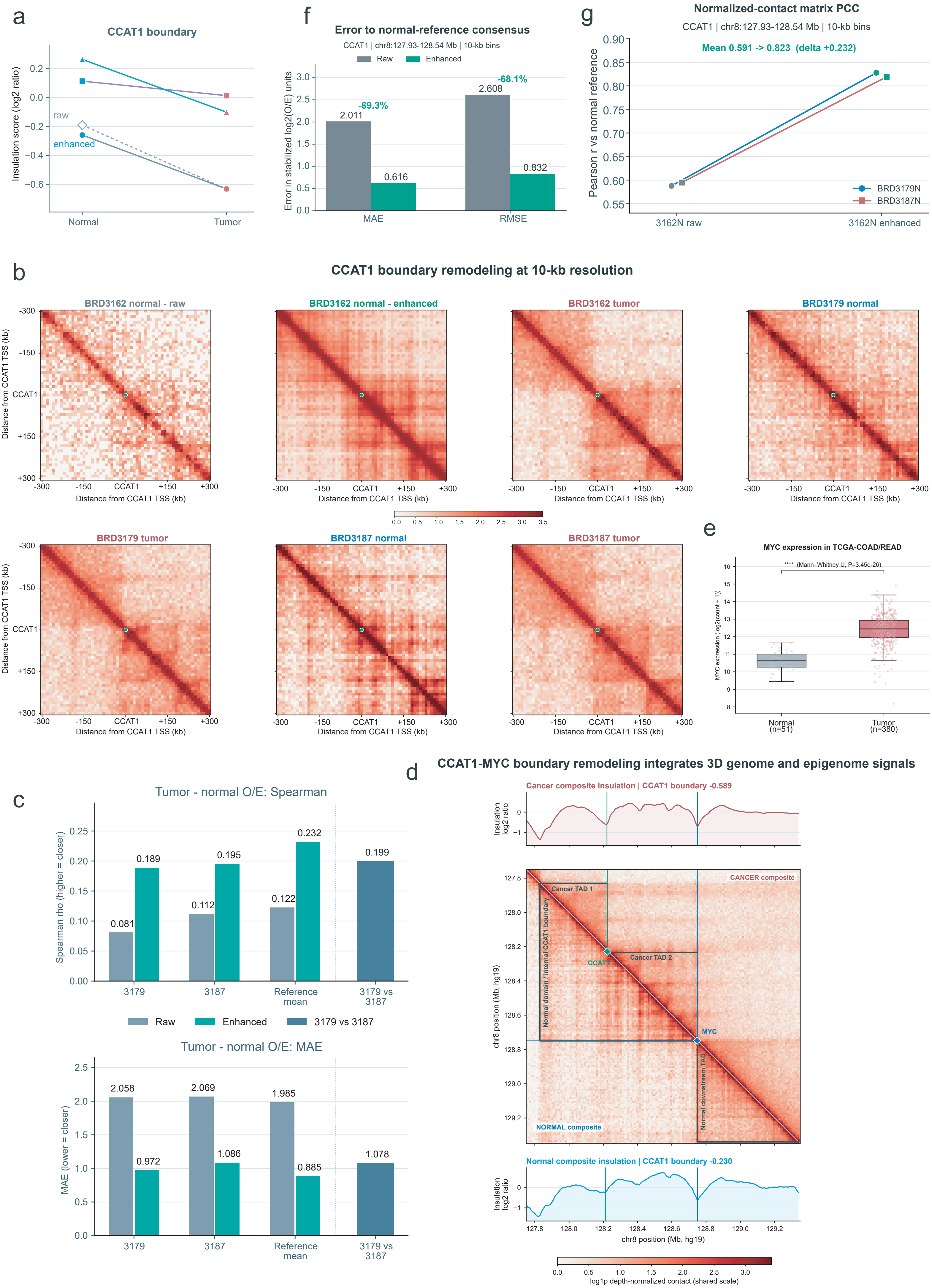

a
CCAT1 boundary
Insulation score (log2 ratio)
0.2
0.0
−0.2
−0.4
−0.6
raw
enhanced
Normal
Tumor

f
Error to normal-reference consensus
CCAT1 | chr8:127.93-128.54 Mb | 10-kb bins
Raw
Enhanced
Error in stabilized log2(O/E) units
3.0
2.5
2.0
1.5
1.0
0.5
0.0
2.011
-69.3%
0.616
2.608
-68.1%
0.832
MAE
RMSE

g
Normalized-contact matrix PCC
CCAT1 | chr8:127.93-128.54 Mb | 10-kb bins
Mean 0.591 -> 0.823 (delta +0.232)
Pearson r vs normal reference
0.90
0.85
0.80
0.75
0.70
0.65
0.60
0.55
BRD3179N
BRD3187N
3162N raw
3162N enhanced

b
CCAT1 boundary remodeling at 10-kb resolution
BRD3162 normal - raw
BRD3162 normal - enhanced
BRD3162 tumor
BRD3179 normal
Distance from CCAT1 TSS (kb)
-300
-150
CCAT1
+150
+300
-300 -150 CCAT1 +150 +300
Distance from CCAT1 TSS (kb)
-300 -150 CCAT1 +150 +300
Distance from CCAT1 TSS (kb)
-300 -150 CCAT1 +150 +300
Distance from CCAT1 TSS (kb)
-300 -150 CCAT1 +150 +300
Distance from CCAT1 TSS (kb)
0.0 0.5 1.0 1.5 2.0 2.5 3.0 3.5
BRD3179 tumor
BRD3187 normal
BRD3187 tumor
Distance from CCAT1 TSS (kb)
-300
-150
CCAT1
+150
+300
-300 -150 CCAT1 +150 +300
Distance from CCAT1 TSS (kb)
-300 -150 CCAT1 +150 +300
Distance from CCAT1 TSS (kb)
-300 -150 CCAT1 +150 +300
Distance from CCAT1 TSS (kb)

e
MYC expression in TCGA-COAD/READ
**** (Mann–Whitney U, P=3.45e-26)
MYC expression (log2(count + 1))
16
15
14
13
12
11
10
9
8
Normal (n=51)
Tumor (n=380)

c
Tumor - normal O/E: Spearman
Spearman rho (higher = closer)
0.25
0.20
0.15
0.10
0.05
0.00
0.081
0.189
0.112
0.195
0.122
0.232
0.199
3179
3187
Reference mean
3179 vs 3187
Raw
Enhanced
3179 vs 3187
Tumor - normal O/E: MAE
MAE (lower = closer)
2.5
2.0
1.5
1.0
0.5
0.0
2.058
0.972
2.069
1.086
1.985
0.885
1.078
3179
3187
Reference mean
3179 vs 3187

d
CCAT1-MYC boundary remodeling integrates 3D genome and epigenome signals
Cancer composite insulation | CCAT1 boundary -0.589
Insulation log2 ratio
0
−1
CANCER composite
Cancer TAD 1
Normal domain / internal CCAT1 boundary
CCAT1
Cancer TAD 2
MYC
Normal downstream TAD
NORMAL composite
chr8 position (Mb, hg19)
127.8
128.0
128.2
128.4
128.6
128.8
129.0
129.2
Normal composite insulation | CCAT1 boundary -0.230
Insulation log2 ratio
0
−1
127.8 128.0 128.2 128.4 128.6 128.8 129.0 129.2
chr8 position (Mb, hg19)
0.0 0.5 1.0 1.5 2.0 2.5 3.0
log1p depth-normalized contact (shared scale)

**Supplementary Figure S66. CCAT1-associated chromatin boundary remodelling in normal and tumour tissues.** **a,** Insulation scores at the CCAT1 boundary in paired normal and tumour samples, including BRD3162N before and after enhancement. **b,** Local Hi-C maps around CCAT1 at 10-kb resolution. BRD3162N was enhanced using FISHi-C. **c,** Agreement of tumour-minus-normal O/E patterns with BRD3179, BRD3187 and their mean, measured by Spearman correlation and mean absolute error (MAE). Reference-to-reference agreement is shown for comparison. **d,** Average contact map across BRD3162, BRD3179, and BRD3187 at the CCAT1–MYC region, with the normal map shown in the lower-left triangle and the tumor map in the upper-right triangle. The corresponding insulation profiles and domain boundaries illustrate tumor-associated chromatin reorganization around the MYC locus. **e,** MYC expression in TCGA-COAD/READ normal and tumour tissues; significance was assessed using a two-sided Mann–Whitney U test. **f,** MAE and root mean squared error (RMSE) of BRD3162N stabilized $\log_2(O/E)$ maps relative to the mean normal-reference map. **g,** Pearson correlations of normalized contact maps with BRD3179N and BRD3187N before and after enhancement.

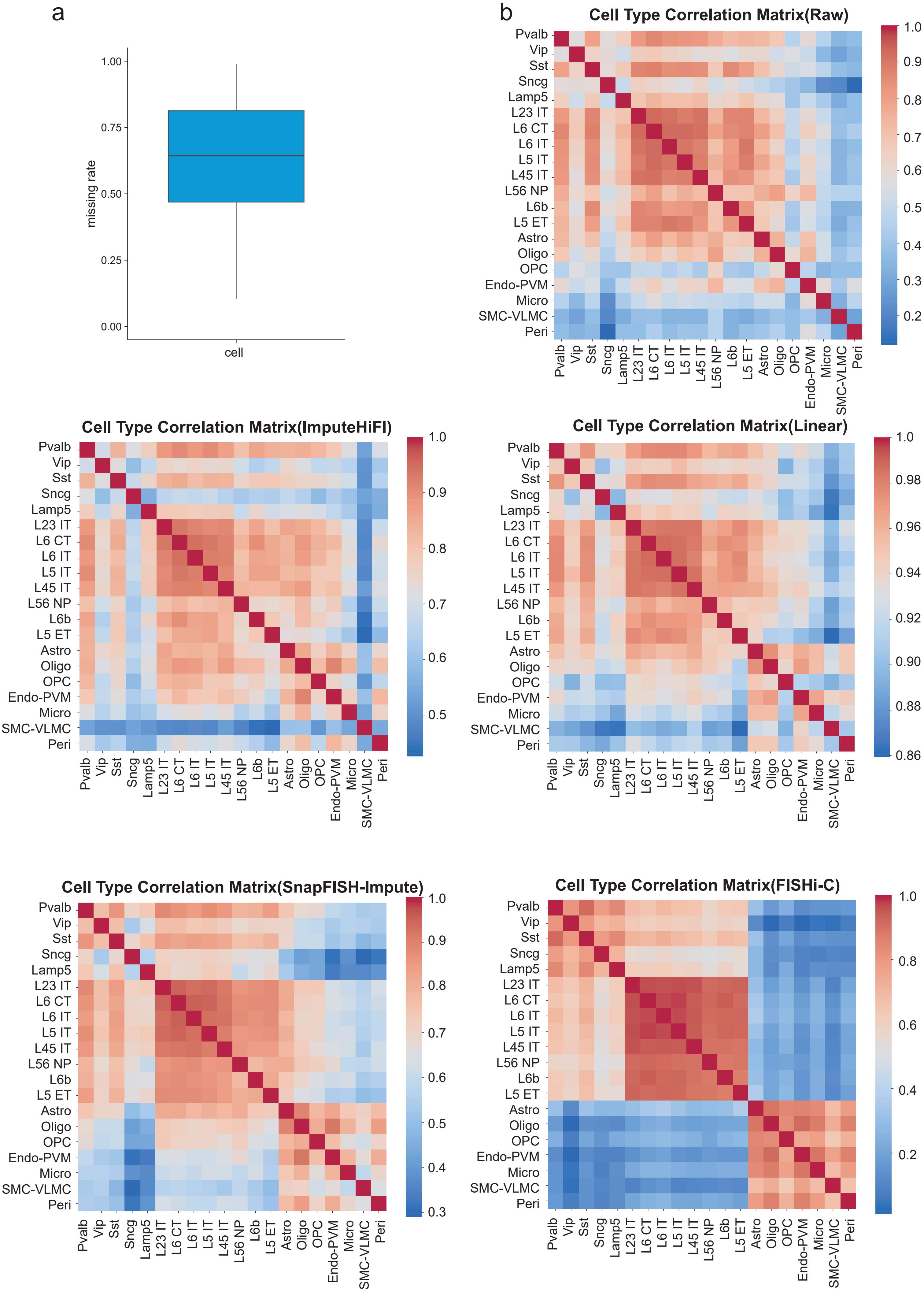

a
missing rate
1.00
0.75
0.50
0.25
0.00
cell
b
Cell Type Correlation Matrix(Raw)
Pvalb
Vip
Sst
Sncg
Lamp5
L23 IT
L6 CT
L6 IT
L5 IT
L45 IT
L56 NP
L6b
L5 ET
Astro
Oligo
OPC
Endo-PVM
Micro
SMC-VLMC
Peri
Pvalb Vip Sst Sncg Lamp5 L23 IT L6 CT L6 IT L5 IT L45 IT L56 NP L6b L5 ET Astro Oligo OPC Endo-PVM Micro SMC-VLMC Peri
1.0 0.9 0.8 0.7 0.6 0.5 0.4 0.3 0.2
Cell Type Correlation Matrix(ImputeHiFI)
Pvalb
Vip
Sst
Sncg
Lamp5
L23 IT
L6 CT
L6 IT
L5 IT
L45 IT
L56 NP
L6b
L5 ET
Astro
Oligo
OPC
Endo-PVM
Micro
SMC-VLMC
Peri
Pvalb Vip Sst Sncg Lamp5 L23 IT L6 CT L6 IT L5 IT L45 IT L56 NP L6b L5 ET Astro Oligo OPC Endo-PVM Micro SMC-VLMC Peri
1.0 0.9 0.8 0.7 0.6 0.5
Cell Type Correlation Matrix(Linear)
Pvalb
Vip
Sst
Sncg
Lamp5
L23 IT
L6 CT
L6 IT
L5 IT
L45 IT
L56 NP
L6b
L5 ET
Astro
Oligo
OPC
Endo-PVM
Micro
SMC-VLMC
Peri
Pvalb Vip Sst Sncg Lamp5 L23 IT L6 CT L6 IT L5 IT L45 IT L56 NP L6b L5 ET Astro Oligo OPC Endo-PVM Micro SMC-VLMC Peri
1.0 0.98 0.96 0.94 0.92 0.90 0.88 0.86
Cell Type Correlation Matrix(SnapFISH-Impute)
Pvalb
Vip
Sst
Sncg
Lamp5
L23 IT
L6 CT
L6 IT
L5 IT
L45 IT
L56 NP
L6b
L5 ET
Astro
Oligo
OPC
Endo-PVM
Micro
SMC-VLMC
Peri
Pvalb Vip Sst Sncg Lamp5 L23 IT L6 CT L6 IT L5 IT L45 IT L56 NP L6b L5 ET Astro Oligo OPC Endo-PVM Micro SMC-VLMC Peri
1.0 0.9 0.8 0.7 0.6 0.5 0.4 0.3
Cell Type Correlation Matrix(FISHi-C)
Pvalb
Vip
Sst
Sncg
Lamp5
L23 IT
L6 CT
L6 IT
L5 IT
L45 IT
L56 NP
L6b
L5 ET
Astro
Oligo
OPC
Endo-PVM
Micro
SMC-VLMC
Peri
Pvalb Vip Sst Sncg Lamp5 L23 IT L6 CT L6 IT L5 IT L45 IT L56 NP L6b L5 ET Astro Oligo OPC Endo-PVM Micro SMC-VLMC Peri
1.0 0.8 0.6 0.4 0.2

**Supplementary Figure S67. Evaluation of data missingness and major cell type stratification in the heterogeneous mouse brain.** a, Profile of experimental probe dropout rates: Distribution plots or data summary metrics quantifying the pervasive missingness across the multiplexed DNA FISH dataset ($n = 62,757$ cells), highlighting a highly sparse observation regime characterized by a mean probe dropout rate of ~62%. **b,** High-resolution cell identity annotation and stratification: Unsupervised clustering and embedding visualization (insulation) demonstrating that FISHi-C completed distance matrices robustly separate major cell lineages, including neuronal and non-neuronal population.

a

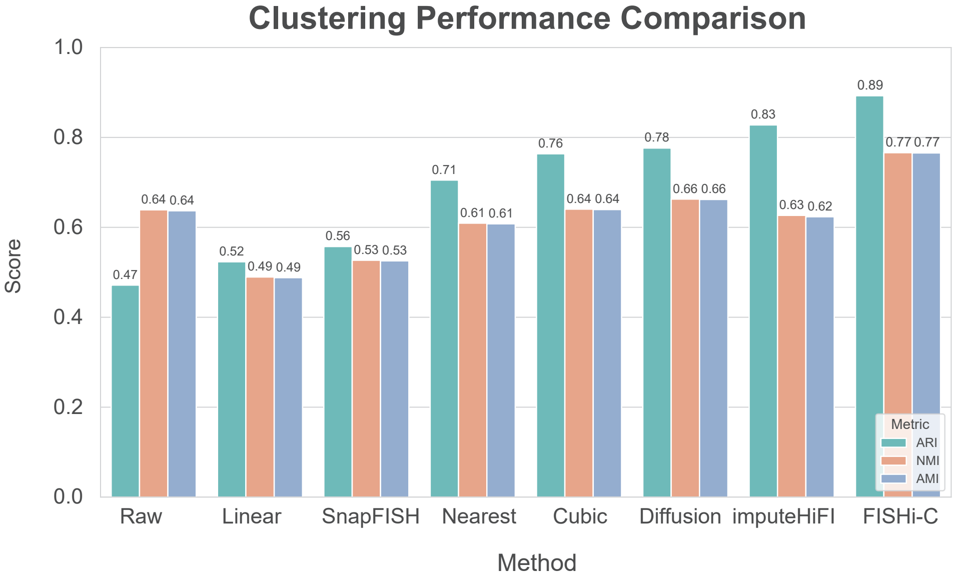


Clustering Performance Comparison
Score
1.0
0.8
0.6
0.4
0.2
0.0
Raw: 0.47 0.64 0.64
Linear: 0.52 0.49 0.49
SnapFISH: 0.56 0.53 0.53
Nearest: 0.71 0.61 0.61
Cubic: 0.76 0.64 0.64
Diffusion: 0.78 0.66 0.66
imputeHiFI: 0.83 0.63 0.62
FISHi-C: 0.89 0.77 0.77
Method
Metric
ARI
NMI
AMI


b

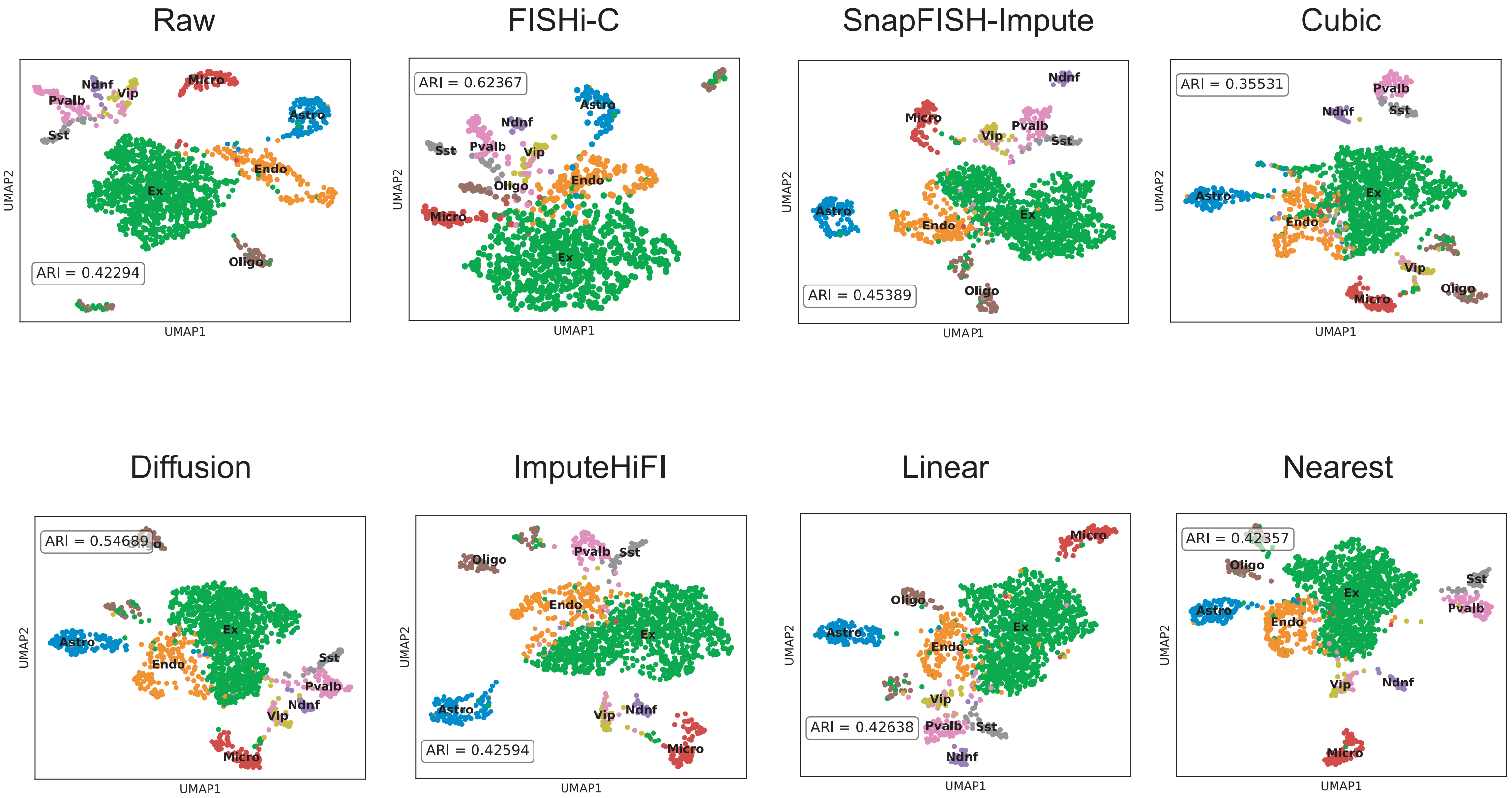


Raw
Pvalb
Ndnf
Vip
Sst
Micro
Astro
Endo
Ex
Oligo
ARI = 0.42294
UMAP1
UMAP2
FISHi-C
ARI = 0.62367
Astro
Ndnf
Sst
Pvalb
Vip
Oligo
Endo
Micro
Ex
UMAP1
UMAP2
SnapFISH-Impute
Ndnf
Micro
Pvalb
Vip
Sst
Astro
Endo
Ex
Oligo
ARI = 0.45389
UMAP1
UMAP2
Cubic
ARI = 0.35531
Pvalb
Ndnf
Sst
Astro
Ex
Endo
Vip
Micro
Oligo
UMAP1
UMAP2
Diffusion
ARI = 0.54689
Oligo
Ex
Astro
Endo
Sst
Pvalb
Ndnf
Vip
Micro
UMAP1
UMAP2
ImputeHiFI
Oligo
Pvalb
Sst
Endo
Ex
Astro
Vip
Ndnf
Micro
ARI = 0.42594
UMAP1
UMAP2
Linear
Micro
Oligo
Astro
Ex
Endo
Vip
Pvalb
Sst
Ndnf
ARI = 0.42638
UMAP1
UMAP2
Nearest
ARI = 0.42357
Oligo
Astro
Endo
Ex
Sst
Pvalb
Vip
Ndnf
Micro
UMAP1
UMAP2

**Supplementary Figure S68. Quantitative benchmarking of cell type clustering performance and fine-grained subpopulation stratification. a,** Comparison of major cell type clustering performance across methods: Bar chart evaluating the clustering agreement metrics across eight configurations (Raw, Linear, SnapFISH, Nearest, Cubic, Diffusion, ImputeHiFI, and FISHi-C) in the heterogeneous mouse brain dataset ($n = 62,757$ cells). Imputation performance is benchmarked across three complementary evaluation criteria: Adjusted Rand Index (ARI, green), Normalized Mutual Information (NMI, orange), and Adjusted Mutual Information (AMI, purple), demonstrating that FISHi-C significantly improves global tissue-level cell identity annotation. **b,** UMAP embeddings and fine-grained neuronal subtype discrimination: Two-dimensional UMAP scatter plots mapping the single-cell structural embeddings across eight algorithmic tracks (Raw, FISHi-C, SnapFISH-Impute, Cubic, Diffusion, ImputeHiFI, Linear, and Nearest). Cells are color-coded and labeled by their empirical biological lineage classes (e.g., Ex, Astro, Micro, Endo, Oligo, Sst, Pvalb, Vip, Ndnf). Each embedding space displays its calculated fine-grained cluster resolution score (ARI).

a

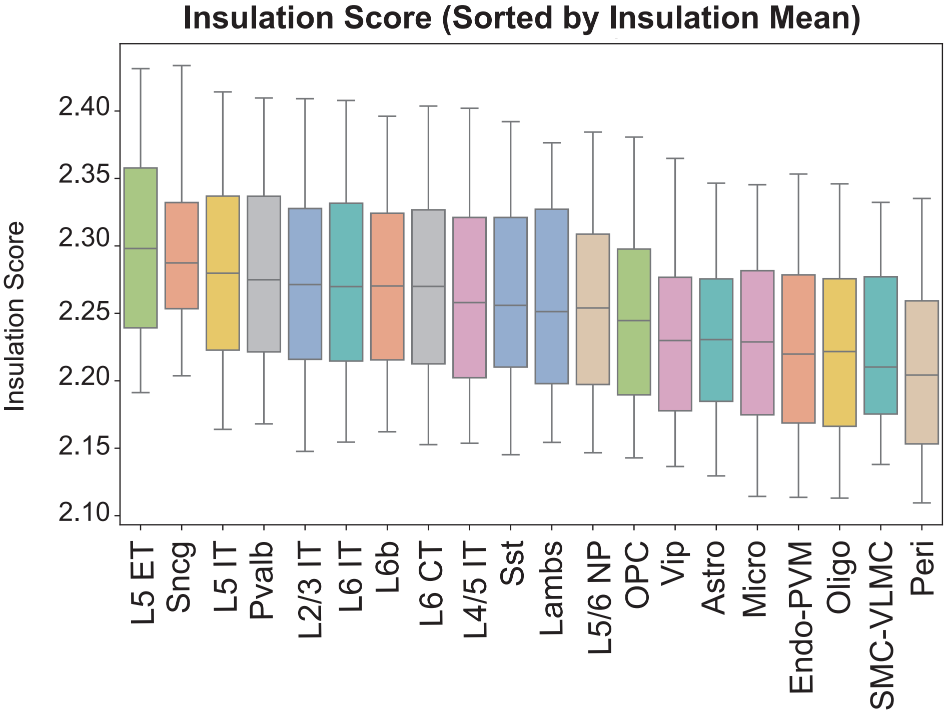

Insulation Score (Sorted by Insulation Mean)
Insulation Score
2.40
2.35
2.30
2.25
2.20
2.15
2.10
L5 ET
Sncg
L5 IT
Pvalb
L2/3 IT
L6 IT
L6b
L6 CT
L4/5 IT
Sst
Lambs
L5/6 NP
OPC
Vip
Astro
Micro
Endo-PVM
Oligo
SMC-VLMC
Peri


b

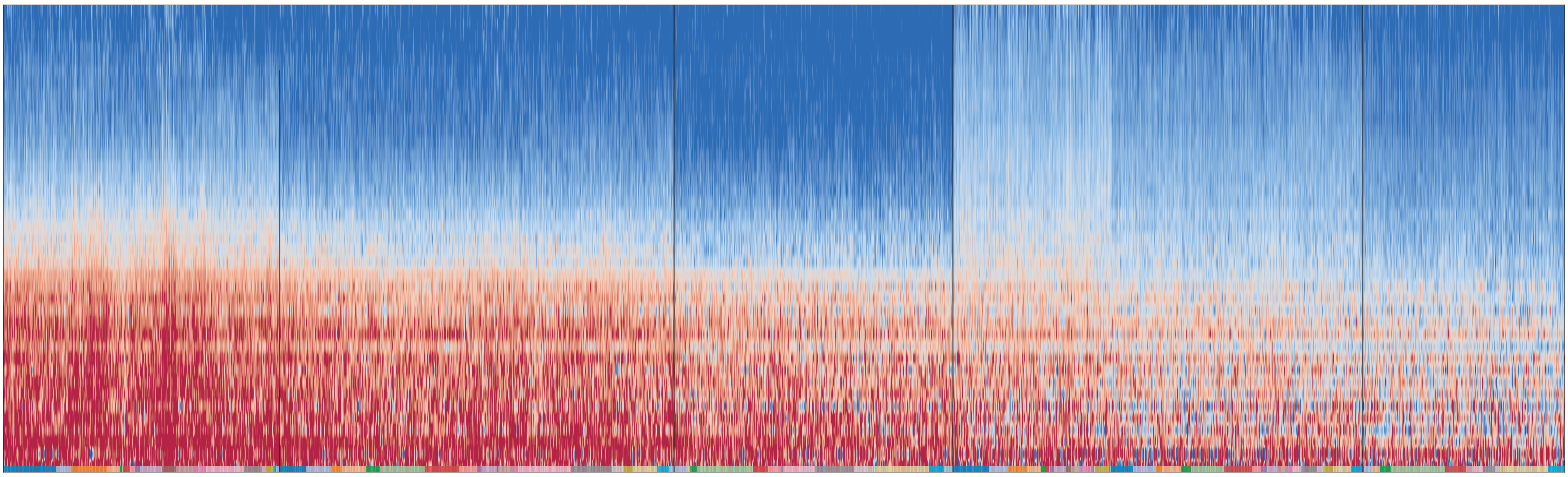

**Supplementary Figure S69. Cell-type-specific insulation variations and scale-dependent chromatin interaction scaling. a,** Distribution of baseline insulation scores across brain cell types: Box plots profiling the insulation score distribution across fine-grained neuronal subtypes (e.g., L5 ET, Sncg, L5 IT, Pvalb, L2/3 IT) and non-neuronal lineages (e.g., Astro, Micro, Endo-PVM, Oligo, Peri), sorted by the mean insulation value. Neuronal subpopulations exhibit systematically elevated baseline insulation strengths relative to non-neuronal cells, reflecting cell-type-specific differences in global domain consolidation versus architectural fragmentation. **b,** Global matrix scaling of distance-dependent chromatin interactions: Extended cluster heatmap profiling the systematic restoration of scale-dependent chromatin contact distributions across the mouse brain cell cohort. The rows track single-cell interaction profiles stratified column-wise by genomic separation distance, revealing a distance-dependent interaction signature and scaling principle that remains heavily masked or undetectable within the sparse raw observations.

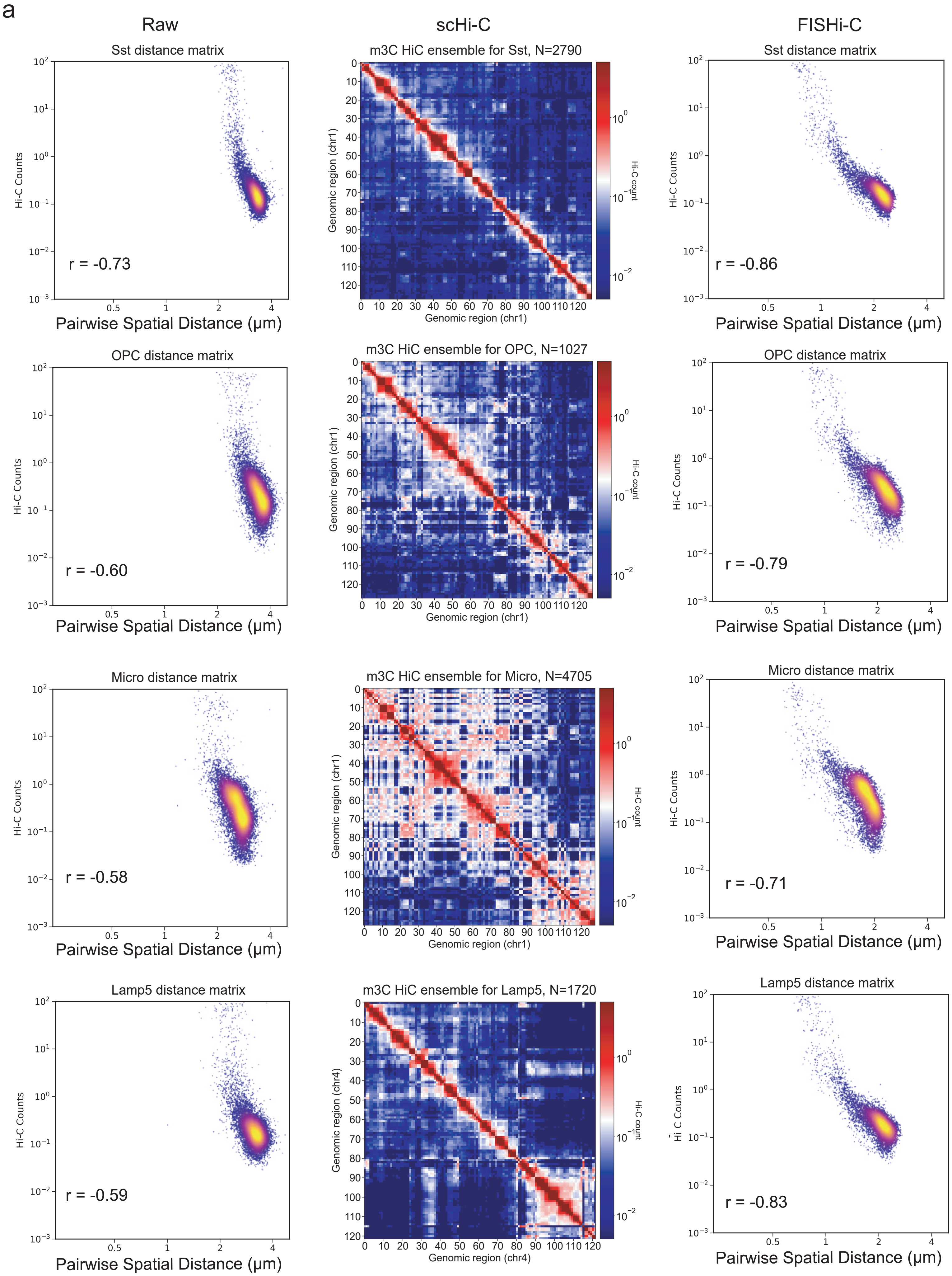

a
Raw
scHi-C
FISHi-C
Sst distance matrix
Hi-C Counts
$10^2$ $10^1$ $10^0$ $10^{-1}$ $10^{-2}$ $10^{-3}$
r = -0.73
0.5 1 2 4
Pairwise Spatial Distance (µm)
m3C HiC ensemble for Sst, N=2790
Genomic region (chr1)
0 10 20 30 40 50 60 70 80 90 100 110 120
0 10 20 30 40 50 60 70 80 90 100 110 120
Genomic region (chr1)
$10^0$ $10^{-1}$ $10^{-2}$
Hi-C count
Sst distance matrix
Hi-C Counts
$10^2$ $10^1$ $10^0$ $10^{-1}$ $10^{-2}$ $10^{-3}$
r = -0.86
0.5 1 2 4
Pairwise Spatial Distance (µm)
OPC distance matrix
Hi-C Counts
$10^2$ $10^1$ $10^0$ $10^{-1}$ $10^{-2}$ $10^{-3}$
r = -0.60
0.5 1 2 4
Pairwise Spatial Distance (µm)
m3C HiC ensemble for OPC, N=1027
Genomic region (chr1)
0 10 20 30 40 50 60 70 80 90 100 110 120
0 10 20 30 40 50 60 70 80 90 100 110 120
Genomic region (chr1)
$10^0$ $10^{-1}$ $10^{-2}$
Hi-C count
OPC distance matrix
Hi-C Counts
$10^2$ $10^1$ $10^0$ $10^{-1}$ $10^{-2}$ $10^{-3}$
r = -0.79
0.5 1 2 4
Pairwise Spatial Distance (µm)
Micro distance matrix
Hi-C Counts
$10^2$ $10^1$ $10^0$ $10^{-1}$ $10^{-2}$ $10^{-3}$
r = -0.58
0.5 1 2 4
Pairwise Spatial Distance (µm)
m3C HiC ensemble for Micro, N=4705
Genomic region (chr1)
0 10 20 30 40 50 60 70 80 90 100 110 120
0 10 20 30 40 50 60 70 80 90 100 110 120
Genomic region (chr1)
$10^0$ $10^{-1}$ $10^{-2}$
Hi-C count
Micro distance matrix
Hi-C Counts
$10^2$ $10^1$ $10^0$ $10^{-1}$ $10^{-2}$ $10^{-3}$
r = -0.71
0.5 1 2 4
Pairwise Spatial Distance (µm)
Lamp5 distance matrix
Hi-C Counts
$10^2$ $10^1$ $10^0$ $10^{-1}$ $10^{-2}$ $10^{-3}$
r = -0.59
0.5 1 2 4
Pairwise Spatial Distance (µm)
m3C HiC ensemble for Lamp5, N=1720
Genomic region (chr4)
0 10 20 30 40 50 60 70 80 90 100 110 120
0 10 20 30 40 50 60 70 80 90 100 110 120
Genomic region (chr4)
$10^0$ $10^{-1}$ $10^{-2}$
Hi-C count
Lamp5 distance matrix
Hi-C Counts
$10^2$ $10^1$ $10^0$ $10^{-1}$ $10^{-2}$ $10^{-3}$
r = -0.83
0.5 1 2 4
Pairwise Spatial Distance (µm)

**Supplementary Figure S70. Cross-modal validation of cell-type-specific spatial structures against orthogonal scHi-C profiles. a,** Concordance between physical spatial distances and scHi-C contact ensembles: Evaluation of multi-modal structural alignment across four representative brain cell populations arranged row-wise: Sst neurons ($N = 2,790$), OPC ($N = 1,027$), Microglia (Micro, $N = 4,705$), and Lamp5 neurons ($N = 1,720$). Middle column (scHi-C Reference): Empirical reference ensemble contact maps derived from independent matched scHi-C data tracking major genomic regions. Left column (Raw vs. scHi-C Correlation): Density scatter plots mapping scHi-C contact counts against the raw uncompleted mean pairwise spatial distances. Right column (FISHi-C vs. scHi-C Correlation): Density scatter plots mapping scHi-C contact counts against the FISHi-C imputed median pairwise spatial distances. Each panel reports the computed Pearson correlation coefficien. FISHi-C systematically yields higher negative correlations, demonstrating its precision in robustly recovering the native physical-to-genomic interaction scaling rules that are disrupted by technical missingness in raw observations.

a

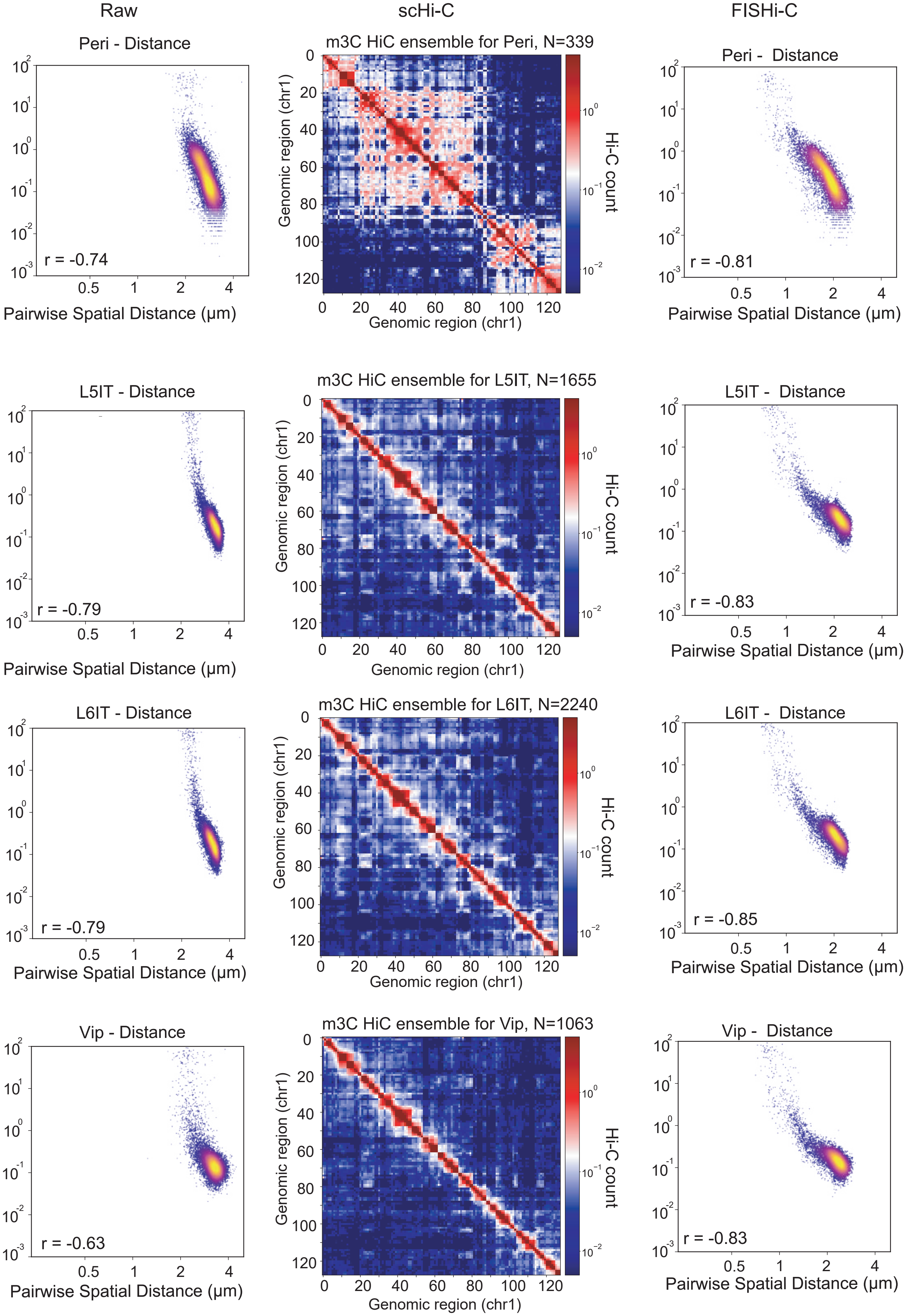

Raw
scHi-C
FISHi-C
Peri - Distance
$10^2$ $10^1$ $10^0$ $10^{-1}$ $10^{-2}$ $10^{-3}$
r = -0.74
0.5 1 2 4
Pairwise Spatial Distance (μm)
m3C HiC ensemble for Peri, N=339
Genomic region (chr1)
0 20 40 60 80 100 120
0 20 40 60 80 100 120
Genomic region (chr1)
$10^0$ $10^{-1}$ $10^{-2}$
Hi-C count
Peri - Distance
$10^2$ $10^1$ $10^0$ $10^{-1}$ $10^{-2}$ $10^{-3}$
r = -0.81
0.5 1 2 4
Pairwise Spatial Distance (μm)
L5IT - Distance
$10^2$ $10^1$ $10^0$ $10^{-1}$ $10^{-2}$ $10^{-3}$
r = -0.79
0.5 1 2 4
Pairwise Spatial Distance (μm)
m3C HiC ensemble for L5IT, N=1655
Genomic region (chr1)
0 20 40 60 80 100 120
0 20 40 60 80 100 120
Genomic region (chr1)
$10^0$ $10^{-1}$ $10^{-2}$
Hi-C count
L5IT - Distance
$10^2$ $10^1$ $10^0$ $10^{-1}$ $10^{-2}$ $10^{-3}$
r = -0.83
0.5 1 2 4
Pairwise Spatial Distance (μm)
L6IT - Distance
$10^2$ $10^1$ $10^0$ $10^{-1}$ $10^{-2}$ $10^{-3}$
r = -0.79
0.5 1 2 4
Pairwise Spatial Distance (μm)
m3C HiC ensemble for L6IT, N=2240
Genomic region (chr1)
0 20 40 60 80 100 120
0 20 40 60 80 100 120
Genomic region (chr1)
$10^0$ $10^{-1}$ $10^{-2}$
Hi-C count
L6IT - Distance
$10^2$ $10^1$ $10^0$ $10^{-1}$ $10^{-2}$ $10^{-3}$
r = -0.85
0.5 1 2 4
Pairwise Spatial Distance (μm)
Vip - Distance
$10^2$ $10^1$ $10^0$ $10^{-1}$ $10^{-2}$ $10^{-3}$
r = -0.63
0.5 1 2 4
Pairwise Spatial Distance (μm)
m3C HiC ensemble for Vip, N=1063
Genomic region (chr1)
0 20 40 60 80 100 120
0 20 40 60 80 100 120
Genomic region (chr1)
$10^0$ $10^{-1}$ $10^{-2}$
Hi-C count
Vip - Distance
$10^2$ $10^1$ $10^0$ $10^{-1}$ $10^{-2}$ $10^{-3}$
r = -0.83
0.5 1 2 4
Pairwise Spatial Distance (μm)

**Supplementary Figure S71. Extended cross-modal validation of cell-type-specific spatial structures against orthogonal scHi-C profiles. a,** Concordance between physical spatial distances and scHi-C contact ensembles for additional lineages: Evaluation of multi-modal structural alignment across another four representative brain cell populations arranged row-wise: Pericytes (Peri, N = 339), L5 IT neurons (N = 1,655), L6 IT neurons (N = 2,240), and Vip neurons (N = 1,063). Middle column (scHi-C Reference): Empirical reference ensemble contact maps derived from independent matched scHi-C data tracking major genomic regions (Chr1). Left column (Raw vs. scHi-C Correlation): Density scatter plots mapping scHi-C contact counts against the raw uncompleted mean pairwise spatial distances. Right column (FISHi-C vs. scHi-C Correlation): Density scatter plots mapping scHi-C contact counts against the FISHi-C imputed mean pairwise spatial distances. Each panel reports the computed Pearson correlation coefficient. FISHi-C systematically tightens the negative correlation trends, validating the robustness of the model in preserving cell-type-specific 3D chromatin folding features across both neuronal and non-neuronal lineages.

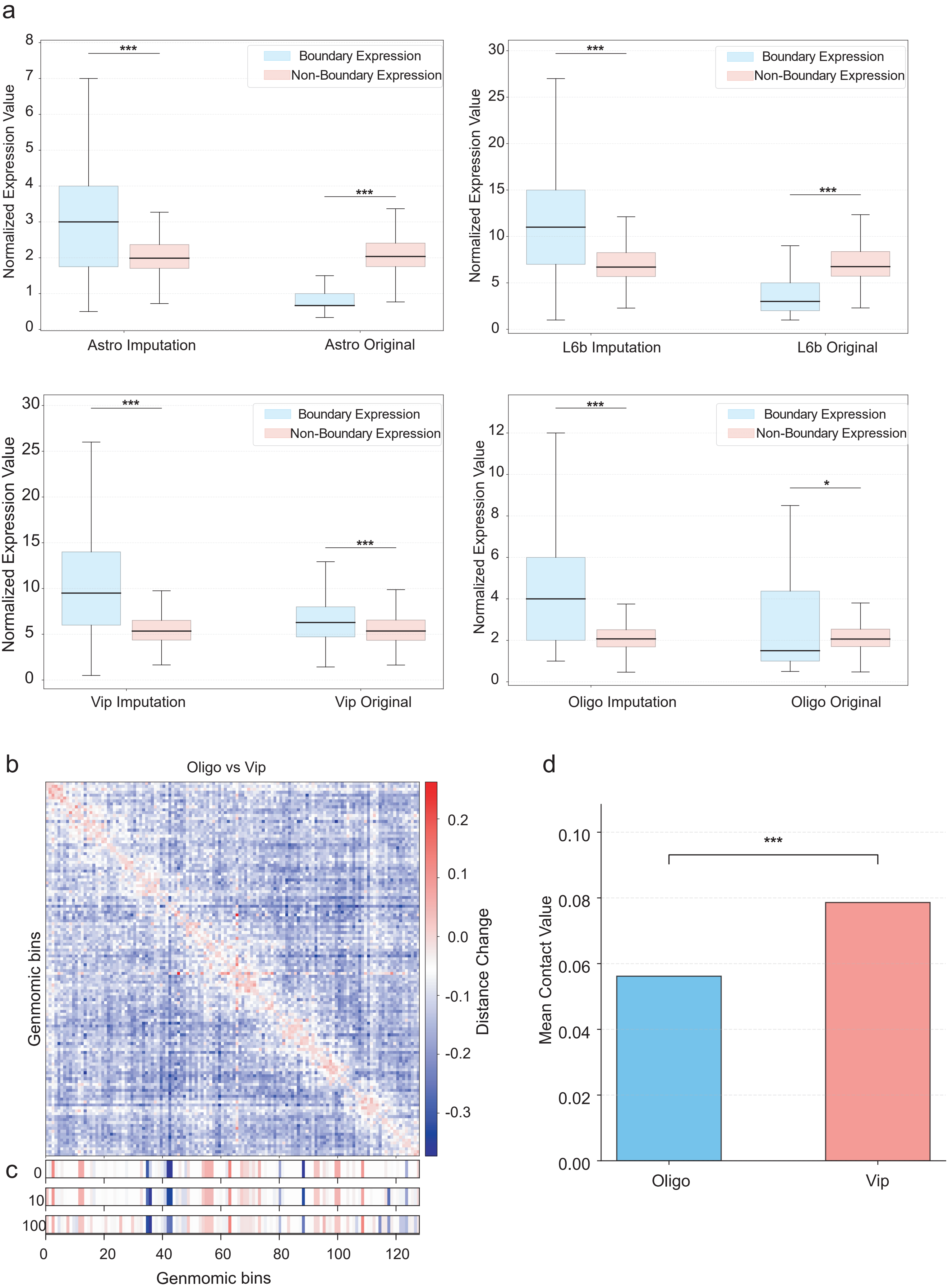

a
Normalized Expression Value
0 1 2 3 4 5 6 7 8
Boundary Expression
Non-Boundary Expression
***
***
Astro Imputation
Astro Original
Normalized Expression Value
0 5 10 15 20 25 30
Boundary Expression
Non-Boundary Expression
***
***
L6b Imputation
L6b Original
Normalized Expression Value
0 5 10 15 20 25 30
Boundary Expression
Non-Boundary Expression
***
***
Vip Imputation
Vip Original
Normalized Expression Value
0 2 4 6 8 10 12
Boundary Expression
Non-Boundary Expression
***
*
Oligo Imputation
Oligo Original
b
Oligo vs Vip
Genmomic bins
0.2 0.1 0.0 -0.1 -0.2 -0.3
Distance Change
c
0
10
100
0 20 40 60 80 100 120
Genmomic bins
d
Mean Contact Value
0.00 0.02 0.04 0.06 0.08 0.10
***
Oligo
Vip

**Supplementary Figure S72. High-fidelity restoration of topology–transcription coupling and cell-type-specific structural signatures. a,** Restoration of structure–expression coupling across brain lineages: Box plots comparing normalized transcript levels between identified TAD boundary zones (light blue boxes) and non-boundary regions (light pink boxes) calculated using completed configurations (Imputation) versus raw observations (Original) across four cell populations (Astro, L6b, Vip, and Oligo). FISHi-C reverses the paradoxical artifact in raw data to robustly restore the biological enrichment of active transcription at domain boundaries ($***p < 0.001$, $*p < 0.05$). **b,** Differential spatial distance matrix tracking structural variations: Raw pairwise differential heatmap (Oligo vs Vip) mapping the localized physical distance changes across the genomic bins of Chromosome 1 (chr1: 3.74–193.76 Mb). **c,** Multi-scale genomic window validation: Genomic alignment tracks across different flanking scales (0, 10, and 100 kb). **d,** Orthogonal scHi-C validation of cell-type-specific interaction intensities: Bar chart displaying the empirical mean contact value derived from independent matched scHi-C ensembles within the identified CTS loci for Oligo (blue) and Vip (red) populations ($***p < 0.001$). The orthogonal signal independently confirms the elevated interaction intensity recovered by FISHi-C.

a

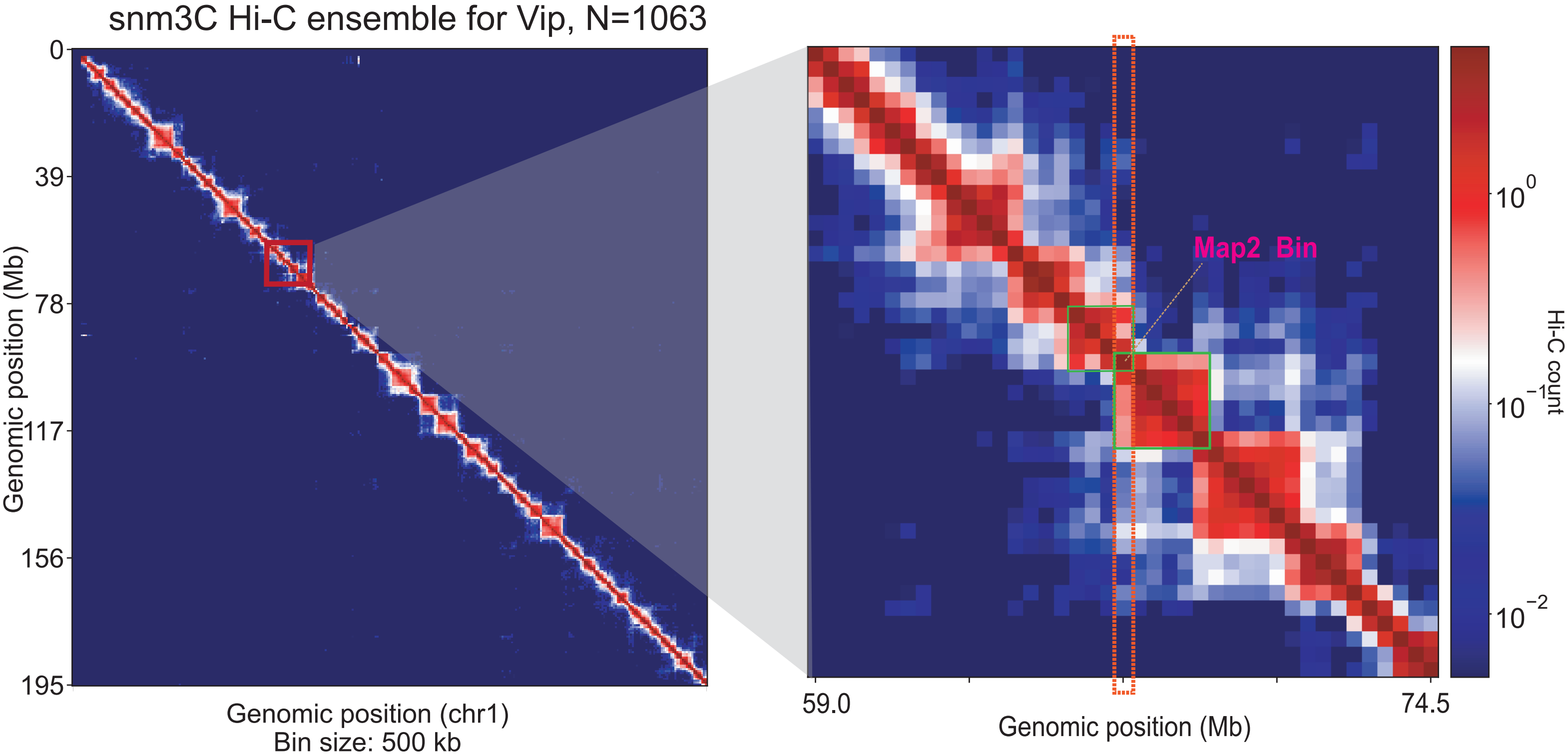

snm3C Hi-C ensemble for Vip, N=1063
Genomic position (Mb)
0
39
78
117
156
195
Genomic position (chr1)
Bin size: 500 kb
Map2 Bin
59.0
74.5
Genomic position (Mb)
$10^0$
$10^{-1}$
$10^{-2}$
Hi-C count


b

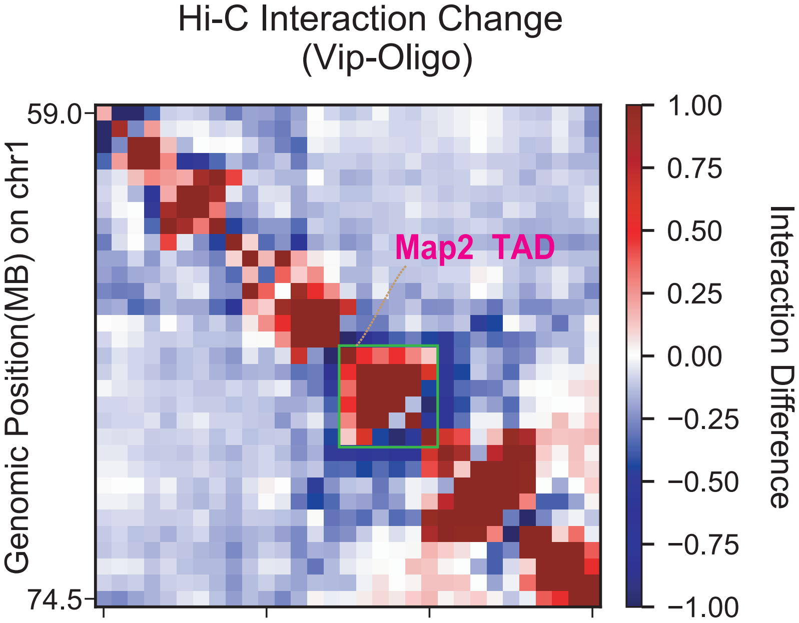

Hi-C Interaction Change
(Vip-Oligo)
Genomic Position(MB) on chr1
59.0
74.5
Map2 TAD
1.00
0.75
0.50
0.25
0.00
−0.25
−0.50
−0.75
−1.00
Interaction Difference

**Supplementary Figure S73. Orthogonal snm3C-seq validation of the 3D genomic landscape surrounding the *Map2* locus. a,** Structural localization of the *Map2* locus within the Vip snm3C-Hi-C contact ensemble: * Left panel: Large-scale population-averaged snm3C-Hi-C contact matrix profiling Chromosome 1 (chr1: 0–195 Mb, bin size: 500 kb) across Vip inhibitory neuron. The red square indicates the localized regional window harboring the differentially expressed gene *Map2*. Right panel: Magnified regional view (chr1: 59.0–74.5 Mb) zooming into the 3D genomic context of *Map2*. The gene is positioned precisely at a prominent TAD boundary element (Map2 Bin, indicated by the green square and orange dashed line), characterizing a highly defined architectural environment. **b,** Differential interaction matrix revealing cell-type-specific chromatin dynamics: Pairwise structural difference map (Vip - Oligo) over the corresponding 59.0–74.5 Mb interval. The color scale quantifies the exact interaction difference, with red intensities marking regions of significantly elevated local contact density in Vip neurons relative to oligodendrocytes (Oligo). The highlighted pocket (Map2 TAD) confirms that *Map2* resides within a highly active and structurally permissive regulatory block unique to the neuronal lineage.

a

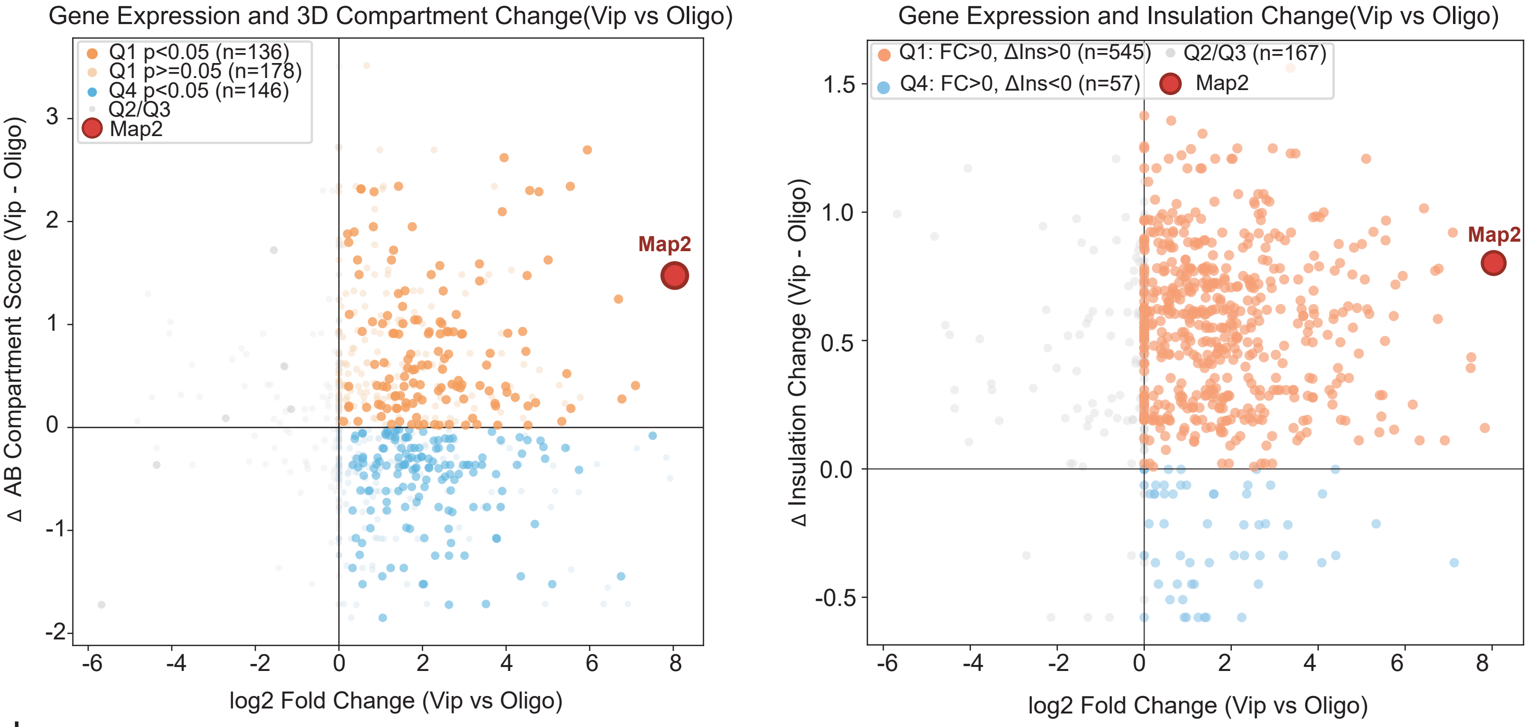


Gene Expression and 3D Compartment Change(Vip vs Oligo)
Q1 p<0.05 (n=136)
Q1 p>=0.05 (n=178)
Q4 p<0.05 (n=146)
Q2/Q3
Map2
Map2
Δ AB Compartment Score (Vip - Oligo)
3
2
1
0
-1
-2
-6 -4 -2 0 2 4 6 8
log2 Fold Change (Vip vs Oligo)
Gene Expression and Insulation Change(Vip vs Oligo)
Q1: FC>0, ΔIns>0 (n=545)
Q2/Q3 (n=167)
Q4: FC>0, ΔIns<0 (n=57)
Map2
Map2
Δ Insulation Change (Vip - Oligo)
1.5
1.0
0.5
0.0
-0.5
-6 -4 -2 0 2 4 6 8
log2 Fold Change (Vip vs Oligo)


b

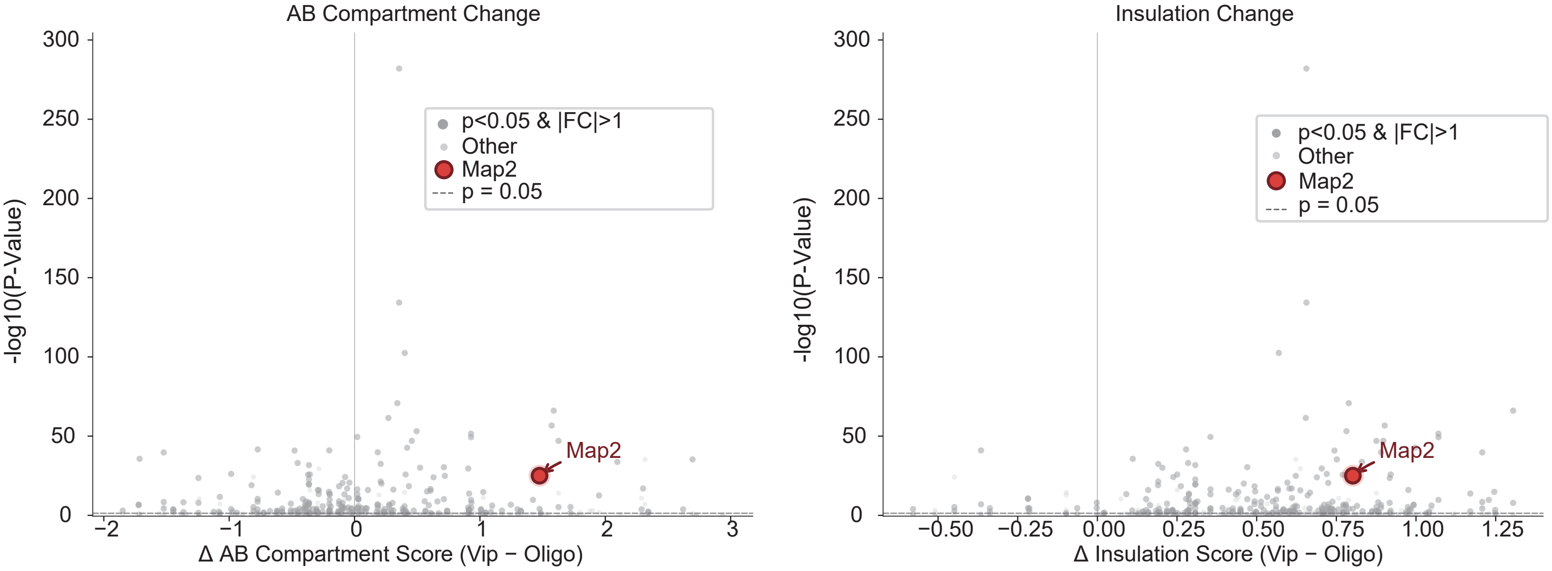


AB Compartment Change
p<0.05 & |FC|>1
Other
Map2
p = 0.05
Map2
-log10(P-Value)
300
250
200
150
100
50
0
−2 −1 0 1 2 3
Δ AB Compartment Score (Vip − Oligo)
Insulation Change
p<0.05 & |FC|>1
Other
Map2
p = 0.05
Map2
-log10(P-Value)
300
250
200
150
100
50
0
−0.50 −0.25 0.00 0.25 0.50 0.75 1.00 1.25
Δ Insulation Score (Vip − Oligo)

**Supplementary Figure S74. Multidimensional statistical assessment of structure–transcription coupling at the Map2 locus. a,** Coupling of differential gene expression with local 3D architectural features between Vip and Oligo cell types. The left scatter plot links transcriptional alterations (log2 Fold Change) to changes in the A/B compartment status (AB Compartment Score change). The right scatter plot displays the relationship between log2 Fold Change and local insulation alterations (Insulation Change). The Map2 locus (highlighted as a prominent red circle) exhibits a clear coordination between increased gene expression and positive architectural remodeling. **b,** Statistical significance profiles for 3D chromatin architecture dynamics. Volcano plots show the statistical significance (-log10 P-value) plotted against the magnitude of change for the AB compartment score (left) and insulation score (right). The Map2 locus (marked by a red circle and arrow) demonstrates highly significant A/B compartment switching and insulation boundary remodeling, passing the significance threshold (dashed line, $p = 0.05$).

a

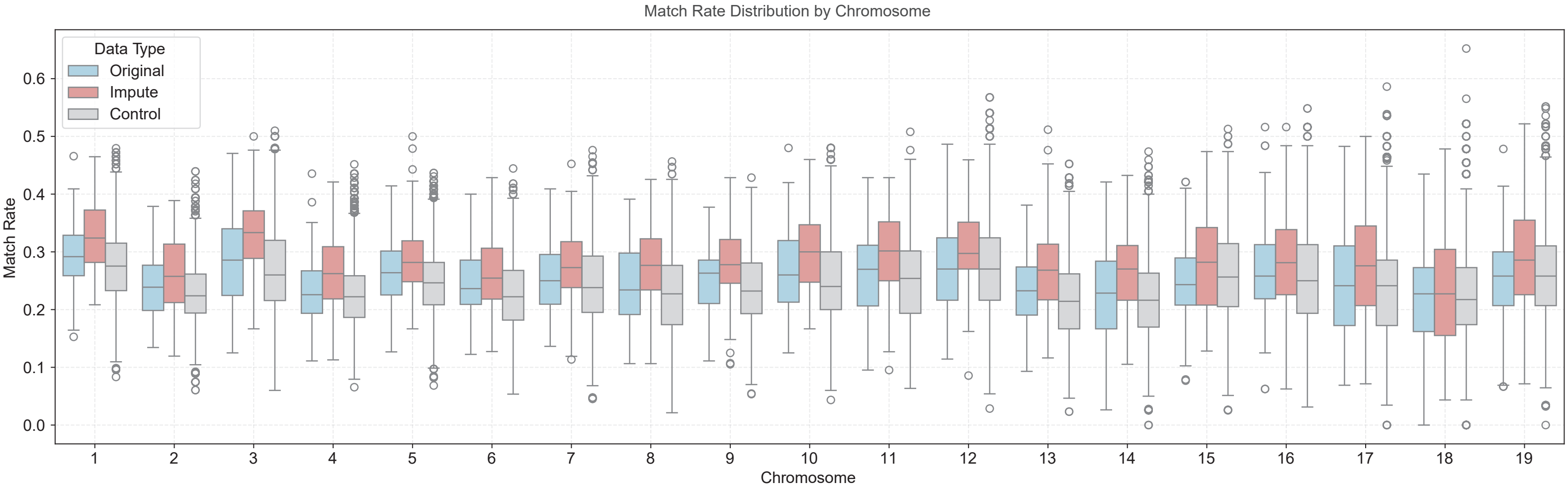


Match Rate Distribution by Chromosome
Data Type
Original
Impute
Control
Match Rate
0.6
0.5
0.4
0.3
0.2
0.1
0.0
1 2 3 4 5 6 7 8 9 10 11 12 13 14 15 16 17 18 19
Chromosome


b

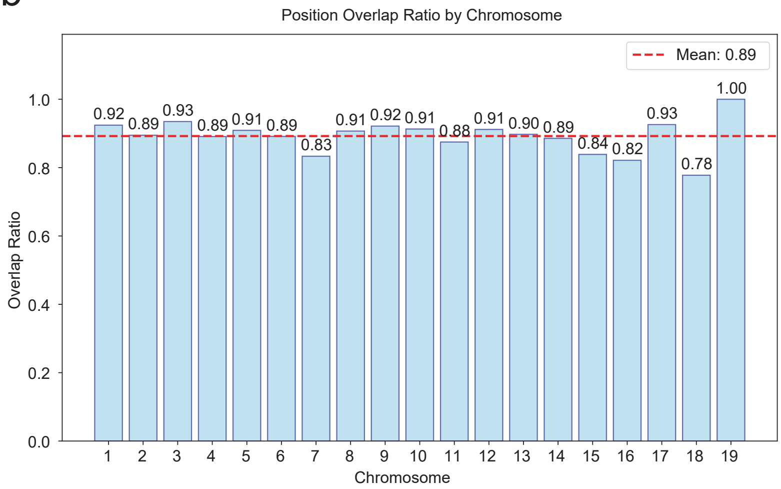


Position Overlap Ratio by Chromosome
Mean: 0.89
Overlap Ratio
1.0
0.8
0.6
0.4
0.2
0.0
0.92 0.89 0.93 0.89 0.91 0.89 0.83 0.91 0.92 0.91 0.88 0.91 0.90 0.89 0.84 0.82 0.93 0.78 1.00
1 2 3 4 5 6 7 8 9 10 11 12 13 14 15 16 17 18 19
Chromosome

**Supplementary Figure S75. Genome-wide structure–transcription concordance and comparison with orthogonal scHi-C data. a,** Chromosome-wise directional concordance between cell-type-specific chromatin and transcriptional differences. Boxplots show the proportion of genomic bins with concordant directions of change in raw FISH observations, FISHi-C-imputed data and shuffled controls. **b,** Chromosome-specific positional overlap rates between loci selected by the structure–transcription concordance criterion in FISHi-C and orthogonal scHi-C data. Overlap was assessed within ±2 bins. The dashed line indicates the mean overlap rate across chromosomes (89%).
